# Multidimensional biodiversity assessment reveals conservation gaps in seahorses

**DOI:** 10.64898/2026.12.28.777106

**Authors:** Luciano Bosso, Melisa Olave, Maëva Gabrielli, Roberto Biello, Josefin Stiller, Ralf F. Schneider, Francesca Raffini

## Abstract

Conservation planning has traditionally prioritized taxonomic and *census* patterns for protected-area design and extinction-risk assessments, yet these capture only part of the biodiversity facets supporting species’ long-term persistence, overlooking evolutionary history and genetic vulnerability. Here, we combine ecological, phylogenetic and genetic approaches to assess whether their conservation priorities align, using seahorses (*Hippocampus* spp.) as a case study. We integrate (i) global species distribution models, (ii) phylogenetic diversity and endemism derived from ultra-conserved elements, and (iii) whole-genome estimates of genetic diversity, effective population size, inbreeding and genetic load to map priority areas and species and assess their representation in protected-areas and IUCN assessments. The three facets (i-iii) showed discrepancies: a species richness-only solution captured limited evolutionary distinctiveness and adaptive potential. Integrating all three facets partially shifted spatial and species priorities and revealed protected-area gaps more holistically. Concerningly, genetic indicators and integrated species conservation ranking aligned poorly with the IUCN status. Despite uneven data coverage, this integrated assessment therefore provides a crucial, multifaceted perspective on biodiversity conservation, highlighting species and regions of conservation concern. As datasets expand, our approach can integrate multifaceted perspectives and provide more comprehensive conservation indications across taxa and biodiversity levels.

## Introduction

Biodiversity is declining at an unprecedented rate, challenging conservation strategies to safeguard not only species persistence but also the evolutionary dynamics that sustain their long-term resilience under accelerating environmental change. Biodiversity is inherently multidimensional: ecological, phylogenetic and genetic processes shape distinct but complementary facets that operate through different mechanisms and across variable spatial and temporal scales (Brum et al., 2017; Díaz et al., 2020; Hoban et al., 2022; Pollock et al., 2020). Conventional conservation planning largely based on species richness and demographic trends has been widely used to identify priority species and regions and to guide protected-areas design, and it represents the backbone of current global conservation policy (Margules & Pressey, 2000; Maxwell et al., 2020). These approaches were built around data historically available, mainly contemporary species’ distributions and *census* population size. However, other facets that influence longer-term species viability and resilience are only partly captured by these metrics and have been harder to explore due to data limitations: the evolutionary history and irreplaceability embodied in living species and lineages, and the genetic diversity that underpins adaptive potential (Bertorelle et al., 2022; Daru et al., 2019; Exposito-Alonso et al., 2022; Hoban et al., 2022; Mazel et al., 2018). Metrics associated to these components have recently been recognized as policy-relevant: international targets now include indicators of genetic diversity alongside species and ecosystems in biodiversity conservation (Convention of Biological Diversity, 2022).

Recent advances in spatial ecology, phylogenetics, and whole-genome sequencing have expanded the availability of multidimensional data, paving the way to more comprehensive assessments of biodiversity (Díaz et al., 2020; Geldmann et al., 2019; Hoban et al., 2022; Hogg, 2024; McCallen et al., 2019; Pollock et al., 2020; Schmidt, Hoban, & Jetz, 2023). Approaches such as species distribution models have traditionally been used to map current taxonomic diversity across land- and seascapes. The growing availability of phylogenetic and genomic data now creates opportunities to extend spatially explicit biodiversity mapping beyond species richness to encompass evolutionary history and adaptive potential. Integrating species distributions with phylogenetic information can identify areas harbouring unique evolutionary lineages and geographically restricted taxa, while genetic data can quantify genetic diversity, effective population size, inbreeding, and genetic load, providing insights into the genetic vulnerability and adaptive potential of species and populations (Hoban et al., 2022; Hogg, 2024; Pollock et al., 2020; Schmidt, Hoban, & Jetz, 2023). At the species level, evolutionary distinctiveness or genetically distinct units can be combined with IUCN extinction risk to rank species for action (Geue et al., 2026; Isaac et al., 2007). Incorporating these complementary facets could therefore yield a more comprehensive picture of biodiversity and conservation priorities than taxonomic-based assessments alone. However, data sparseness remains a major obstacle to such integration, particularly in marine systems, where species boundaries are often uncertain and data resources scarcer. As a result, studies combining even two biodiversity facets remain relatively rare, and existing evidence suggests that even more extensive protected-area networks and IUCN Red List assessment may under-represent dimensions such as evolutionary distinctiveness or adaptive potential (Andrello et al., 2022; Brum et al., 2017; Daru et al., 2019; Exposito-Alonso et al., 2022; Hanson et al., 2020; Hoban et al., 2022; Mazel et al., 2018; Nielsen et al., 2023). Despite growing efforts to incorporate multiple perspectives, ecological, phylogenetic, and genetic lenses have yet to be systematically integrated into a unified conservation prioritisation assessment. This gap leaves an open empirical question with direct practical implications, as conservation priorities shape protected-area design and expansion and guide other targeted conservation actions (Daru et al., 2019; Geldmann et al., 2019; Maxwell et al., 2020): to what extent does incorporating evolutionary history and genetic vulnerability shift conservation priorities identified using more conventional approaches? The value of such integration depends not only on whether it changes priorities, but also on whether those changes improve the representation of biodiversity facets that would otherwise be overlooked. If multifaceted approaches yield substantially different priorities without clear conservation benefits, conventional richness-based approaches may still offer a more favourable cost–benefit balance, given their lower data requirements, reduced analytical complexity, and greater ease of communication to stakeholders.

Here, we address this question by integrating species’ occurrences and richness (ecological - taxonomic diversity facet), phylogenetic diversity and endemism (evolutionary history facet), and genetic diversity, effective population size, inbreeding and genetic load (genetic vulnerability facet) into a unified area- and species-based prioritisation assessment (Fig. 1). We quantify how much evolutionary history and genetic vulnerability a richness-based solution already captures, how closely each facet corresponds to current extinction-risk categories, and how each dimension is represented within the current global protected-area network. At the species level, we identify which species combine high evolutionary distinctiveness with high ecological and genetic vulnerability and test how robust this ranking is to missing facet data. Our approach is designed to be modular, and it can be applied to other taxa, different levels of data availability and alternative biodiversity indicators or prioritization strategies. We illustrate its application using seahorses (*Hippocampus* spp.), a globally distributed marine fish genus comprising approximately 46 species exposed to habitat degradation, fisheries bycatch and international trade (Foster et al., 2025; Foster & Vincent, 2004; Koning & Hoeksema, 2021; Pollom et al., 2021; Woodall et al., 2017)(https://www.iucn-seahorse.org/). Unlike many marine teleosts, seahorses lack pelagic larvae and rely on ocean-current rafting for dispersal, limiting gene flow among geographically isolated populations and increasing their susceptibility to population fragmentation and local adaptation. Seahorses are the first marine taxa with all species under CITES Appendix II, and flagship species whose protection benefits a wide range of coastal ecosystems (Convention on International Trade in Endangered Species of Wild Fauna and Flora, 2002; Guerrero-Moreno et al., 2026; IUCN World Conservation Congress, 2020). They are also a rare marine group with distribution, phylogenetic and whole-genome resources across much of the genus, although data coverage differs among these facets (Appendix 1 - Table S1) and most estimates are available at the species rather than the population level (He et al., 2022; C. Li et al., 2021; Stiller et al., 2022; Zhang & Vincent, 2019). Seahorses therefore represent an informative study system for a first test of multifaceted integration under realistic data constraints, allowing us to assess how complementary evidence can be combined despite uneven data availability. Our findings provide actionable indications of species and regions to be prioritized for conservation, while establishing an integrated approach that can be refined as additional data become available.

**Fig. 1.**
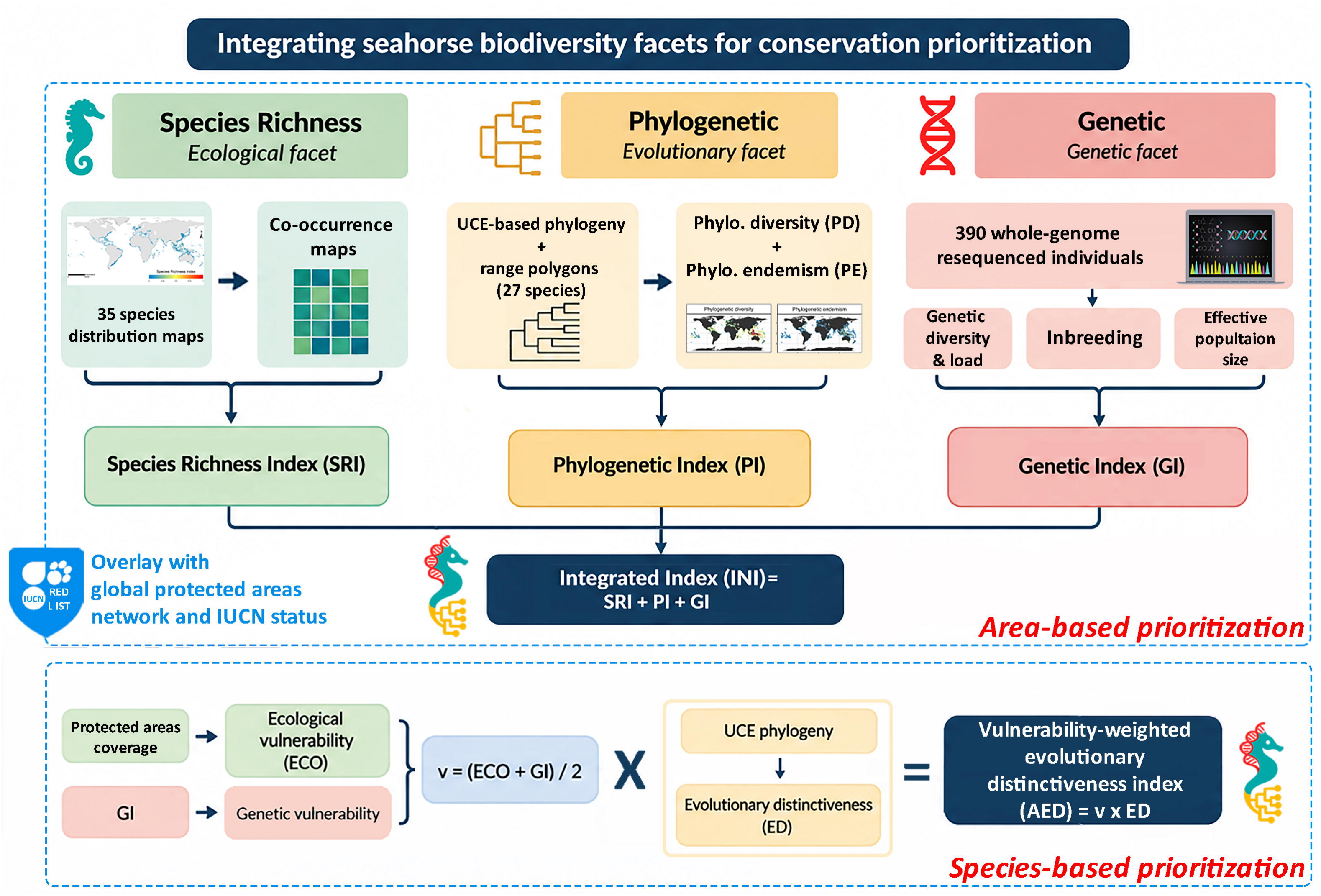
Overview of the integrated area-based and species-based conservation prioritization framework. The framework integrates three complementary biodiversity facets: (i) ecological and taxonomic patterns, assessed through global species distribution models; (ii) evolutionary history, quantified through phylogenetic diversity and endemism based on ultra-conserved elements (UCE); and (iii) genetic vulnerability, characterized by genomic indicators of genetic diversity, effective population size, inbreeding and genetic load. These three facets are integrated to identify conservation priorities at two complementary levels: area-based prioritization, aimed at identifying spatial conservation priorities, and species-based prioritization, aimed at ranking species according to their overall conservation priority. Finally, the resulting priorities are evaluated against existing protected-area coverage and IUCN conservation assessments (blue dashed line) to identify potential gaps and mismatches in current conservation strategies.

Using this system, we investigate five main questions: (i) to what extent do existing protected areas represent seahorse species distributions and centres of species richness? (ii) Do hotspots of evolutionary history coincide with species richness hotspots? (iii) How is genetic vulnerability distributed among species, and to what extent is it reflected by current extinction-risk categories and protected-area coverage? (iv) Does integrating ecological, phylogenetic and genetic information reshape spatial conservation priorities relative to species richness-based approaches? (v) At the species level, which species combine high evolutionary distinctiveness with high composite vulnerability, how robust is this ranking to missing facet data, and does it correspond to IUCN Red List status? Together, these questions allow us to examine not only the biological insights captured by each facet, but also to assess the extent to which richness hotspots, protected areas and Red List status capture different facets of biodiversity, and where they diverge. Identifying where and under what circumstances additional dimensions change conservation priorities provides a critical evidence base for determining when the added effort of multifaceted assessments is warranted.

## Materials and Methods

A concise description of the analytical workflow is provided below, whereas detailed methodological procedures, software versions and settings, model parameterization, quality-control steps, and additional analyses are described in Appendix S1.

### Species distributions and richness

To assess how effectively protected areas represent global seahorse species’ distributions and species richness, we used available habitat suitability maps for 33 *Hippocampus* species (Zhang & Vincent, 2018) (Appendix S2 - Table S1). Using the same modelling approach, we generated habitat suitability models for two additional species (*H. algiricus* and *H. tristis*) (Appendix S1, Appendix S3).

In addition to species-level analyses, we quantified spatial patterns of species co-occurrences by overlaying the binary distribution maps of all 35 modelled species in ArcGIS Desktop (Environmental Systems Research Institute, 2020). The resulting richness surface represented the number of predicted co-occurring species in each grid cell, ranging from one to ten species. Richness values were subsequently normalized to generate the Species Richness Index (SRI) ranging from 0 to 1, where higher values indicate greater species richness (Appendix S1).

### Phylogenetic diversity and endemism

To quantify the spatial distribution of evolutionary history independently of predefined geographic regions, we explored phylogenetic diversity and endemism on a global grid. Species distribution polygons for 263 species of Syngnathidae and Solenostomidae were obtained from the IUCN SSC Seahorse, Pipefish & Seadragon Specialist Group (The IUCN Red List of Threatened Species, version 2018-2; downloaded 2019-06-28). Distribution polygons were imported into R and converted to a 1° presence–absence grid (Appendix S1). Evolutionary relationships were represented using a phylogenetic tree of Syngnathiformes inferred from hundreds of ultra-conserved elements (Stiller et al., 2022). Of the 32 *Hippocampus* species included in the phylogeny, 27 had corresponding spatial distribution data and were retained for subsequent analyses (Appendix S2 - Table S1; Appendix S1). We computed phylogenetic diversity (PD), defined as the total branch length connecting species within each grid cell (Faith, 1992), and phylogenetic endemism (PE), which identifies geographically restricted evolutionary history (Rosauer et al., 2009) using the R packages *ape* (Paradis & Schliep, 2019), *phangorn* (Schliep, 2011) and *picante* (Kembel et al., 2010) (Appendix S1).

To integrate evolutionary information with species distributions, PD and PE grids were projected onto the binary habitat suitability maps of each seahorse species. For each predicted distribution, the corresponding PD and PE values were extracted, standardized with z-scores, and summed to generate the integrated Phylogenetic Index (PI). The resulting values were normalised to a scale between 0 and 1, with higher values indicating areas that simultaneously harbour greater evolutionary diversity and higher concentrations of geographically restricted lineages (Appendix S1).

### Whole genomes processing and analyses

Genetic diversity and genetic load were quantified using whole genomes to characterize genetic variation, inbreeding, demographic history, and the burden of deleterious mutations across *Hippocampus* species (Appendix S1). Illumina whole-genome resequencing data for 358 seahorse individuals representing 21 species, together with 32 *Syngnathus typhle* specimens used as outgroup, were retrieved from previously published studies (Knutsen et al., 2022; C. Li et al., 2021) (Appendix S2 - Table S1; Appendix S1). Although population-level representation is not complete, these data currently provide the broadest genomic coverage across seahorse species. Raw Illumina reads were quality filtered, adapter trimmed and mapped to the annotated *H. erectus* reference genome (C. Li et al., 2021). Duplicate reads were removed, sequencing libraries generated from multiple lanes were merged, and variants were jointly called across all 390 specimens, including the outgroup, following a standardized bioinformatic pipeline employing fastp (Chen, 2023), bwa (H. Li & Durbin, 2009), samtools (H. Li et al., 2009), bamUtil (Jun et al., 2015), and bcftools (H. Li, 2011) (details in Appendix S1).

Genome-wide diversity indices were estimated after quality filtering of biallelic SNPs using vcftools (Danecek et al., 2011), ROHan (Renaud et al., 2019), PLINK (Chang et al., 2015; Purcell et al., 2007), RepeatMasker (Smit et al., 2013), RepBase (Bao et al., 2015; Storer et al., 2021), RepeatModeler (Flynn et al., 2020), Tandem Repeats Finder (Benson, 1999), and bedtools (Quinlan & Hall, 2010) (Appendix S1). For each species, we estimated nucleotide diversity (*π*, all acronyms are reported in Appendix S2 - Table S2), Tajima’s D, heterozygosity (*θ*), and inbreeding coefficient based on heterozygosity (F) and runs of homozygosity (F_ROH_) (Appendix S1). Species-level effective population size (*N*_e_) was taken from historical estimates obtained with G-PhoCS (C. Li et al., 2021) (Appendix S1). To characterize within-species population structure, genome-wide SNP datasets were analysed using complementary multivariate and clustering approaches (Alexander & Lange, 2011; Jombart & Ahmed, 2011; Swofford et al., 2002)(Appendix S1).

Genetic load was evaluated using complementary evolutionary conservation- and annotation-based approaches. Following quality filtering, variants were polarized using both *S. typhle* and *H. abdominalis* as outgroup species to infer ancestral and derived alleles for genetic load analyses (Appendix S1). Evolutionary conservation was assessed using GERP scores (Davydov et al., 2010). Here, for each individual, sum of GERP scores of all alleles carried in heterozygous (masked genetic load) and homozygous state (realized genetic load), and total genetic load (sum across all heterozygous genotypes plus twice the sum across all homozygous derived genotypes) were calculated from polarized variants following published approaches, and deleterious variants were classified into low-, moderate-, and high-impact categories according to their GERP scores (Appendix S1). Functional effects of polarized variants were further annotated using SnpEff (Cingolani et al., 2012) and the *H. erectus* genome annotation (C. Li et al., 2021). Here, variants were classified according to their predicted functional consequences, and the numbers of synonymous, missense, and high-impact mutations in heterozygous (masked genetic load) and homozygous state (realized genetic load) were quantified for each individual. Load estimates were weighted by the number of called genotypes in each individual (Appendix S1).

We tested relationships among species-level *θ*, F_ROH_, genetic load (total GERP-based load), and *N*_e_ using phylogenetic generalized least squares models (PGLS) (Freckleton et al., 2002) and Pagel’s *λ* (Pagel, 1999) estimated by maximum likelihood. Robustness was assessed using bootstrap resampling, alternative model and metric specifications, Bayesian phylogenetic mixed models, and leave-one-species-out analyses (Appendix S1). Additional PGLS models examined which component (masked or realized) of genetic load underlies the associations of total GERP-based load, and whether recent inbreeding was linked to *N*_e_ and expressed genetic load (Appendix S1). We further examined the relationships with Tajima’s D and F and the four main genetic indicators and their consistency (Appendix S1). To explore the relationship between genetic health and conservation status, species-level genetic metrics were compared across IUCN Red List category, with comparisons interpreted descriptively due to uneven species representation. Data Deficient and Not Evaluated species were shown separately and not treated as ordered extinction-risk categories.

To integrate complementary genetic metrics, individual-level estimates were first averaged by species. Eight genetic indicators— *N*_e_, *π*, *θ*, Tajima’s D, masked and realised GERP-based weighted genetic load, F and F_ROH_ —were standardized and aligned so that higher values indicated better genetic status (Appendix S1). Missing GERP-based genetic-load values for *H. abdominalis*, used as an outgroup for ancestral allele polarisation, were replaced with the corresponding mean across species. Multicollinearity among these indicators was assessed using correlation coefficients (Kendall, 1938) and variance inflation factors (VIF) (Marquardt, 1970), with no problematic redundancy detected (all VIF values < 3.78). The eight indicators were combined into an equally weighted Genetic Index (GI), subsequently normalised across species to a scale of 0–1 (details in Appendix S1). The GI orientation was reversed to align with SRI and PI, such that higher GI values indicated lower *N*_e_, reduced genetic diversity, greater inbreeding, and higher genetic load, i.e., more genetically vulnerable species. Then, GI values then assigned uniformly across each species’ distribution, assuming spatial genetic homogeneity. Although this approach and *H. abdominalis* imputation of genetic load values represents considerable simplifications, they provide a pragmatic approach given the currently available species-level genomic data.

### Integrated area-based conservation prioritization and protected-area gap analyses

To evaluate how effectively existing protected areas (PAs) represent complementary dimensions of seahorse biodiversity, we conducted spatial conservation gap analyses using species richness, phylogenetic diversity and endemism, genetic vulnerability, and their integrated representation. These analyses quantified the proportion of each biodiversity feature occurring within the global PA network, the type of PAs (governance category) contributing to their protection, and identified gaps in current conservation coverage (Appendix S1).

Protected area boundaries were obtained from the World Database on Protected Areas (WDPA) (UNEP-WCMC, 2019). To estimate overall protection coverage while avoiding double counting, overlapping protected areas were dissolved into a single global protected-area layer. Analyses of individual governance categories (Appendix S2 -Tables S5-S39) were performed using the original WDPA database, allowing the relative contribution of different protected-area designations to be evaluated independently (Appendix S1). Protection coverage was quantified by overlaying the PA layers with the binary habitat suitability maps of each species and with the SRI, PI, and GI. For each feature, we calculated both the overall proportion represented within protected areas and the relative contribution of different governance categories (Appendix S1).

To integrate the complementary biodiversity facets within a unified spatial prioritization framework, we calculated an Integrated Index (INI) by summing SRI, PI and GI. The resulting INI was normalized to a scale between 0 and 1, with higher values indicating greater overall conservation priority, i.e., regions with higher species richness, higher phylogenetic value, and more genetically vulnerable species (Appendix S1). We quantified the spatial overlap among SRI, PI and GI, and between these indices and INI, by averaging overlap estimates across different statistical thresholds (see Appendix S1), considering only pixels exceeding each threshold. Binary rasters were summed to identify areas covered by one, two or all three indices. The area covered by each index and their pairwise spatial overlap were then calculated in ArcGIS Desktop v10.8 (Appendix S1). To evaluate the robustness of the INI spatial pattern to data completeness across facets, we compared the INI derived from all 35 species with that based on the 18 species with complete ecological, phylogenetic and genetic data (Appendix S2 - Table S1). We assessed differences between the two maps using paired Wilcoxon tests (Wilcoxon, 1945) and Spearman’s rank correlation, and compared their spatial autocorrelation patterns using global and local Moran’s I (Anselin, 1995; Getis, 2007). Local cluster agreement was further quantified using percentage agreement and Cohen’s κ (Cohen, 1960). Further methodological details are provided in Appendix S1.

Conservation gap analyses were conducted at two complementary levels. First, protection coverage was quantified for each species individually by calculating the proportion of its predicted distribution falling within protected areas and identifying the governance categories contributing to that protection. Second, conservation coverage was evaluated for each biodiversity index (SRI, PI, GI, and INI). To capture how protection coverage varies across the gradient of each index, values were binned into ten equal intervals. Protection coverage and the contribution of different governance categories were then calculated independently for each interval, enabling assessment of whether areas of increasing biodiversity value receive proportionally greater protection (Appendix S1).

### Integrated species-based conservation prioritization

To identify species requiring priority conservation attention, we quantified evolutionary distinctiveness and composite vulnerability and integrated them in the vulnerability weighted evolutionary distinctiveness index (AED) (Soares et al., 2023). Evolutionary distinctiveness (ED) was computed as Fair Proportional Distinctiveness on the UCE-based ultrametric phylogeny described above (Appendix S1). Ecological vulnerability (ECO) was measured as PA coverage, min–max rescaled to [0,1] across all species with available PA data and inverted so that higher values indicate lower protection. Genetic vulnerability was measured using the GI metric described above, which was already min–max normalised and oriented to have higher values indicating higher genetic vulnerability. The composite vulnerability score (*v*) was calculated as the equally weighted mean of ecological and genetic vulnerability, bounded between 0 and 1. AED was then calculated as AED = *v* × ED, with higher values indicating species that combine greater evolutionary distinctiveness with higher composite vulnerability.

The primary AED analysis was conducted using a dataset including 39 species for which at least one of the three facets was available (Appendix S2 – Table S1). To account for missing facet values, we generated 1,000 imputations per missing facet by random draws from its observed distribution. Species were subsequently summarised by median AED rank, 95% rank interval and probability of ranking among the top 10 species (P(top 10)). Conservation priority was classified as robust (≥0.90), likely (0.50–0.89), possible (>0–0.49) or low (0). We assessed the robustness of the primary analysis using two additional datasets. First, an intermediate dataset, comprising 31 species with at least two available facets, was analysed to evaluate whether prioritisation patterns were consistent when more empirical information was available. Second, the complete dataset, comprising 18 species with all three facets available, was used as a validation of the imputation-based results. For this dataset, we compared observed AED rankings with those obtained through imputation. We additionally tested the sensitivity of species rankings to alternative PA scaling by recomputing AED under four PA transformations (Appendix S1) and comparing the resulting rankings, Spearman correlations and IUCN metrics and performed a leave one facet out validation. To account for potential sister-species effects in the ultrametric phylogeny, all sister-species pairs were identified *a priori* and assigned a unique pair identifier (Appendix S1; Appendix S2 - Table S3).

To evaluate the association between AED and IUCN conservation status, we calculated Spearman’s and Kendall’s correlation coefficients between AED and ordinal IUCN categories, as well as the area under the receiver operating characteristic curve (AUC) for discriminating threatened from non-threatened species. Confidence intervals (95%) were estimated using stratified bootstrap resampling, preserving the observed proportions of threatened (Vulnerable, Endangered, Critically Endangered) and non-threatened (Least Concern, Near Threatened) species, and obtained permutation-based P values for Spearman’s rank correlation, Kendall’s rank correlation, and AUC. To assess the robustness of the observed associations, we conducted leave-one-species-out and leave-one-sister-pair-out analyses to determine whether the results were driven by individual species or sister pairs. Multiple testing was corrected across the six IUCN-related tests using the Benjamini–Hochberg procedure. These analyses were conducted across the primary, intermediate and complete datasets, both using the full species sets and sister-collapsed subsets retaining the more vulnerable member of each pair. Further methodological details are provided in Appendix S1.

## Results

Building on available data (Appendix S2 - Table S1, S4), we investigated global seahorse biodiversity patterns across ecological, phylogenetic and genetic facets, both individually and jointly (Fig. 1). We asked how well current protected areas and IUCN conservation status reflect each facet, and whether combining them changes the identification of priority areas and species. For area-based prioritization, each facet was summarised as a normalised 0–1 index (Species Richness Index, SRI; Phylogenetic Index, PI; Genetic Index, GI), and the three were combined in an Integrated Index (INI). For species-based prioritisation, ecological vulnerability (inverted protected area coverage) and GI (representing genetic vulnerability) were averaged into a composite vulnerability score (*v*) and combined with evolutionary distinctiveness (ED) in the vulnerability-weighted evolutionary distinctiveness index (AED)(details in Appendix S1).

### Limited protection of seahorse ranges and species richness

Species distribution models for 35 species, including two modelled here (*H. algiricus* and *H. tristis*) (Appendix S3 - Table S1-S2, Fig. S1-S4), showed pronounced spatial variation in seahorse distributions, with taxonomic diversity (SRI) concentrated in the tropical Indo-West Pacific (Fig. 2a-b). On average, only 7.8% of the total modelled suitable areas (ca. 9 million km^2^) fell within protected-areas, and coverage varied widely among species (Appendix S2 - Fig. S1-S11). It was highest for range-restricted species such as *H. fisheri* (92.1% of 1,857 km^2^), *H. planifrons* (58.8% of 3, 671 km^2^), *H. denise* (45.8% of 1,764 km^2^), *H. bargibanti* (41.9% of 27,194 km^2^) and *H. whitei* (35.0% of 72,895 km^2^), whereas 25 of 35 species, including several threatened taxa, had less than 20% of their range protected, with *H. capensis* (3.9% of 513 km^2^), *H. trimaculatus* (3.5% of 1,910,351 km^2^), *H. mohnikei* (2.3% of 1,205,172), *H. kelloggi* (2.3% of 833,112 km^2^), and *H. patagonicus* (0.9% of 597,050 km^2^) showing the lowest levels of protection (Appendix S2 - Fig. S1). Coverage was not aligned with IUCN extinction risk: Least Concern or Data Deficient species were often better represented within protected areas (25% on average) than Near Threatened, Vulnerable or Endangered species (11% on average) For example, *H. fisheri* (Least Concern) had more than 90% of its predicted range protected, while *H. patagonicus, H. kellogi, H. mohnikei, and H. trimaculatus* (Vulnerable) had less than 4% (Appendix S2 - Fig. S1, Table S1).

**Fig. 2.**
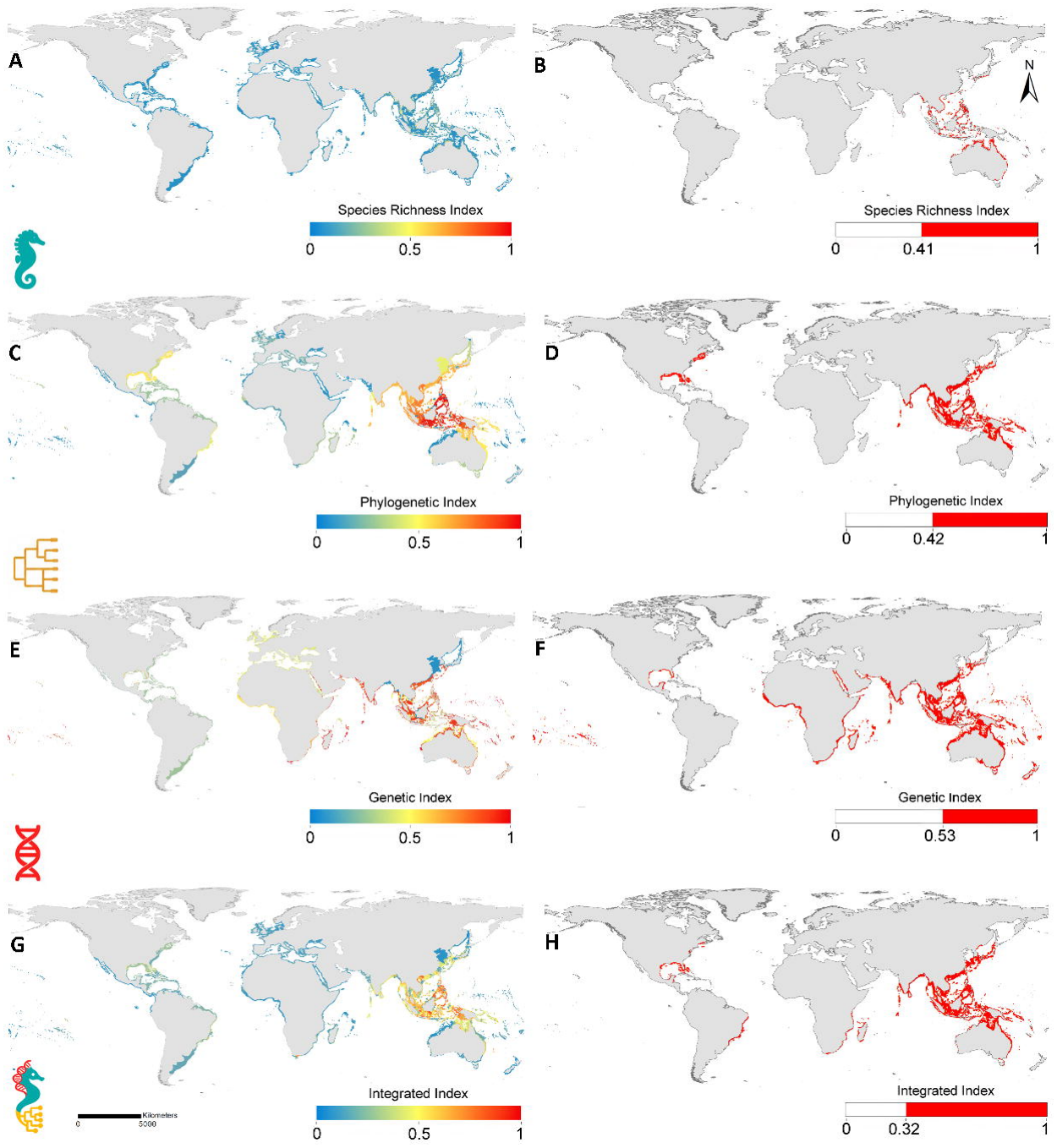
Global distribution of the Species Richness Index (SRI, A–B), Phylogenetic Index (PI, C–D), oriented Genetic Index (GI, E–F), and Integrated Index (INI, G–H) across all analysed seahorse species. Panels A, C, E and G show the respective indices as continuous maps, whereas panels B, D, F and H show their corresponding binary maps, distinguishing areas of low (0, white) and high (1, red) conservation priority. Across all indices, higher scores indicate greater conservation priority, reflecting higher species richness (SRI), greater phylogenetic diversity and endemism (PI), poorer genetic health (GI), and greater integrated vulnerability (INI). The associated high-resolution raster (.tif) files are provided in the archive (see Data Availability) to allow detailed inspection of specific regions.

Protection also did not follow species richness (SRI) consistently. SRI displayed a marked latitudinal pattern, with tropical coastal ecosystems supporting the greatest concentration of seahorse species and progressively declining toward subtropical and temperate regions (Fig. 2a-b). SRI peaked in the tropical Indo-Pacific region, particularly throughout the Coral Triangle, including the coastal waters of Indonesia, the Philippines, Malaysia, Papua New Guinea, and the Solomon Islands, with secondary hotspots in northern Australia and adjacent areas of the western Pacific (Fig. 2a-b). Moderate SRI values occurred along parts of the Caribbean, the Gulf of Mexico, and the eastern coast of South America and central and southern Africa (Fig. 2a-b). Protected-areas coverage increased with SRI up to six to eight co-occurring species (ca. 21%) but decreased in cells with nine co-occurring species (<1%) and was nil for cells with ten (Fig. 2a-b; Appendix S2 - Fig. S2-S12a). Protected coverages were represented by relatively few governance designations: Marine Parks, World Heritage Sites, National Parks, UNESCO Man and the Biosphere Reserves, Marine Protected Areas, Coastal and Small Island Park, and Ramsar Sites, whereas most other categories contributed less than 1% each (Appendix S2 – Table S5–S39; Appendix S4 – Table S1-S9).

### Evolutionary history is only partly captured by species richness

Phylogenetic analyses across 27 seahorses with available IUCN range polygons revealed distinct spatial patterns in the global distribution of seahorse evolutionary history (Appendix S2 – Fig. S13), broadly consistent with a previous study that analyzed these patterns across the syngnathid family as a whole (Stiller et al., 2022). Phylogenetic diversity (PD) broadly tracked SRI, peaking in the Central Indo-Pacific around Southeast Asia and northern Australia, with further high values in the Gulf of Mexico and parts of the western Atlantic, where SRI was lower (Appendix S2 – Fig. S13a). These regions hold a large representation of phylogenetically distinct lineages and account for the highest values of accumulated evolutionary history across the genus. Phylogenetic endemism (PE) followed a markedly different pattern, with its highest values in species-poor regions: South Africa driven by the endemic *H. capensis*, Lord Howe Island reflecting *H. jugumus*, Western Australia associated with *H. subelongatus,* and the Beibu Gulf corresponding to *H. casscsio* (Appendix S2 – Fig. S13b). These regions are characterized by the presence of geographically restricted lineages contributing disproportionately to local evolutionary uniqueness. Northern Australia combined high PD and PE and may represent a relevant conservation priority, whereas other regions with high phylogenetic diversity had relatively low PE as they held multiple widespread lineages rather than localized evolutionary distinctiveness (Appendix S2 – Fig. S13). At the area level, only 70% of the taxonomically richest cells (>4 species, using the SRI-derived threshold) overlapped with high-PD cells (>50), while just 2% overlapped with high-PE cells (>0.5). Thus, prioritizing areas based on SRI alone would largely overlook geographically restricted evolutionary history associated with endemic species. Combining PD and PE into the integrated Phylogenetic Index (PI), values were highest in the Coral Triangle, intermediate along the western Pacific coast of East Asia, the Bay of Bengal, the Caribbean, Gulf of Mexico/Americas and the eastern USA coast, and low in temperate regions, including southern Africa, Europe, and New Zealand (Fig. 2b-c). These findings suggest that, although lineage diversity is concentrated in the poorly protected Indo-Pacific, species richness hotspots only partly represent evolutionary history and uniqueness, suggesting additional potential conservation priorities beyond those inferred from ecological data alone (Fig. 2a-d; Appendix S2 – Fig. S13a,b).

Protected-area coverage varied among PI classes from 2.0% to 15.6% without increasing with PI. It was highest in the 0.1–0.2 class (15.6%), lowest in the 0.3–0.4 class (2.0%), and only 2.8% in the 0.8–0.9 class (Appendix S2 - Fig. S12b). The type of protection shifted along the PI gradient. Low-PI areas (0.0–0.3) were covered mainly by broad terrestrial and coastal designations, such as Ramsar Sites, Birds Directive Special Protection Areas and Biosphere Reserves. High-PI areas (0.7– 1.0) were covered mostly by marine-focused designations, including Marine National Parks, Locally Managed Marine Areas and Marine Nature Reserves (Appendix S4 – Table S10-S19).

### Weak alignment of genetic vulnerability with the other facets and IUCN status

Genetic diversity (nucleotide diversity *π* and heterozygosity *θ*), inbreeding (coefficients based on heterozygosity F and runs of homozygosity F_ROH_), Tajima’s D, and genetic load (total, masked and realised components based on GERP and SNPEff) varied widely across the 21 seahorse species with whole-genome sequences in multiple individuals, with contrasting profiles within IUCN categories (Fig. 3a-e; Appendix S2 - Table S1, S4, Fig. S14-S17). Effective population size (*N*_e_) was lowest in *H. fuscus* and highest in *H. erectus* and *H. mohnikei* (Fig. 3b). Ongoing admixture was detected between *H. casscsio* and *H. fuscus* (Appendix S2 - Fig. S18-S23), and all species were treated as single populations (details in Appendix S1; Appendix S2 - Fig. S21-S22).

**Fig. 3.**
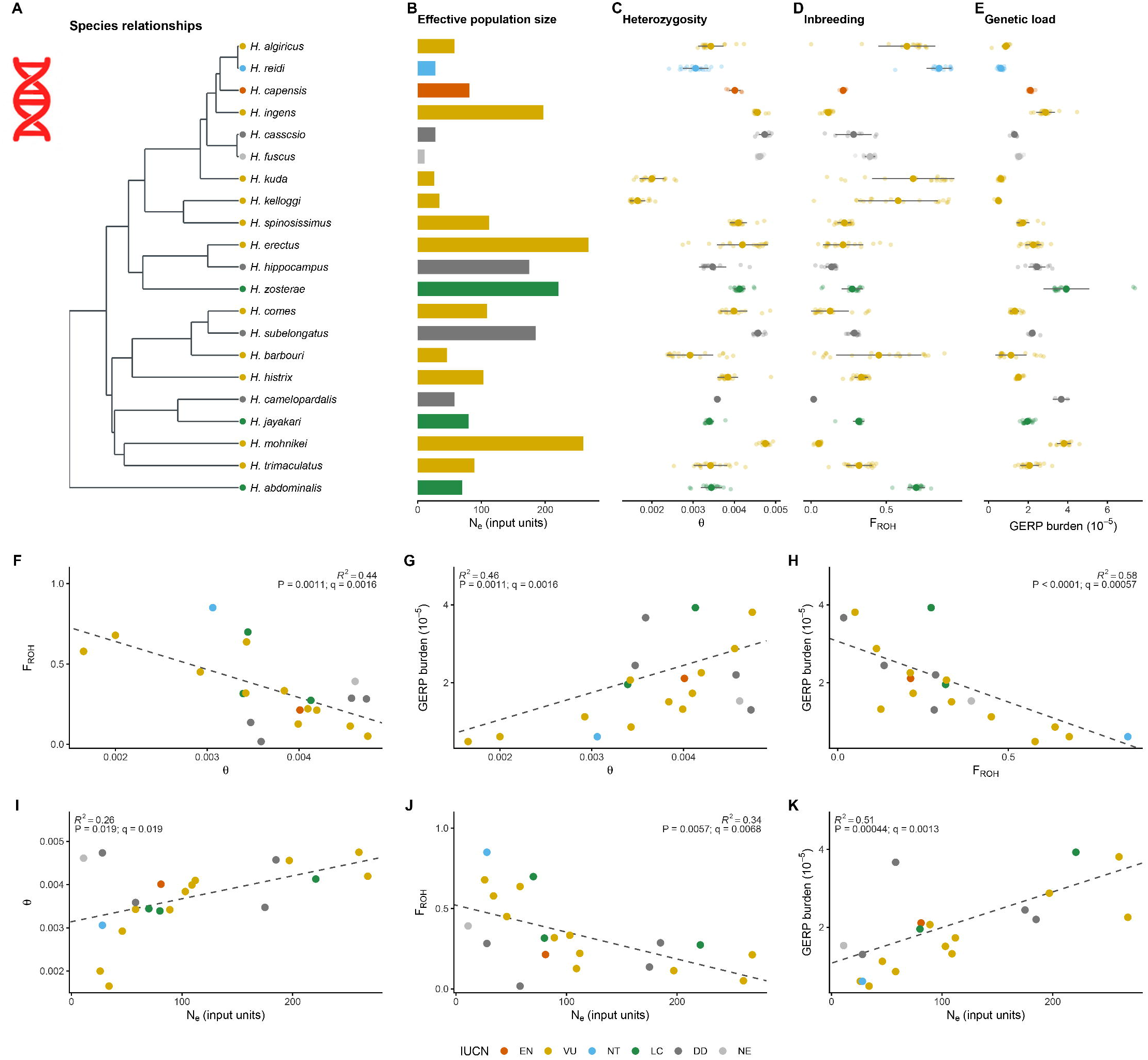
Variation and phylogenetic associations among genetic indicators across seahorse species. (A) Species-level phylogeny from (C. Li et al., 2021), with its original topology and branch lengths. (B) Effective population size (*N*_e_), shown as species-level bars on the original scale. (C-E) Individual genome-wide heterozygosity (*θ*; C), inbreeding (F_ROH_; D), and weighted total GERP-based genetic load (E). The missing entry for *H. abdominalis* in panel e indicates unavailable data, as this species served as the outgroup, rather than representing a zero total genetic load. Small translucent points represent individuals, large points represent species means, and horizontal bars indicate ±1 standard deviation. All upper panels (A-E) share the same phylogenetic species order. (F-K) Species-level PGLS associations between F_ROH_ and *θ* (F), total GERP-based genetic load and *θ* (G), total GERP-based genetic load and F_ROH_ (H), *θ* and *N*_e_ (I), F_ROH_ and *N*_e_ (J), and total GERP-based genetic load and *Ne* (K). Dashed lines show fitted PGLS relationships and are drawn only for associations with q-values < 0.05. Each panel reports R², the unadjusted P-value and the Benjamini–Hochberg-adjusted q-value. The GERP axis labels are expressed in units of 10⁻⁵. Estimated Pagel’s λ and number of species per model: (F) λ = 0.38, n = 21; (G) λ = 1.00, n = 20; (H) λ = 0.78, n = 20; (I) λ ≈ 0, n = 21; (J) λ ≈ 0, n = 21; (K) λ = 0.98, n = 20; λ ≈ 0 denotes the lower bound of 10⁻⁶. Standardized slopes are given in Appendix S2 - Table S40. Colours indicate IUCN Red List categories: EN, Endangered; VU, Vulnerable; NT, Near Threatened; LC, Least Concern; DD, Data Deficient; and NE, Not Evaluated.

F_ROH_, *π*, *θ*, Tajima’s D and genetic load varied among species and showed no clear association with the IUCN status (Fig. 3e; Appendix S1; Appendix S2 - Fig. S14d-S17, S25-S26). Most species showed low-to-moderate autozygosity (F_ROH_ 0–0.35), whereas *H. abdominalis, H. algiricus, H. barbouri, H. kelloggi, H. kuda,* and *H. reidi* had more than half of their genomes within runs of homozygosity (Fig. 3d). Short runs (0.05–0.1 Mb), consistent with prolonged historical demographic contractions, dominated across species, whereas intermediate and long runs were progressively less abundant (Appendix S2 - Fig. S24). ROH longer than 1 Mb covered a small proportion of the genome in most species; species-mean F_ROH_>1Mb exceeded 0.05 only in *H. reidi* and *H. abdominalis*, indicating an additional recent inbreeding component, although individuals of some other species exceeded this value (Appendix S2 - Fig. S15d). Although sequencing coverage did not appear to influence F_ROH_, estimates based on short ROH may be particularly sensitive to SNP density and ascertainment bias and overestimated when species are mapped to a single reference genome and analysed jointly in a multispecies VCF. Total GERP-based genetic load was highest in *H. zosterae* (Least Concern), followed by *H. mohnikei* (Vulnerable) and *H. camelopardalis* (Data Deficient), and lowest in *H. kelloggi* (Vulnerable) (Fig. 3e). Individual masked load (deleterious alleles in heterozygous state) exceeded realised load (homozygous derived deleterious variants) across species and was positively associated with *N*_e_, whereas realised load did not (Appendix S1; Appendix S2 - Fig. S15b-c,g,j, S25). SnpEff-based estimates showed broadly concordant patterns (Appendix S2 - Fig. S26). After accounting for phylogenetic relationships and multiple tests, species with larger *N*_e_, higher genetic diversity and lower inbreeding carried a higher total genetic load, i.e., species retaining diversity also harbour substantial putatively deleterious mutations (Fig. 3g-k; Appendix S1). These associations were robust to resampling individuals within species, alternative model specifications, and to the removal of any single species (Appendix S1; Appendix S2 – Table S40). The *N*_e_–*θ* association was more sensitive (Appendix S1). The associations with total genetic load were driven by its masked component (Appendix S1; Appendix S2 – Fig. S15e-g, Table S41). Masked load increased with *θ* (R² = 0.46, q = 0.0026) and *N*_e_ (R² = 0.51, q = 0.0017) and decreased with F_ROH_ (R² = 0.59, q = 0.0006), whereas realised load was not associated with *θ*, F_ROH_ or *N*_e_ (R² ≤ 0.05, q ≥ 0.45; Appendix S1; Appendix S2 – Fig. S15h-j,Table S41). Tajima’s D was predominantly negative in all species (species means −2.2 to −0.1; Appendix S1; Appendix S2 – Fig. S16b), and not associated with *N*_e_ (R² = 0.02, q = 0.51) or *θ* (R² = 0.10, q = 0.51), nor did it vary with F_ROH_ (R² = 0.07, q = 0.51) or total GERP load (R² = 0.04, q = 0.51; Appendix S2 - Fig. S16c-f). Alternative estimators corroborated the metrics used in the main analyses (Appendix S1; Appendix S2 - Fig. S17e-d). Genetic profiles overlapped across IUCN Red List categories, with threatened species spanning a broad range of *N*_e_, *θ*, F_ROH_ and total GERP-based genetic load values (Fig. 3c-d; Appendix S1; Appendix S2 - Fig. S14-S17).

The eight main species-level genetic metrics were combined into the integrated Genetic Index (GI), min–max scaled to 0–1 and oriented like SRI and PI where higher values indicate higher vulnerability (Appendix S1). GI spatial distribution (Fig. 2e-f) differed from species richness (SRI, Fig. 2a-b) and phylogenetic (PI, Fig. 2c-d) patterns. The Coral Triangle combined the highest richness and PI with the highest GI, suggesting that many of the world’s tropical seahorse populations or species occur in areas characterized by comparatively poor genetic status, highlighting these regions as priorities for conservation strategies aimed at maintaining the evolutionary potential and adaptive capacity of the genus. High GI also occurred in the southern Africa, Madagascar, the Gulf of Mexico/Americas, and the western Indian Ocean. The lowest GI values were largely confined to temperate regions of lower taxonomic richness, including the eastern coastal areas of China, Russia, and Japan, smaller areas of India, Myanmar, and Thailand, as well as the eastern and western coasts of North and South America (Fig. 2e-f). Protected-area coverage varied irregularly among GI classes, from 31.2% (GI 0.7–0.8) to 0% (0.1–0.2), with 3.0% in the 0.9–1.0 class, with areas showing reduced genetic diversity, elevated inbreeding or increased genetic load not consistently receiving greater protection (Appendix S2 – Fig. S12c). GI classes showed heterogeneity also in PA governance categories: low-GI areas (0.0–0.3) were mainly managed by World Heritage Sites, Ramsar Sites, Marine Parks, Marine Protected Areas, and Environmental Protection Areas, whereas high-GI areas (0.7–1.0) were predominantly covered by UNESCO Man and the Biosphere (MAB) Biosphere Reserves, Resource Use Reserves, and National Parks, with Marine Parks and Ramsar Sites also remaining prominent (Appendix S4 – Table S20-S28).

### Integrated spatial conservation priorities and conservation gaps

The area-based Integrated Index (INI), combining SRI, PI and GI, was highest in the Coral Triangle, with elevated values extending into northern Australia, the adjacent western Pacific and South Africa (Fig. 2g-h). The Caribbean Sea and Gulf of Mexico/America, and eastern coast of South Americas and Africa, and Madagascar formed secondary hotspots with substantially lower values, and temperate coasts had the lowest values. In the main hotspot, high species richness and substantial evolutionary history coincided with elevated genetic vulnerability (Fig. 2g-h). Several regions such as Gulf of Mexico/America, India, Sri-Lanka, South Africa, Lord Howe Island and Hainan with relatively low species richness (Fig. 2a-b) emerged as relevant INI priorities owing to their evolutionary distinctiveness or genetic vulnerability (Fig. 2g-h).

The SRI, PI and GI indices differed markedly in spatial extent: GI covered the largest area (3,487,195 km²), followed by PI (3,025,348 km²), whereas SRI identified a much smaller area (49,220 km²)(Appendix S2 – Fig. S29-S30). Areas identified by only one index covered approximately 1,739,767 km² (further details in Appendix S1; Appendix S2 – Fig. S28-S29a,b,c), predominantly reflecting GI areas. Areas shared by two indices covered approximately 2,365,139 km² (Appendix S1; Appendix S2 – Fig. S28), and areas shared by all three covered 30,573 km², mainly in the Coral Triangle and adjacent shelf seas. Pairwise overlap revealed strong spatial correspondence between GI and PI, whose intersection covered 2,377,543 km² (68.18% of GI and 78.59% of PI) whereas most of SRI area lay within GI (75.64%) and PI (85.50%) (Appendix S1). Their spatial overlap suggests that some regions consistently emerge as priorities across different biodiversity facets, whereas others are highlighted by only one or two indices (Appendix S1). The suitable area identified by INI covered 2,877,085 km² of which 84.66% overlapped PI, 76.15% GI and 1.59% SRI (Appendix S1; Appendix S2 – Fig. S29d). INI spatial patterns based on 18 and 35 species were broadly consistent (Fig. 2g-h; Appendix S1; Appendix S2 – Fig. S29d-S30).

Protected-area coverage varied little among INI classes (0–8.5%) and did not increase towards higher values (Appendix S2 – Fig. S31). It was highest in the 0.2–0.3 class (8.5%) and the 0.7–0.8 class (7.8%), falling to 4.7% in the 0.8–0.9 class, and 0% in the highest class (0.9–1.0). Areas with low and high INI values were covered by distinct protected-area categories. Low-INI areas (0.0– 0.3) were protected mainly by terrestrial and coastal designations, such as World Heritage Sites, Ramsar Sites, National Parks and European Birds and Habitats Directive sites. High-INI areas (0.7– 1.0) were protected mainly by Coastal and Small Island Parks, Marine National Parks, Protected Landscapes and Seascapes, Nature Reserves and Locally Managed Marine Areas (Appendix S4 – Tables S29–S37).

### Integrated species conservation ranking

Integrating evolutionary distinctiveness (ED) with ecological (ECO) and genetic (GI) composite vulnerability (*v*) into the AED index identified species-based conservation priorities in 39 *Hippocampus* species, including taxa with incomplete data (Fig. 4, Appendix S2 - Table S42). The highest-ranked species were *H. pontohi*, *H. jugumus, H. abdominalis, H. trimaculatus,* and *H. kelloggi*, followed by *H. camelopardalis, H. jayakari, H. breviceps, H. bargibanti,* and *H. denise*. Of the 39 species, six were classified as robust priorities (P(top 10) ≥ 0.90), two as likely, 13 as possible and 18 as low (Fig. 4). Notably, the Data Deficient species *H. jugumus* ranked among the highest-priority species despite incomplete facet coverage. The four species ranked highest in the complete set are all within the top six of the extended set (Fig. 4; Appendix S2 - Fig. S32, Table S43).

**Fig. 4.**
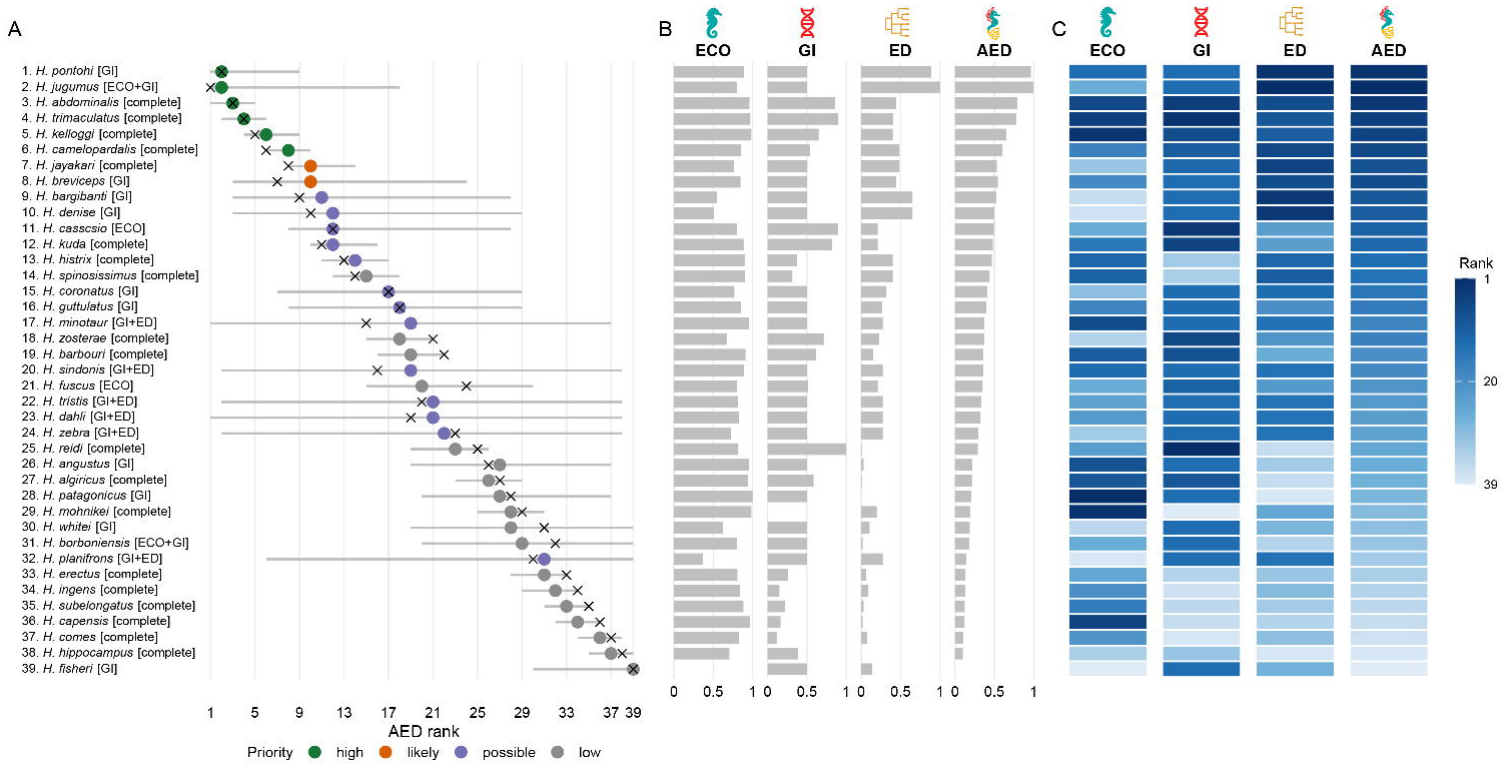
Species-based integrated prioritisation. (A) Final integrated ranking of the 39 species with at least one measured facet, ordered by median AED rank over 1000 imputation draws. Coloured dot, median rank; horizontal grey bar, 95% rank interval (imputation uncertainty); black cross, rank of the mean substituted point estimate (AED = v × ED, in which each missing facet is set to the mean of its observed values — equivalently, the expected value of the distribution from which the stochastic imputation draws); dashed line, top-10 boundary. The bracket after each species name gives the facet(s) that had to be imputed (complete = all three measured; ECO = ecological vulnerability, GI = genetic vulnerability, ED = phylogenetic distinctiveness, or a combination for two imputed facets). Dots are coloured by priority status, which bins P(top 10) — the proportion of the 1000 draws in which the species falls in the top ten — into four classes: high (P ≥ 0.90, green), likely (0.50 ≤ P < 0.90, orange), possible (0 < P < 0.50, purple), and low (P = 0, grey). (B) Min-max normalised values of ECO, GI, ED, and AED for each species. (C) Rank of each species on the four criteria, encoded as cell fill: dark blue = rank 1 (highest conservation priority), light blue = rank 39 (lowest conservation priority). In (B) and (C), ECO and GI are oriented and normalised in the AED pipeline; ED and AED are min-maxed for plotting only, with the ordering preserved. For species with an imputed facet, the missing ECO, GI, or ED value is plotted at its pool mean — the expected value of the distribution from which the AED draws are taken — so every species has a continuous value on each criterion. Sisters share ED by construction (ultrametric tree). The complete case reference is provided in Appendix S2 - Fig. S32.

Integration changed species ranking relative to each facet alone. The AED top-ten overlapped with the ED top-ten in 9–10 of 10 slots in every variant, with the GI top-ten in 4–9 of 10, and with the ECO top-ten in only 3–8 of 10 (Appendix S2 – Table S44). The largest upward shifts were observed in *H. reidi* (+6) and *H. algiricus* (+5), whereas *H. comes* (−5) and *H. camelopardalis* (−3) declined. Similar changes occurred in the two-facet analysis, with *H. reidi* (+9), *H. patagonicus* (+8) and *H. algiricus* (+7) rising, and *H. fisheri* (−11) and *H. denise* (−7) falling (further details in Appendix S1). Species with comparatively high *v* rose despite less exceptional ED (*H. reidi, H. algiricus, H. patagonicus*), whereas species with lower *v* declined despite their evolutionary distinctiveness (*H. comes, H. fisheri,* and *H. denise*). Because no single facet explained the magnitude of reordering, the change in priorities reflects ED and the vulnerability components acting together rather than any one facet driving the reordering alone (Appendix S1; Appendix S2 – Table S44). Collapsing sister species did not alter the highest priority group and caused smaller rank shifts than data integration (Appendix S1; Appendix S2 - Table S43, S45). AED was not positively associated with IUCN Red List status in any dataset (Appendix S1; Appendix S2 - Table S42). These results were robust to imputation tests and alternative PA scaling (details in Appendix S1).

## Discussion

Conservation strategies are increasingly expected to safeguard not only present-day species diversity but also the evolutionary processes that underpin their long-term viability under accelerating environmental change, a shift made more feasible by the growing availability of phylogenetic and genetic data. We investigate whether incorporating these additional perspectives changes conservation priorities meaningfully (Fig. 1). In seahorses, ecological, phylogenetic and genetic facets were only partly congruent, and none was consistently captured by existing protected-areas or IUCN assessments. Integrating all three facets partially shifted the location of top-priority areas relative to a species richness-only solution. At the species level, ranking species by vulnerability-weighted evolutionary distinctiveness (AED) changed relative to each facet alone and was unrelated to IUCN status. The facets and the area- and species-based priorities they identify are therefore not interchangeable proxies for one another, and where they diverge can be informative for conservation strategies (Andrello et al., 2022; Brum et al., 2017; Daru et al., 2019; Exposito-Alonso et al., 2022; Hanson et al., 2020; Hoban et al., 2022; Mazel et al., 2018; Nielsen et al., 2023).

Current protection strategies provide limited and uneven coverage of the conservation needs identified here in seahorses. Protected-area networks capture only a limited proportion of predicted species ranges, and coverage was unrelated to the IUCN status. Most species have less than 20% of their range covered; the few species exceeding 30% of protected distributions are mostly range-restricted (e.g., *H. fisheri* endemic to Hawaii), suggesting that higher coverage reflects small ranges rather than protection of widespread, exploited species. Coverage also weakened where species richness was highest. This mismatch may partly reflect protected-area networks being designed around broader conservation objectives rather than seahorses-specific requirements, and nominal coverage likely overstates the benefit, since several designations still permit activities that degrade seahorse habitat (Peiffer et al., 2024; Roessger et al., 2022). Additionally, protected-areas can help raising local seahorse abundance, yet outcomes vary depending on enforcement, habitat condition and indirect ecological effects such as predator release (Harasti et al., 2014).

Species richness (SRI) tracked Phylogenetic Diversity (PD) at the richest sites (70% of the richest cells were also high-PD cells), although it flagged only 1.4% of the area flagged by the integrated Phylogenetic Index (PI), with both peaking in the Coral Triangle and wider Southeast Asia – a renowned global center of marine biodiversity due to its complex geological history, extensive shallow continental shelves, habitat heterogeneity and repeated Pleistocene sea-level fluctuations that promoted diversification across numerous marine taxa (Huang et al., 2025; Ludt & Rocha, 2015) – but not phylogenetic endemism (PE). Species-poor regions such as South Africa, Lord Howe Island, Western Australia and the Beibu Gulf held disproportionate concentrations of geographically restricted evolutionary history, consistent with the long-standing view that species counts alone do not fully capture evolutionary distinctiveness (Brum et al., 2017; Faith, 1992; Mazel et al., 2018). This core-edge contrast fits a museum-and-cradle pattern, with the Central Indo-Pacific accumulating and retaining lineages while more peripheral regions harbour isolated, locally diversified ones (Bowen et al., 2016; Stiller et al., 2022), both crucibles of evolutionary potential. Because endemism hotspots hinge on few lineages, protecting them is as much a species-level as an area-level decision. Australia combines both high phylogenetic diversity and endemism, reflecting its importance in seahorse evolutionary history (Stiller et al., 2022). Evidence for bidirectional dispersal between temperate Australasia and the Central Indo-Pacific challenges a predominantly tropical-to-temperate diversification model and highlights the evolutionary importance of temperate regions (C. Li et al., 2021; Stiller et al., 2022). Rapid diversification during the Middle Miocene Climate Transition further suggests that these evolutionary hotspots may be sensitive to ongoing environmental change. Such evolutionary hotspots are also poorly protected, and many coincide with intense fishing pressure and coastal development (Pollom et al., 2021; Zhang & Vincent, 2019).

Genetic health was the facet least predictable from the others, corresponding only weakly with ecological patterns or IUCN extinction-risk assessments (Fig. 2 and 3; Appendix S2 - Fig. S14). This mismatch is increasingly documented across terrestrial and marine taxa (Gardiner et al., 2026; Garner et al., 2020; Manel et al., 2020; Schmidt, Hoban, Hunter, et al., 2023). Several species classified as Least Concern or Data Deficient showed a relatively low diversity, high inbreeding or high genetic load while some Vulnerable or Endangered species had comparatively favourable genetic profiles (Fig. 3; Appendix S1; Appendix S2 - Fig. S14-17). This incongruence can be expected since Red List assessments currently evaluate extinction risk primarily from recent range and *census* trends, whereas genetic estimates may reflect the compound effects of demographic history and connectivity over longer timescales (Gardiner et al., 2026; Garner et al., 2020; Schmidt, Hoban, Hunter, et al., 2023). Masked load exceeded realised load across species, suggesting that most putatively deleterious alleles remain concealed in heterozygous form but could be exposed if populations continue to decline and inbreed (Bertorelle et al., 2022). Highly inbred species generally carried lower masked load, and the enrichment of weakly to moderately deleterious variants suggest that purifying selection or drift removed many putatively highly deleterious mutations of proximate concern. However, the positive association between masked load and *N*_e_ (Appendix S2 - Fig. S15) may indicate that species with large populations may hold the most concealed harmful variation, and would be the most exposed if they decline (Bertorelle et al., 2022). Genetic load was also decoupled from genetic diversity in several species, in line with these metrics capturing distinct aspects of genetic vulnerability. Populations may retain high diversity while accumulating deleterious variants that can reduce fitness and adaptive potential (Bertorelle et al., 2022; DeWoody et al., 2021; Mathur & DeWoody, 2021). Genetic load may therefore signal genetic erosion earlier than diversity alone and should be assessed alongside conventional measures of genetic diversity and inbreeding whenever feasible, particularly under recent or rapidly intensifying anthropogenic pressures where genetic consequences lag behind demographic declines (Gargiulo et al., 2025; Pinto et al., 2023). Overall, although many seahorses did not show substantial erosion of genetic health, several species (*H. algiricus, H. barbouri, H. camelopardalis, H. casscsio, H. comes, H. fuscus, H. hippocampus, H. ingens, H. kuda, H. mohnikei, H. reidi, H. subelongatus, H. trimaculatus,* and *H. zosterae*) show increased genetic vulnerabilities – including reduced genetic diversity, elevated inbreeding, and/or increased genetic load – that may compromise future recovery and warrant increased monitoring. Genetic metrics may be particularly relevant to identifying species or populations most vulnerable to future environmental change in taxa with limited dispersal, strong site fidelity and fragmented populations, such as seahorses, where restricted gene flow can constrain the redistribution of genetic variation among populations. Integrating genetic metrics into conservation assessments can therefore provide a more complete evaluation of long-term evolutionary resilience (Andrello et al., 2022; Gardiner et al., 2026; Garner et al., 2020; Hoban et al., 2022; Schmidt, Hoban, Hunter, et al., 2023) and a baseline for monitoring genetically vulnerable species, particularly those currently classified as Data Deficient or Not Evaluated. More detailed species-specific notes and conservation recommendations are available in Appendix S1.

The spatial overlap among SRI, PI and GI indices revealed both convergence and complementarity in the geographical distribution of conservation priorities. GI and PI showed substantial spatial agreement, whereas SRI identified a much smaller set of areas, most of which were nested within regions highlighted by the other two indices. This suggests that ecological priorities are more spatially concentrated, while genetic and phylogenetic importance extends across broader geographical areas. The large GI and PI areas may partly reflect widespread species, such as *H. trimaculatus,* whose species-level GI is projected over their whole range, and the area ratios depend on the Jenks thresholds. Notably, the limited areas of three-way overlap, concentrated in the Coral Triangle and adjacent shelf seas, identify regions where ecological, evolutionary and genetic dimensions of biodiversity converge. At the same time, the extensive areas identified by only one or two indices highlight the risk of overlooking important regions when conservation prioritization relies on a single biodiversity dimension. Together, these patterns support the use of complementary biodiversity metrics to identify both shared and facet-specific conservation priorities.

Comparing each index (SRI, PI and GI) with the integrated index (INI) shows how much each dimension contributes to the final prioritisation. All indices share the Indo-West Pacific core, confirming it as the global centre of seahorse diversity. SRI is the most geographically restricted and misses the western Atlantic, western Indian Ocean and Americas. PI is closest to INI, with both recovering the Gulf of Mexico and the US Atlantic coast, although this hotspot shrinks in INI. GI is the most widespread and drives the broader spread of INI, adding south-eastern Africa, Madagascar, India and south-western Australia, though this breadth partly reflects widespread species whose species-level GI is projected across their whole range. Areas high for a single dimension only (west Africa, the Red Sea, Pacific islands, New Zealand) are down-weighted by integration, so INI retains only areas supported by multiple indices. INI is therefore neither a union nor an intersection of the individual indices: it keeps the shared core, adds regions supported by the combined contribution of PI and GI, and discards single-dimension areas. The Brazilian coast appears in INI but in none of the individual maps, suggesting that integration can reveal areas of intermediate value across several dimensions that single-index approaches miss. Because no single index approximates the others, SRI-based priorities alone could leave important evolutionary and genetic diversity outside priority areas.

Integrating the ecological, phylogenetic and genetic facets identified the Coral Triangle as the top priority for seahorses’ conservation, where relatively high species richness, elevated phylogenetic diversity and endemism coincide with comparatively low genetic health, and the Caribbean and Gulf of Mexico as a following priority (Fig. 2). Both regions are poorly protected and face substantial anthropogenic threats including trawling bycatch and illegal collection for traditional medicine and trade, which are major threats on *Hippocampus* species (Foster & Vincent, 2004;

Lawson, 2017; Vincent et al., 2011). Marine and National Parks can provide strong *in situ* protection by restricting extractive activities, but expanding the spatial coverage of protection alone, without complementary measures such as effective enforcement, habitat restoration, and active engagement of local communities, is unlikely to deliver the expected conservation benefits. Given seahorses’ site fidelity, limited home ranges, monogamous-pairing and dependence on specific holdfast habitats, effectively enforced no-take zones may be particularly important for preserving range-restricted and phylogenetically distinct seahorse lineages, maintaining locally adapted populations and reducing vulnerability to Allee effects (Curtis & Vincent, 2008; Foster & Vincent, 2004). Less restrictive, community-managed and multiple-use categories can extend protection across broader habitats and connectivity pathways. Here, World Heritage and Ramsar designations can provide complementary protection by supporting large, biogeographically important seascapes and safeguarding coastal wetlands, estuaries and seagrass habitats used by seahorses. No realistic single governance category is therefore likely to capture all these requirements simultaneously; instead, a network combining strictly protected zones in ecological hotspots with broader managed areas encompassing evolutionarily distinct regions and well-connected genetically depleted species or populations may provide a more flexible approach to balancing biological, social and economic needs. Genetic resources, such as the ones provided in this study, could also support assignment of traded specimens, strengthening CITES implementation and non-detriment findings.

At the species level, AED ranked *H. abdominalis* (Least Concern), *H. trimaculatus* (Endangered), *H. kelloggi* (Vulnerable) and *H. camelopardalis* (Data Deficient) highest among the 18 species with all three facets measured, and these four kept their relative order in the two-facet and one-facet rankings (Appendix S2 – Table S43,45). The primary ranking additionally placed *H. pontohi* (Least Concern) and *H. jugumus* (Data Deficient) first and second; because their ranks rest on imputed facets, they mark species for which additional facet data could most change priorities. The species- and area-based results partly converge: top-ranked species such as *H. jugumus* drives the Lord Howe Island phylogenetic-endemism peak, and *H. pontohi* occur in the Coral Triangle, the highest-priority INI region. In contrast, *H. abdominalis*, first in the complete dataset (but note that genetic load metrics were imputed), is a temperate Australasian species outside the main INI hotspots, so the two levels identify different units for action. AED was not associated with IUCN status in any dataset (Appendix S2 – Table S42). This lack of correspondence suggests that AED captures a dimension of conservation concern— ecologically and genetically vulnerable species whose loss would disproportionately erode the seahorse tree of life —that is not necessarily reflected in current Red List status, mostly based on realized threats, and should be used alongside current assessments. Species with high AED but low assessed risk (e.g., *H. abdominalis*, Least Concern) and species assessed as threatened with intermediate AED (e.g., *H. capensis*, Endangered) are candidates for reassessment or targeted monitoring.

Our study provides informative indications of conservation priorities within the scope and resolution of currently available data. Some species with insufficient records could not be analysed or rely on imputed values (Appendix S2 - Table S1; Fig. 4). We assigned equal weights to indicators and facets as we had no *a priori* basis for assigning greater importance to any proxy, but our approach can also accommodate alternative weighting schemes reflecting different conservation objectives or assumptions. Protected-area coverage measures spatial representation rather than management effectiveness and therefore warrants further assessment. GI are species-level means projected across geographic ranges, so the genetic layer functions as a species-level screen that population-level data can further refine. The cross-sectional nature of our data provides a snapshot of differences among species and regions that can identify priorities for targeted follow-up and motivate further investigation of their implications for extinction risk. As taxonomic and geographic coverage improves, the approach can incorporate additional species, population-level data, and indicators—including metrics linked to functional diversity, adaptive genetic variation, spatial connectivity and climate resilience—while retaining its integrative structure and allowing conservation priorities to be progressively refined. This approach could also be extended to incorporate decision support tools such as *prioritizr* (Hanson et al., 2025) to identify spatially efficient priority areas that balance biological and ecological representation with socioeconomic costs, such as fishing opportunity losses, while explicitly assessing conservation trade-offs.

More broadly, as data accumulate across the tree of life, integrating multifaceted information will become feasible for a growing range of taxa. Realising this potential and supporting the implementation of international biodiversity targets require sustained investment in openly accessible multidimensional datasets, standardised indicators —including genetic metrics that do not require DNA-based data (Hoban et al., 2020; Mastretta-Yanes et al., 2024; Schuman et al., 2024)— and analytical pipelines that translate these data into conservation priorities. Our study illustrates that such an integrated assessment can be already feasible with existing data and provides a tool for identifying where biodiversity facets converge or diverge in their implications for conservation. Applying this approach across taxa and data regimes will help determine when conventional metrics provide adequate proxies for multidimensional biodiversity change and when additional facets can meaningfully alter conservation priorities, thereby directing additional analytical effort where it is most likely to improve decision-making.

## Supplementary Information

Appendix S1: Supplementary methods, results and discussion.

Appendix S2: Supplementary Figures and Tables.

Appendix S3: *H. algiricus* and *H. tristis* modelling procedure and results.

Appendix S4: Protected area types *versus* percentage influence for each of the clas4ses analysed of the Species Richness, Phylogenetic, Genetic, and Integrated indices.

## Acknowledgements

We are grateful to the scientists and citizens who publicly shared their data. We thank Flávia Akemi Nitta Fernandes for illuminating discussions on genetic load, Arseny Dubin, Olivia Roth and Andrea Benazzo for suggestions on bioinformatic processing and administration. This study was supported in part through high-performance computing resources available at the Kiel University Computing Centre and the University of Ferrara. Claude Sonnet 4.6 was used in the preparation of this manuscript only to identify and correct grammatical errors, improve the clarity of the writing and fix code bugs. After using this tool/service, the authors reviewed and edited the content as needed and take full responsibility for the content of the published article. FR and RB were supported by Progetti di Rilevante Interesse Nazionale (PRIN) 2022 PNRR, funded by the Ministero dell’Università e della Ricerca and European Union - NextGenerationEU, Decreto Direttoriale n. 1409 del 14-9-2022, CUP C53D23007100001, Project Code: P202229JBC. RB was also supported by the European Union’s Horizon Europe research and innovation programme under the Marie Skłodowska-Curie grant agreement No 101204414 (REVEAL).

## Author contributions

Conceptualization: LB, FR; Project supervision: FR; Analysis: LB, MO, MG, RB, JS, RS, FR; Discussion: LB, MO, MG, RB, FR; Writing - original draft: FR; Writing - review and editing: All the authors.

## Data availability

Habitat suitability maps, species distribution polygons and UCE-based phylogenetic tree used in this study are archived publicity (Stiller et al., 2022; Zhang & Vincent, 2018). Habitat suitability data and maps for *Hippocampus algiricus* and *H. tristis* are provided in Appendix S3. The raw whole genome resequencing data is available at NCBI under BioProject PRJNA612146 and ENA under accessions PRJEB48726 and PRJEB32126. All codes and datasets associated with figures will be archived publicly upon acceptance.

