## Appendix S1 for "Multidimensional biodiversity assessment reveals conservation gaps in seahorses"


#### Appendix S1 - Supplementary Materials and Methods, Results and Discussion

#### Index



- Supplementary Materials and Methods
  - *Species ranges and richness*
  - *Phylogenetic diversity and endemism*
  - *Whole genomes processing and analyses*
  - *Integrated area-based prioritization and conservation gap analyses*
  - *Integrated species-based prioritization*
- Supplementary Results
  - *Genetic population structure*
  - *Genetic diversity, load and inbreeding*
  - *Phylogenetic signal and robustness of genetic associations*
  - *Spatial overlap among SRI, PI, and GI*
  - *Spatial overlap between INI and its component indices*
  - *Sensitivity of INI to species coverage*
  - *AED rank shifts and sister-species collapse*
  - *Association between AED and IUCN*
  - *AED imputation and PA scaling*
- Supplementary Discussion: species-level notes on genetic patterns
- References

### Supplementary Materials and Methods

#### *Species ranges and richness*

To estimate how effective protected areas are in preserving seahorses’ geographic distributions and species richness globally, we took advantage of the available maps of 33 seahorses’ habitat suitability maps (Zhang & Vincent, 2018) (Appendix S2 - Table S1). Additionally, we generated maps for *H. algiricus* and *H. tristis* by using the presence records in the Global Biodiversity Information Facility (GBIF, 2022a, 2022b) (downloaded in May 2022) and the same spatial resolution, environmental predictors, settings and software adopted in the other 33 species (Appendix S3 - Table S1-S2, Fig. S1-S4). Due to the limited availability of presence records, 11 out of the 46 seahorse species recognised by the IUCN SSC Seahorse, Pipefish and Seadragon Specialist Group (https://www.iucn-seahorse.org/seahorse-species; The IUCN Red List of Threatened Species, version 2018-2; downloaded 2019-06-28) were excluded from subsequent analyses. The 35 seahorse species outputs (Appendix S2 - Table S1) were binarized into presence-absence maps using the threshold that maximize sensitivity (the percentage of correctly predicted presence) and specificity (the percentage of correctly predicted absence) (Liu et al., 2013) an approach that is particularly well-suited when only presence data are available (Lawson et al., 2014) (Appendix S3 - Fig. S2, S4).

In addition to analyzing each species individually, we explored co-occurring seahorse species, i.e., species richness. Maps of seahorses’ species richness were obtained by summing the individual binary map for each of the 35 species through the *Mosaic To New Raster* tool in ArcGIS Desktop 10.8 v. 10.7.0.12790 (Environmental Systems Research Institute, 2020) using one band and the sum as mosaic operator. This procedure was performed separately for each level of co-occurrence, from 1 to 10 co-occurring species, generating a distinct cumulative species richness map for each level. Each map was subsequently normalized using min–max scaling to a 0–1 range to obtain a Species Richness Index (SRI) with higher values indicating areas with a greater number of co-occurring species.

#### *Phylogenetic diversity and endemism*

To investigate the spatial distribution of evolutionary lineages without a need for predefined geographic regions, we calculated metrics that quantify the shared evolutionary history of species diversity on a geographic grid. We used spatial polygons outlining the distribution of 263 species of Syngnathidae and Solenostomidae compiled by the IUCN SSC Seahorse, Pipefish & Seadragon Specialist Group (The IUCN Red List of Threatened Species; version 2018-2, https://www.iucnredlist.org; downloaded in June 2019). After reading the dataset into R v. 4.2.0 using rgdal v. 1.5-23 (Bivand et al., 2021), we transformed the range polygons for each species to a presence/absence matrix at a 1° resolution with the R package letsR v.3 (https://doi.org/10.1111/2041-210X.12401).

To represent evolutionary relationships among seahorses, we used a tree from a phylogenetic analysis based on hundreds of ultra-conserved elements across Syngnathiformes (Stiller et al., 2022). Of the 32 seahorse species represented in that study, 27 had spatial range polygons available (Appendix S2 - Tables S1), which we matched using functions in the R packages ape v.5.6-2 (Paradis & Schliep, 2019), phangorn v.2.9.0 (Schliep, 2011) and picante v.1.8.1 (Kembel et al., 2010). We used the R package PDcalc v.0.4.4.9 (https://github.com/davidnipperess/PDcalc) to calculate phylogenetic diversity (PD), which summarizes the length of branches linking taxa in a particular geographic region (i.e., the amount of evolutionary history contained by the taxonomic units in a region) (Faith, 1992), and phylogenetic endemism (PE), which identifies grid cells where substantial components of phylogenetic diversity are restricted (Rosauer et al., 2009). To remove artifacts, such as occasional records of rafting *H. erectus,* we filtered values of grid cells that were based on single occurrences.

The integrated Phylogenetic Index (PI) was calculated by overlaying the species’ binary SDM maps with PD and PE raster. Seahorses’ binary maps were converted from raster to point using the *Raster to Point* tool *in* ArcGIS Desktop 10.8 Version: 10.7.0.10450 (http://www.esri.com/software/arcgis). Values from PD and PE raster were extracted within each species’ predicted distribution using the *Extract Values to Points* tool in ArcGIS, which assigned the corresponding PD and PE values to each point location. Then, this point shapefile was converted into a grid raster through the *Point to Raster* tool in ArcGIS using the same spatial resolution of the original habitat suitability maps produced by (Zhang & Vincent, 2018), i.e., at a spatial resolution of 1 $km^2$. The extracted values were subsequently standardized using z-scores, summed, and normalized using min–max scaling to a 0–1 range, where higher PI values indicate areas that harbor a greater number of evolutionary lineages as well as geographically restricted species.

#### *Whole genomes processing and analyses*

Genetic diversity and genetic load were assessed using whole-genome sequence data to estimate genome-wide genetic variation and deleterious mutation burden, representing species' evolutionary potential and long-term extinction vulnerability. Whole genome resequencing data of 358 *Hippocampus spp.* individuals*,* and 32 *Syngnathus typhle* individuals were retrieved from previous studies (Knutsen et al., 2022; C. Li et al., 2021) (Appendix S2 - Table S1, S4). The broad nosed pipefish was included as outgroup as the most closely related species to seahorses with available resequenced genomes in multiple individuals as June 2022. This species branch outside the *Hippocampus* clade, such that no seahorse species is more closely related to the outgroup than any other seahorse species

(C. Li et al., 2021; Stiller et al., 2022). Raw paired-end Illumina short reads were inspected using fastqc v. 0.11.3 (https://qubeshub.org/resources/fastqc), and adapters and low-quality sequences (phred score < 20) removed through fastp v. 0.20.1 (Chen, 2023). Clean reads were mapped to the annotated *H. erectus* reference genome (C. Li et al., 2021) using bwa mem v. 0.7.17 (H. Li & Durbin, 2009) with gap opening penalty 5 (-O) and mismatch penalty 3 (-B). Positions with base or map quality lower than 20 were discarded using Samtools v. 1.10 (H. Li et al., 2009). PCR duplicates and overlap between paired-end reads were removed with Picard v. 2.20.8 (http://broadinstitute.github.io/picard/) and bamUtil v. 1.0.13 (Jun et al., 2015). In specimens sequenced in different lanes, the files belonging to the same individual were sorted and merged with Samtools. Variants were called jointly in all 390 samples using samtools mpileup and bcftools call v. 1.10.2 (H. Li, 2011).

To assess within-species population structure, based on genome-wide SNPs per species (0.5 maximum missing data, 1 SNP sample every 10Kb), individual ancestry components were estimated using Admixture v. 1.3 (Alexander & Lange, 2011) including 5-fold cross-validation (--cv=5). In addition, a Principal Component Analysis (PCA) per species was calculated based on genome wide SNP data (no missing data, 1 SNP sample every 10Kb) using the R package adegenet v. 2.1.2 (Jombart & Ahmed, 2011). Finally, a neighbour joining tree was estimated in PAUP* v. 4.0 (Swofford et al., 2002) based on one SNP sampled every 5Kb and maximum missing data 0.5.

Nucleotide diversity ($\pi$), Tajima’s D (Tajima, 1989) and the individual inbreeding coefficient based on heterozygosity (F) were estimated with VCFtools v0.1.14 (Danecek et al., 2011). Indels were removed, and only biallelic SNPs with a mean depth between 3 and 50, a genotype quality of at least 10 and a site quality of at least 10 were retained (on average 17.12 million SNPs, with 14% missing data). F was calculated for each individual from observed and expected homozygosity (--het). After sites with missing data were removed, $\pi$ and Tajima’s D were calculated in 50-kb windows (--window-pi, --TajimaD) and averaged across windows within each species; Tajima’s D windows with fewer than 10 SNPs were excluded. Because $\pi$ and Tajima’s D are calculated from all individuals of a species, each species has a single value, whereas F is estimated for each specimen. Since $\pi$ is scaled by the full window length, including uncalled positions, $\pi$ was used only as a relative measure.

A reference-based mask was generated to exclude repetitive and poorly mappable regions. Repetitive sequences in the *H. erectus* reference assembly were initially identified using RepeatMasker v4.0.7 in sensitive mode with the Actinopterygii repeat library from the combined Dfam and RepBase databases (Bao et al., 2015; Storer et al., 2021). A *de novo* repeat library was independently constructed using RepeatModeler v2.0.2a (Flynn et al., 2020) and combined with the taxon-specific library using ReannTE_MergeFasta.pl. The resulting library was used for a final RepeatMasker v4.1.2 run, with sensitive search settings and Tandem Repeats Finder (Benson, 1999).

Reference mappability was calculated using GEM-mappability build 1.315 (Derrien et al., 2012) with a sequence length of 150 bp and a mismatch parameter of 0.04. Positions with mappability scores >0.99 were retained, and RepeatMasker-annotated intervals were removed using BEDTools v2.30 subtract (Quinlan & Hall, 2010). Individual genetic heterozygosity ($\theta$) was estimated from coordinate-sorted, duplicate-removed BAM files using ROHan v1.0 (Renaud et al., 2019), with the same *H. erectus* reference assembly used for read mapping. ROHan jointly models sequencing errors and local heterozygosity to estimate the genome-wide heterozygosity rate and identify regions of reduced heterozygosity. The resulting $\theta$ estimates represent heterozygosity per analyzed nucleotide. BAM files were indexed using SAMtools v1.11 (H. Li et al., 2009). Transition/transversion ratios were calculated in 10-kb windows using VCFtools v0.1.16 (Danecek et al., 2011), and a ratio of 1.25 was used for the ROHan analyses. Identical settings were applied to all individuals, using 100-kb windows and a tolerated within runs of homozygosity (ROH) heterozygosity rate of $5 \times 10^{-5}$. Sites included in the analysis were restricted using the reference-based mask described above.

ROH used to calculate inbreeding coefficients were identified independently using PLINK v1.90 (Chang et al., 2015) and the filtered SNP dataset. ROH were required to span at least 100 kb and contain at least 100 SNPs, with a minimum density of one SNP per 20 kb and a maximum gap of 1,000 kb between consecutive SNPs. A sliding window of 100 SNPs was used, allowing at most one heterozygous genotype per window and five heterozygous genotypes per ROH. The ROH-based individual inbreeding coefficient ($F_{ROH}$) was calculated as the summed length of detected ROH divided by the length of the *H. erectus* reference assembly.

Genetic load, the amount of putatively deleterious mutations in the genome, was investigated through deleterious scores based both on evolutionary conservation and annotation. Indels were removed from the raw vcf file and SNPs were filtered according to quality, including a minimum average depth 3 (--min-meanDP) and maximum 50 (--max-meanDP), as well as minimum genotype quality 30 (--minGQ) and maximum missing data 0.9 (--max-missing). Only biallelic SNPs and loci that did not show significant heterozygous excess within each species (vcftools --hardy) were considered. Variants were polarized using two outgroup species, *S. typhle* and *H. abdominalis,* when data was present in at least two thirds of the individuals in each outgroup, and the variant monomorphic in all individuals was assigned as ancestral. *H. abdominalis* is the most basal seahorse predating the divergence into Clade I and II and equidistant from the rest of the species with available whole genomes (C. Li et al., 2021; Stiller et al., 2022).

The evolutionary conservation approach was based on the fish Ensembl pre-computed GERP deleterious scores (https://www.ensembl.org/info/genome/compara/conservation_and_constrained.html). The genomic coordinates of the polarized variants, mapped to the *H. erectus* reference genome, were lifted to the *H. comes* assembly used by Ensembl through minimap2 (H. Li, 2018), and liftOver (http://hgdownload.soe.ucsc.edu/admin/exe/linux.x86_64/). Only positive GERP scores were considered in subsequent analyses as negative values indicate accelerated evolution (Davydov et al., 2010). For each individual, masked genetic load was estimated as the sum of GERP scores of all alleles carried in heterozygous genotypes, while realized genetic load was estimated as the sum of GERP scores of all alleles in homozygous derived genotypes. Total genome-wide genetic load was then computed as the sum of GERP scores across all heterozygous genotypes plus twice the sum across all homozygous derived genotypes. Additionally, deleterious variants were categorised based on GERP scores into three functional impact classes: low ($\leq 3$), moderate ($>3$ to $<7$), and high ($\geq 7$). Variant counts were then tallied for each genotype and impact category.

SnpEff (Cingolani et al., 2012) was used to predict the effect of the polarized variants in each individual according to the *H. erectus* annotation (C. Li et al., 2021). In the case of variants with multiple annotations, only the first one was considered. The number of variants with synonymous (putatively low impact), missense (mildly deleterious) and HIGH (harmful) effects was recorded for each individual and genotype.

Counts of sites with GERP or SnpEff scores at each genotype or effect were divided by the number of called genotypes in each individual in the raw VCF file (Smeds & Ellegren, 2023), generating weighted scores to account for differences in callability as not all species were equally distant from *H. erectus*. Given the methodological dependence of genetic estimates, we focus on relative differences among seahorse species rather than direct comparisons of absolute load values with those reported in other studies.

Recent (less than 100-200 generations) demographic trajectories were investigated with the program GONe (Santiago et al., 2020) to estimate recent effective population size ($N_e$) changes. We assumed a constant rate of recombination cM/Mb of each species, which was calculated taking rho estimation in (Long et al., 2022)(average = 300, in 50Kb windows), and using the function rho2r of the mafalda R library (Olave, 2022/2026), to convert units to cM/Mb (Appendix S2 - Table S46). Following author’s recommendations, LD data with recombination rates $h > 0.05$ was excluded from analysis for all species, except for *H. fuscus* and *H. casscsio* on which h was reduced to $> 0.01$, as admixture analyses suggest that these species hybridize (see Supplementary Results below). We performed 10 replicated analyses, each having a maximum of 50,000 SNPs sampled randomly from each chromosome. A mean, standard deviation and confidence intervals were calculated among the replicates. Although GONe is particularly sensitive to recent population size changes and could theoretically allow detection of recent demographic perturbations caused by anthropogenic pressures, the obtained estimates proved unreliable for our datasets. Across multiple runs with varying filtering strategies and parameter settings, $N_e$ estimates were highly unstable, frequently dropping to near zero in the most recent generations (data not shown). Available ecological data supports recent, drastic demographic reductions in several species (at least 30% in three generations or less than 10 years (The IUCN Red List of Threatened Species, 2016). However, the instability of our $N_e$ estimates likely reflects violations of GONe's underlying assumptions compounded by the software's known sensitivity to gene flow even at very low migration rates (Delord et al., 2025). Therefore, subsequent analyses relied on more historical $N_e$ estimates for each species derived from the most recent calculations in G-PhoCS computed in a previous study on the same dataset (C. Li et al., 2021).

Comparative analyses of relationships among genetic indexes focused on four metrics: genetic diversity (heterozygosity, $\theta$), inbreeding ($F_{ROH}$), and genetic load (weighted total GERP-based genetic load) and effective population size ($N_e$). Individual $\theta$, $F_{ROH}$ and GERP-load estimates were averaged within species using available values separately for each metric; a missing value excluded from an individual only from the affected metric. Species-level $N_e$ estimates from G-PhoCS were used on their original, untransformed scale. Genetic-load estimates were unavailable for *H. abdominalis* because the sites were polarized using this species as outgroup, so models involving load included 20 species (342 individuals contributing to the load summaries), whereas the other comparisons included all 21 species. Sample sizes by species and metrics are given in Appendix S2 - Table S4. Phylogenetic relationships were represented by the species-level StarBEAST2 tree from (C. Li et al., 2021). Its original root, with *H. abdominalis* sister to the remaining species, and branch-length units were retained. *H. abdominalis* was retained as an analyzed species wherever the required measurements were available. Six univariate phylogenetic generalized least-squares (PGLS) models were fitted (Freckleton et al., 2002) with each model specifying one of the following response variables: i) $F_{ROH}$ as a function of $\theta$; ii) total GERP-based genetic load as a function of $\theta$; iii) total GERP-based genetic load as a function of $F_{ROH}$; and (iv-vi) $\theta$, $F_{ROH}$ and total GERP-based genetic load, each as a function of $N_e$. Pagel’s lambda ($\lambda$) (Pagel, 1999) was estimated by maximum likelihood within the interval $10^{-6}$–1 separately for each model. Species means were treated as measured without error. Models were fitted in R using ape v5.8 (Paradis & Schliep, 2019) and caper v1.0.4 (Orme et al., 2025). Regression slopes, approximate 95% confidence intervals conditional on the fitted $\lambda$, unadjusted P values, $R^2$ and F statistics were calculated. Uncertainty in $\lambda$ was summarized by its 95% profile-likelihood interval and by likelihood-ratio tests against $\lambda = 0$ and $\lambda = 1$. To account for the six related association tests, P values were also adjusted using the Benjamini–Hochberg procedure (Benjamini & Hochberg, 1995) and reported as q values. Statistical support was assessed at $q < 0.05$.

Sensitivity of the six PGLS associations to within-species individual sampling was assessed using 2,000 bootstrap replicates. Individuals were sampled with replacement within each species, retaining the original sample size and resampling their genetic measurements jointly to preserve associations among metrics. Species means were recalculated in each replicate, excluding missing observations separately for each metric. The phylogeny, species-level $N_e$ estimates and species subset for each comparison were held fixed, while Pagel’s $\lambda$ was re-estimated for each fitted model. Bootstrap slope distributions were summarized using their medians, 2.5th–97.5th percentile ranges and proportions retaining the direction of the original association. For visualization, slopes were standardized using the original between-species standard deviations within each comparison.

Because Pagel's $\lambda$ is estimated imprecisely from about 20 species, and because associations with *Ne* may depend on the scale on which $N_e$ is expressed, the six associations were also tested for sensitivity to model specification. First, each model was refitted with $\lambda$ fixed at its lower bound ($10^{-6}$, equivalent to ordinary least squares) and at 1 (Brownian motion). Second, the three models with $N_e$ as predictor were refitted using log10-transformed $N_e$, with $\lambda$ estimated by maximum likelihood and fixed at 0 and at 1. Third, as in(Wang et al., 2026), each model was refitted as a Bayesian phylogenetic mixed model in MCMCglmm (Hadfield, 2010), with a Gaussian response and a species-level random effect whose covariance structure was given by the phylogeny. Variables were centered and scaled to unit standard deviation; the residual variance was given an inverse-Wishart prior ($V = 1$, $\nu = 0.002$) and the phylogenetic variance a parameter-expanded prior ($V = 1$, $\nu = 1$, $\alpha.\mu = 0$, $\alpha.V = 1,000$). Two chains of 260,000 iterations were run per model, discarding the first 10,000 iterations and sampling every 250th thereafter, retaining 1,000 samples per chain (2,000 combined). Convergence was assessed using effective sample sizes and the Gelman–Rubin statistic (Gelman & Rubin, 1992), computed with coda (Plummer et al., 2006); for every model, effective sample sizes for the slope and the phylogenetic variance exceeded 1,700 and Gelman–Rubin statistics were below 1.02. Slopes are reported as posterior means with two-sided pMCMC values. Fourth, the influence of individual species was assessed by refitting each PGLS model after removing one species at a time. Finally, because genome-wide heterozygosity is reduced by ROH by construction, the model of $F_{ROH}$ as a function of $\theta$ was refitted using the ROHan estimate of heterozygosity outside ROH. Slopes from all sensitivity analyses were compared as standardized coefficients (standard-deviation units). These analyses were used to assess the consistency of the six primary associations, not as additional hypothesis tests, and their P values are reported without multiple-testing adjustment.

To identify which component of genetic load underlies the associations of total GERP-based load, and whether recent inbreeding is linked to $N_e$ and to expressed load (realized GERP-based load) eight additional PGLS models were fitted: (i-vi) masked and realized GERP-based load, each as a function of $\theta$, $F_{ROH}$ and $N_e$; (vii) inbreeding from ROH longer than 1 Mb ($F_{ROH}$ >1Mb), reflecting recent inbreeding, as a function of $N_e$; (viii) and realized GERP-based load as a function of $F_{ROH}$ >1Mb. Species means, model fitting, estimation of $\lambda$ and the sensitivity analyses followed the main analyses. P values were adjusted with the Benjamini–Hochberg procedure across these eight models, treated as a family separate from the six main comparisons.

The relationships between Tajima’s D and the four main genetic indicators was examined using four PGLS models: Tajima’s D as a function of $N_e$ and $\theta$, and $F_{ROH}$ and total GERP load as functions of Tajima’s D. Models were fitted and evaluated following the procedures described for the main analyses, with P-values adjusted across the four models using the Benjamini–Hochberg procedure. *H. camelopardalis*, represented by only two individuals, was excluded from these analyses. Additionally, F was compared with $F_{ROH}$, and $\pi$ with $\theta$ using PGLS models fitted to species means. P-values were adjusted across these two comparisons using the Benjamini–Hochberg procedure. Because F is estimated relative to each species-specific allele frequencies and is therefore not directly comparable among species, we additionally assessed the relationship between F and $F_{ROH}$ at the individual level within species. For this analysis, we calculated deviations from species means and estimated the pooled within-species correlation.

To describe variation in genetic indicators across conservation categories, species-level means of $\theta$, $F_{ROH}$, GERP-based total genetic load and effective population size ($N_e$) were plotted by IUCN Red List category (The IUCN Red List of Threatened Species, 2016)(downloaded on 07/02/2023). No formal tests of differences among categories were performed, and comparisons remained descriptive as species representation was highly uneven, with several categories represented by few species. Data Deficient and Not Evaluated species were displayed separately and were not treated as ordered levels of extinction risk.

To integrate complementary indicators of genetic health, individual-level estimates were first averaged by species. Missing values in genetic load were present in *H. abdominalis*, which was used as an outgroup for ancestral allele polarisation. These missing values were replaced with the corresponding mean across the other species with available estimates. Mean imputation was performed separately for each genetic load metrics, allowing *H. abdominalis* to be retained in the subsequent analysis. This imputation represents an assumption that may not be biologically realistic, as it assigns this species the average genetic-load values observed across the other species, potentially overlooking genuine interspecific differences in the burden of deleterious variants. Nevertheless, given that missing values resulted from the use of *H. abdominalis* as an outgroup for ancestral allele polarisation, rather than from an absence of genetic data, mean imputation provided a pragmatic solution to retain the species in the comparative analysis. This approach should therefore be considered when interpreting the resulting GI and the relative genetic status assigned to *H. abdominalis*. Future analyses incorporating independently estimated genetic-load values for this species will allow a more accurate assessment of its genetic status.

The eight main genetic metrics — $N_e$, $\pi$, $\theta$, Tajima’s D, masked GERP-based genetic load, realised GERP-based genetic load, *F* and $F_{ROH}$ — were initially standardised using z-score transformation and potential multicollinearity among them was assessed using Kendall correlation coefficients (Kendall, 1938), with p-values adjusted using the Benjamini–Hochberg procedure, and variance inflation factors (VIF)(Marquardt, 1970) computed by regressing each indicator against all the others using the R packages car v3.1-3 (Fox et al., 2026), corrplot v0.95 (Wei et al., 2024), and psych v2.6.5 (Revelle, 2026). These analyses did not identify problematic multicollinearity or redundancy (VIFs all $< 3.78$), supporting the retention of all these eight genetic indicators in the integrated genetic index. These genetic metrics were subsequently rescaled across species using min–max normalisation to a range of 0–1, and oriented so that higher values consistently represented better genetic status: $N_e$, $\pi$ and $\theta$ were treated as positive indicators (i.e., higher values reflect better genetic status), whereas F, masked and realised genetic load, $F_{ROH}$ and Tajima's D were treated as negative indicators (i.e., higher values reflect higher genetic vulnerability). Accordingly, negative indicators were subtracted and positive indicators added when calculating the composite Genetic Index (GI), with all indicators contributing equally to the index. The resulting GI values were subsequently rescaled across species using min–max normalisation to a range of 0–1, generating a normalised GI. The normalized GI orientation was reversed to align with SRI and PI, such that higher GI values indicated lower $N_e$, reduced genetic diversity, greater inbreeding, and higher genetic load, thereby assigning greater conservation priority to more genetically vulnerable species.

Normalized GI values of each of the 21 seahorse species included in the genetic analyses were uniformly assigned to all cells encompassed by its binary distribution map using the same procedure as PI. This approach assumes spatial homogeneity of genetic characteristics within each species’ range, which is a considerable simplification and may not reflect local population structure or geographic variation in genetic diversity. However, species-level estimates currently represent the best available standardized genetic information for most seahorse species and provide a pragmatic basis for incorporating genetic data into spatial conservation assessments. Future studies incorporating more extensive geographically explicit genetic sampling will enable the development of spatially resolved genetic surfaces and more refined conservation indices.

#### *Integrated area-based prioritization and conservation gap analyses*

To assess the effectiveness of the current PA network in safeguarding global seahorse diversity, we conducted a world-wide conservation gap analysis across multiple biodiversity dimensions both individually and jointly. This approach quantifies the proportion of the target species’ feature that occur within and outside PA boundaries, as well as the contribution of different PA categories to these conservation levels, thereby identifying priorities for future conservation and management actions (Langhammer, 2007).

Shapefiles representing the boundaries of all the worldwide PA were downloaded from The World Database on Protected Areas (UNEP-WCMC, 2019) (downloaded in June 2023). The initial analysis yielded 233 unique protected area designations relevant to seahorse conservation; we focused on the PA types covering more than 5% seahorse habitat suitability or index (Appendix 1 - Tables S2-S45).

We overlaid the World Database on Protected Areas (WDPA, https://www.protectedplanet.net/en) shapefiles with the following features: binary habitat suitability maps for each seahorse species, SRI, PI, or GI layers to quantify protection coverage (i.e., the proportion of each feature encompassed by PA) and evaluate the contribution of different PA categories to seahorse conservation in each of these dimensions. To avoid overestimating protection coverage due to overlapping protected areas, all WDPA polygons sharing the *PA_DEF* attribute were merged into a single global protected-area layer using the *Dissolve* tool in ArcGIS. This dissolved layer was used to calculate overall protection coverage, ensuring that overlapping protected areas were counted only once. In contrast, to assess the relative contribution of different protected-area types and designations to seahorse conservation, analyses were also conducted using the original WDPA dataset, which retains all individual protected-area features and their associated attributes.

Finally, an Integrated Index (INI) was calculated to combine the species richness, phylogenetic, and genetic dimensions of biodiversity, obtained by summing the SRI, PI, and GI values. The distributions of SRI, PI, and GI were examined to assess the implications of their right-skewness for the identification of conservation priorities. This skewness was retained because it reflects the pronounced geographic structuring of seahorse diversity, with high-value cells capturing areas of greater conservation relevance. To evaluate the robustness of the resulting spatial patterns, the analysis was repeated using log-transformed values. The resulting spatial patterns of priority were consistent with those obtained using the original values, indicating that the identification of priority areas was robust to the choice of transformation. We therefore retained the original values to preserve the contrast between high-priority cells and areas of lower diversity. The resulting index was normalized to a 0–1 scale to ensure comparability with the other indices.

To identify areas covered by one, two or all three facet-integrated indices (SRI, PI and GI), and to quantify their spatial overlap with INI, we performed a spatial overlay analysis in ArcGIS Desktop. First, we determined suitability thresholds using three distribution-based approaches: Jenks natural breaks (Jenks, 1977), Otsu's method (Otsu, 1979) and Gaussian mixture modelling (GMM, (McLachlan & Peel, 2000)), as well as two percentile-based approaches corresponding to the top 30% and 10% of suitability values (P70 and P90, respectively, (Xu et al., 2026)). Jenks natural breaks identifies class boundaries by minimising within-class variance and maximising homogeneity within groups. Otsu's method determines the optimal threshold by maximising between-class variance between two groups of values. Both approaches are data-driven and do not require independent presence–absence observations. GMM models the distribution of suitability values as a mixture of Gaussian components. We fitted a two-component Gaussian mixture to distinguish relatively low- and high-suitability values, estimating component means, variances and mixing proportions using the expectation–maximisation algorithm. The threshold was defined as the intersection of the two fitted Gaussian probability density functions, where both components have equal probability density. The percentile-based approaches identified the upper portions of the suitability-value distribution, with the top 30% and 10% corresponding to the 70th (P70) and 90th (P90) percentiles, respectively. Unlike distribution-based approaches, these thresholds select predefined proportions of the suitability surface, irrespective of the presence of natural breaks in the data distribution. For each index, we calculated the mean of the five resulting thresholds and classified pixels with suitability values equal to or greater than this mean threshold as suitable. The resulting cut-off values were 0.41, 0.42, 0.53 and 0.32 for SRI, PI, GI and INI, respectively. Suitable pixels were assigned a value of 1 using the *Reclassify* tool. To quantify overlap among SRI, PI and GI, we summed the three resulting binary raster layers using the *Raster Calculator* tool. The resulting composite raster distinguished areas covered by only one index (value = 1), two indices (value = 2) or all three indices (value = 3). We additionally quantified pairwise spatial overlap between each facet-integrated index and INI (SRI–INI, PI–INI, and GI–INI). For each pair, overlap was expressed as three complementary percentages: the intersection area relative to the area of the first index, the intersection area relative to the area of the second index, and the intersection area relative to the sum of the areas of both indices. Finally, we calculated the surface area of each index and the pairwise intersection areas using the *Calculate Geometry Attributes* and *Intersect* tools, respectively.

To assess the sensitivity of the spatial distribution and overall pattern of INI to data completeness across facets, we recalculated INI using only the 18 *Hippocampus* species for which ecological, phylogenetic and genomic data were simultaneously available (Appendix S2 - Table S1). We then compared the resulting index with that derived from all 35 species. We first assessed the distributions of both integrated indices using the Shapiro–Wilk test, skewness and excess kurtosis

(Shapiro & Wilk, 1965). Both distributions deviated significantly from normality; therefore, we used non-parametric methods throughout. Differences between the indices were evaluated using the paired Wilcoxon signed-rank test (Wilcoxon, 1945); we report the mean and median paired differences and the rank-biserial correlation as an effect-size measure. Their monotonic association was assessed using Spearman’s rank correlation coefficient ($\rho$). We assessed spatial autocorrelation using global and local Moran’s I (Getis, 2007). To limit computational demands while ensuring comparability between analyses, both statistics were calculated using the same random sample of 10,000 valid 1 × 1 km pixels, selected without replacement using a fixed random seed. Before sampling, we excluded pixels with missing or non-finite values in either INI and pixels with empty geometries. Pixel geometries were reprojected to the global equal-area coordinate reference system EPSG:6933, and spatial coordinates were represented by pixel centroids. Spatial relationships were defined using a k-nearest-neighbour approach ($k = 8$), based on Euclidean distances between centroids (Cunningham & Delany, 2021). The resulting spatial weights matrix was row-standardised and used consistently across analyses. Global Moran’s I was calculated on the pixel-wise differences between the two integrated indices to determine whether discrepancies between their spatial patterns were spatially clustered or randomly distributed. Statistical significance was assessed using a two-sided permutation test with 999 permutations. We evaluated extremeness relative to the expected value under spatial randomness, ($E[I] = -1/(n-1)$), by comparing the absolute deviation of the observed statistic from this expectation with the corresponding deviations of the permuted statistics. The pseudo-P value was calculated as ($(b+1)/(999+1)$), where b is the number of permuted statistics at least as extreme as the observed statistic. Local Indicators of Spatial Association (LISA, (Anselin, 1995)) were computed separately for each INI using the *esda* and *libpysal* Python libraries (Rey & Anselin, 2007), with the same pixel sample and spatial weights matrix. Local significance was assessed using 999 conditional permutations and a significance threshold of $\alpha = 0.05$. Significant pixels were assigned to one of four cluster categories based on their Moran scatterplot quadrants: High–High, Low–Low, High–Low and Low–High. Pixels that did not reach the significance threshold were classified as not significant. To compare local spatial patterns between INI based on 18 and 39 species, we calculated the percentage of pixels assigned to the same cluster category and Cohen’s $\kappa$ (Cohen, 1960) as a measure of chance-corrected agreement. We additionally assessed agreement among pixels classified as significant in at least one index and counted pixels showing opposite High–High versus Low–Low classifications between indices (hereafter, cluster inversions). To assess spatial agreement between the local cluster classifications obtained for the two INI indices (18 and 39 species), we calculated two agreement metrics. Overall agreement was defined as the percentage of sampled pixels assigned to the same LISA cluster category by both indices, including pixels classified as not significant by both.

Restricted agreement was calculated considering only pixels classified as statistically significant by at least one index, and expressed as the percentage of these pixels assigned to the same LISA cluster category by both indices. Pixels classified as significant by one index but not significant by the other were considered discordant. Both metrics were expressed as percentages. The comparison analyses between INI based on 18 and 39 species were run in IDLE in Python v3.12.10.

Conservation gap analyses of INI were performed using the same methodology described above. Two types of conservation gap analyses were computed. First, we assessed protection coverage for each individual seahorse species based on its habitat suitability distribution, quantifying both the overall percentage of the species' range falling within PA boundaries and the specific PA categories contributing to its protection. Second, we performed conservation gap analyses for each biodiversity index (SRI, PI, GI, and INI), all of which range continuously from 0 to 1. Because these indices are continuous variables, values were divided into ten equal intervals spanning 0 to 1. This binning allowed us to assess, for each portion of the index gradient, which types of protected areas are protecting it, from the lowest to the highest values. An interval width of 0.1 was chosen to provide sufficient detail while maintaining adequate sample sizes within each class. Gap analyses were then performed independently for each class, yielding both the total proportion of area protected and the composition of PA categories contributing to protection within each class. This class-based approach allowed us to evaluate whether areas of higher biodiversity value (e.g., greater species richness, phylogenetic distinctiveness, or genetic uniqueness) receive proportionally greater protection than lower-value areas, thereby highlighting potential mismatches between conservation priority and current PA coverage.

##### *Integrated species-based prioritization*

To integrate complementary facets of conservation priority into a single species-level index of conservation priority, we adapted the weighted evolutionary distinctiveness framework of (Soares et al., 2023). The resulting vulnerability-weighted evolutionary distinctiveness index (AED) was used to rank species according to their combined evolutionary distinctiveness and composite vulnerability. AED was calculated as:

$$\text{AED} = v \times \text{ED}$$

where ED represents the evolutionary distinctiveness of species, and $v$ is its composite vulnerability score, bounded between 0 and 1. Under this formulation, AED weights the unique evolutionary history of a species (ED) by its combined ecological and genetic vulnerability ($v$), defined as limited protected-area coverage and poor genetic status. High AED values therefore flag species whose distinct evolutionary history is both poorly protected and genetically vulnerable and therefore represent higher conservation priorities, whereas intermediate or low values reflect different combinations of evolutionary distinctiveness and vulnerability. We multiplied ED by $v$ rather than summing the components so that a species scores highly only if it is both evolutionarily distinct and vulnerable, and the resulting values remain in branch-length units (bounded between 0 and ED). Three species-level variables were integrated to build AED: (i) the percentage of each species' distribution falling within PA (PA coverage, described above) as a measure of ecological vulnerability; (ii) GI representing genetic vulnerability, computed as described above; and (iii) ED, computed as Fair Proportional Distinctiveness with picante::evol.distinct(type = "fair.proportion") on the UCE-based ultrametric phylogeny described above. This measure partitions each branch's length among the tips descended from it, so that ED reflects each species' proportional contribution to the tree's total phylogenetic diversity rather than the raw tip-to-root branch-length sum.

Ecological vulnerability (ECO) was calculated by min–max normalizing PA coverage across all species and subsequently reversing its direction; thus, species with a smaller proportion of their distribution within PA received higher ecological vulnerability scores. Genetic vulnerability was measured using the GI metric described above, which was already min–max normalised and oriented to have higher values indicating higher genetic vulnerability. The composite vulnerability score ($v$) was calculated as the equally weighted arithmetic mean of ecological and genetic vulnerability:

$$v = (\text{ECO} + \text{GI}) / 2$$

This approach assigns equal weights to the two vulnerability dimensions and constrains the resulting composite score to [0, 1]. Alternative weighting schemes could be implemented without changing the theoretical range of the index. ED was retained on its original branch-length scale and was not normalized before calculating AED; this approach preserves the interpretation of AED as the vulnerability-weighted amount of evolutionary history associated with each species. Normalizing ED before multiplication would instead produce an index based on relative phylogenetic distinctiveness, removing its direct interpretation in branch-length units.

The primary AED analysis was conducted using the one-facet minimum dataset, comprising 39 species for which at least one of the three facets (ECO, GI or ED) was available (Appendix S2 – Table S1). To maximise species coverage while accounting for incomplete information, missing facet values were imputed using 1,000 independent draws from the observed distribution of the corresponding facet. This imputation assumes that the missing facet values are drawn independently from the observed distribution of each facet, which is appropriate only if the three facets are not strongly correlated. We tested the pairwise Spearman correlations among ECO, GI and ED in the 18 complete species: ECO vs GI $\rho = 0.03$ ($P = 0.90$), ECO vs ED $\rho = -0.37$ ($P = 0.13$), GI vs ED $\rho = -0.29$ ($P = 0.24$); none was significant, supporting the independent draw assumption. An intermediate dataset comprising 31 species with at least two available facets (two-facet minimum) and a complete dataset comprising 18 species with all three facets available were used to assess the robustness of the primary analysis (Appendix S2 – Table S1). The complete dataset also provided a reference against which imputation-based rankings could be evaluated. PA coverage was min–max normalized across all species with PA data (0.9–92.1%) and clamped to [0,1] in all analyses, including the complete and imputed datasets.

Because the UCE phylogeny was ultrametric, sister taxa necessarily shared identical ED values. Sister-species relationships were therefore identified before index calculation from both the UCE phylogeny and the whole-genomes StarBEAST2 tree and recorded using unique pair identifiers (Appendix S2 - Table S3). Each species was associated with its corresponding sister-pair identifier and sister species, while species without an identified sister taxon were retained without a pair identifier. Data completeness was checked to confirm that all identified sister taxa had an associated ED value. Following AED calculation, sister pairs were additionally evaluated for ties in the composite index. A binary indicator identified sister pairs whose within-pair range of normalized AED values was smaller than $10^{-10}$, indicating effectively identical AED values. Because sister taxa share identical ED by construction, such ties arise when their composite vulnerability scores are also identical. Species not belonging to a sister pair were not classified as tied. Sister-pair identifiers and tie information were retained to make the phylogenetic structure explicit and facilitate subsequent concordance and sister-collapsed analyses.

AED was computed as the product of $v$ and ED and subsequently min–max normalized across species. Species were ranked in descending order of AED, with rank 1 assigned to the species with the highest integrated conservation priority. Two complementary ranking procedures were used to distinguish biological ties from the unique sequential ordering required for tabular presentation. First, a competition ranking was calculated using normalized AED values, with ties preserved through the minimum-rank procedure (ties.method = "min" in R). Species with identical AED values therefore received the same rank, and subsequent ranks were adjusted accordingly (e.g., two species tied for rank 1 are followed by rank 3). This preserves genuine ties, including those between sister taxa with identical ED and $v$. Second, a unique sequential ranking was generated for tabular presentation by sorting on decreasing normalized AED, with $v$ and ED as secondary criteria, and assigning integers 1 to N by row order. This procedure provides an unambiguous sequence for displaying species but does not imply differences in conservation priority among species with identical AED values. However, since the competition ranking and the unique sequential ranking produced identical species orderings, only the competition ranking is reported, as it preserves ties between species with identical AED values.

To evaluate the individual contribution of each facet to the integrated prioritization, two additional competition rankings based on decreasing ED and $v$, respectively, were computed. Ties were preserved in both rankings using the same competition-ranking procedure. Because the phylogeny is ultrametric, sister taxa necessarily share identical ED values and therefore receive the same ED-based rank. Differences between ED- and AED-based ranking, and between $v$- and AED-based ranking were used to assess how the integration of evolutionary distinctiveness and composite vulnerability changed species prioritization. Rank shifts between ED, $v$ and AED-based rank were used to identify species re-prioritized by the integrated index. To further assess the effect of sister-species representation on prioritization, the composition of the ten (five in the complete dataset) highest-ranked species was compared with that of the corresponding sister-collapsed dataset; for each set, species that left the top ten (five in the complete dataset) when sister pairs were collapsed and species that entered were recorded. This comparison was used to evaluate how accounting for sister-species relationships and retaining the more vulnerable representative of each pair affected the composition of the highest-priority group.

To evaluate whether integration changes species priorities relative to any single facet alone, we compared the AED ranking with rankings based on each facet independently. For each of the six dataset (full and sister-collapsed sets of the complete, two-facet minimum, and one-facet minimum datasets), we (i) computed the overlap between the top ten species by AED and the top ten species by each facet alone (ED, ECO, GI, and $v$); (ii) computed the absolute rank shift between ED and AED for each species and tested its association with each facet using 10,000 permutations of the facet values.

Concordance between AED and each of its components was assessed with Spearman's $\rho$ and Kendall's $\tau$-b, the latter explicitly accounting for the ED ties introduced by sister pairs. Both statistics were computed on the full set and on a sister-collapsed set. For the latter, one species was retained from each sister pair, specifically the member with the higher $v$ score; species not belonging to sister pairs were retained unchanged. This procedure intentionally favored the more vulnerable member of each pair. Consequently, correlations from the sister-collapsed dataset describe relationships among the more vulnerable representatives of sister pairs and should not be interpreted as estimates from an unbiased subset of the original species pool.

The relationship between AED and IUCN Red List categories was explored using two complementary statistics and both the complete and sister-collapsed datasets. First, Spearman's rank correlation was calculated between normalized AED and an ordinal representation of IUCN status, assigning scores of 1, 2, 3, 4 and 5 to LC, NT, VU, EN and CR, respectively; Data Deficient species were excluded from this analysis. Second, the discriminatory performance of AED in distinguishing threatened from non-threatened species was evaluated using the area under the receiver operating characteristic curve (AUC). Species classified as VU, EN or CR were considered threatened, whereas those classified as LC or NT were considered non-threatened. The normalized AED was used as the continuous predictor score, with higher values indicating greater conservation priority. AUC values were calculated using the R package pROC v1.19.1 (Robin et al., 2011) with fixed direction so that AUC $< 0.5$ means threatened species have lower AED. Spearman correlations were calculated using base R with exact = FALSE to accommodate tied observations. Given the relatively small IUCN sample sizes and the absence of a closed-form standard error for AUC, we quantified statistical uncertainty and the influence of individual observations across all six analyses. Specifically, for each analysis, we calculated: (i) stratified bootstrap 95% confidence intervals for AUC based on 5,000 replicates, resampling threatened and non-threatened species separately to preserve their respective sample sizes; (ii) two-sided permutation-based P values for Spearman’s $\rho$, Kendall’s $\tau$, and AUC, using 20,000 permutations of IUCN categories; (iii) the range of Spearman’s $\rho$ across leave-one-species-out analyses, together with the number of exclusions yielding $P < 0.05$; (iv) for the complete dataset, the range of $\rho$ across leave-one-sister-pair-out analyses; and (v) Benjamini–Hochberg-adjusted P values to account for multiple testing across the six variants.

We examined the marginal distributions of the three input variables (ECO, GI and ED) and of AED before testing their associations. ECO was strongly right-skewed (skewness 2.23, Shapiro–Wilk $P = 5.6 \times 10^{-6}$), with three species exceeding the $1.5 \times$ IQR outlier fence of 44.6% (*H. fisheri* 92.1%, *H. plantifrons* 58.8%, *H. denise* 45.8%). GI was approximately symmetric (skewness $-0.03$, $P = 0.59$), ED was right-skewed (skewness 1.15, $P = 1.3 \times 10^{-3}$), and AED among the 18 complete species was mildly right-skewed (skewness 0.57, $P = 0.039$). Because all tests of association in this study use rank-based methods, the skewness of the inputs does not invalidate the tests. However, as a sensitivity analysis, we recomputed AED for the 18 complete species under four PA transformations: (i) min–max over all species with PA data (0.9–92.1%, the primary scale); (ii) min–max over the 18 complete species only (2.3–31.0%); (iii) log-transformation followed by min–max; and (iv) rank-transformation. For each scale we computed Spearman $\rho$ between the resulting AED and the primary AED, the overlap of the top-5 and top-10 species, and the Spearman $\rho$ and AUC with IUCN status.

To evaluate whether the primary prioritization results were consistent across different levels of data completeness, we additionally analyzed the intermediate two-facet minimum dataset (31 species) and the complete dataset (18 species), alongside the primary one-facet minimum dataset (39 species)(Appendix S2 – Table S1). Facets supplied by a close-relative proxy (e.g., ED for the sister species *H. jayakari* and *H. fuscus*) counted as observed. Missing GI was not imputed from phylogeny as it showed no phylogenetic signal (Pagel’s $\lambda \approx 0$; Blomberg’s $K = 0.24$, $P = 0.60$). Missing facet values were each drawn independently for each species in each of 1,000 draws by sampling with replacement from the observed values of that facet. *H. cf. mohnikei* was excluded as it duplicates *H. mohnikei*.

Within each draw, $v$ and AED were recomputed and species re-ranked (ties.method = average). For each species we report median AED and rank, the 95% interval (2.5th–97.5th percentiles) and P(top 10). Species were classed as robust ($P \geq 0.90$), likely (0.50–0.89), possible (>0–0.49) or low (0). The final ranking was ordered by median rank, then P(top 10), then median AED, with unique integer ranks for tables. A point AED, with each missing facet set to the mean of its observed values, was used only for visualization (reported in figure captions) and for the $v$ correlations below.

The complete dataset (18 species with all three facets observed) was used to evaluate the reliability of the imputation procedure and the sensitivity of prioritization to data completeness. Three approaches were used to validate the extended analyses against this complete-case reference dataset. (i) Order check and PA-scaling sensitivity: AED was recomputed for the 18 species with PA coverage normalized across the 18 (2.3–31.0%) and across all species (0.9–92.1%) and compared the two orders with Spearman and Kendall coefficients, the number of species changing rank, the maximum shift, and top-5 and top-10 overlap. Complete species carry no random values, so their order is identical in every draw; correlating their original and median extended ranks gives the same result and is not reported separately. (ii) Leave-one-facet-out (LOFO) procedure: for each of the 18 complete species and each of its three facets in turn (54 combinations), the facet was masked and 1,000 values were drawn from the observed pool of that facet. AED and rank were recomputed across the 18-species set in each draw, and the resulting rank distribution was compared with the species’ true rank (computed from all three measured facets). We recorded whether the true rank fell inside the 95% interval, the absolute error |median masked rank − true rank|, and whether the median exactly recovered the true rank. For species with imputed facets no external truth exists, so their uncertainty is reported by their rank intervals. (iii) Comparison across levels of data completeness: the intermediate two-facet minimum and primary one-facet minimum datasets were used to assess whether the prioritization patterns obtained with fewer observed facets were consistent with those obtained from the complete-case reference. Species-level median ranks, rank intervals and top-10 prioritization probabilities were examined in relation to the complete-data rankings.

Both sister-collapse and IUCN tests were repeated on the full extended sets (31 species at the two-facet minimum, 39 at the one-facet minimum) and on sister-collapsed sets. The collapsed set kept, from each pair present in the data, the member with the higher point-estimate $v$ (ties broken by the lower median rank), the same rule as in the complete-data analysis, and kept every species without a sister. This left 24 species at the two-facet minimum (removed: *H. breviceps, H. denise, H. kuda, H. spinosissimus, H. algiricus, H. subelongatus, H. hippocampus*) and 31 at the one-facet minimum (removed: *H. breviceps, H. denise, H. casscsio, H. spinosissimus, H. algiricus, H. subelongatus, H. capensis, H. hippocampus*). Spearman correlations and Kendall $\tau$ were computed between median

AED and ED, and between median AED and the point estimate of $v$ (missing facets set to the observed mean); ED correlations used species with an ED value (33 of 39, and 25 of 31 after collapsing, at the one-facet minimum). For IUCN, ordinal categories (LC to CR scored 1 to 5) were correlated with median AED (Spearman, exact = FALSE; Kendall $\tau$), and the AUC for threatened versus non-threatened species was computed with pROC, with the direction fixed so that higher AED indicates threat (AUC $< 0.5$ means threatened species have lower AED). Data Deficient and Not Evaluated species were excluded from this analysis.

All figures were generated using ArcGIS, Microsoft Excel v3.6.5 (Microsoft Corporation, 2023), and the R packages ggplot2 v4.0.3 (Wickham, 2016) and patchwork v1.3.2 (Pedersen, 2025). The complete analytical workflow is provided in the accompanying scripts.

### Supplementary Results

#### *Genetic population structure*

Admixture, PCA and phylogenetic analyses detected ongoing admixture between *H. casscsio* and *H. fuscus* (Appendix S2 - Fig. S18-S23). In some species, PCA revealed potential subdivision into two or three groups within each species (Appendix S2 - Fig. S21); however, Admixture cross-validation consistently supported a single population within each species (Appendix S2 - Fig. S22). We therefore treated each species as a single population in subsequent analyses.

#### *Genetic diversity, load and inbreeding*

$\pi$ was highest in *H. casscsio*, likely associated with gene flow from *H. fuscus*, and lowest in *H. kelloggi* (Appendix S2 - Fig. S17c). *H. camelopardalis* and *H. casscsio* maintained moderate $\pi$ despite relatively small $N_e$ estimates. $\theta$ was highest in *H. mohnikei* and lowest in *H. kelloggi* (Fig. 3c). Most species had negative or near-zero F values, but *H. barbouri, H. casscsio, H. comes, H. erectus, H. hippocampus, H. kuda, H. reidi, H. spinosissimus,* and *H. trimaculatus* showed some excess homozygosity (Appendix S2 - Fig. S17b). Mean $F_{ROH}$ was highest in *H. reidi* and *H. abdominalis* and otherwise broadly recapitulated F patterns (Fig. 3d, further details in Supplementary Discussion). $F_{ROH}$ was negatively associated with $\theta$ and $N_e$ (Fig. 3f,j), with species such as *H. reidi, H. kuda* and *H. kelloggi* combining high $F_{ROH}$ with relatively low genetic diversity and small $N_e$, whereas *H. camelopardalis, H. hippocampus* and *H. ingens* showed the opposite pattern (Fig. 3b-d). Elevated realised and masked load occurred in *H. zosterae* and *H. camelopardalis*, while *H. mohnikei* and *H. ingens* showed the largest masked loads, and *H. trimaculatus* and *H. subelongatus* elevated realised load (Appendix S2 - Fig. S15b-c). Realized load was enriched for low- and moderate-effect variants, whereas masked load was spread more evenly across predicted effect categories, consistent with buffering of deleterious alleles in heterozygous form (Appendix S2 - Fig. S25). SnpEff-based estimates showed broadly concordant interspecific patterns (Appendix S2 - Fig. S26).

#### *Phylogenetic signal and robustness of genetic associations*

Across species, $\theta$ was negatively associated with $F_{ROH}$ after accounting for phylogenetic relationships (PGLS, $R^2 = 0.44$, $q = 0.00160$; Fig. 3f). Conversely, total GERP-based genetic load increased with $\theta$ ($R^2 = 0.46$, $q = 0.00160$; Fig. 3g) and decreased with $F_{ROH}$ ($R^2 = 0.58$, $q = 0.000576$; Fig. 3h). $N_e$ was positively associated with $\theta$ ($R^2 = 0.26$, $q = 0.0186$; Fig. 3i), negatively associated with $F_{ROH}$ ($R^2 = 0.34$, $q = 0.00680$; Fig. 3j), and positively associated with total GERP load ($R^2 = 0.50$, $q = 0.00135$; Fig. 3k). All six associations remained statistically significant after Benjamini–Hochberg adjustment. These relationships indicate that species with larger $N_e$, higher genetic diversity and lower inbreeding carried a higher genetic load, i.e., species retaining diversity also harbour substantial putatively deleterious mutations. Estimated residual phylogenetic signal ranged from approximately zero for the associations of $\theta$ and $F_{ROH}$ with $N_e$, to 0.383 for the association between $F_{ROH}$ and $\theta$, and 0.783–1.000 in models with total genetic load as the response variable. For three of the six models, the 95% interval for $\lambda$ spanned the entire range from 0 to 1, precluding robust comparisons of phylogenetic signal among models. All six associations were robust to resampling individuals within species (2,000 bootstrap replicates; the central 95% ranges excluded zero; Appendix S2 – Fig. S27) and, for five of them, to alternative model specifications ($\lambda$ fixed at 0 or 1, log10-transformed $N_e$, Bayesian phylogenetic mixed models; PGLS $P \leq 0.015$, pMCMC $\leq 0.010$) and to the removal of any single species (maximum $P = 0.017$; Appendix S2 – Table S40). The only exception was the $N_e$–heterozygosity association: it was positive in every specification (standardized slope 0.41–0.76) but not supported with log10 $N_e$ and $\lambda$ estimated at its lower bound ($P = 0.066$; $R^2 = 0.17$), and in leave-one-species-out refits 20 of 21 had $P < 0.05$ (maximum $P = 0.050$). The most influential species for this relationship was *H. fuscus*, which had the lowest $N_e$; excluding it strengthened the association (standardized slope 0.62 vs 0.51; $P = 0.0035$). The negative $F_{ROH}$–$\theta$ association persisted when heterozygosity outside ROH was used (standardized slope −0.63; $P = 0.0012$; pMCMC $= 0.001$), suggesting that it was not solely explained by the inclusion of ROH in the $\theta$ estimate.

Associations between masked load, $\theta$, $N_e$ and $F_{ROH}$ were robust to model specification and to the removal of any single species (all alternative specifications $P \leq 0.013$, pMCMC $\leq 0.004$; leave-one-out maximum $P = 0.007$). We found no statistical support for associations between realised load and $\theta$, $F_{ROH}$ or $N_e$ ($R^2 \leq 0.05$, $q \geq 0.45$; Appendix S2 – Fig. S15h-j) under any alternative specification (all $P \geq 0.16$; all 95% HPD intervals included zero) or in any leave-one-species-out refit (Appendix S2 – Table S41). ROH longer than 1 Mb were not statistically associated with $N_e$ ($q = 0.45$) or realised load ($q = 0.45$; Appendix S2 – Fig. S15k-l); these findings were unchanged with log10-transformed responses (all $P \geq 0.059$ with $\lambda$ estimated; all mixed-model HPD intervals included zero), although two associations reached $P < 0.05$ with $\lambda$ fixed at 1 ($F_{ROH}$>1Mb with $N_e$, $P = 0.050$; realised load with $F_{ROH}$>1Mb, $P = 0.011$). Tajima's D was negative in all species (species means −2.2 to −0.1; Fig. S16b), consistent with an excess of rare variants; the sole positive value occurred in *H. camelopardalis* and was estimated from only two individuals. $\pi$ increased with $\theta$ across species ($R^2 = 0.48$, $P = 5.2 \times 10^{-4}$, $q = 0.0010$; Appendix S2 - Fig. S17e). Within species, individuals with higher $F_{ROH}$ also had higher F (pooled within-species $r = 0.34$, $P = 1.1 \times 10^{-10}$; Appendix S2 - Fig. S17f), whereas species-mean F was not associated with $F_{ROH}$ ($R^2 = 0.04$, $P = 0.38$; Appendix S2 - Fig. S17d)—as expected for a coefficient estimated relative to each species' own allele frequencies.

Genetic profiles overlapped across IUCN Red List categories, with threatened species spanning a broad range of $N_e$, $\theta$, $F_{ROH}$ and total GERP-based genetic load values (Appendix S2 - Fig. S14). Some Vulnerable or Endangered species retained comparatively high genetic diversity or low inbreeding, e.g., *H. capensis* retained comparatively high $\theta$ and lower $F_{ROH}$ than many other species, whereas the Near Threatened *H. reidi* exhibited the highest mean $F_{ROH}$ among the sampled species (Fig. 3c-d). Species combining low diversity, high inbreeding or high load included Least Concern, Data Deficient and Not Evaluated species (e.g., *H. hippocampus*, *H. fuscus*), whereas some Vulnerable or Endangered species (e.g., *H. capensis*) retained comparatively favourable profiles (Fig. 3, Appendix S2 - Fig. S14-S17). These descriptive patterns highlight genetic variation within and across IUCN conservation categories, although sparse and uneven species representation limited generalization to category-level differences.

##### *Spatial overlap among SRI, PI, and GI*

Areas identified by only one index were distributed across the Americas, eastern and western Africa, and Southeast Asia (Appendix S2 – Fig. S28–29a–c). Areas shared by two indices were concentrated in the Indo-West Pacific, the Gulf of Mexico/America and surrounding American coasts. In the Indo-West Pacific, they formed an extensive band spanning the Bay of Bengal, Andaman Sea, South China Sea and Indonesian archipelago, with additional peripheral clusters along India, Sri Lanka and northern Australia (Appendix S2 – Fig. S28). Overlap involving SRI area was smaller in absolute terms but accounted for most of its spatial extent: GI–SRI overlap covered 37,232 $km^2$ (1.07% of GI and 75.64% of SRI), while PI–SRI overlap covered 42,082 $km^2$ (1.39% of PI and 85.50% of SRI). Thus, GI and PI showed substantial spatial agreement, whereas SRI identified more restricted areas that were largely nested within the distributions of the other two indices. Of the 4,135,479 $km^2$ flagged by at least one index (sum of the three overlap classes), SRI accounted for 49,220 $km^2$ (1.2%). Their spatial overlap suggests that some regions consistently emerge as priorities across different biodiversity facets, whereas others are highlighted by only one or two indices.

##### *Spatial overlap between INI and its component indices*

Spatial overlap analysis revealed marked differences in the extent and relative distribution of suitable areas across the three index pairs. The largest absolute overlap occurred between PI and INI, encompassing 2,550,944.79 $km^2$. This shared area represented 84.32% of the suitable area identified by PI and 88.66% of that identified by INI, indicating strong spatial correspondence between the two suitability surfaces. The overlap between GI and INI was also substantial, covering 2,190,983.72 $km^2$, equivalent to 62.83% of the suitable area identified by GI and 76.15% of that identified by INI. Thus, although considerable, the spatial correspondence was lower than that observed between PI and INI. By contrast, the overlap between SRI and INI was considerably smaller, covering 45,878.29 $km^2$. Despite its limited absolute extent, this shared area represented 93.21% of the suitable area identified by SRI, but only 1.59% of that identified by INI. This pronounced asymmetry indicates that nearly all areas identified as suitable by SRI were also identified by INI, although they accounted for only a small fraction of the total suitable area identified by INI (Appendix S2 – Fig. S29d).

##### *Sensitivity of INI to species coverage*

INI spatial distribution was broadly consistent between analyses based on 18 and 35 species, indicating that the overall spatial pattern was relatively robust to differences in species and data coverage (Fig. 2; Appendix S2 – Fig. S29d-S30). Although values differed significantly (Wilcoxon signed-rank test, $P < 0.001$; median difference = 0.058; rank-biserial correlation = 0.46), they were strongly positively correlated (Spearman’s $\rho = 0.80$, $P < 0.001$). Spatial differences were clustered (global Moran’s $I = 0.83$, permutation $P = 0.001$; 10,000 pixels, $k = 8$ neighbours, median neighbour distance = 31.9 km), indicating that discrepancies were spatially structured rather than randomly distributed. Local cluster classifications agreed for 74.2% of sampled pixels (7,419/10,000), while opposite High–High versus Low–Low classifications were rare (0.35%). Thus, both maps broadly identified the same hotspots and coldspots, despite differences in cluster extent and delineation (Fig. 2; Appendix S1; Appendix S2 – Fig. S29d-S30).

##### *AED rank shifts and sister-species collapse*

AED correlated most strongly with ED (Spearman $\rho$ = 0.85–0.88 across variants) and less strongly with GI ($\rho$ = 0.54–0.70) and ECO ($\rho$ = 0.16–0.45; Appendix S2 – Table S42). Permutation tests of the magnitude of the |ED–AED| rank shift against ECO, GI, ED and $v$ individually gave $P > 0.05$ in every variant (Appendix S2 - Table S44). In the two-facet analysis, *H. reidi* (+9), *H. patagonicus* (+8) and *H. algiricus* (+7) rose, whereas *H. fisheri* (−11) and *H. denise* (−7) fell. In the one-facet analysis, the largest promotions included species with missing ED (*H. minotaur* +16, *H. sindonis* +16, *H. tristis* +15, *H. zebra* +14). These shifts were partly driven by imputation and should be interpreted cautiously (Appendix S2 - Table S43 - S45). The largest demotion was *H. fisheri* (−18), whose 92.1% range protection lowers its ECO score. These shifts reflect the joint contribution of evolutionary distinctiveness and composite vulnerability to prioritization

The four highest-ranked species in the complete dataset (*H. abdominalis*, *H. trimaculatus*, *H. kelloggi* and *H. camelopardalis*) retained their relative order across the complete, two-facet and one-facet sister-collapsed rankings. Sister-species collapse did not alter the composition of the highest-priority group, which remained unchanged among the top five species in the complete set and the top ten in the extended sets. Below these thresholds, some ranks shifted because higher-ranked species were removed, not because priority scores changed. These shifts were smaller than those from data integration (Appendix S2 - Tables S43, S45).

##### *Association between AED and IUCN*

AED was not positively associated with IUCN Red List status in any dataset (Appendix S2 - Table S42). Across the complete, two-facet and one-facet analyses, Spearman correlations ranged from −0.21 to −0.44 and AUC values from 0.30 to 0.40, indicating poor discrimination of threatened from non-threatened species (Appendix S2 - Table S42). Power was limited: the complete dataset contained only three non-threatened species among the 15 with an IUCN category (*H. abdominalis*, *H. reidi*, and *H. zosterae*), against 12 threatened ones (Appendix S2 - Table S1). None of the associations remained statistically significant when uncertainty and multiple testing were taken into account.

The 95% bootstrap confidence intervals for AUC included 0.5 in all six variants: complete full, 0.00–0.67; complete collapsed, 0.00–0.67; two-facet full, 0.08–0.58; two-facet collapsed, 0.06–0.61; one-facet full, 0.15–0.60; and one-facet collapsed, 0.16–0.66. Permutation P values for AUC ranged from 0.17 to 0.47. Spearman’s $\rho$ ranged from −0.21 to −0.44, with unadjusted and permutation P values of 0.06–0.35. Leave-one-species-out analyses further indicated that the Spearman association was not driven by any single species: in the two-facet full set, $\rho$ retained a consistently negative direction, ranging from −0.34 to −0.57 across species exclusions.

##### *AED imputation and PA scaling*

Validation analyses supported the robustness of the imputation-based prioritization. In leave-one-facet-out (LOFO) tests, observed species ranks fell within the corresponding imputed 95% intervals in all species-by-facet combinations. Median absolute rank errors were 0.5, 2 and 3 positions for ECO, GI and ED respectively. Rankings were concordant across PA scales ($\rho$ = 0.94–1.00; top-five overlap 5/5; top-ten overlap 9–10/10). The IUCN association was scale-sensitive: $\rho$ ranged from −0.19 (18-species and rank scales) to −0.41 (all-species scale), and AUC from 0.31 to 0.44, with only the all-species scale reaching nominal significance. The all-species scale, selected *a priori* to ensure comparability with the extended analysis, yielded the strongest IUCN association, whereas the 18-species and rank scales produced non-significant associations.

### Supplementary species-level notes on genetic patterns

Interspecific variation in genome-wide diversity likely reflects the compound influence of demographic history and connectivity (Fig. 3c, Appendix S2 - Fig. S17). Sea levels and climate over the past ~1 million years have shaped seahorse population dynamics differently across species, with some experiencing increased $N_e$ during warm periods and others the opposite (C. Li et al., 2021), generating heterogeneity in genetic diversity even among species with similar contemporary $N_e$. A positive association between $\theta$ (and $\pi$) and $N_e$ was detectable across the dataset, consistent with the neutral expectation that larger populations accumulate more genetic variation (Fig. 3c,i, Appendix S2 - Fig. S17). Notable deviations included *H. camelopardalis* and *H. casscsio*, which retained moderate diversity despite relatively small $N_e$ (Fig. 3c,i, Appendix S2 - Fig. S17c), suggesting a lagged genetic response to recent decline, or the persistence of diversity from historically larger or better-connected populations, or unresolved taxonomic complexity. In *H. casscsio*, ongoing admixture with *H. fuscus* likely also contributes to its elevated diversity, illustrating how connectivity can buffer genetic erosion as population size reduces. Conversely, *H. mohnikei* showed relatively low $\pi$ despite comparatively large $N_e$ (Appendix S2 - Fig. S17c), potentially reflecting historical bottlenecks, founder effects, or selective sweeps linked to major biogeographic events such as the closure of the Tethys Seaway (C. Li et al., 2021; Stiller et al., 2022).

Inbreeding values based on heterozygosity (F, Appendix S2 - Fig. S17b) and runs of homozygosity ($F_{ROH}$, Fig. 3d) largely reinforced these patterns while providing insight into the temporal scale of demographic processes. The predominantly negative or near-zero F values observed across most species indicate limited evidence of ongoing inbreeding and generally high relative genome-wide heterozygosity (Appendix S2 - Fig. S17b). Even species currently classified as Endangered or Vulnerable retained relatively low F, e.g., *H. capensis*, suggesting that recent ecological pressures have not yet translated into substantial genetic erosion. In contrast, *H. zosterae*, listed as Least Concern, exhibited a comparatively higher (closer to zero) F value, which may reflect reduced heterozygosity or underlying population structure. However, several species exhibited positive F values indicative of excess homozygosity, including *H. barbouri, H. casscsio, H. comes, H. hippocampus, H. kuda, H. reidi, H. trimaculatus*, and most strikingly *H. erectus*. These patterns were not well predicted by $N_e$: *H. erectus*, despite the highest $N_e$ in the dataset (Fig. 3b), showed the greatest excess of homozygosity by F (Appendix S2 - Fig. S17b), but it was not among the species with the highest $F_{ROH}$ (Fig. 3d), likely due to old shared ancestry. Consistent with this, *H. erectus* is not among the species with $F_{ROH} > 0.50$, with the highest total ROH burden (*H. algiricus, H. jayakari, H. kuda*) or with elevated long ROH (*H. algiricus, H. barbouri, H. reidi*), and its mean $F_{ROH}$ is well below that of *H. reidi* and *H. abdominalis* (Fig. 3b,e; Appendix S2 - Fig. S15d, S17b-c, S24). Its excess homozygosity therefore does not appear to reflect recent or extended autozygosity. In contrast, several species with smaller $N_e$ retained higher levels of heterozygosity and lower inbreeding (Fig. 3, Appendix S2 - Fig. S15d, S17b-c, S24). The partitioning of ROH values into a larger, low-to-moderate cluster and a smaller, distinctly elevated subset—comprising *H. reidi, H. abdominalis, H. kuda, H. kelloggi, H. barbouri*, and *H. algiricus* ($F_{ROH}$ > 0.50, Fig. 3e)—suggests that in these species long-term autozygosity has accumulated to levels with potential fitness consequences. The dominance of short ROH across all species indicates that the primary inbreeding signal genus-wide is historical, reflecting sustained demographic contraction over timescales exceeding ~160 generations (Appendix S2 - Fig. S24). This interpretation is reinforced by the negative relationships observed between $F_{ROH}$, $\theta$, and $N_e$ (Fig. 3f,j): the species carrying the highest inbreeding burdens tend to be those characterized by the lowest genetic diversity and smallest long-term population sizes, consistent with a scenario in which prolonged demographic contraction has driven the progressive erosion of heterozygosity through genetic drift and unavoidable inbreeding in small populations. This pattern holds with heterozygosity measured outside ROH (standardized slope −0.63, $P = 0.0012$), so the relationship is not an artefact of ROH being counted in genome-wide heterozygosity. In contrast, ROH > 1 Mb were not associated with $N_e$ ($q = 0.45$, Fig. S3d,k), which suggests that the $N_e$–$F_{ROH}$ relationship is carried by short, ancient ROH rather than by recent inbreeding. Nevertheless, proportionally elevated long ROH in *H. reidi* and *H. abdominalis* ($F_{ROH}$ >1Mb exceeding 0.05**,** Appendix S2 - Fig. S15d, S24) —segments indicative of autozygosity arising within approximately the last ~80 generations—signal a superimposed. Long ROH are the genetic signature of recent common ancestry between parents, and their occurrence at elevated frequencies indicates that contemporary population sizes may be sufficiently small to permit close-kin mating at non-trivial rates. In contrast, the uniformly low ROH counts across all length classes in *H. ingens, H. comes, H. mohnikei,* and *H. camelopardalis* suggest comparatively stable long-term demographic histories (Appendix S2 - Fig. S15d, S24). The absence of a clear relationship between inbreeding and IUCN threat category reinforces that these formal conservation assessments do not map straightforwardly onto genetic metrics (Appendix S2 - Fig. S1, S17b).

Tajima's D values revealed signatures of positive selection or population expansion across all species (Appendix S2 - Fig. S17b), likely reflecting Pleistocene-driven demographic oscillations (C. Li et al., 2021; Stiller et al., 2022). The positive Tajima's D in *H. camelopardalis* is more concerning, being consistent with a recent reduction in $N_e$, though the small sample size limits inference. This pattern would fit its moderate diversity and low $F_{ROH}$, because a very recent decline is expected to alter the allele-frequency spectrum before it erodes diversity or generates long ROH. The absence of a clear relationship between Tajima's D values and IUCN Red List categories (Appendix S2 - Fig. S16b) across the dataset is consistent with the broader pattern emerging from the other indices, further emphasizing that demographic history and current extinction risk capture different aspects of conservation vulnerability.

Homozygous ancestral variants dominated the variant composition, with a reduced number of homozygous derived polymorphisms across all species (Appendix S2 - Fig. S33), consistent with rapid and relatively recent radiative speciation (~20 Ma) (C. Li et al., 2021). Among the species investigated, *H. jayakari* harboured the largest proportion of ancestral polymorphisms, while *H. trimaculatus* had accumulated the greatest number of derived variants. *H. zosterae* and *H. mohnikei* showed the largest proportion of heterozygous loci. These differences may partly reflect variation in effective population size, as larger populations are expected to retain ancestral polymorphisms for longer, consistent with the relatively large inferred $N_e$ of *H. jayakari*, whereas the smaller inferred $N_e$ of *H. trimaculatus* may contribute to its greater accumulation of derived variants (deeper historical estimates from PSMC, (C. Li et al., 2021)). *H. zosterae* and *H. mohnikei* showed the highest proportions of heterozygous loci, potentially reflecting differences in gene flow or historical hybridization or selection favoring heterozygotes. The demographic and evolutionary processes underlying these interspecific differences, however, remain to be tested explicitly.

Genetic load provided the clearest evidence that genetic vulnerability does not necessarily mirror current conservation status and revealed long-term extinction risks. Across all species, masked load consistently exceeded realised load (Appendix S2 - Fig. S15b-c, S25-S26); it increased with $\theta$ and $N_e$ and decreased with $F_{ROH}$ (Appendix S2 - Fig. S15e-g; $R^2 = 0.46$, 0.51 and 0.59, respectively; all $q \leq 0.0026$), so highly inbred species generally carried lower masked load, whereas realised load was not associated with $\theta$, $F_{ROH}$ or $N_e$ (Appendix S2 - Fig. S15h-j; $R^2 \leq 0.05$, $q \geq 0.45$). Together with the enrichment of weakly to moderately deleterious variants (Appendix S2 - Fig. S25-S26), these patterns suggest that purifying selection is effectively removing many highly deleterious mutations of proximate concern — at least under current demographic conditions. However, the positive association between masked load and $N_e$ (Appendix S2 - Fig. S15g) highlights an important long-term risk. Larger populations can harbour more weakly deleterious alleles maintained at low frequencies by mutation–selection balance, whereas small, highly inbred populations may have experienced purging through increased exposure of recessive deleterious alleles to purifying selection, or stochastic loss of such variants through genetic drift. The absence of an association between realised load and $F_{ROH}$, including $F_{ROH} > 1$ Mb (Appendix S2 - Fig. S15i,l), provides no evidence that more inbred species currently express a higher genetic load, but neither does it provide direct evidence of purging. Given the limited number of species and the substantial within-species variability in realised load, this lack of statistical support should not be interpreted as evidence that these relationships are absent. If populations that were historically large undergo demographic declines accompanied by increasing inbreeding, as may occur in species experiencing substantial habitat degradation and overexploitation, previously masked deleterious variants may become expressed, while the frequencies of some harmful alleles may increase (Bertorelle et al., 2022). These processes could reduce fitness and further exacerbate demographic decline. Species such as *H. mohnikei* and *H. ingens* harboured particularly large masked loads and may therefore be especially vulnerable to future demographic deterioration. *H. kelloggi,* showing lowest mean total load, is also the species with the lowest heterozygosity. *H. zosterae* and *H. camelopardalis* exhibited elevated realised and masked loads simultaneously, suggesting that genetic risk may already be emerging in these species. This pattern is especially noteworthy because neither species currently holds an IUCN Red List category (Least Concern and Data Deficient, respectively) commensurate with the level of genetic vulnerability documented here. *H. trimaculatus* and *H. subelongatus* similarly show elevated realised loads warranting closer attention (Appendix S2 - Fig. S15b-c).
