## Appendix S2 for "Multidimensional biodiversity assessment reveals conservation gaps in seahorses"


#### Appendix S2- Supplementary Figures and Tables

##### Index Figures


Fig. S1. Protective coverage (%) and total surface ($Km^2$) across the different *Hippocampus* species considered in the study. Species are presented in descending order of protective coverage, while “All species” represents the overall value across all species analyzed.

Fig. S2. Global map of seahorse species richness considering one species. Total distribution = blue; Part of the total distribution that is included in protected areas = red; Protected areas (not all of them are visible due to their reduced size) = yellow; Countries = grey.

Fig. S3. Global map of seahorse species richness considering two species. Total distribution = blue; Part of the total distribution that is included in protected areas = red; Protected areas (not all of them are visible due to their reduced size) = yellow; Countries = grey.

Fig. S4. Global map of seahorse species richness considering three species. Total distribution = blue; Part of the total distribution that is included in protected areas = red; Protected areas (not all of them are visible due to their reduced size) = yellow; Countries = grey.

Fig. S5. Global map of seahorse species richness considering four species. Total distribution = blue; Part of the total distribution that is included in protected areas = red; Protected areas (not all of them are visible due to their reduced size) = yellow; Countries = grey.

Fig. S6. Global map of seahorse species richness considering five species. Total distribution = blue; Part of the total distribution that is included in protected areas = red; Protected areas (not all of them are visible due to their reduced size) = yellow; Countries = grey.

Fig. S7. Global map of seahorse species richness considering six species. Total distribution = blue; Part of the total distribution that is included in protected areas = red; Protected areas (not all of them are visible due to their reduced size) = yellow; Countries = grey.

Fig. S8. Global map of seahorse species richness considering seven species. Total distribution = blue; Part of the total distribution that is included in protected areas = red; Protected areas (not all of them are visible due to their reduced size) = yellow; Countries = grey.

Fig. S9. Global map of seahorse species richness considering eight species. Total distribution = blue; Part of the total distribution that is included in protected areas = red; Protected areas (not all of them are visible due to their reduced size) = yellow; Countries = grey.

Fig. S10. Global map of seahorse species richness considering nine species. Total distribution = blue; Part of the total distribution that is included in protected areas = red; Protected areas (not all of them are visible due to their reduced size) = yellow; Countries = grey.

Fig. S11. Global map of seahorse species richness considering ten species. Total distribution = blue; Part of the total distribution that is included in protected areas = red; Protected areas (not all of them are visible due to their reduced size) = yellow; Countries = grey.

Fig. S12. Percentage of protected areas covered the classes of the indexes Species Richness (a), Phylogenetic (b), and Genomic (c, see Table S1 – Species richness (a), Phylogenetic and endmism (b), and Genomic (c) coloumns for details on the seahorse species analysed).

Fig. S13. Global spatial patterns of phylogenetic diversity (A) and phylogenetic endemism (B) for seahorses (see Table S1 - Phylogenetic and endemism coloumn for details on the seahorse species analysed), calculated across a global grid of coastal/marine cells. Phylogenetic diversity reflects the cumulative evolutionary richness of species present in each cell. Phylogenetic endemism highlights areas where evolutionarily distinct lineages have restricted ranges.

Fig. S14. Variation in genetic indicators across IUCN Red List categories. Species-level estimates of (A) effective population size (*Ne*), (B) genome-wide heterozygosity (theta, $\theta$), (C) inbreeding $F_{ROH}$, and (D) weighted (corrected by callability) total GERP-based genetic load. Each point represents one species, with horizontal jitter to reduce overlap. These genetic metrics are individual-based species means. Labels indicate the number of species with available estimates in each category and panel. Please note that y-axis scales differ among panels. Colours indicate IUCN Red List categories as in Fig. 3. Abbreviations: EN, Endangered; VU, Vulnerable; NT, Near Threatened; LC, Least Concern; DD, Data Deficient; and NE, Not Evaluated.

Fig. S15. Components of genetic load and recent inbreeding across seahorse species. (A) Species-level phylogeny from Li et al. (2021). (B–D) Weighted masked GERP-based genetic load (B), realized GERP-based genetic load (C) and inbreeding from ROH longer than 1 Mb ($F_{ROH}$ >1Mb; D). Small translucent points represent individuals, large points species means, and horizontal bars ±1 standard deviation; species follow the phylogenetic order in A. The missing entry for *H. abdominalis* in panel A and B indicates unavailable data, as this species served as the outgroup, rather than representing a zero total genetic load. (E–L) Species-level PGLS associations: masked load with $\theta$ (E), $F_{ROH}$ (F) and *Ne* (G); realized load with $\theta$ (H), $F_{ROH}$ (I) and *Ne* (J); $F_{ROH}$ >1Mb with *Ne* (K); and realized load with $F_{ROH}$ >1Mb (L). Dashed lines show fitted PGLS relationships and are drawn only for associations with $q < 0.05$. Each panel reports $R^2$, the unadjusted P value and the Benjamini–Hochberg-adjusted q value (eight comparisons). Estimated Pagel’s $\lambda$ and number of species per model: (E) $\lambda = 0.97$, $n = 20$; (F) $\lambda = 0.87$, $n = 20$; (G) $\lambda = 0.73$, $n = 20$; (H) $\lambda = 0.86$, $n = 20$; (I) $\lambda = 0.87$, $n = 20$; (J) $\lambda = 0.84$, $n = 20$; (K) $\lambda \approx 0$, $n = 21$; (L) $\lambda = 0.97$, $n = 20$. Standardized slopes are given in Appendix S2 - Table S1. Abbreviations: EN, Endangered; VU, Vulnerable; NT, Near Threatened; LC, Least Concern; DD, Data Deficient; and NE, Not Evaluated.

Fig. S16. Tajima’s D across seahorse species and its associations with the main genetic indicators. (A) Species-level phylogeny from Li *et al.* (2021). (B) Tajima’s D for each species, calculated in 50-kb windows and averaged across windows; bars extend from zero, so negative values, reflecting an excess of rare variants, point left. Open bar: *H. camelopardalis*, represented by two individuals; its value is shown but was excluded from the models. (C–F) Species-level PGLS associations of Tajima's D with $N_e$ (C) and $\theta$ (D), and of $F_{ROH}$ (E) and total GERP-based genetic load (F) with Tajima's D. Dashed lines would indicate associations with $q < 0.05$; none reached this threshold. Each panel reports $R^2$, the unadjusted P value, and the Benjamini–Hochberg-adjusted q value (four comparisons). Estimated Pagel's $\lambda$ and number of species per model: (C) $\lambda \approx 0$, $n = 20$; (D) $\lambda \approx 0$, $n = 20$; (E) $\lambda \approx 0$, $n = 20$; (F) $\lambda = 0.66$, $n = 19$. Colours indicate IUCN Red List categories as in Fig. 3. Abbreviations: EN, Endangered; VU, Vulnerable; NT, Near Threatened; LC, Least Concern; DD, Data Deficient; and NE, Not Evaluated.

Fig. S17. Heterozygosity-based inbreeding (F) and nucleotide diversity ($\pi$) across seahorse species and its associations with the main genetic indicators. (A) Species-level phylogeny from Li *et al.* (2021). (B) Inbreeding coefficient F for each individual; small translucent points represent individuals, large points species means, and horizontal bars ±1 standard deviation; the vertical line marks $F = 0$. (C) $\pi$, a single value per species averaged across 50-kb windows. (D, E) PGLS associations between species means: F with $F_{ROH}$ (D) and $\pi$ with $\theta$ (E). Dashed lines show fitted relationships where $q < 0.05$; each panel reports $R^2$, the unadjusted P value, and the Benjamini–Hochberg-adjusted q value (two comparisons). Estimated Pagel's $\lambda$ and number of species: (D) $\lambda = 0.72$, $n = 21$; (E) $\lambda \approx 0$, $n = 21$. (F) F against $F_{ROH}$ across individuals within species, both expressed as deviations from the species mean; $r_{within}$ is the pooled within-species correlation. Colours indicate IUCN Red List categories as in Fig. 3. Abbreviations: EN, Endangered; VU, Vulnerable; NT, Near Threatened; LC, Least Concern; DD, Data Deficient; and NE, Not Evaluated.

Fig. S18. Ongoing admixture between *H. casscsio* (Hcc) and *H. fuscus* (Hfc). a) Principal component analysis (PC1 vs PC2) of 85 individuals from the five species of phylogenetic group 4 (Hcc, Hfc, Hkg, Hku, Hsp); *H. casscsio* and *H. fuscus* are highlighted and the other species are shown faded. Axis labels give the percentage of variance explained. b) ADMIXTURE ancestry proportions for the same individuals at K = 1-5; each vertical bar is one individual and colours represent ancestry components, colours are arbitrary and not matched across K. Individuals are ordered by species and main ancestry component. c) Maximum-likelihood subtree containing all Hcc and Hfc haplotypes (two per individual, suffix_0/_1), extracted from the phylogeny in Fig. S20. Species colours and symbols are the same in all panels of this figure. Species abbreviations are reported in Appendix S2 - Table S4.

Fig. S19. Haplotype-level phylogeny. Neighbour-joining tree of all 716 haplotypes (358 individuals) computed from whole genomes. The tree was rooted on the outgroup *A. strigatus* and *S. typhle*, removed for display. Tip labels give the specimen identifier followed by the haplotype number (_0 or _1). Tip colour and shape indicate species. The scale bar shows branch length in genetic distances. No node support values are shown. Species abbreviations are reported in Appendix S2 - Table S4. The file is also provided as a long PDF format.

Fig. S20. Principal component analysis of the five phylogenetic groups. (a–e) PC1 vs PC2 for the species of phylogenetic groups 1–5, computed separately for each group. Each point is one individual, coloured by species (hue = group, shade/shape = species). Percentages give the variance explained by each axis. Species abbreviations are reported in Appendix S2 - Table S4.

Fig. S21. Within-species principal component analysis. PC1 vs PC2 computed separately for each species. Each point is one individual and each panel has its own axis scale. Percentages are the variance explained by PC1 and PC2. *H. camelopardalis* (Hcd) is not shown due to its limited sample size (n=2). Species abbreviations are reported in Appendix S2 - Table S4.

Fig. S22. ADMIXTURE cross-validation and ancestry proportions within each species. a) Cross-validation (CV) error as a function of the number of ancestral clusters (K = 1-5) for each of the 21 species, analysed separately. Orange points mark the K with the lowest CV error. b) Ancestry proportions for K = 1-5 in each species. Each vertical bar represents one individual, and colours show the proportion of ancestry assigned to each of the K clusters. Colours are arbitrary and are not matched between K values or between species. Within each species, individuals are ordered by their main ancestry component at K = 5. *H. camelopardalis* (Hcd) is shown for completeness but its sample size is limited (n = 2). Species abbreviations are reported in Appendix S2 - Table S4.

Fig. S23. ADMIXTURE analysis for each phylogenetic group. (a,c,e,g,i) Cross-validation error for K = 1-10 (orange dot: K with the lowest error). (b,d,f,h,j) Ancestry proportions for K = 2-10; each vertical bar is one individual, grouped by species (labels above), and colours are arbitrary and not matched between K values. Species abbreviations are reported in Appendix S2 - Table S4.

Fig. S24. Proportion of the genome (%) in runs of homozygosity (ROH) of each length class, shown for each individual. Individuals are ordered by the total ROH proportion.

Fig. S25. Masked (A) and realized (B) genetic load estimated using GERP-based scores corrected for callability (weighted values) and shown by effect category. Variants were categorized by GERP score into three impact classes: low (GERP $\leq$ 3), moderate (3 $<$ GERP $<$ 7) and high (GERP $\geq$ 7). Variant counts were tallied for each genotype class and impact category. Boxplots summarize the distribution per species, and each dot represents one individual, with horizontal jitter applied to reduce overlap. Colors indicate IUCN Red List categories. Note that y-axis scales differ among panels. Abbreviations: DD, Data Deficient; EN, Endangered; LC, Least Concern; NE, Not Evaluated; NT, Near Threatened; VU, Vulnerable.

Fig. S26. Masked (A) and realized (B) genetic load estimated with SnpEff (annotation-based) and corrected for callability (weighted counts). Boxplots summarize the distribution per species, and each dot represents one individual, with horizontal jitter applied to reduce overlap. Colors indicate IUCN Red List categories. Note that y-axis scales differ among panels. Abbreviations: DD, Data Deficient; EN, Endangered; LC, Least Concern; NE, Not Evaluated; NT, Near Threatened; VU, Vulnerable.

Fig. S27. Sensitivity of phylogenetic associations to within-species individual sampling. Blue points and horizontal bars show median standardized regression slopes and central 95% percentile ranges from within-species bootstrap resampling; black crosses indicate the original phylogenetic generalized least-squares (PGLS) estimates. Individuals were resampled with replacement within each species, retaining their paired genomic measurements, and species means were recalculated before refitting each model. The phylogeny, effective population size estimates and species subset for each comparison were held fixed, while Pagel’s $\lambda$ was re-estimated. Slopes were standardized using the original between-species standard deviations for each comparison. The dashed vertical line denotes zero slope; arrows identify predictor-to-response model orientation, not causation.

Fig. S28 Areas where the integrated index prediction, based on specific cut-off threshold, was derived from only one index (green), two indices (blue), or all three indices (red) considered in this study: Species Richness (SRI), Phylogenetic Diversity (PI), and Genetic Diversity (GI).

Fig. S29. Global spatial patterns of seahorse (Hippocampus spp.) biodiversity indices. a, Species Richness Index (SRI). b, Phylogenetic Index (PI). c, Genetic Index (GI). d, Integrated Index (INI), combining the three individual indices. All indices are scaled from 0 to 1. Red areas indicate values above the threshold shown in each legend (SRI = 0.41, PI = 0.42, GI = 0.53, INI = 0.32), and white areas indicate values below it.

Fig. S30. Integrated index obtained using only the 18 species for which ecological, phylogenetic and genetic data were available. The species list is present in Table S1**.**

Fig. S31. Percentage of protected areas covered the classes of the Integrated index. Total bar (red) provided a value considering all the seahorse species (see Table S1 – Species richness coloumn for details on the seahorse species analysed).

Fig. S32. Species-based integrated prioritization for the 18 species with all three facets measured. (A) Min-max normalised values of ecological vulnerability (ECO, inverted from protected-area coverage), genomic vulnerability (GI, inverted from GI), evolutionary distinctiveness (ED, min-maxed normalized only for plotting), and the integrated index AED (min-maxed normalized only for plotting). Species were ordered by AED with the highest value and thus priority at the top. (B) Rank of each species on each of the four criteria, encoded as cell fill: dark blue = rank 1 (highest conservation priority), light blue = rank 18 (lowest conservation priority).

Fig. S33. Number of polarized variants in each category and species. Boxplots summarize the distribution per species, and each dot represents one individual, with horizontal jitter applied to reduce overlap. Please note that y-axis scales differ among panels.

### Index Tables

Table S1. List of the *Hippocampus* and the two outgroup species included in this study, their IUCN conservation status, and data source the for the ecological, phylogenetic and genetic facet. Abbbreviations IUCN category: NA = Data Not Available; IUCN category: DD = Data Deficient; EN = Endangered; LC = Least Concern; NT = Near Threatened; VU = Vulnerable.

Table S2. Glossary of acronyms included in the main text and Appendix S1.

Table S3. Sister-species (sp) relationships identified from the ultra-conserved elements phylogeny (UCE) and the whole-genomes Beast tree (WGS) (Li et al., 2021).

Table S4. Number of individuals in each species contributing to each metric. All sequenced individuals contributed to genetic diversity metrics including nucleotide diversity ($\pi$), heterozygosity ($\theta$), inbreeding (coefficients based on heterozygosity F and runs of homozygosity $F_{ROH}$, $F_{ROH}$>1Mb), and Tajima’s D. All load estimates were available for all individuals except *H. abdominalis*, which served as outgroup for polarizing sites. $N_e$ is the species-level estimate of effective population size from G-PhoCS (Li *et al.* 2021, see Appendix S3 for details). Abbreviations: EN, Endangered; VU, Vulnerable; NT, Near Threatened; LC, Least Concern; DD, Data Deficient; and NE, Not Evaluated.

Table S5. Types of protected areas (source: World Database on Protected Areas, www.protectedplanet.net) and their percentage of overlap with the binary map of *H. abdominalis.*

Table S6. Types of protected areas (source: World Database on Protected Areas, www.protectedplanet.net) and their percentage of overlap with the binary map of *H. algiricus.*

Table S7. Types of protected areas (source: World Database on Protected Areas, www.protectedplanet.net) and their percentage of overlap with the binary map of *H. angustus.*

Table S8. Types of protected areas (source: World Database on Protected Areas, www.protectedplanet.net) and their percentage of overlap with the binary map of *H. barbouri.*

Table S9. Types of protected areas (source: World Database on Protected Areas, www.protectedplanet.net) and their percentage of overlap with the binary map of *H. bargibanti.*

Table S10. Types of protected areas (source: World Database on Protected Areas, www.protectedplanet.net) and their percentage of overlap with the binary map of *H. breviceps.*

Table S11. Types of protected areas (source: World Database on Protected Areas, www.protectedplanet.net) and their percentage of overlap with the binary map of *H. camelopardalis.*

Table S12. Types of protected areas (source: World Database on Protected Areas, www.protectedplanet.net) and their percentage of overlap with the binary map of *H. capensis.*

Table S13. Types of protected areas (source: World Database on Protected Areas, www.protectedplanet.net) and their percentage of overlap with the binary map of *H. comes.*

Table S14. Types of protected areas (source: World Database on Protected Areas, www.protectedplanet.net) and their percentage of overlap with the binary map of *H. coronatus.*

Table S15. Types of protected areas (source: World Database on Protected Areas, www.protectedplanet.net) and their percentage of overlap with the binary map of *H. dahli.*

Table S16. Types of protected areas (source: World Database on Protected Areas, www.protectedplanet.net) and their percentage of overlap with the binary map of *H. denise.*

Table S17. Types of protected areas (source: World Database on Protected Areas, www.protectedplanet.net) and their percentage of overlap with the binary map of *H. erectus.*

Table S18. Types of protected areas (source: World Database on Protected Areas, www.protectedplanet.net) and their percentage of overlap with the binary map of *H. fisheri.*

Table S19. Types of protected areas (source: World Database on Protected Areas, www.protectedplanet.net) and their percentage of overlap with the binary map of *H. guttalus.*

Table S20. Types of protected areas (source: World Database on Protected Areas, www.protectedplanet.net) and their percentage of overlap with the binary map of *H. hippocampus*.

Table S21. Types of protected areas (source: World Database on Protected Areas, www.protectedplanet.net) and their percentage of overlap with the binary map of *H. histrix.*

Table S22. Types of protected areas (source: World Database on Protected Areas, www.protectedplanet.net) and their percentage of overlap with the binary map of *H. ingens.*

Table S23. Types of protected areas (source: World Database on Protected Areas, www.protectedplanet.net) and their percentage of overlap with the binary map of *H. jayakari.*

Table S24. Types of protected areas (source: World Database on Protected Areas, www.protectedplanet.net) and their percentage of overlap with the binary map of *H. kelloggi.*

Table S25. Types of protected areas (source: World Database on Protected Areas, www.protectedplanet.net) and their percentage of overlap with the binary map of *H. kuda.*

Table S26. Types of protected areas (source: World Database on Protected Areas, www.protectedplanet.net) and their percentage of overlap with the binary map of *H. minotaur.*

Table S27. Types of protected areas (source: World Database on Protected Areas, www.protectedplanet.net) and their percentage of overlap with the binary map of *H. mohnikei.*

Table S28. Types of protected areas (source: World Database on Protected Areas, www.protectedplanet.net) and their percentage of overlap with the binary map of *H. patagonicus.*

Table S29. Types of protected areas (source: World Database on Protected Areas, www.protectedplanet.net) and their percentage of overlap with the binary map of *H. planifrons*.

Table S30. Types of protected areas (source: World Database on Protected Areas, www.protectedplanet.net) and their percentage of overlap with the binary map of *H. pontohi*.

Table S31. Types of protected areas (source: World Database on Protected Areas, www.protectedplanet.net) and their percentage of overlap with the binary map of *H. reidi*.

Table S32. Types of protected areas (source: World Database on Protected Areas, www.protectedplanet.net) and their percentage of overlap with the binary map of *H. sindonis.*

Table S33. Types of protected areas (source: World Database on Protected Areas, www.protectedplanet.net) and their percentage of overlap with the binary map of *H. spinosissimus*.

Table S34. Types of protected areas (source: World Database on Protected Areas, www.protectedplanet.net) and their percentage of overlap with the binary map of *H. subelongatus.*

Table S35. Types of protected areas (source: World Database on Protected Areas, www.protectedplanet.net) and their percentage of overlap with the binary map of *H. trimaculatus*.

Table S36. Types of protected areas (source: World Database on Protected Areas, www.protectedplanet.net) and their percentage of overlap with the binary map of *H. tristis*.

Table S37. Types of protected areas (source: World Database on Protected Areas, www.protectedplanet.net) and their percentage of overlap with the binary map of *H. whitei*.

Table S38. Types of protected areas (source: World Database on Protected Areas, www.protectedplanet.net) and their percentage of overlap with the binary map of *H. zebra.*

Table S39. Types of protected areas (source: World Database on Protected Areas, www.protectedplanet.net) and their percentage of overlap with the binary map of *H. zosterae.*

Table S40. Sensitivity of the six phylogenetic associations to model specification. Values are standardized slopes (standard-deviation units) with unadjusted P-values in parentheses. Primary: Pagel’s $\lambda$ estimated by maximum likelihood. $\lambda = 0$ and $\lambda = 1$: $\lambda$ fixed at that value; where the primary estimate of $\lambda$ lay on a bound, the corresponding fixed-$\lambda$ model is identical to the primary model. Rows marked log10 $N_e$ use log10-transformed $N_e$; the last row uses heterozygosity outside ROHan-detected ROH. pGLMM: Bayesian phylogenetic mixed model, posterior mean with 95% highest posterior density interval and pMCMC; $pMCMC < 0.001$ indicates that none of the 2,000 retained samples crossed zero. Leave-one-out: range of standardized slopes across refits omitting one species at a time, and the number of refits with $P < 0.05$. Abbreviations: $\theta$=theta; GERP load = total GERP-based genetic load.

Table S41. Sensitivity of the supplementary phylogenetic associations to model specification. Values and specifications as in Appendix S2 - Table S40; Benjamini-Hochberg adjustment of the primary models covers the eight supplementary comparisons.

Table S42. Correlations and IUCN associations of AED across the six dataset variants. rho and tau give Spearman $\rho$ and Kendall $\tau$-b between AED and ED, composite vulnerability (v), ecological vulnerability (ECO), or genetic vulnerability (GI); iucn_rho_AED, iucn_p_rho, iucn_tau_AED, and iucn_auc give the Spearman $\rho$, its P value, Kendall $\tau$, and area under the ROC curve for AED against ordinal IUCN status, with higher AED predicting threatened status ($AUC < 0.5$ means threatened species have lower AED). Complete = 18 species with all facets measured; Complete, sc = sister-collapsed (16 species); Min_facets 1 = 39 species with at least one measured facet; Min_facets 1, sc = 31 species after sister-collapse; Min_facets 2 = 31 species with at least two measured facets; Min_facets 2, sc = 24 species after sister-collapse. All variants scale PA over all species with a PA value (0.9–92.1%). Correlations use AED_norm for the complete set and AED_median for the extended sets.

Table S43. Per-species AED ranks across full and sister-collapsed datasets. Ranks in the complete set (18 species), the complete set after sister-collapse (16), the extended min_facets = 1 set (39) and its sister-collapsed version (31), and the extended min_facets = 2 set (31) and its sister-collapsed version (24). Higher ranking corresponds to higher conservation priority. NA= species not in that variant (absent in the facet minimum datasets, or was the lower-$v$ member of a sister pair collapsed out). Ranks are ordinal within each variant, so a species' numeric rank in one column is not directly comparable to its rank in another unless both columns have the same n. Cross-column comparisons of aggregate statistics are in Table S42.

Table S44. Overlap between the AED top-ten and the top-ten species of each single facet. For each dataset variant, cells give the number of species shared with the AED top-ten: ED, evolutionary distinctiveness; ECO, ecological vulnerability; GI, genetic vulnerability. Complete, 18 species with all three facets measured; Complete, sc, after sister-species collapse (16 species); min_facets = 1, 39 species with at least one measured facet; min_facets = 1, sc, 31 species after sister-collapse; min_facets = 2, 31 species with at least two measured facets; min_facets = 2, sc, 24 species after sister-collapse. Values near 10 indicate strong alignment with that facet's ranking; values near 0 indicate substantial reordering by integration.

Table S45. Species most re-prioritised by integration of composite vulnerability and ED. For each AED dataset, the five species whose AED rank differs most from their ED rank. ECO_rho and GI_rho give each species' percentile rank for ecological and genetic vulnerability within its variant; NA indicate the facet was not available. Shift = ED rank − AED rank: positive = promoted by integration; negative = demoted. Abbreviations: ED, raw evolutionary distinctiveness; AED_median, median AED over 1,000 draws (AED_norm for complete set); ED_rank, rank by raw ED; AED_rank, rank by AED; shift; sc, after sister-species collapse.

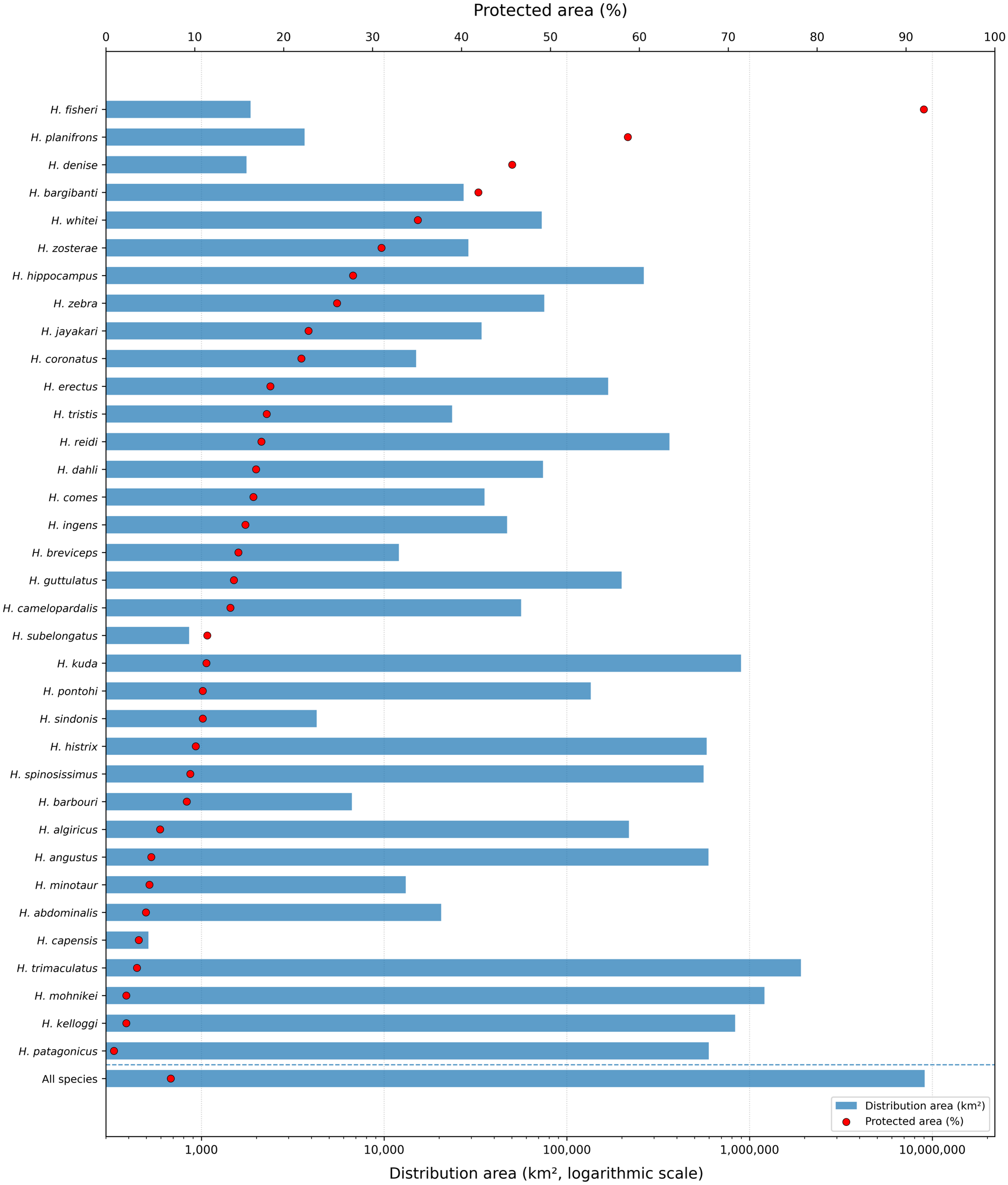


Fig. S1. Protective coverage (%) and total surface ($Km^2$) across the different *Hippocampus* species considered in the study. Species are presented in descending order of protective coverage, while “All species” represents the overall value across all species analyzed.

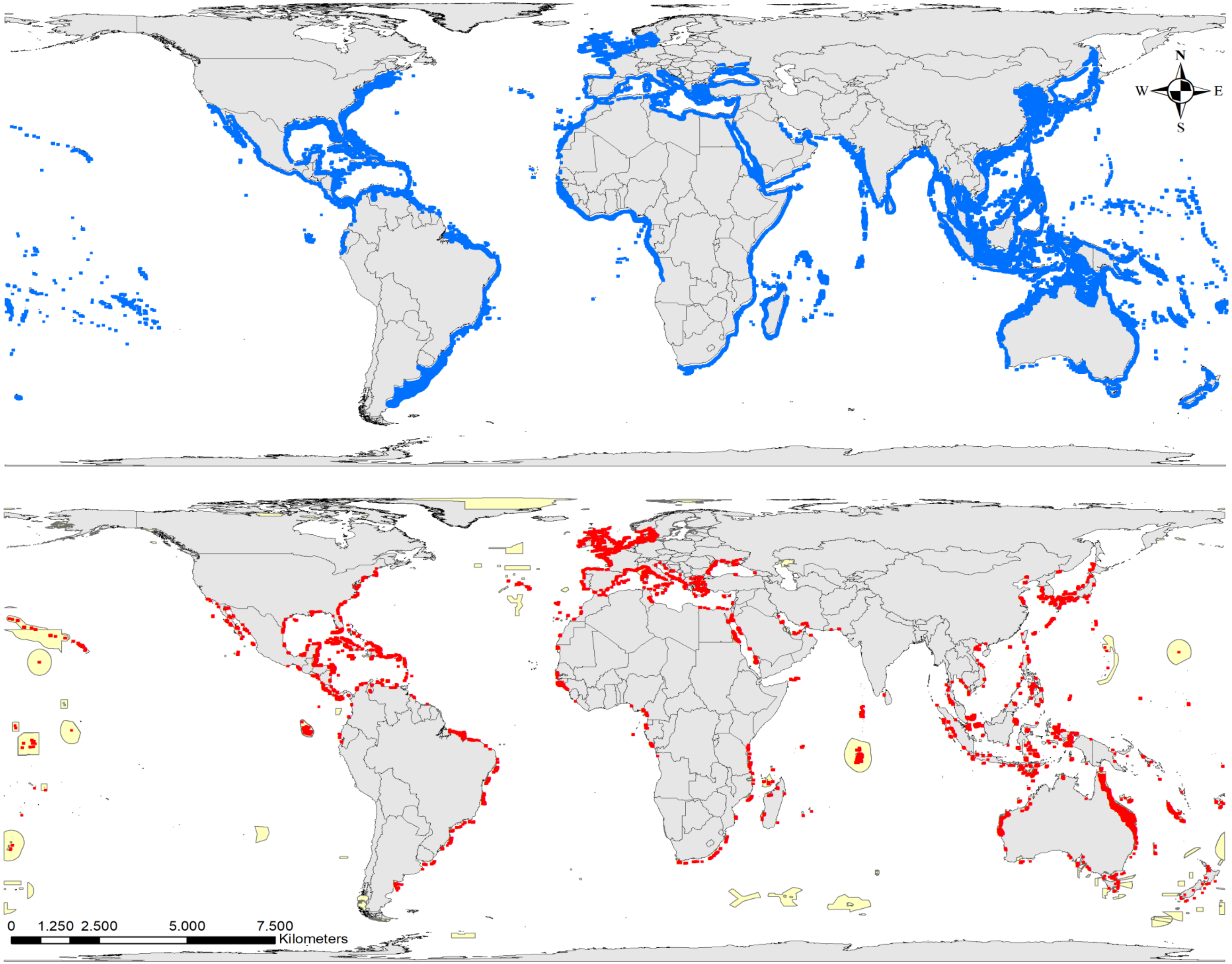


Fig. S2. Global map of seahorse species richness considering one species. Total distribution = blue; Part of the total distribution that is included in protected areas = red; Protected areas (not all of them are visible due to their reduced size) = yellow; Countries = grey.

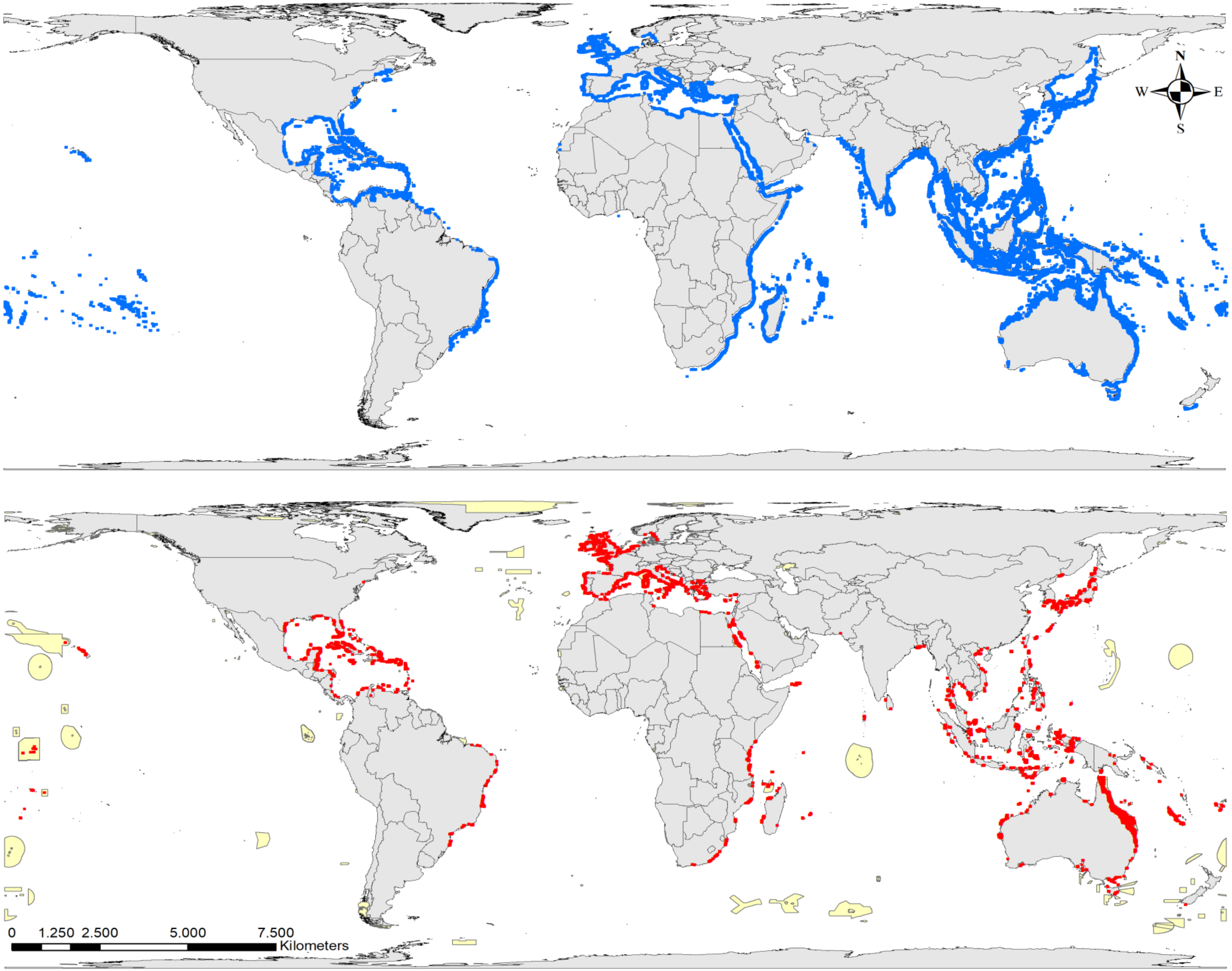


Fig. S3. Global map of seahorse species richness considering two species. Total distribution = blue; Part of the total distribution that is included in protected areas = red; Protected areas (not all of them are visible due to their reduced size) = yellow; Countries = grey.

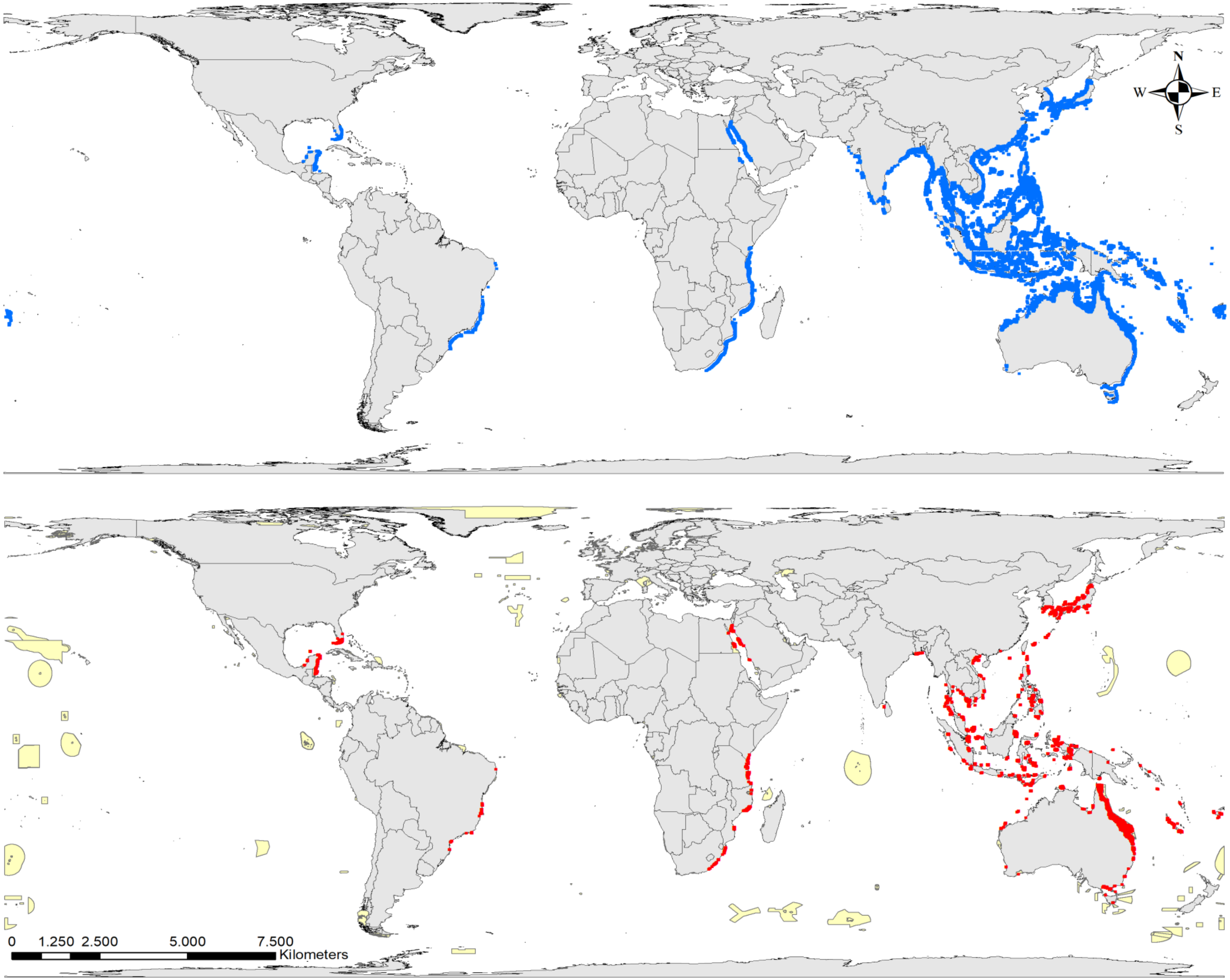


Fig. S4. Global map of seahorse species richness considering three species. Total distribution = blue; Part of the total distribution that is included in protected areas = red; Protected areas (not all of them are visible due to their reduced size) = yellow; Countries = grey.

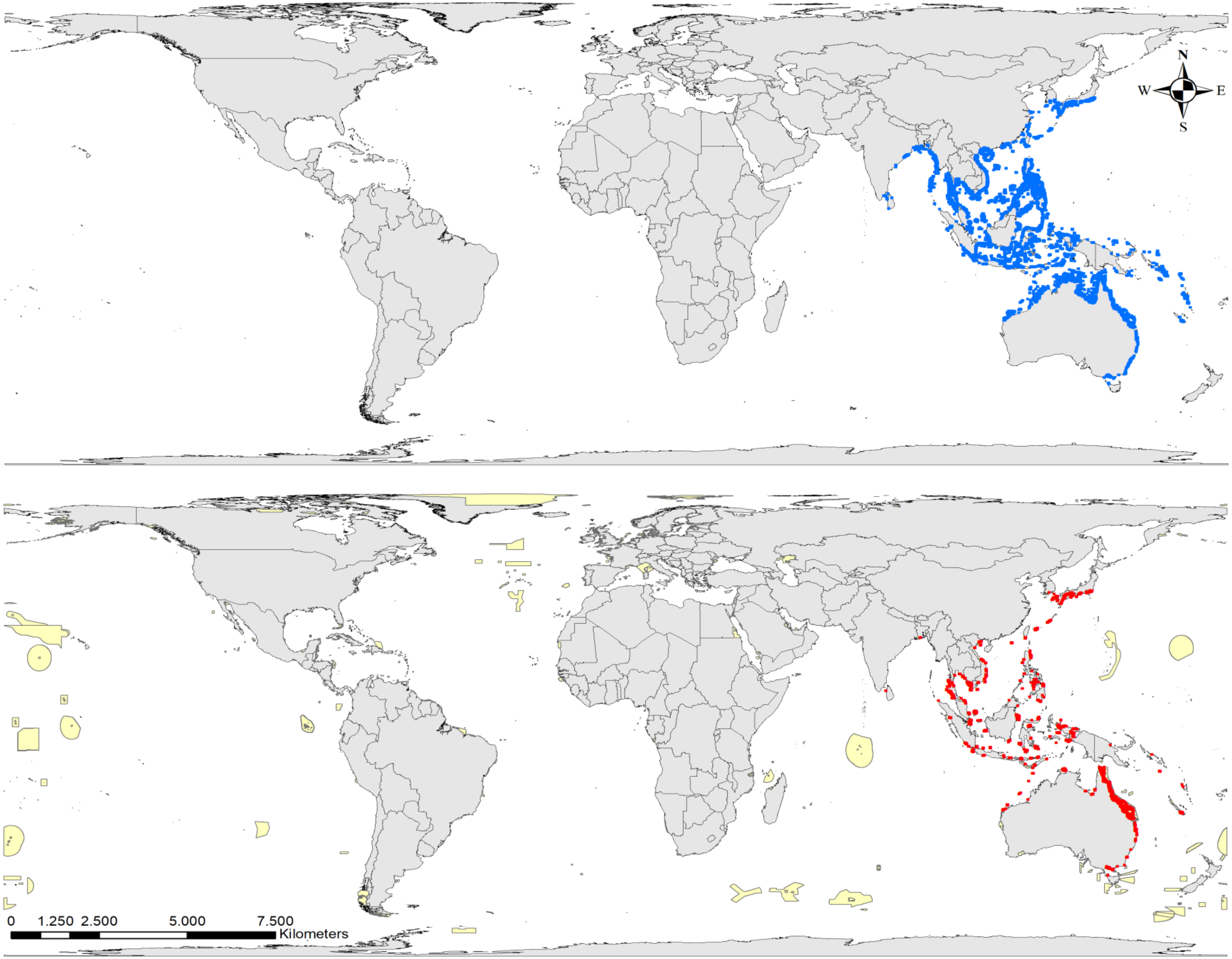


Fig. S5. Global map of seahorse species richness considering four species. Total distribution = blue; Part of the total distribution that is included in protected areas = red; Protected areas (not all of them are visible due to their reduced size) = yellow; Countries = grey.

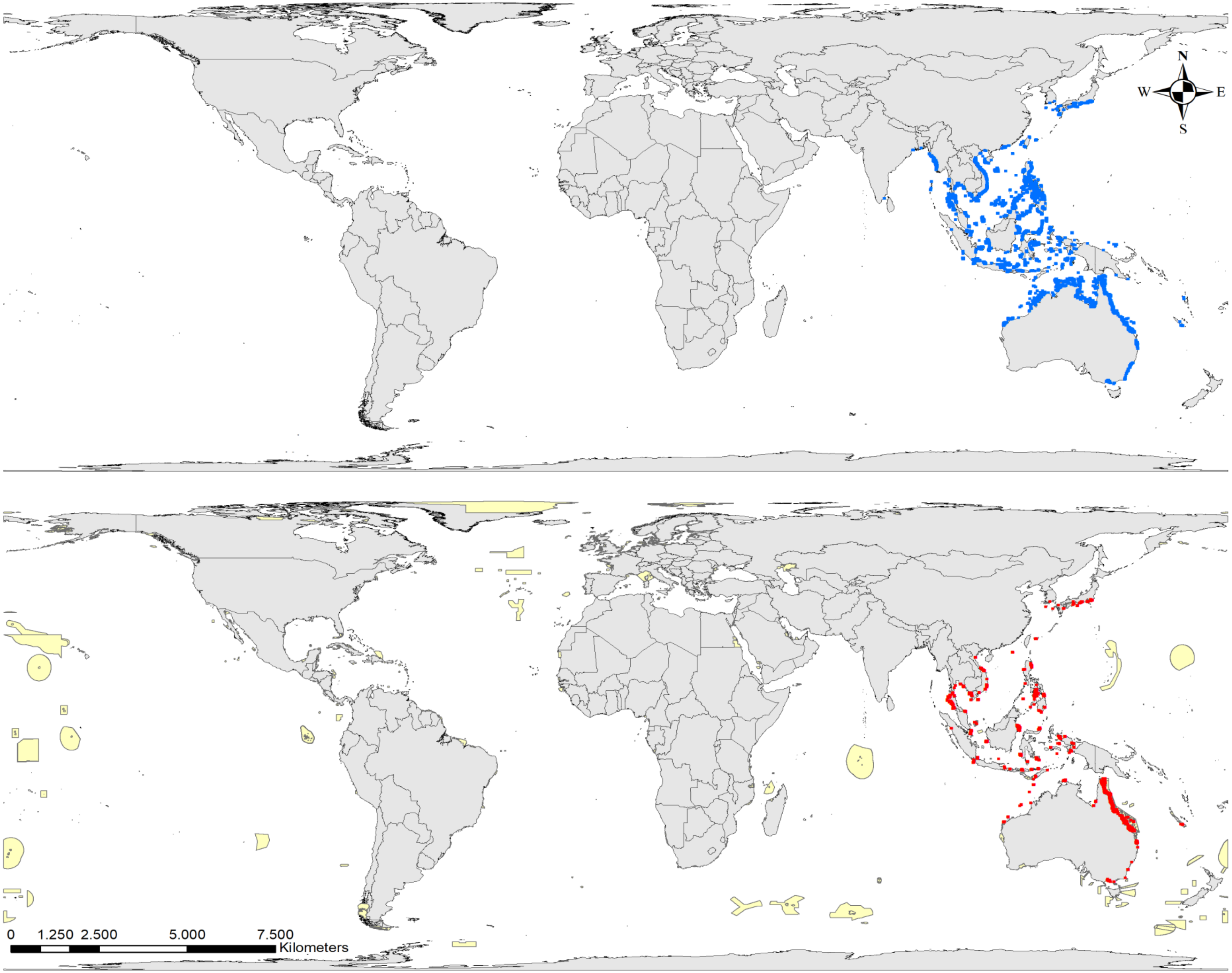


Fig. S6. Global map of seahorse species richness considering five species. Total distribution = blue; Part of the total distribution that is included in protected areas = red; Protected areas (not all of them are visible due to their reduced size) = yellow; Countries = grey.

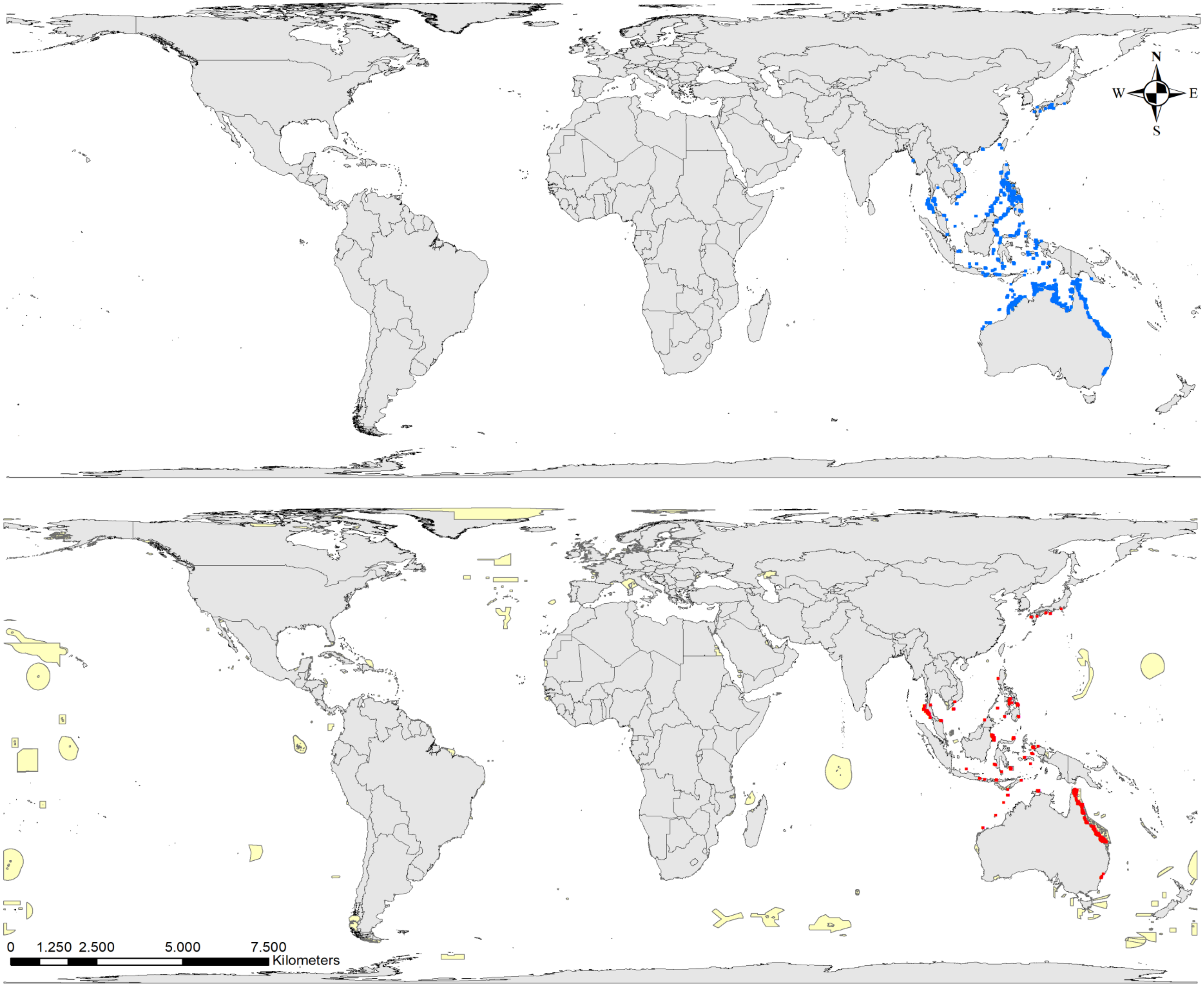


Fig. S7. Global map of seahorse species richness considering six species. Total distribution = blue; Part of the total distribution that is included in protected areas = red; Protected areas (not all of them are visible due to their reduced size) = yellow; Countries = grey.

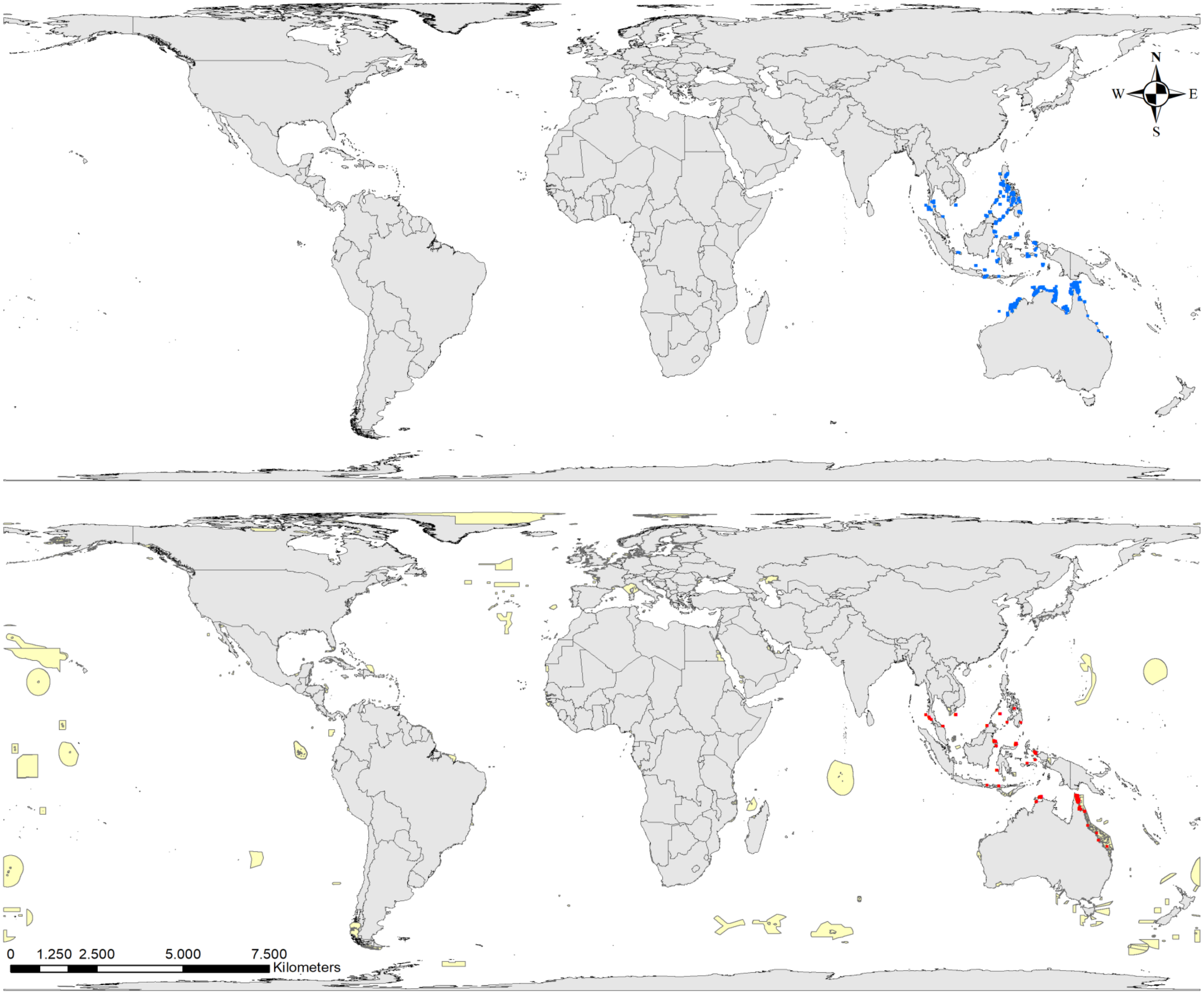


Fig. S8. Global map of seahorse species richness considering seven species. Total distribution = blue; Part of the total distribution that is included in protected areas = red; Protected areas (not all of them are visible due to their reduced size) = yellow; Countries = grey.

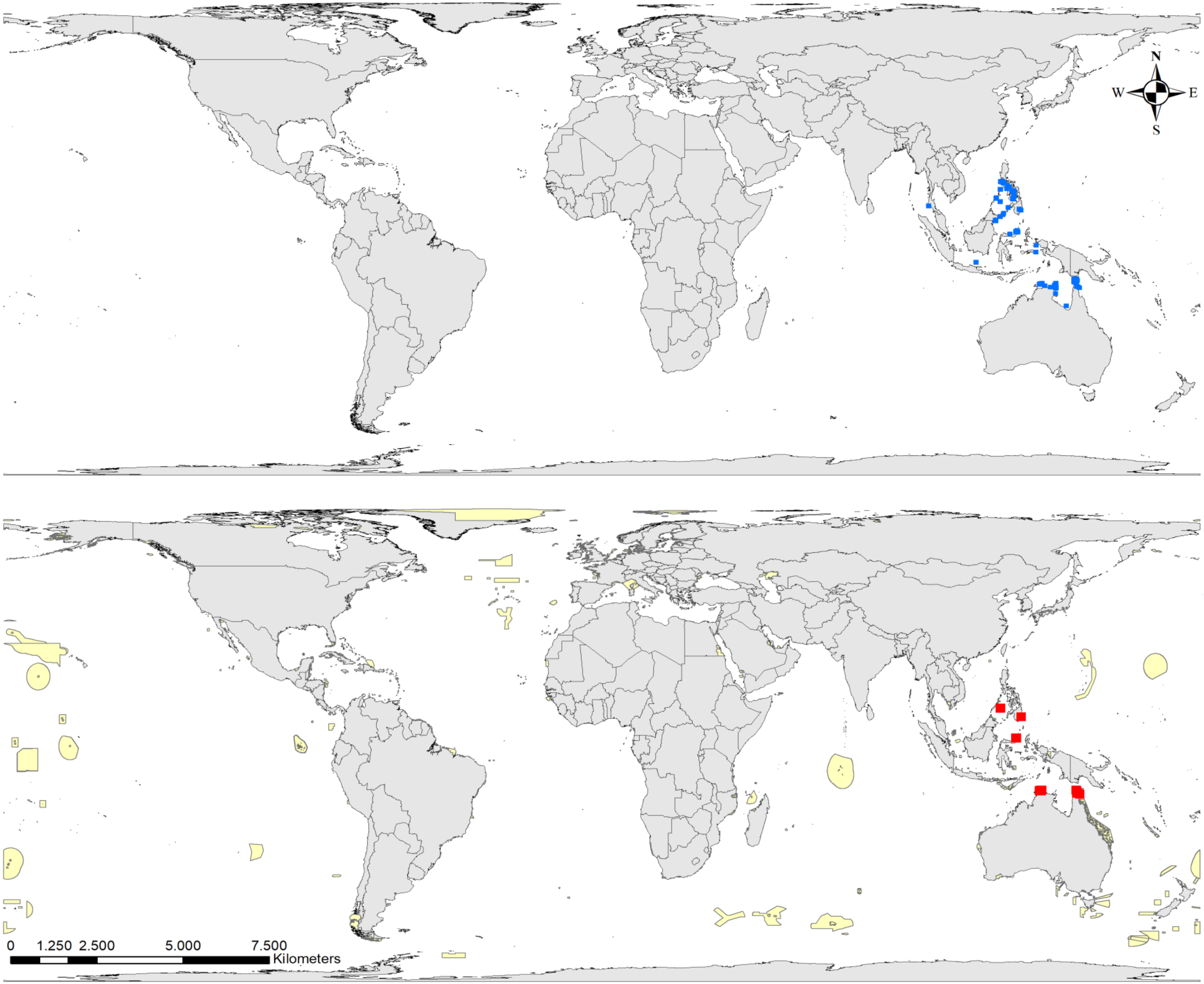


Fig. S9. Global map of seahorse species richness considering eight species. Total distribution = blue; Part of the total distribution that is included in protected areas = red; Protected areas (not all of them are visible due to their reduced size) = yellow; Countries = grey.

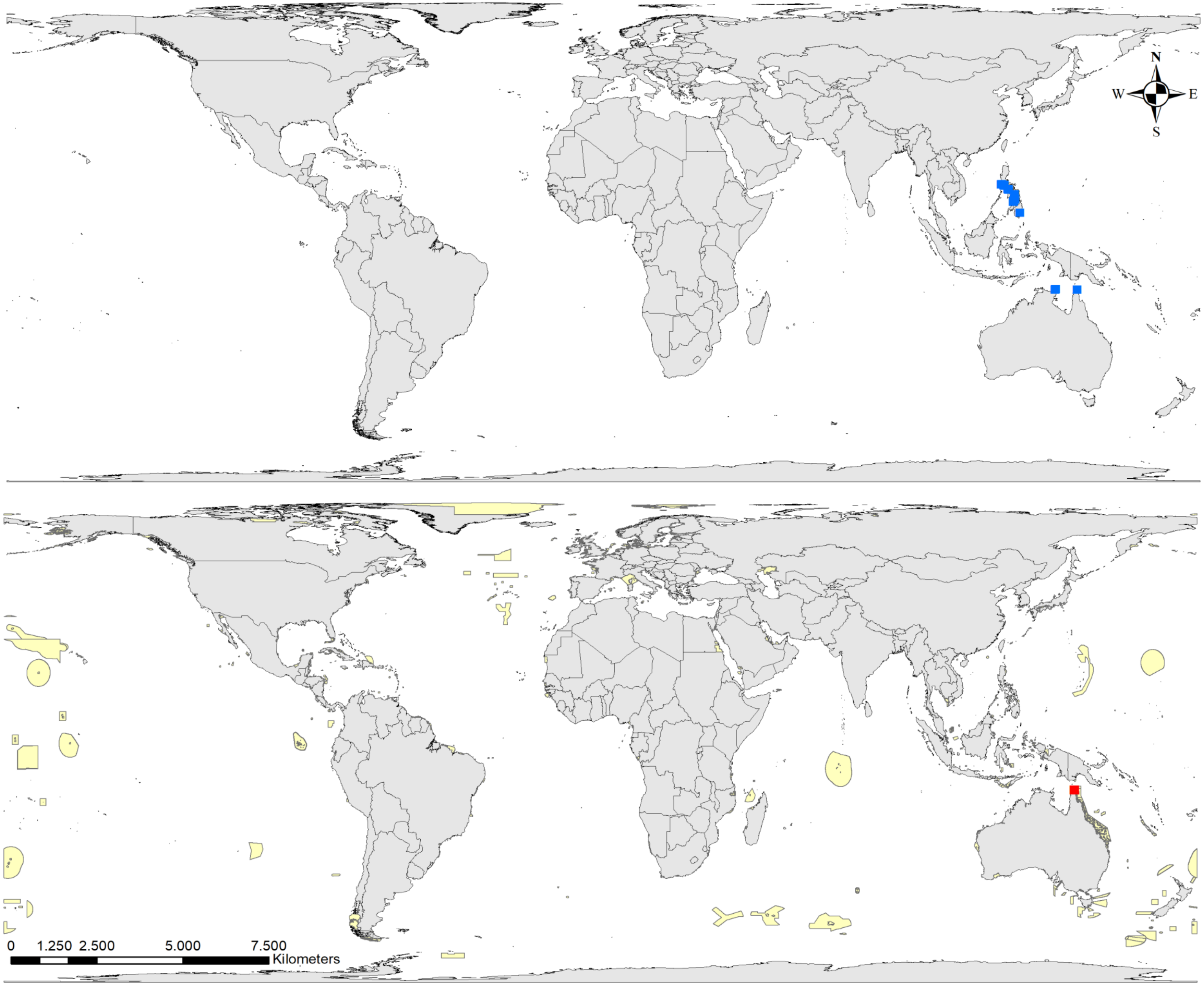


Fig. S10. Global map of seahorse species richness considering nine species. Total distribution = blue; Part of the total distribution that is included in protected areas = red; Protected areas (not all of them are visible due to their reduced size) = yellow; Countries = grey.

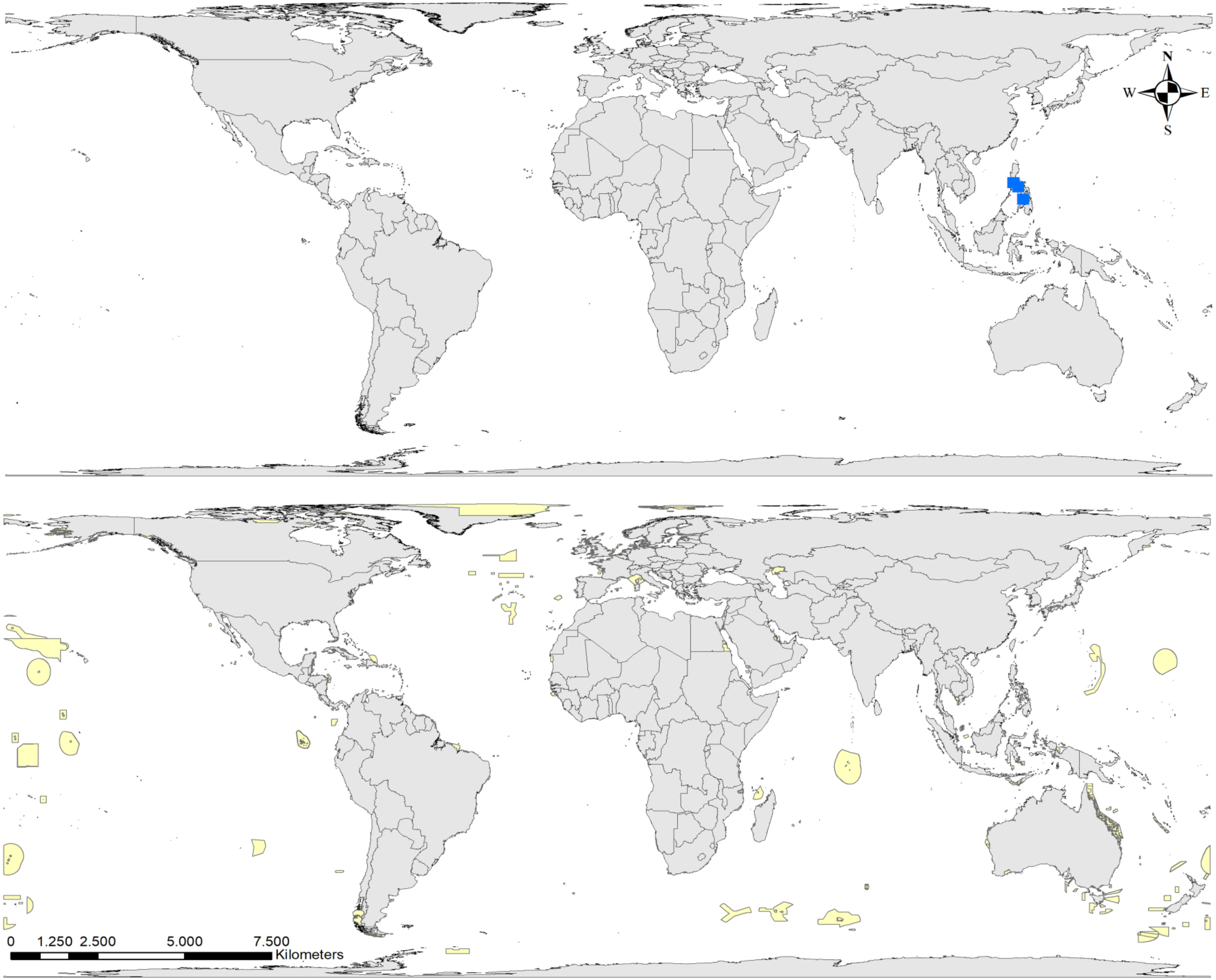


Fig. S11. Global map of seahorse species richness considering ten species. Total distribution = blue; Part of the total distribution that is included in protected areas = red; Protected areas (not all of them are visible due to their reduced size) = yellow; Countries = grey.

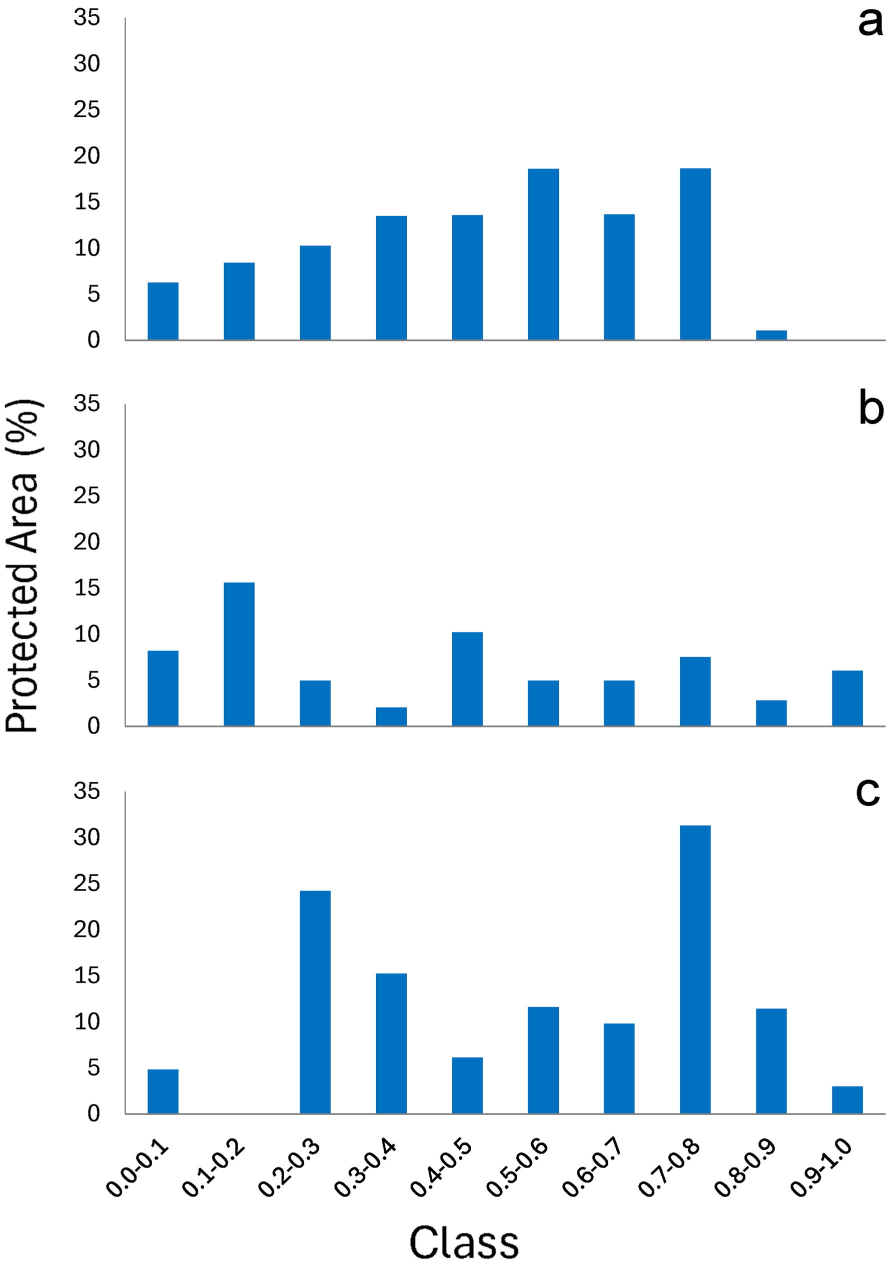


Fig. S12. Percentage of protected areas covered the classes of the indexes Species Richness (SRI, a), Phylogenetic (PI, b), and Genetic indices (GI, c, see Table S1 – Species richness (a), Phylogenetic and endmism (b), and Genetic (c) coloumns for details on the seahorse species analysed).

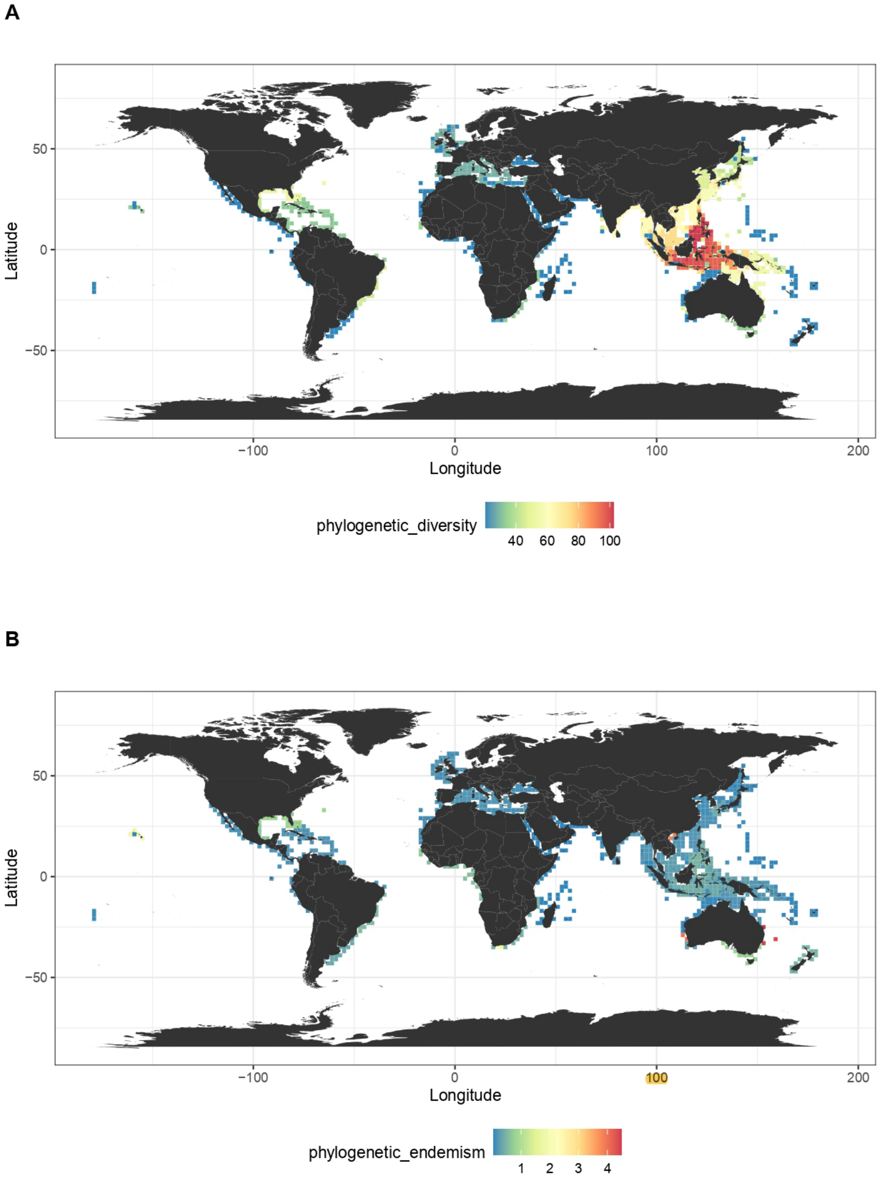


Fig. S13. Global spatial patterns of phylogenetic diversity (A) and phylogenetic endemism (B) for seahorses (see Table S1 - Phylogenetic and endemism coloumn for details on the seahorse species analysed), calculated across a global grid of coastal/marine cells. Phylogenetic diversity reflects the cumulative evolutionary richness of species present in each cell. Phylogenetic endemism highlights areas where evolutionarily distinct lineages have restricted ranges.

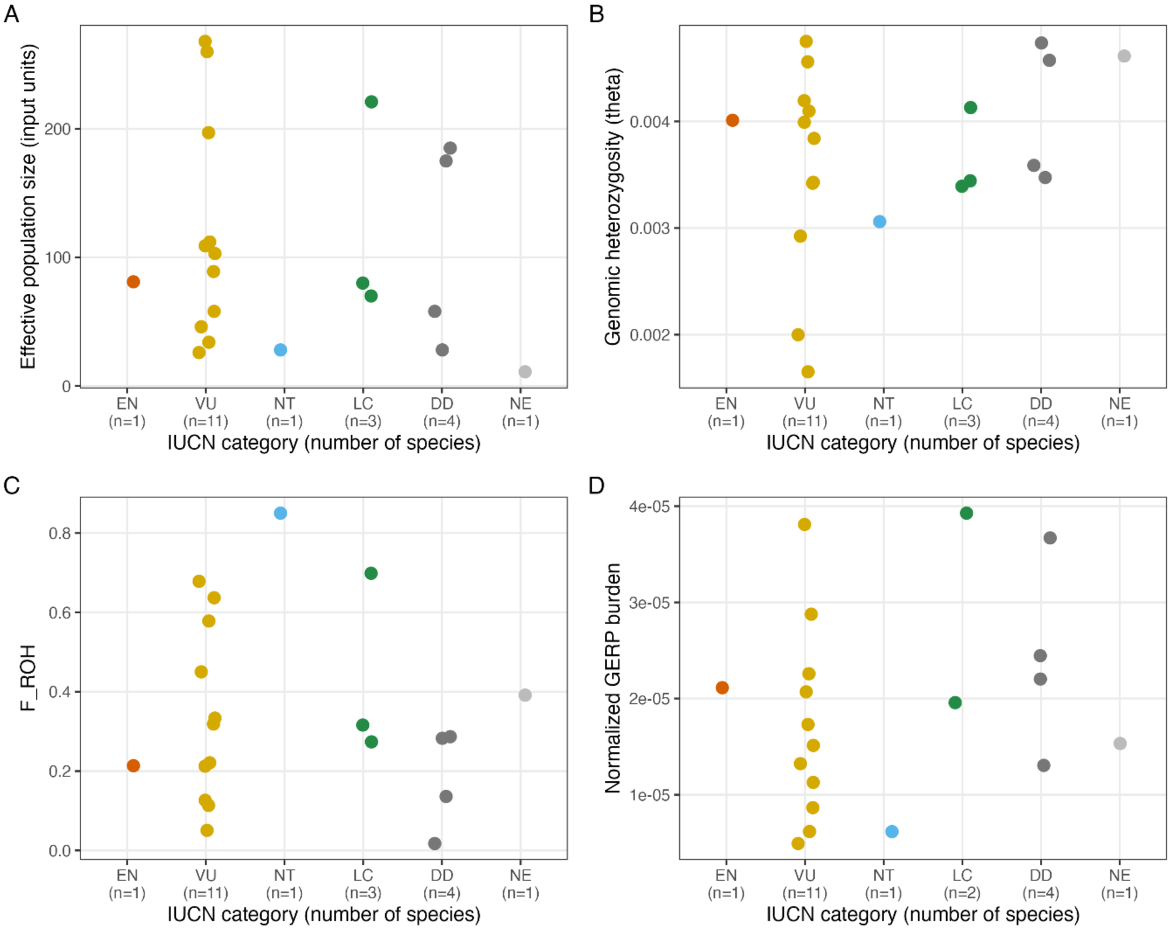


Fig. S14. Variation in genetic indicators across IUCN Red List categories. Species-level estimates of (A) effective population size ($N_e$), (B) genome-wide heterozygosity ($\theta$), (C) inbreeding $F_{ROH}$, and (D) weighted (corrected by callability) total GERP-based genetic load. Each point represents one species, with horizontal jitter to reduce overlap. These genetic metrics are individual-based species means. Labels indicate the number of species with available estimates in each category and panel. Please note that y-axis scales differ among panels. Colours indicate IUCN Red List categories as in Fig. 3. Abbreviations: EN, Endangered; VU, Vulnerable; NT, Near Threatened; LC, Least Concern; DD, Data Deficient; and NE, Not Evaluated.

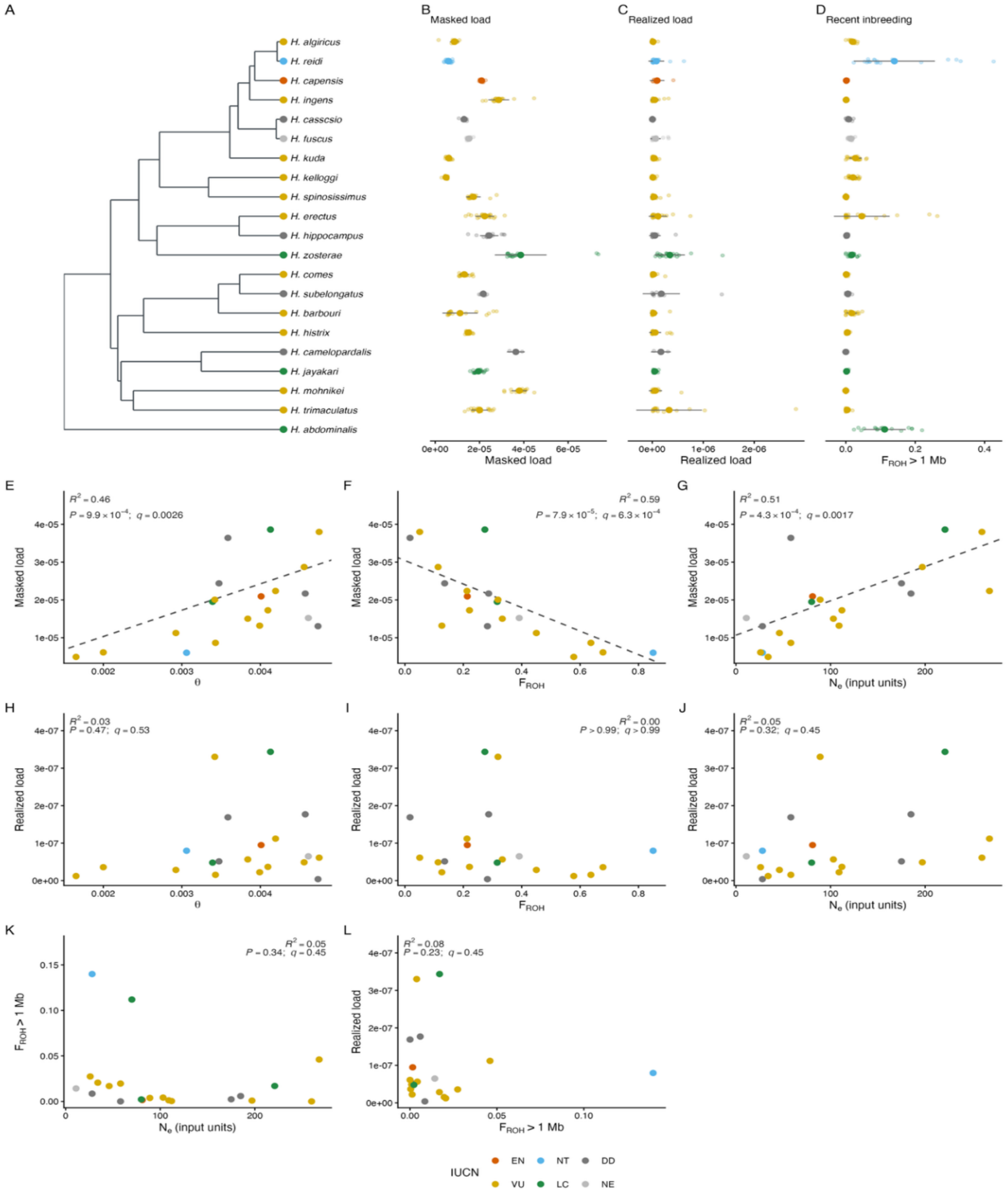


Fig. S15. Components of genetic load and recent inbreeding across seahorse species. (A) Species-level phylogeny from Li et al., (2021). (B–D) Weighted masked GERP-based genetic load (B), realized GERP-based genetic load (C) and inbreeding from ROH longer than 1 Mb ($F_{ROH}$>1Mb; D). Small translucent points represent individuals, large points species means, and horizontal bars ±1 standard deviation; species follow the phylogenetic order in A. The missing entry for *H. abdominalis* in panel A and B indicates unavailable data, as this species served as the outgroup, rather than representing a zero total genetic load. (E–L) Species-level PGLS associations: masked load with $\theta$ (E), $F_{ROH}$ (F) and $N_e$ (G); realized load with $\theta$ (H), $F_{ROH}$ (I) and $N_e$ (J); $F_{ROH}$ >1Mb with $N_e$ (K); and realized load with $F_{ROH}$ >1Mb (L). Dashed lines show fitted PGLS relationships and are drawn only for associations with $q < 0.05$. Each panel reports $R^2$, the unadjusted P value and the Benjamini–Hochberg-adjusted q value (eight comparisons). Estimated Pagel’s $\lambda$ and number of species per model: (E) $\lambda = 0.97$, $n = 20$; (F) $\lambda = 0.87$, $n = 20$; (G) $\lambda = 0.73$, $n = 20$; (H) $\lambda = 0.86$, $n = 20$; (I) $\lambda = 0.87$, $n = 20$; (J) $\lambda = 0.84$, $n = 20$; (K) $\lambda \approx 0$, $n = 21$; (L) $\lambda = 0.97$, $n = 20$. Standardized slopes are given in Appendix S2 - Table S1. Abbreviations: EN, Endangered; VU, Vulnerable; NT, Near Threatened; LC, Least Concern; DD, Data Deficient; and NE, Not Evaluated.

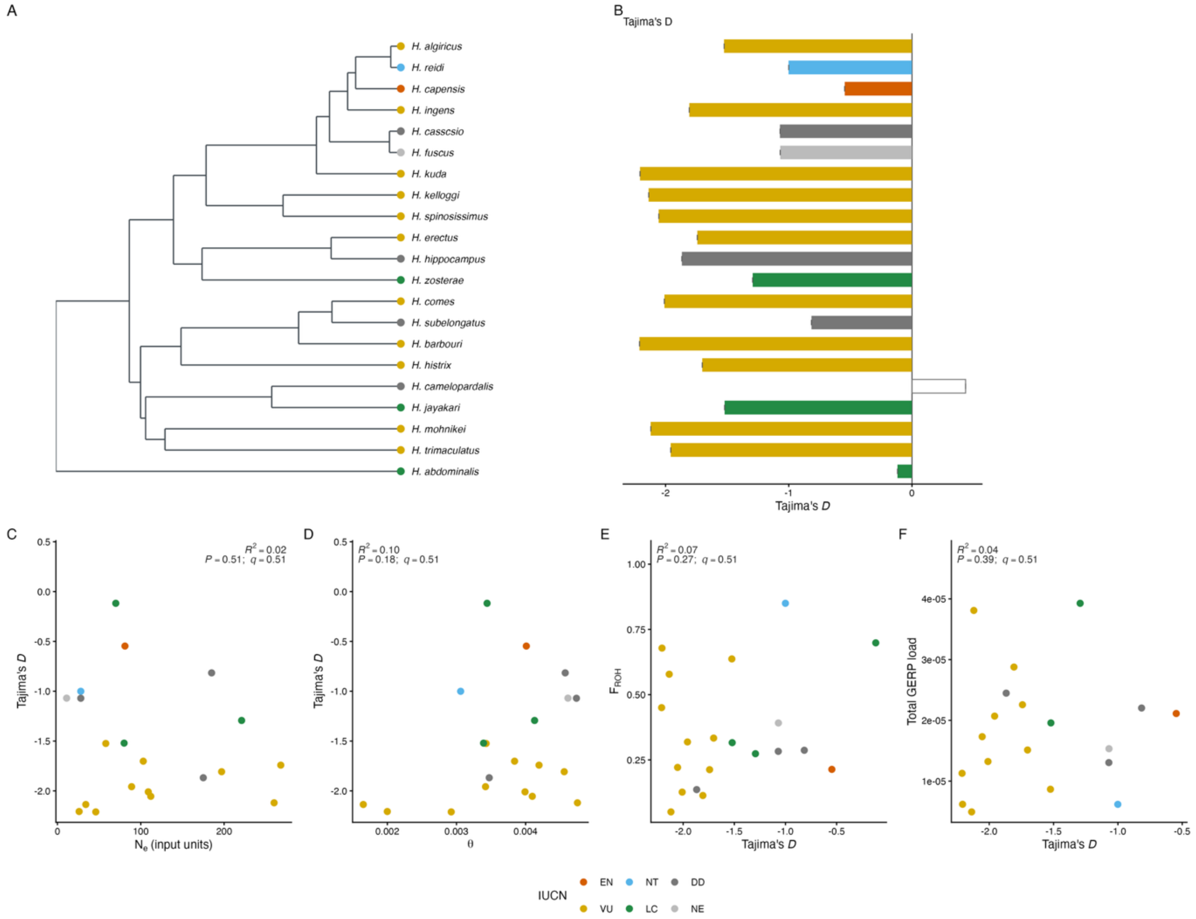


Fig. S16. Tajima’s D across seahorse species and its associations with the main genetic indicators. (A) Species-level phylogeny from Li et al., (2021). (B) Tajima’s D for each species, calculated in 50-kb windows and averaged across windows; bars extend from zero, so negative values, reflecting an excess of rare variants, point left. Open bar: *H. camelopardalis*, represented by two individuals; its value is shown but was excluded from the models. (C–F) Species-level PGLS associations of Tajima's D with $N_e$ (C) and $\theta$ (D), and of $F_{ROH}$ (E) and total GERP-based genetic load (F) with Tajima's D. Dashed lines would indicate associations with $q < 0.05$; none reached this threshold. Each panel reports $R^2$, the unadjusted P value, and the Benjamini–Hochberg-adjusted q value (four comparisons). Estimated Pagel's $\lambda$ and number of species per model: (C) $\lambda \approx 0$, $n = 20$; (D) $\lambda \approx 0$, $n = 20$; (E) $\lambda \approx 0$, $n = 20$; (F) $\lambda = 0.66$, $n = 19$. Colours indicate IUCN Red List categories as in Fig. 3. Abbreviations: EN, Endangered; VU, Vulnerable; NT, Near Threatened; LC, Least Concern; DD, Data Deficient; and NE, Not Evaluated.

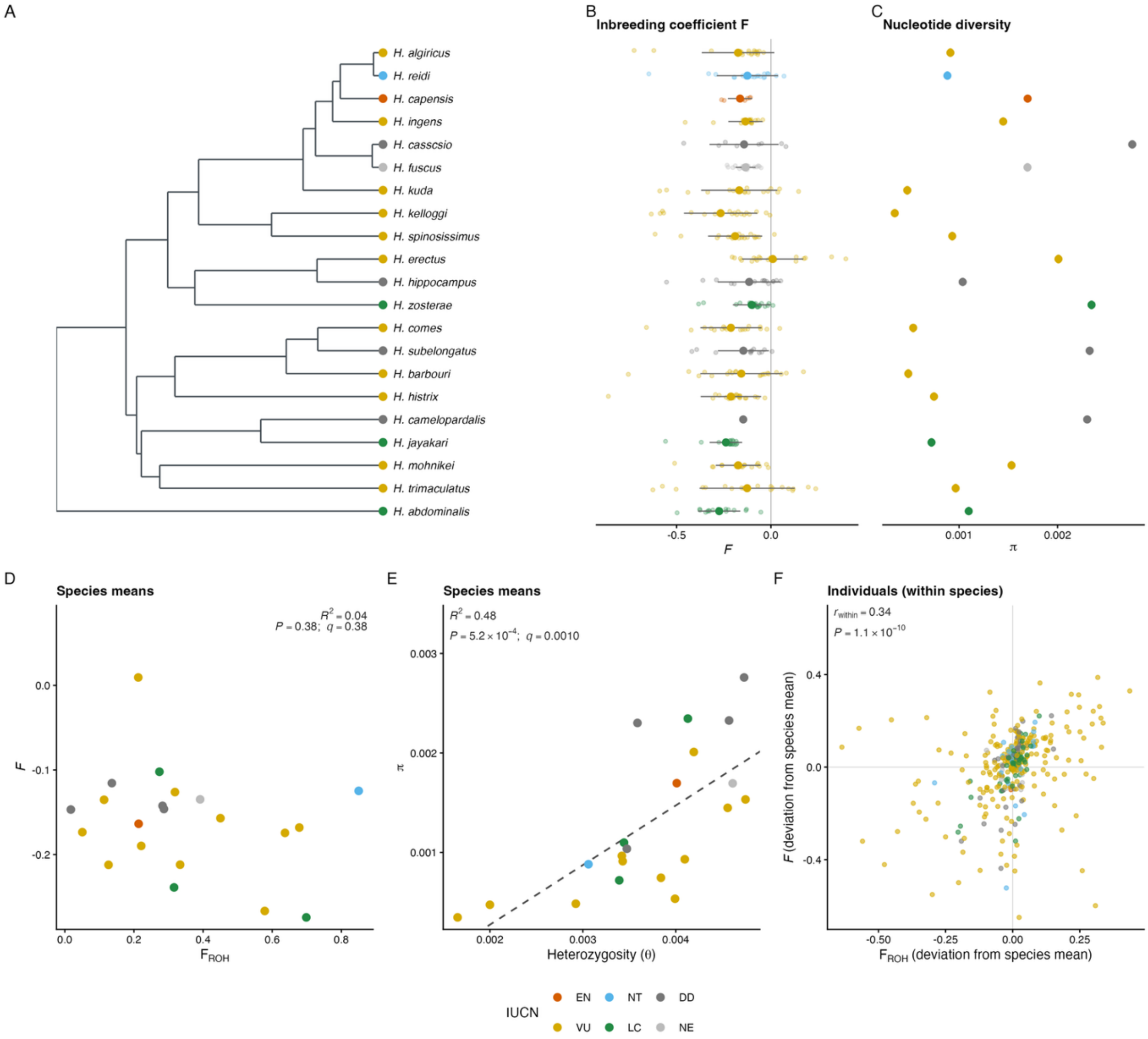



Fig. S17. Heterozygosity-based inbreeding (F) and nucleotide diversity ($\pi$) across seahorse species and its associations with the main genetic indicators. (A) Species-level phylogeny from Li et al., (2021). (B) Inbreeding coefficient F for each individual; small translucent points represent individuals, large points species means, and horizontal bars ±1 standard deviation; the vertical line marks $F = 0$. (C) $\pi$, a single value per species averaged across 50-kb windows. (D, E) PGLS associations between species means: F with $F_{ROH}$ (D) and $\pi$ with $\theta$ (E). Dashed lines show fitted relationships where $q < 0.05$; each panel reports $R^2$, the unadjusted P value, and the Benjamini–Hochberg-adjusted q value (two comparisons). Estimated Pagel's $\lambda$ and number of species: (D) $\lambda = 0.72$, $n = 21$; (E) $\lambda \approx 0$, $n = 21$. (F) F against $F_{ROH}$ across individuals within species, both expressed as deviations from the species mean; $r_{within}$ is the pooled within-species correlation. Colours indicate IUCN Red List categories as in Fig. 3. Abbreviations: EN, Endangered; VU, Vulnerable; NT, Near Threatened; LC, Least Concern; DD, Data Deficient; and NE, Not Evaluated.

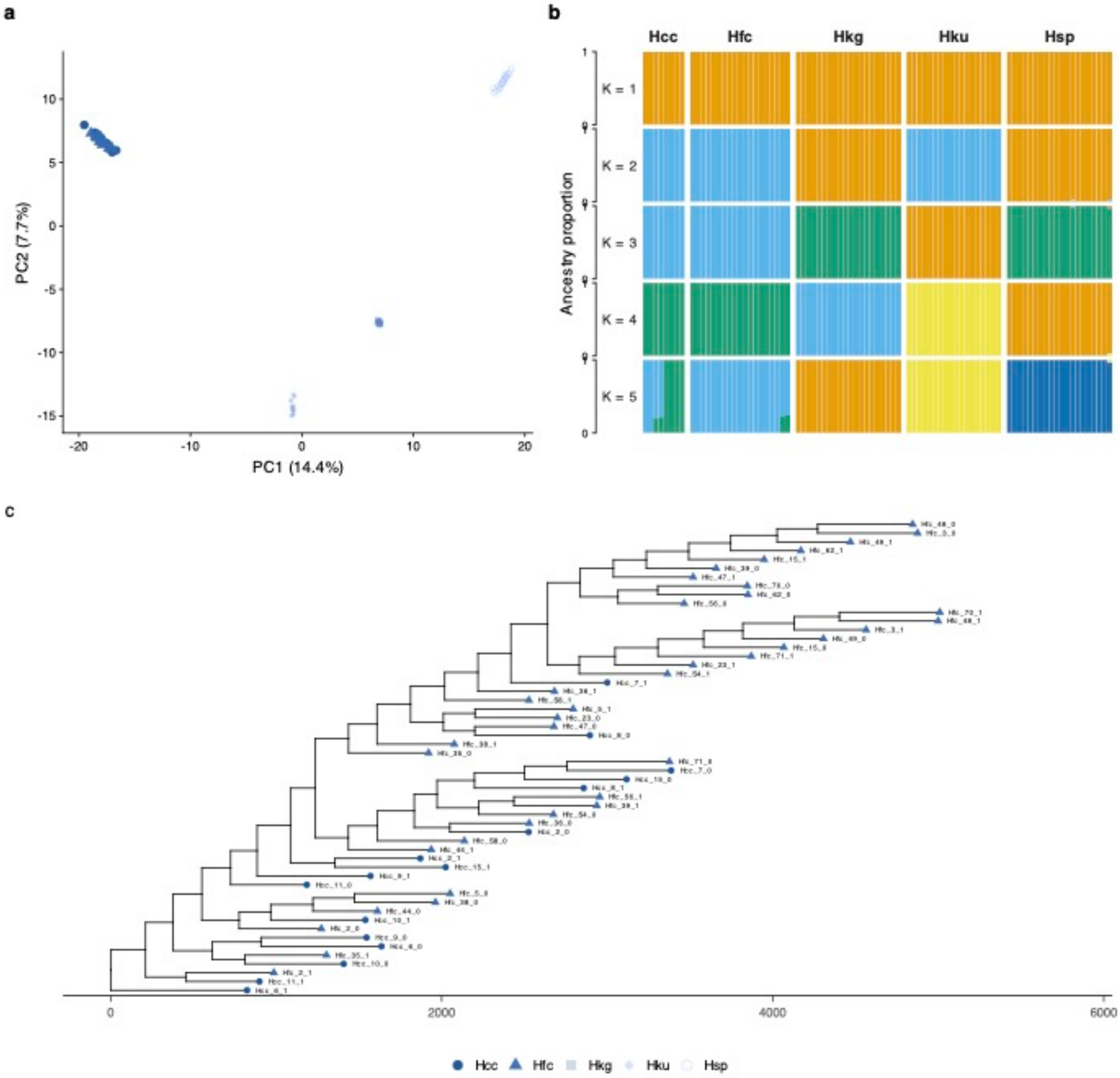


Fig. S18. Ongoing admixture between *H. casscsio* (Hcc) and *H. fuscus* (Hfc). a) Principal component analysis (PC1 vs PC2) of 85 individuals from the five species of phylogenetic group 4 (Hcc, Hfc, Hkg, Hku, Hsp); *H. casscsio* and *H. fuscus* are highlighted and the other species are shown faded. Axis labels give the percentage of variance explained. b) ADMIXTURE ancestry proportions for the same individuals at K = 1-5; each vertical bar is one individual and colours represent ancestry components, colours are arbitrary and not matched across K. Individuals are ordered by species and main ancestry component. c) Maximum-likelihood subtree containing all Hcc and Hfc haplotypes (two per individual, suffix_0/_1), extracted from the phylogeny in Fig. S20. Species colours and symbols are the same in all panels of this figure. Species abbreviations are reported in Appendix S2 - Table S4.

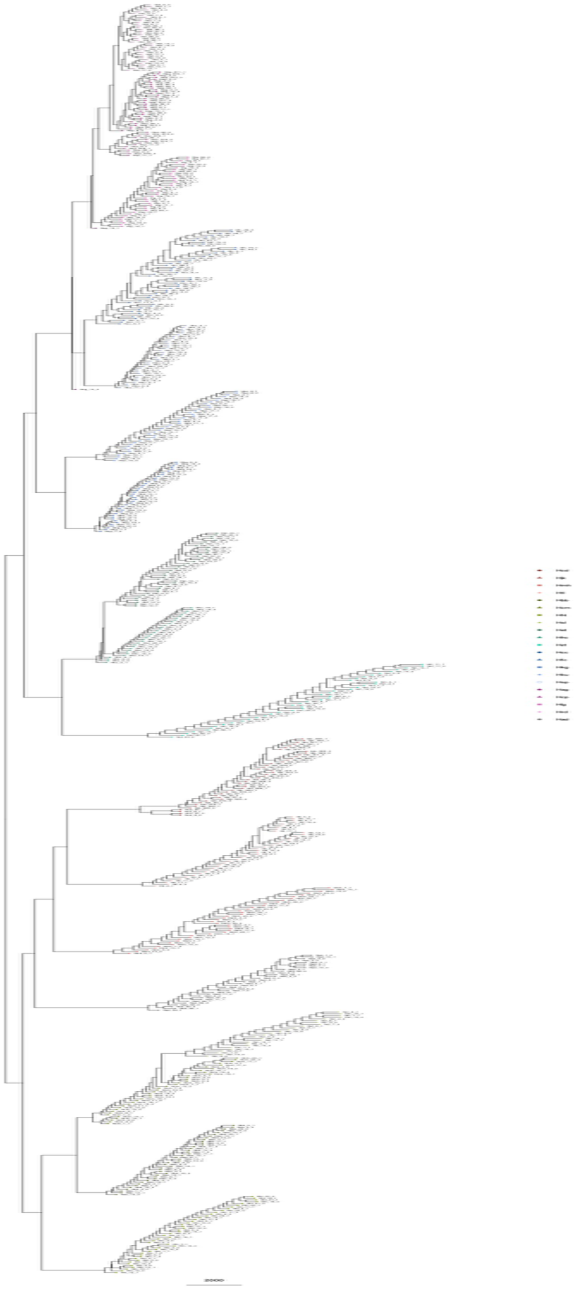


Fig. S19. Haplotype-level phylogeny. Neighbour-joining tree of all 716 haplotypes (358 individuals) computed from whole genomes. The tree was rooted on the outgroup *A. strigatus* and *S. typhle*, removed for display. Tip labels give the specimen identifier followed by the haplotype number (_0 or _1). Tip colour and shape indicate species. The scale bar shows branch length in genetic distances. No node support values are shown. Species abbreviations are reported in Appendix S2 - Table S4. The file is also provided as a long PDF format.

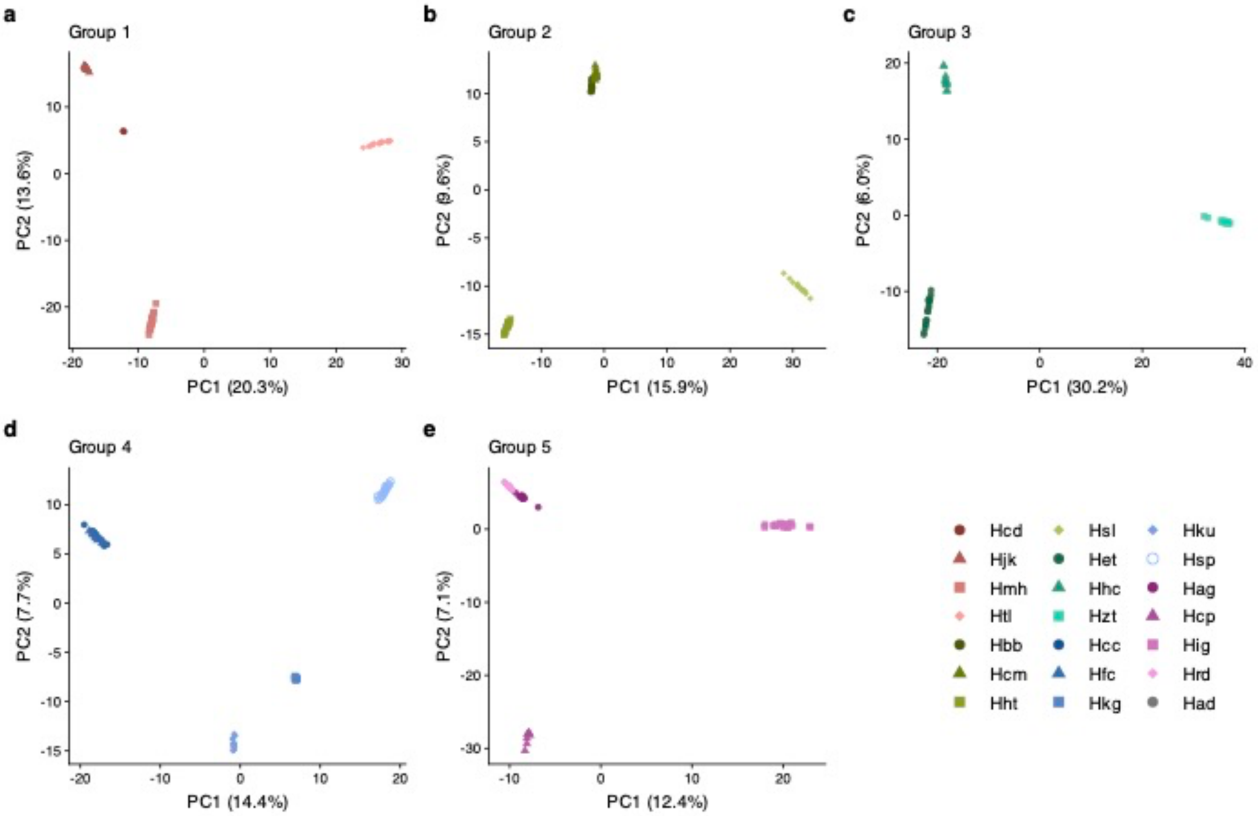


Fig. S20. Principal component analysis of the five phylogenetic groups. (a–e) PC1 vs PC2 for the species of phylogenetic groups 1–5, computed separately for each group. Each point is one individual, coloured by species (hue = group, shade/shape = species). Percentages give the variance explained by each axis. Species abbreviations are reported in Appendix S2 - Table S4.

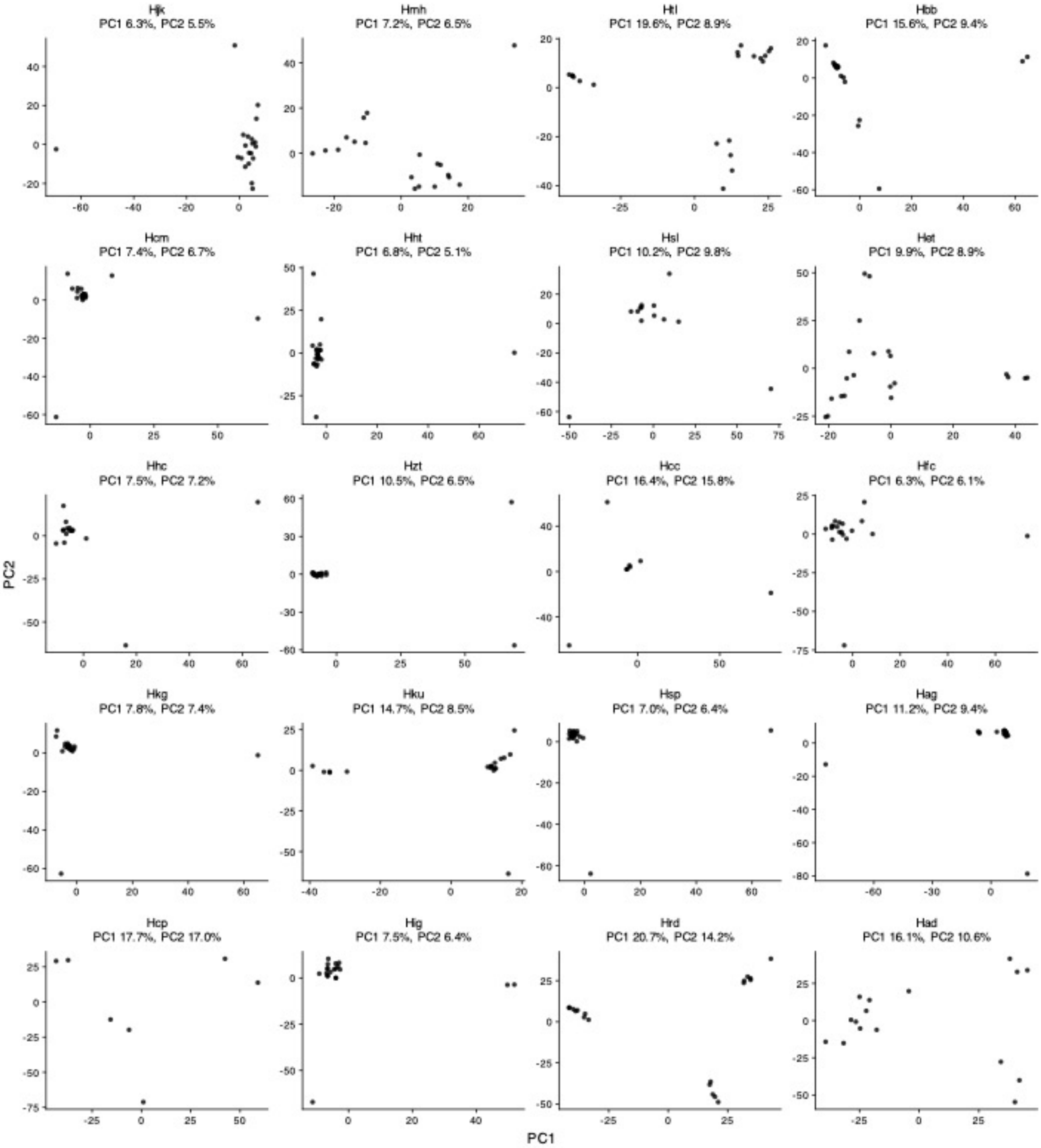


Fig. S21. Within-species principal component analysis. PC1 vs PC2 computed separately for each species. Each point is one individual and each panel has its own axis scale. Percentages are the variance explained by PC1 and PC2. *H. camelopardalis* (Hcd) is not shown due to its limited sample size (n=2). Species abbreviations are reported in Appendix S2 - Table S4.

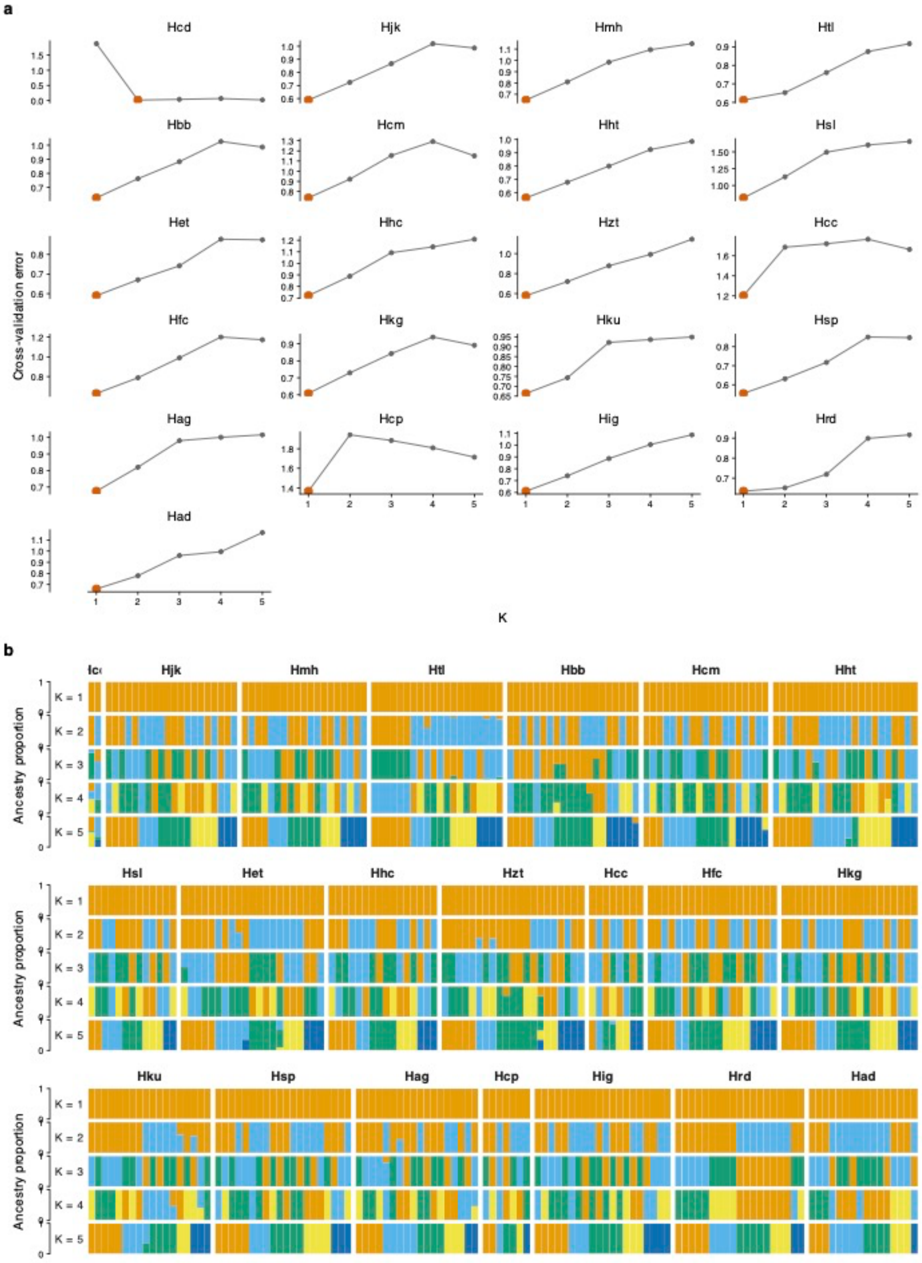



Fig. S22. ADMIXTURE cross-validation and ancestry proportions within each species. a) Cross-validation (CV) error as a function of the number of ancestral clusters (K = 1-5) for each of the 21 species, analysed separately. Orange points mark the K with the lowest CV error. b) Ancestry proportions for K = 1-5 in each species. Each vertical bar represents one individual, and colours show the proportion of ancestry assigned to each of the K clusters. Colours are arbitrary and are not matched between K values or between species. Within each species, individuals are ordered by their main ancestry component at K = 5. *H. camelopardalis* (Hcd) is shown for completeness but its sample size is limited (n = 2). Species abbreviations are reported in Appendix S2 - Table S4.

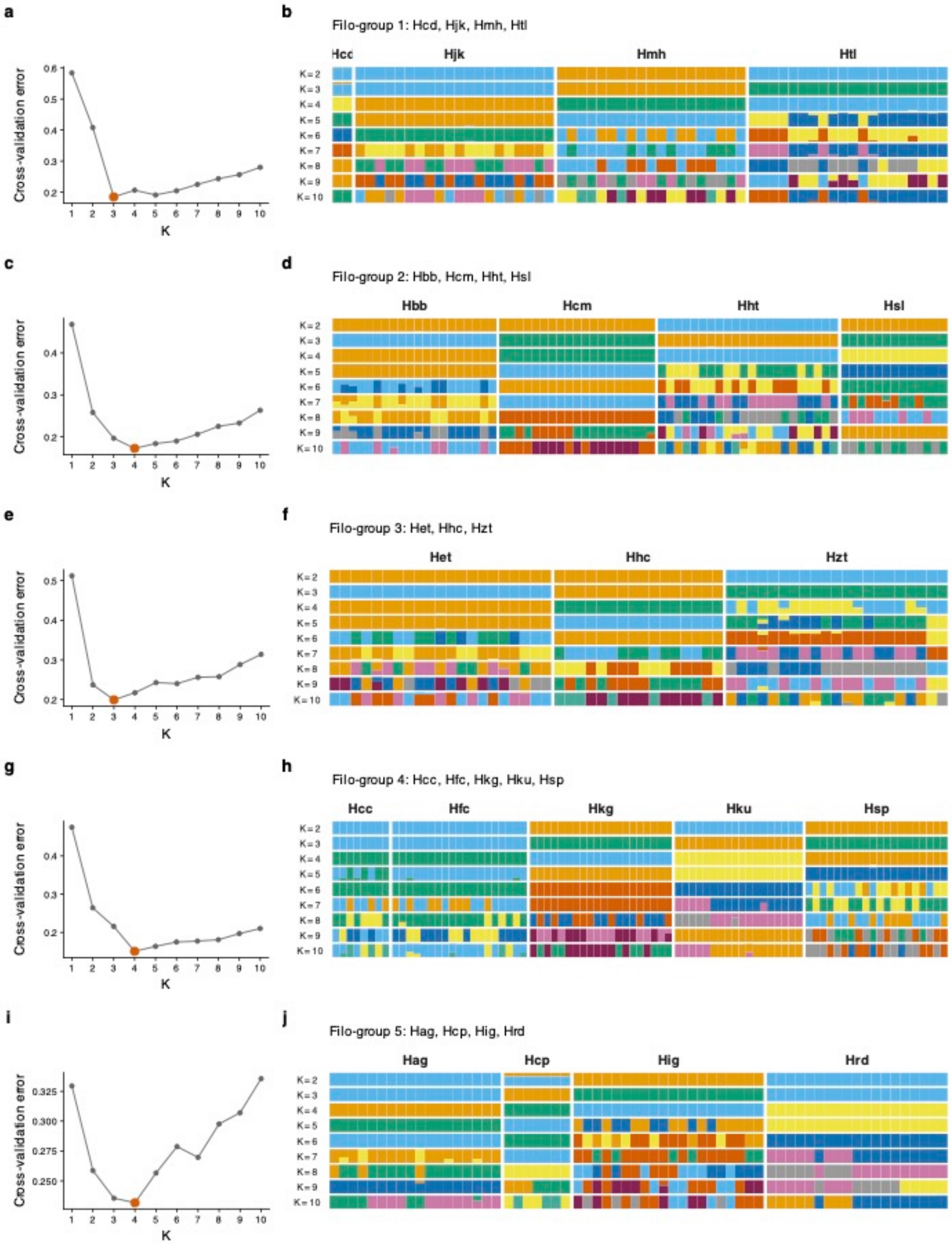



Fig. S23. ADMIXTURE analysis for each phylogenetic group. (a,c,e,g,i) Cross-validation error for K = 1-10 (orange dot: K with the lowest error). (b,d,f,h,j) Ancestry proportions for K = 2-10; each vertical bar is one individual, grouped by species (labels above), and colours are arbitrary and not matched between K values. Species abbreviations are reported in Appendix S2 - Table S4.

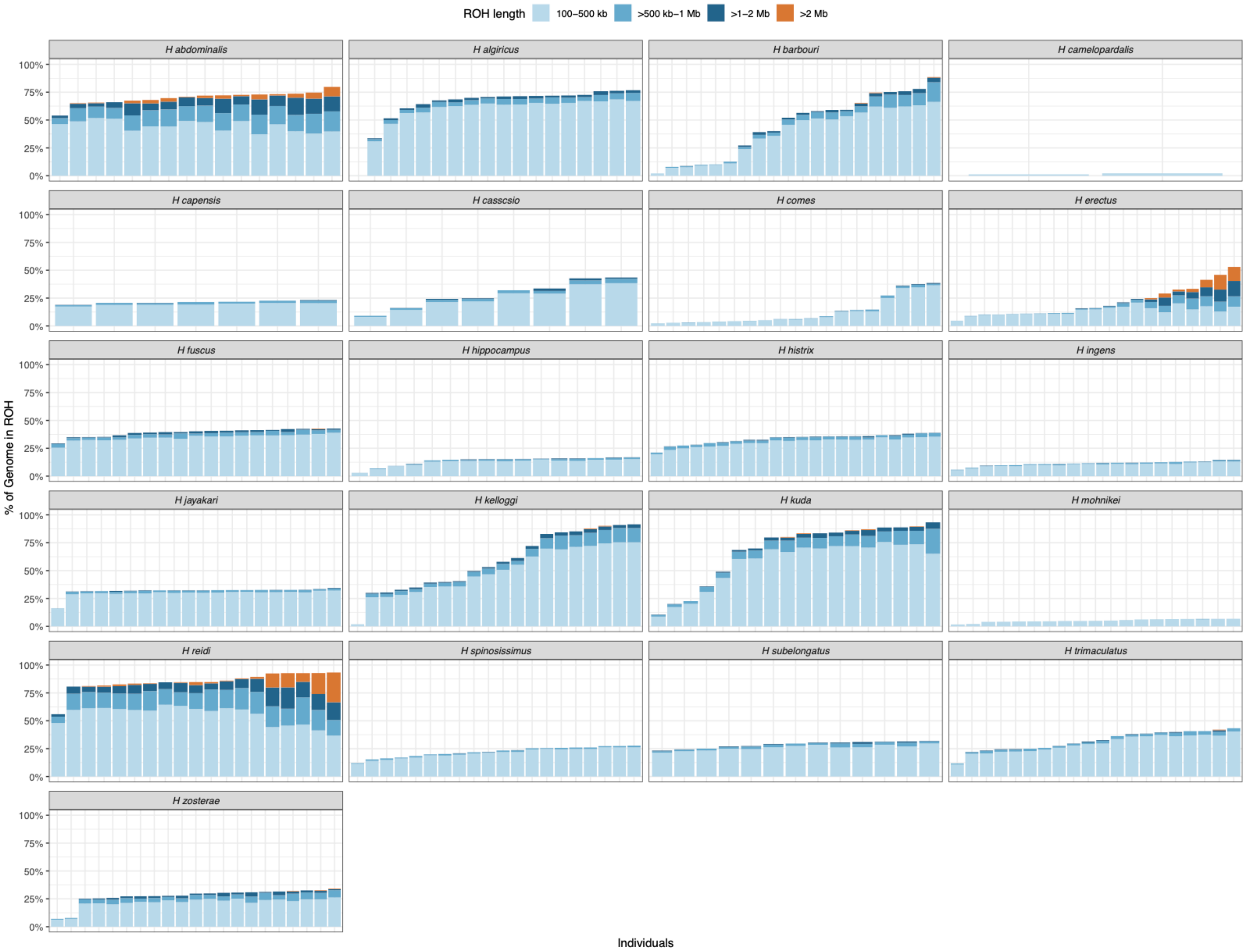


Fig. S24. Proportion of the genome (%) in runs of homozygosity (ROH) of each length class, shown for each individual. Individuals are ordered by the total ROH proportion.

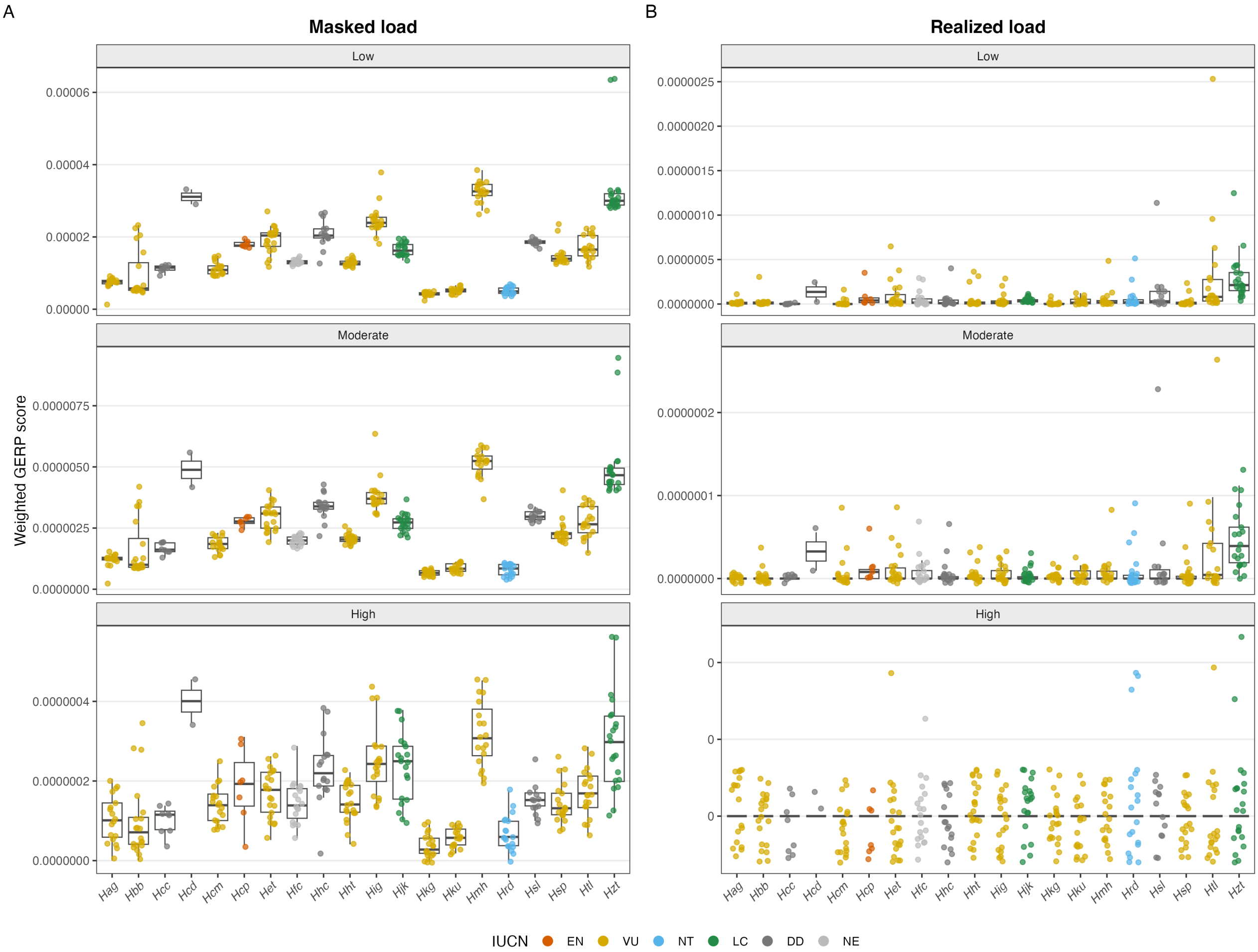


Fig. S25. Masked (A) and realized (B) genetic load estimated using GERP-based scores corrected for callability (weighted values) and shown by effect category. Variants were categorized by GERP score into three impact classes: low (GERP $\leq 3$), moderate ($3 <$ GERP $< 7$) and high (GERP $\geq 7$). Variant counts were tallied for each genotype class and impact category. Boxplots summarize the distribution per species, and each dot represents one individual, with horizontal jitter applied to reduce overlap. Colors indicate IUCN Red List categories. Note that y-axis scales differ among panels. Abbreviations: DD, Data Deficient; EN, Endangered; LC, Least Concern; NE, Not Evaluated; NT, Near Threatened; VU, Vulnerable. Species abbreviations are reported in Appendix S2 - Table S4.

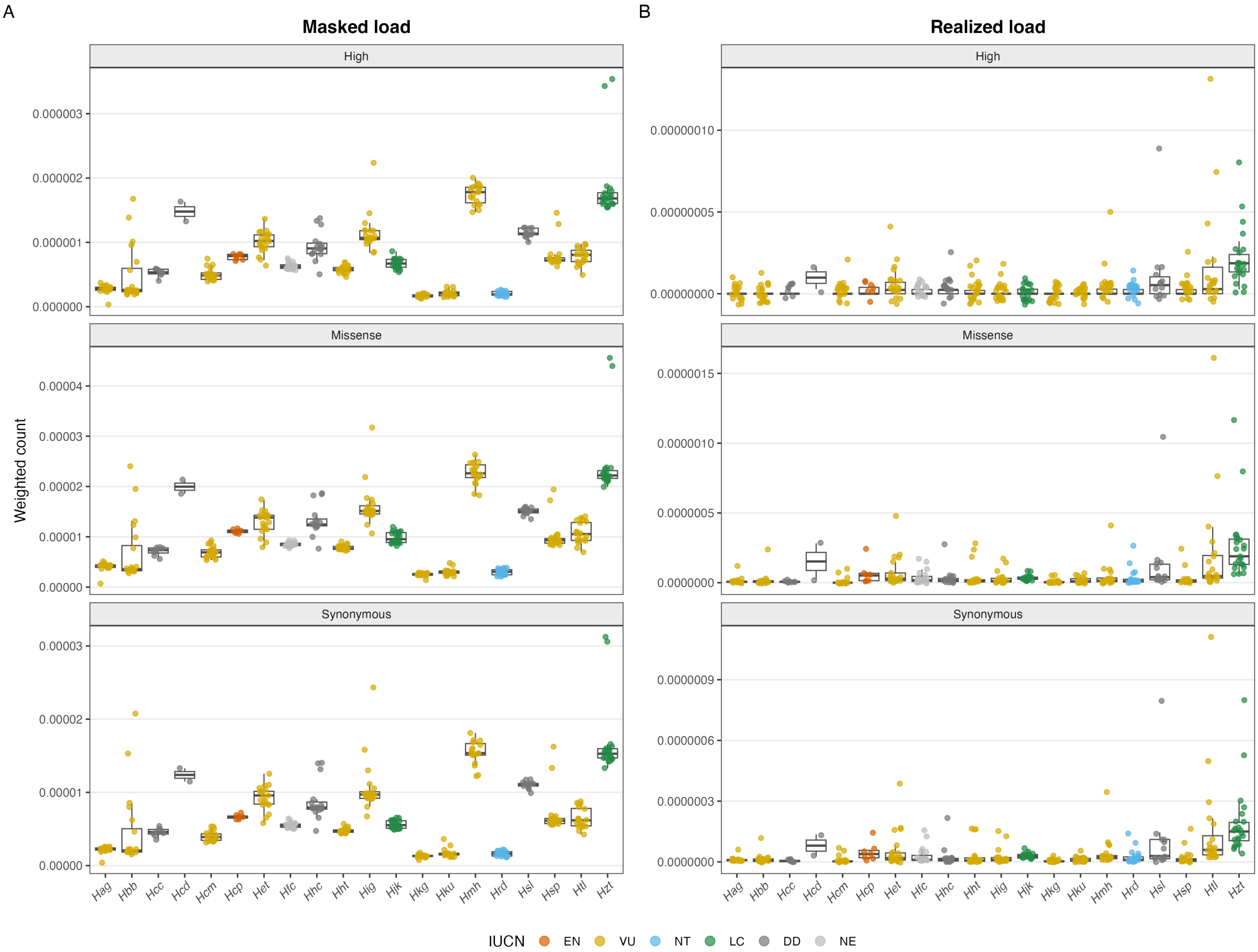


Fig. S26. Masked (A) and realized (B) genetic load estimated with SnpEff (annotation-based) and corrected for callability (weighted counts). Boxplots summarize the distribution per species, and each dot represents one individual, with horizontal jitter applied to reduce overlap. Colors indicate IUCN Red List categories. Note that y-axis scales differ among panels. Abbreviations: DD, Data Deficient; EN, Endangered; LC, Least Concern; NE, Not Evaluated; NT, Near Threatened; VU, Vulnerable. Species abbreviations are reported in Appendix S2 - Table S4.

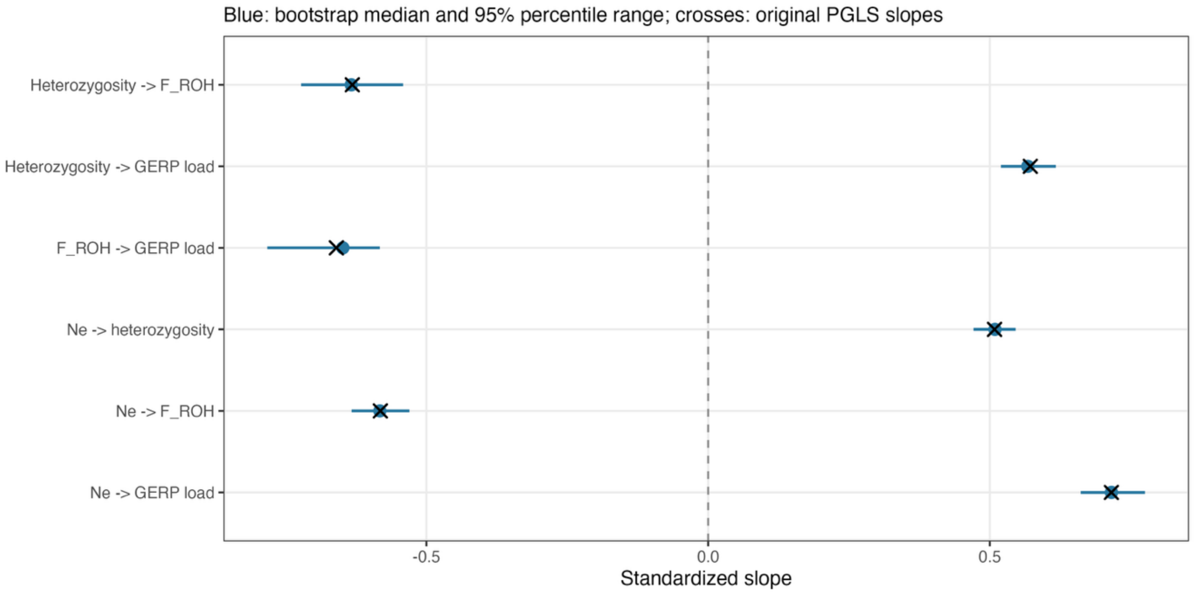


Fig. S27. Sensitivity of phylogenetic associations to within-species individual sampling. Blue points and horizontal bars show median standardized regression slopes and central 95% percentile ranges from within-species bootstrap resampling; black crosses indicate the original phylogenetic generalized least-squares (PGLS) estimates. Individuals were resampled with replacement within each species, retaining their paired genomic measurements, and species means were recalculated before refitting each model. The phylogeny, effective population size estimates and species subset for each comparison were held fixed, while Pagel’s $\lambda$ was re-estimated. Slopes were standardized using the original between-species standard deviations for each comparison. The dashed vertical line denotes zero slope; arrows identify predictor-to-response model orientation, not causation.

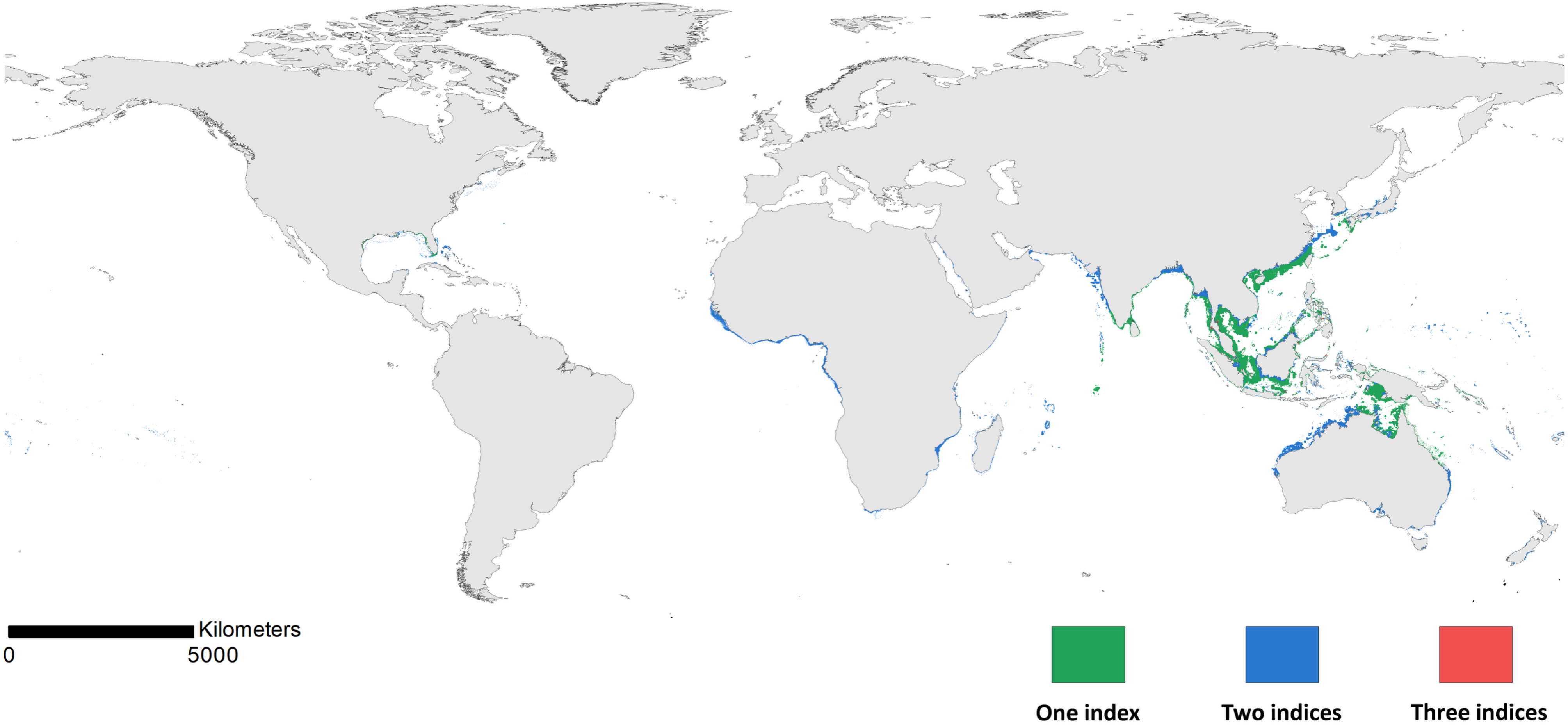


Fig. S28 Areas where the integrated index prediction, based on specific cut-off threshold, was derived from only one index (green), two indices (blue), or all three indices (red) considered in this study: Species Richness (SRI), Phylogenetic Diversity (PI), and Genetic Diversity (GI).

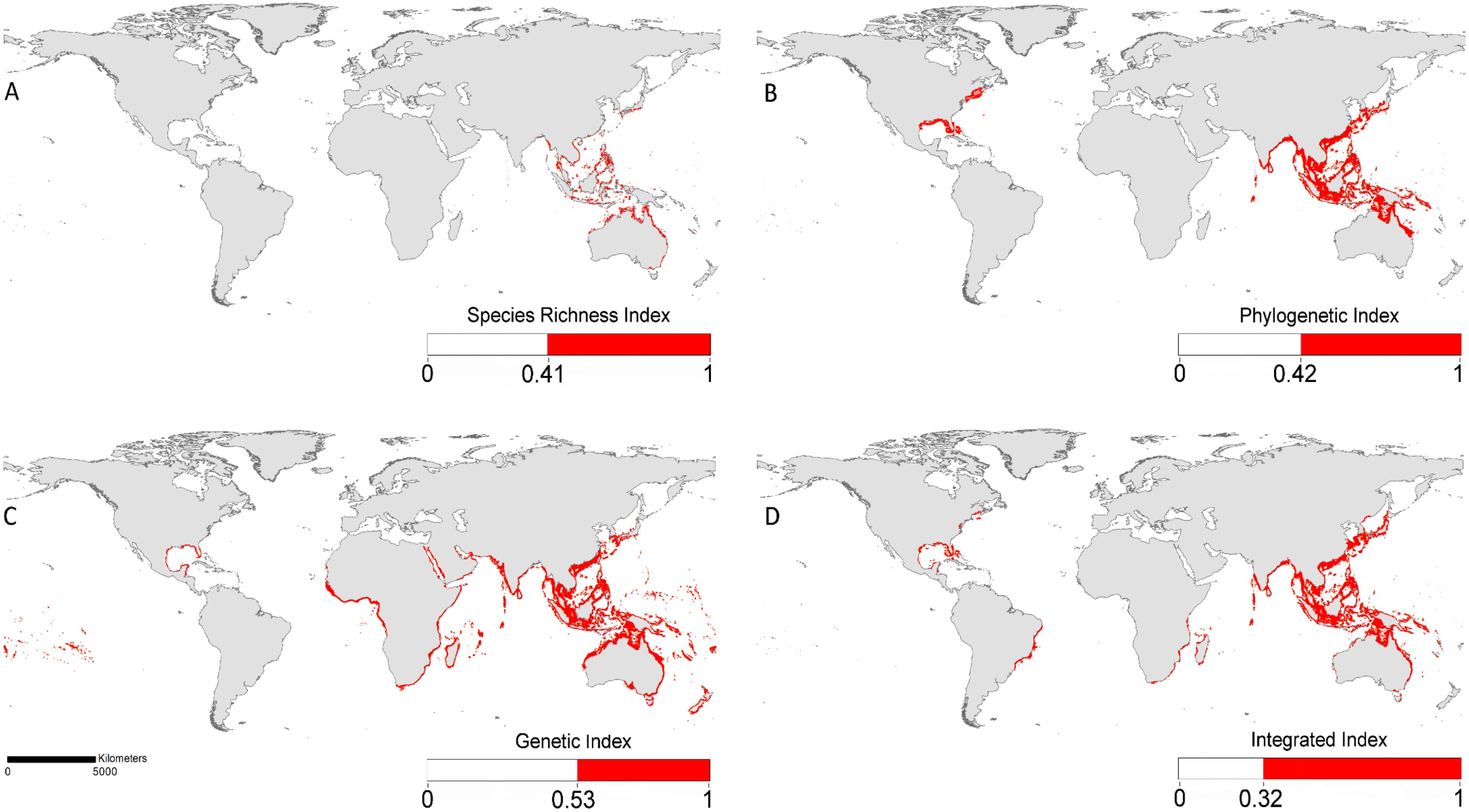



Fig. S29. Global spatial patterns of seahorse (Hippocampus spp.) biodiversity indices. a, Species Richness Index (SRI). b, Phylogenetic Index (PI). c, Genetic Index (GI). d, Integrated Index (INI), combining the three individual indices. All indices are scaled from 0 to 1. Red areas indicate values above the threshold shown in each legend (SRI = 0.41, PI = 0.42, GI = 0.53, INI = 0.32), and white areas indicate values below it.

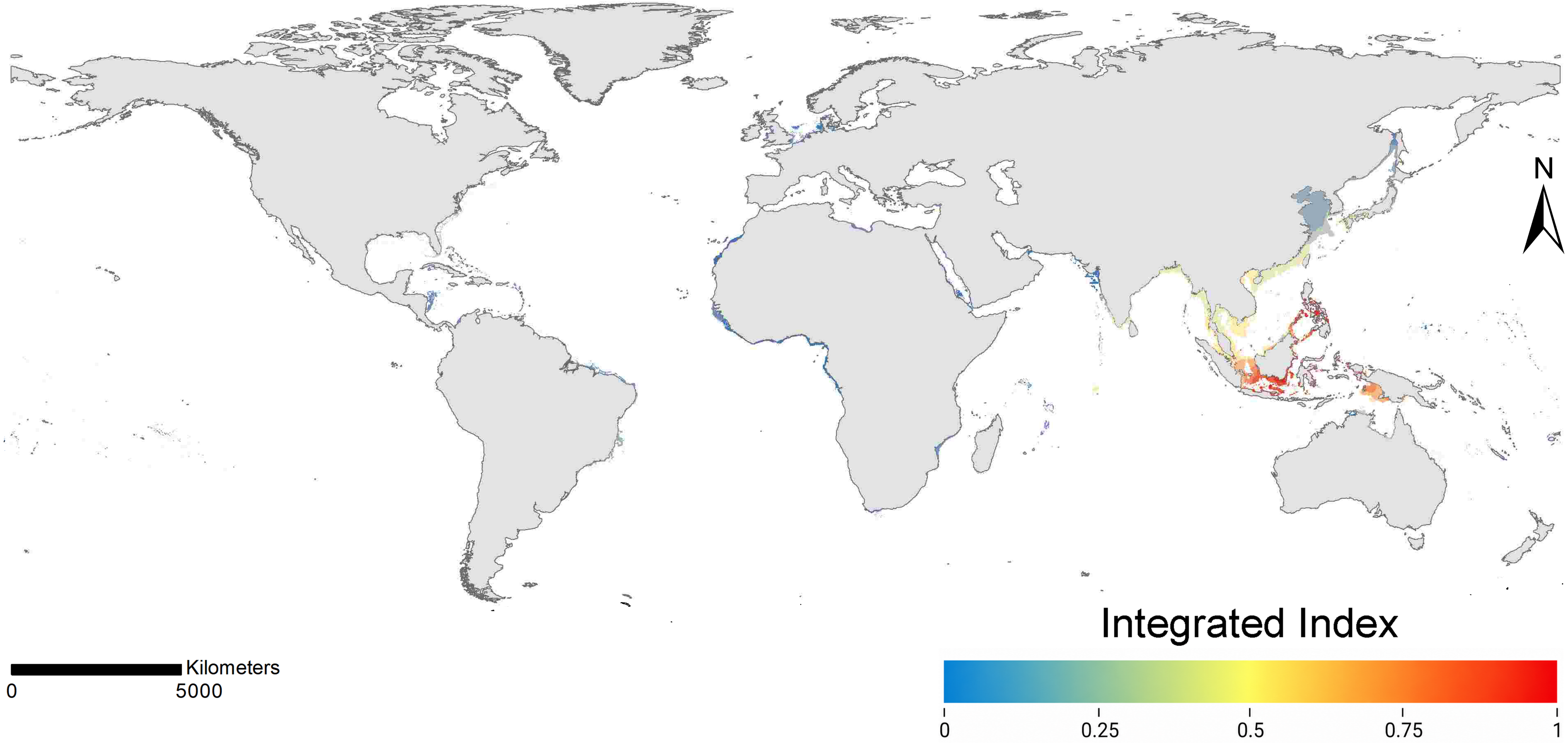


Fig. S30. Integrated index obtained using only the 18 species for which ecological, phylogenetic and genetic data were available. The species list is present in Table S1**.**

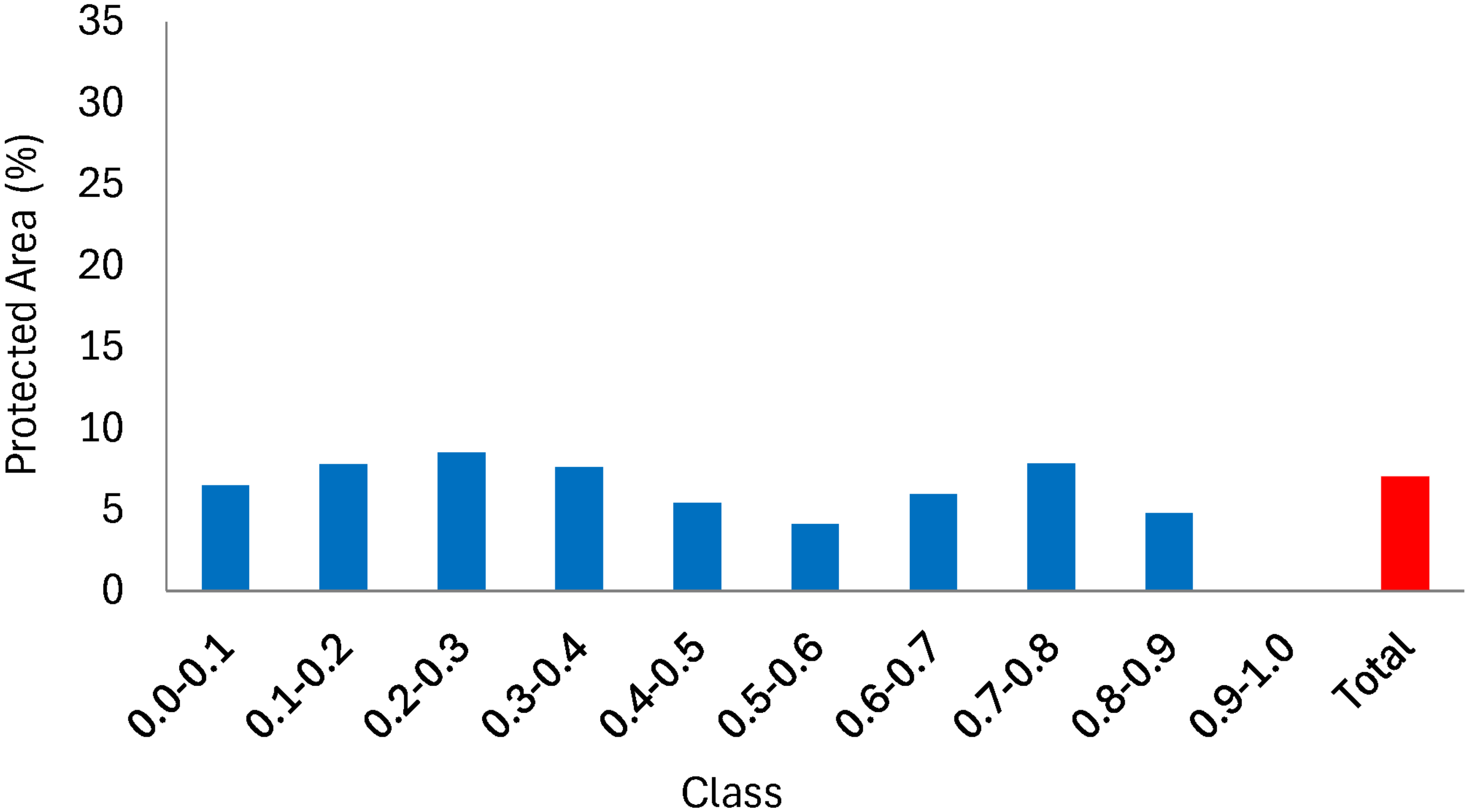


Fig. S31. Percentage of protected areas covered the classes of the Integrated index. Total bar (red) provided a value considering all the seahorse species (see Table S1 – Species richness coloumn for details on the seahorse species analysed).

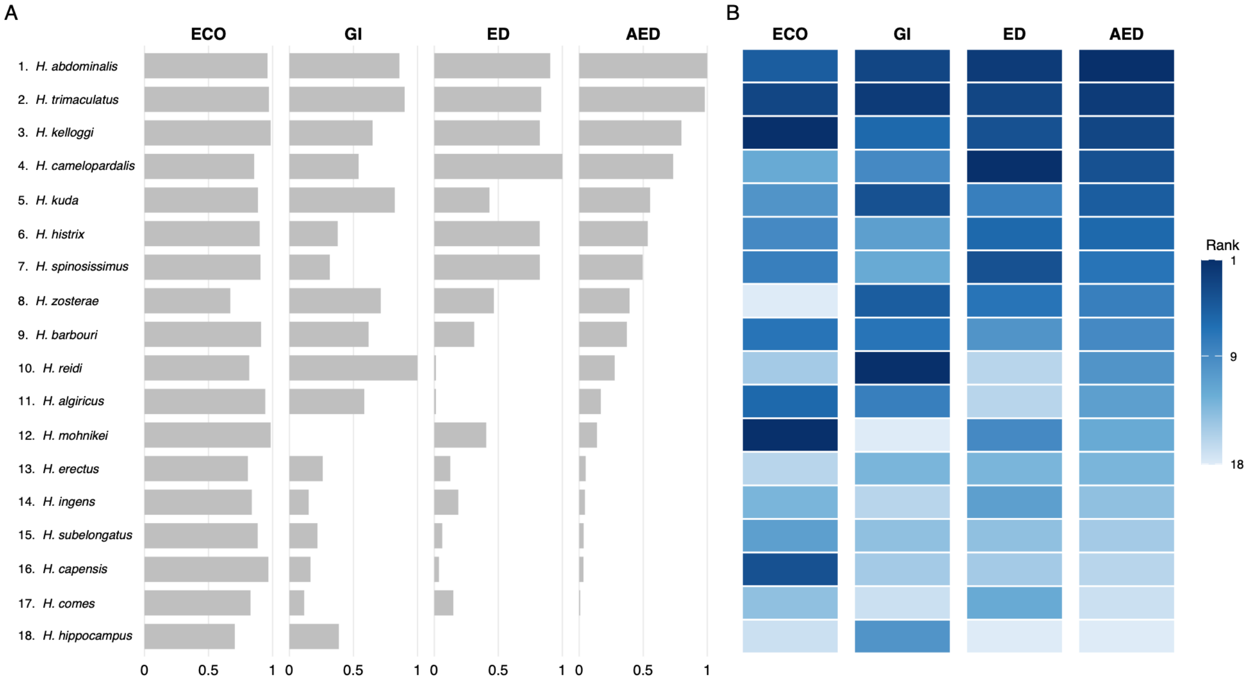


Fig. S32. Species-based integrated prioritization for the 18 species with all three facets measured. (A) Min-max normalised values of ecological vulnerability (ECO, inverted from protected-area coverage), genomic vulnerability (GI, inverted from GI), evolutionary distinctiveness (ED, min-maxed normalized only for plotting), and the integrated index AED (min-maxed normalized only for plotting). Species were ordered by AED with the highest value and thus priority at the top. (B) Rank of each species on each of the four criteria, encoded as cell fill: dark blue = rank 1 (highest conservation priority), light blue = rank 18 (lowest conservation priority).

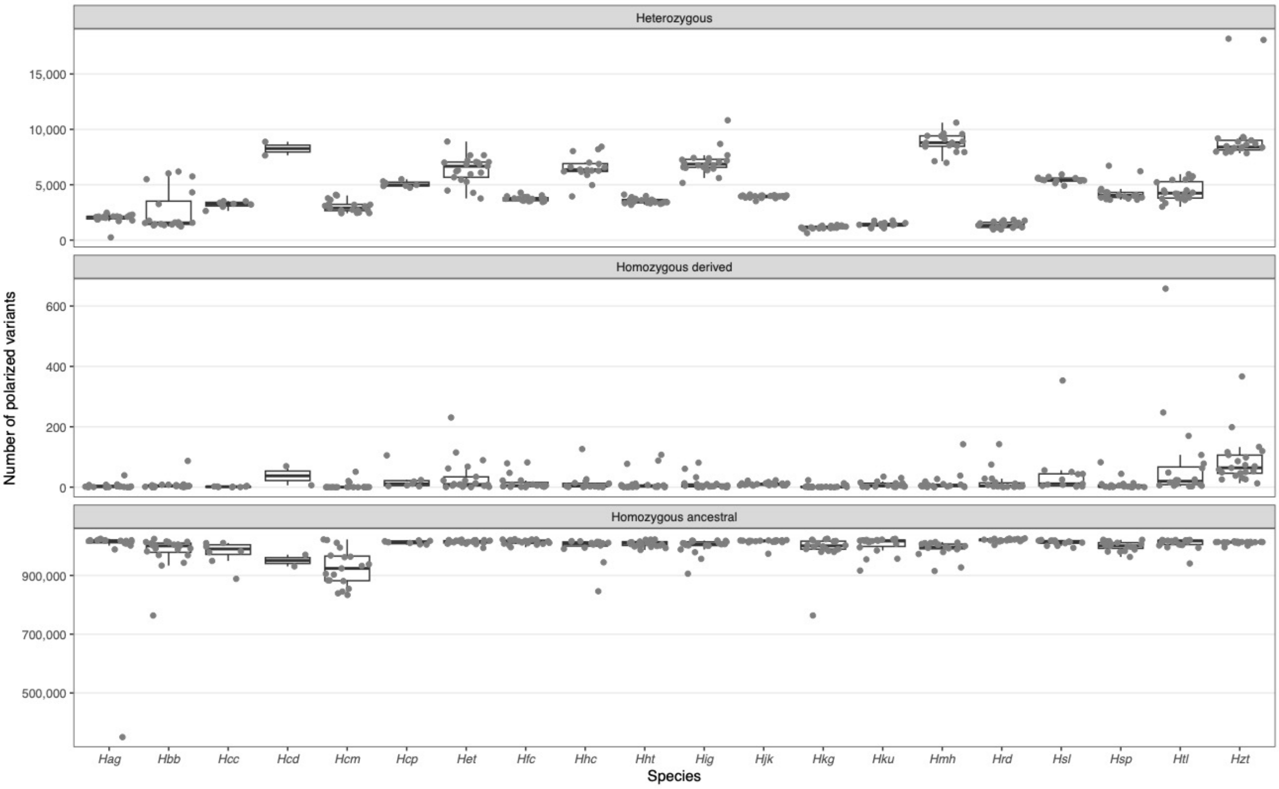


Fig. S33. Number of polarized variants in each category and species. Boxplots summarize the distribution per species, and each dot represents one individual, with horizontal jitter applied to reduce overlap. Please note that y-axis scales differ among panels.

Table S1. List of the *Hippocampus* and the outgroup species included in this study (bold), their IUCN conservation status, and data source the for the ecological, phylogenetic and genetic facet. Abbbreviations IUCN category: NA = Data Not Available; IUCN category: DD = Data Deficient; EN = Endangered; LC = Least Concern; NT = Near Threatened; VU = Vulnerable.

| Species | IUCN | Species richness | Phylogeny | Genomic data |
|---|---|---|---|---|
| *H. abdominalis* | LC | Zhang and Vincent, (2018) | Stiller et al., (2022) | Li et al., (2021) |
| *H. algiricus* | VU | This study | Stiller et al., (2022) | Li et al., (2021) |
| *H. angustus* | LC | Zhang and Vincent, (2018) | Stiller et al., (2022) | NA |
| *H. barbouri* | VU | Zhang and Vincent, (2018) | Stiller et al., (2022) | Li et al., (2021) |
| *H. bargibanti* | DD | Zhang and Vincent, (2018) | Stiller et al., (2022) | NA |
| *H. borboniensis* | DD | NA | Stiller et al., (2022) | NA |
| *H. breviceps* | LC | Zhang and Vincent, (2018) | Stiller et al., (2022) | NA |
| *H. camelopardalis* | DD | Zhang and Vincent, (2018) | Stiller et al., (2022) | Li et al., (2021) |
| *H. capensis* | EN | Zhang and Vincent, (2018) | Stiller et al., (2022) | Li et al., (2021) |
| *H. casscsio* | DD | NA | Stiller et al., (2022) | Li et al., (2021) |
| *H. comes* | VU | Zhang and Vincent, (2018) | Stiller et al., (2022) | Li et al., (2021) |
| *H. coronatus* | DD | Zhang and Vincent, (2018) | Stiller et al., (2022) | NA |
| *H. dahli* | LC | Zhang and Vincent, (2018) | NA | NA |
| *H. denise* | DD | Zhang and Vincent, (2018) | Stiller et al., (2022) | NA |
| *H. erectus* | VU | Zhang and Vincent, (2018) | Stiller et al., (2022) | Li et al., (2021) |
| *H. fisheri* | LC | Zhang and Vincent, (2018) | Stiller et al., (2022) | NA |
| *H. fuscus* | NE | NA | NA | Li et al., (2021) |
| *H. guttulatus* | DD | Zhang and Vincent, (2018) | Stiller et al., (2022) | NA |
| *H. hippocampus* | DD | Zhang and Vincent, (2018) | Stiller et al., (2022) | Li et al., (2021) |
| *H. histrix* | VU | Zhang and Vincent, (2018) | Stiller et al., (2022) | Li et al., (2021) |
| *H. ingens* | VU | Zhang and Vincent, (2018) | Stiller et al., (2022) | Li et al., (2021) |
| *H. jayakari* | LC | Zhang and Vincent, (2018) | NA | Li et al., (2021) |
| *H. jugumus* | DD | NA | Stiller et al., (2022) | NA |
| *H. kelloggi* | VU | Zhang and Vincent, (2018) | Stiller et al., (2022) | Li et al., (2021) |
| *H. kuda* | VU | Zhang and Vincent, (2018) | Stiller et al., (2022) | Li et al., (2021) |
| *H. minotaur* | DD | Zhang and Vincent, (2018) | NA | NA |
| *H. mohnikei* | VU | Zhang and Vincent, (2018) | Stiller et al., (2022) | Li et al., (2021) |
| *H. patagonicus* | VU | Zhang and Vincent, (2018) | Stiller et al., (2022) | NA |
| *H. planifrons* | LC | Zhang and Vincent, (2018) | NA | NA |
| *H. pontohi* | LC | Zhang and Vincent, (2018) | Stiller et al., (2022) | NA |
| *H. reidi* | NT | Zhang and Vincent, (2018) | Stiller et al., (2022) | Li et al., (2021) |
| *H. sindonis* | LC | Zhang and Vincent, (2018) | NA | NA |
| *H. spinosissimus* | VU | Zhang and Vincent, (2018) | Stiller et al., (2022) | Li et al., (2021) |
| *H. subelongatus* | DD | Zhang and Vincent, (2018) | Stiller et al., (2022) | Li et al., (2021) |
| *H. trimaculatus* | VU | Zhang and Vincent, (2018) | Stiller et al., (2022) | Li et al., (2021) |
| *H. tristis* | DD | This study | NA | NA |
| *H. whitei* | EN | Zhang and Vincent, (2018) | Stiller et al., (2022) | NA |
| *H. zebra* | DD | Zhang and Vincent, (2018) | NA | NA |
| *H. zosterae* | LC | Zhang and Vincent, (2018) | Stiller et al., (2022) | Li et al., (2021) |
| ***Syngnathus typhle*** | **LC** | **NA** | **NA** | **Knutsen et al., 2022** |

Table S2. Glossary of acronyms included in the main text and Appendix S1.

| Acronym | Name |
| --- | --- |
| SRI | Integrated species richness index |
| PD | Phylogenetic diversity |
| PE | Phylogenetic endemism |
| PI | Integrated phylogenetic index |
| $\pi$ | Nucleotide diversity |
| $\theta$ | Heterozigosity |
| F | Inbreeding coefficient based on heterozigosity |
| $F_{ROH}$ | Inbreeding coefficient based on runs of homozigosity |
| $N_e$ | Effecitive population size |
| PGLS | Phylogenetic generalized least squares model |
| VIF | Variance inflation factors |
| GI | Integrated genetic index |
| PA | Procted areas |
| WDPA | World database on protected areas |
| INI | Integrated index |
| AED | Vulnerability-weighted evolutionary distinctieveness index |
| ED | Evolutionary distinctieveness |
| ECO | Ecological vulnerability |
| $v$ | Composite vulnerability scores |
| AUC | Area under the receiver operating characteristics curve |
| LOFO | Leave-one-facet-out |
| LISA | Local indicators of spatial association |
| DD | Data deficient |
| EN | Endangered |
| LC | Least concern |
| NT | Near threatened |
| VU | Vulnerable |

Table S3. Sister-species (sp) relationships identified from the ultra-conserved elements phylogeny (UCE) and the whole-genomes Beast tree (WGS) (Li et al., 2021).

| Dataset | sp1 | sp2 |
| --- | --- | --- |
| UCE | *H. abdominalis* | *H. breviceps* |
| UCE | *H. algiricus* | *H. reidi* |
| UCE | *H. borboniensis* | *H. capensis* |
| UCE | *H. casscsio* | *H. kuda* |
| UCE | *H. hippocampus* | *H. patagonicus* |
| UCE | *H. kelloggi* | *H. spinosissimus* |
| UCE | *H. angustus* | *H. subelongatus* |
| UCE | *H. cf_mohnikei* | *H. mohnikei* |
| UCE | *H. bargibanti* | *H. denise* |
| WGS | *H. jayakari* | *H. camelopardalis* |
| WGS | *H.fuscus* | *H. casscsio* |

Table S4. Number of individuals in each species contributing to each metric. All sequenced individuals contributed to genetic diversity metrics including nucleotide diversity ($\pi$), heterozygosity (theta), inbreeding (coefficients based on heterozygosity F and runs of homozygosity $F_{ROH}$, $F_{ROH}$ >1Mb), and Tajima’s D. All load estimates were available for all individuals except *H. abdominalis*, which served as outgroup for polarizing sites. *Ne* is the species-level estimate of effective population size from G-PhoCS (Li *et al.* 2021, see Appendix S3 for details). Abbreviations: EN, Endangered; VU, Vulnerable; NT, Near Threatened; LC, Least Concern; DD, Data Deficient; and NE, Not Evaluated. Abb = abbreviations.

| Species | Abb. | IUCN category | Individuals with genetic diversity metrics | Individuals with genetic load estimates | *Ne* |
| --- | --- | --- | --- | --- | --- |
| *H. abdominalis* | Had | LC | 16 | 0 | 70 |
| *H. algiricus* | Hag | VU | 18 | 18 | 58 |
| *H. barbouri* | Hbb | VU | 20 | 20 | 46 |
| *H. camelopardalis* | Hcc | DD | 2 | 2 | 58 |
| *H. capensis* | Hcd | EN | 7 | 7 | 81 |
| *H. casscsio* | Hcm | DD | 8 | 8 | 28 |
| *H. comes* | Hcp | VU | 19 | 19 | 109 |
| *H. erectus* | Het | VU | 21 | 21 | 268 |
| *H. fuscus* | Hfc | NE | 19 | 19 | 11 |
| *H. hippocampus* | Hhc | DD | 16 | 16 | 175 |
| *H. histrix* | Hht | VU | 22 | 22 | 103 |
| *H. ingens* | Hig | VU | 20 | 20 | 197 |
| *H. jayakari* | Hjk | LC | 20 | 20 | 80 |
| *H. kelloggi* | Hkg | VU | 20 | 20 | 34 |
| *H. kuda* | Hku | VU | 18 | 18 | 26 |
| *H. mohnikei* | Hmh | VU | 19 | 19 | 260 |
| *H. reidi* | Hrd | NT | 19 | 19 | 28 |
| *H. spinosissimus* | Hsl | VU | 20 | 20 | 112 |
| *H. subelongatus* | Hsp | DD | 13 | 13 | 185 |
| *H. trimaculatus* | Htl | VU | 20 | 20 | 89 |
| *H. zosterae* | Hzt | LC | 21 | 21 | 221 |
| Total | | | 358 | 342 | |

Table S5. Types of protected areas (source: World Database on Protected Areas, www.protectedplanet.net) and their percentage of overlap with the binary map of *H. abdominalis.*

| Type | Protection (%) |
| --- | ---: |
| Ramsar Site. Wetland of International Importance | 38.248 |
| UNESCO-MAB Biosphere Reserve | 26.142 |
| Marine Park | 10.975 |
| National Parks Act Schedule 4 park or reserve | 6.783 |
| Marine National Park | 5.181 |
| Historic Site | 4.428 |
| Marine Reserve | 2.308 |
| Natural Features Reserve | 1.225 |
| Game Reserve | 1.083 |
| Conservation Area | 0.754 |
| Aquatic Reserve | 0.471 |
| Marine Nature Reserve | 0.377 |
| National Park (Commonwealth) | 0.377 |
| Marine Protected Area | 0.330 |
| Nature Reserve | 0.330 |
| Marine Sanctuary | 0.236 |
| Ecological Area | 0.188 |
| National Park | 0.141 |
| Scenic Reserve | 0.141 |
| Conservation Covenant | 0.094 |
| Nature Conservation Reserve | 0.094 |
| Other | 0.047 |
| Wildlife Refuge | 0.047 |

Table S6. Types of protected areas (source: World Database on Protected Areas, www.protectedplanet.net) and their percentage of overlap with the binary map of *H. algiricus.*

| Type | Protection (%) |
| --- | ---: |
| UNESCO-MAB Biosphere Reserve | 44.329 |
| National Park | 30.866 |
| Ramsar Site. Wetland of International Importance | 15.709 |
| Nature reserve | 2.533 |
| World Heritage Site (natural or mixed) | 2.413 |
| Marine National Park | 2.269 |
| Marine Community Protected Area | 1.329 |
| Zone de pêche réservée | 0.477 |
| Forest Reserve | 0.042 |
| Marine Protected Area | 0.023 |
| Bird Reserve | 0.005 |
| Multiple Sustainable Use Reserve | 0.005 |

Table S7. Types of protected areas (source: World Database on Protected Areas, www.protectedplanet.net) and their percentage of overlap with the binary map of *H. angustus.*

| Type | Protection (%) |
| --- | ---: |
| World Heritage Site (natural or mixed) | 51.967 |
| Marine Park | 41.484 |
| Fish Habitat Area (A) | 2.703 |
| Ramsar Site. Wetland of International Importance | 2.334 |
| UNESCO-MAB Biosphere Reserve | 1.009 |
| Marine Nature Reserve | 0.367 |
| Nature Reserve | 0.111 |
| Coastal Reserve | 0.012 |
| Conservation Park | 0.012 |
| National Park | 0.002 |

Table S8. Types of protected areas (source: World Database on Protected Areas, www.protectedplanet.net) and their percentage of overlap with the binary map of *H. barbouri.*

| Type | Protection (%) |
| --- | ---: |
| Coastal and Small Island Park | 66.544 |
| Ramsar Site. Wetland of International Importance | 9.191 |
| World Heritage Site (natural or mixed) | 9.191 |
| State Park | 4.657 |
| Nature Reserve | 3.922 |
| Protected Landscape and Seascape | 3.676 |
| Protected Landscape | 2.206 |
| Nature Recreation Park | 0.490 |
| Wildlife Reserve | 0.123 |

Table S9. Types of protected areas (source: World Database on Protected Areas, www.protectedplanet.net) and their percentage of overlap with the binary map of *H. bargibanti.*

| Type | Protection (%) |
| --- | ---: |
| World Heritage Site (natural or mixed) | 42.508 |
| Marine Park | 38.278 |
| National Park | 6.295 |
| Marine National Park | 4.441 |
| Locally Managed Marine Area | 3.623 |
| UNESCO-MAB Biosphere Reserve | 1.919 |
| Marine Nature Reserve | 1.368 |
| Quasi National Park | 0.725 |
| Game Reserve | 0.287 |
| Marine Recreation Park | 0.170 |
| Protected Seascape | 0.142 |
| Ramsar Site. Wetland of International Importance | 0.109 |
| Nature reserve | 0.049 |
| Locally managed protected area | 0.045 |
| Protected Landscape and Seascape | 0.020 |
| Territorial Park | 0.008 |
| Nature Conservation Area | 0.004 |
| Special Botanical Reserve | 0.004 |
| Special Marine Reserve | 0.004 |

Table S10. Types of protected areas (source: World Database on Protected Areas, www.protectedplanet.net) and their percentage of overlap with the binary map of *H. breviceps.*

| Type | Protection (%) |
| --- | ---: |
| Aquatic Reserve | 54.686 |
| Conservation Area | 29.029 |
| Conservation Park | 4.601 |
| Conservation Covenant | 3.686 |
| Game Reserve | 2.770 |
| Marine National Park | 2.144 |
| Marine Park | 0.602 |
| National Park | 0.578 |
| Historic Site | 0.385 |
| Ramsar Site. Wetland of International Importance | 0.337 |
| National Parks Act Schedule 4 park or reserve | 0.289 |
| Natural Features Reserve | 0.265 |
| Marine Nature Reserve | 0.169 |
| Marine Sanctuary | 0.145 |
| Nature Reserve | 0.096 |
| National Park (Commonwealth) | 0.072 |
| Nature Conservation Reserve | 0.048 |
| Other | 0.048 |
| UNESCO-MAB Biosphere Reserve | 0.048 |

Table S11. Types of protected areas (source: World Database on Protected Areas, www.protectedplanet.net) and their percentage of overlap with the binary map of *H. camelopardalis.*

| Type | Protection (%) |
| --- | ---: |
| Environmental Protection Area | 49.247 |
| Ramsar Site. Wetland of International Importance | 15.201 |
| National Park | 12.293 |
| World Heritage Site (natural or mixed) | 6.418 |
| Conservation Area | 5.932 |
| Marine Park | 4.330 |
| Marine Protected Area | 3.366 |
| Buffer Zone | 1.335 |
| Forest Reserve | 0.648 |
| Marine National Reserve | 0.601 |
| Marine National Park | 0.324 |
| Marine Reserve | 0.267 |
| Nature Reserve | 0.038 |

Table S12. Types of protected areas (source: World Database on Protected Areas, www.protectedplanet.net) and their percentage of overlap with the binary map of *H. capensis.*

| Type | Protection (%) |
| --- | ---: |
| Marine Protected Area | 77.778 |
| National Park | 22.222 |

Table S13. Types of protected areas (source: World Database on Protected Areas, www.protectedplanet.net) and their percentage of overlap with the binary map of *H. comes.*

| Type | Protection (%) |
| --- | ---: |
| Marine National Park | 32.704 |
| Locally Managed Marine Area | 17.302 |
| Coastal and Small Island Park | 11.392 |
| Ramsar Site. Wetland of International Importance | 7.075 |
| Nature Reserve | 5.199 |
| Protected Seascape | 4.782 |
| Marine Recreation Park | 3.777 |
| Resource Reserve | 2.624 |
| World Heritage Site (natural or mixed) | 2.403 |
| Marine Park | 2.391 |
| Protected Landscape and Seascape | 2.269 |
| National Park | 1.668 |
| Game Reserve | 1.606 |
| Marine Protected Area | 1.055 |
| UNESCO-MAB Biosphere Reserve | 0.883 |
| Nature Recreation Park | 0.515 |
| National Park and ASEAN Heritage Park | 0.503 |
| Marine Nature Recreation Park | 0.490 |
| State Park | 0.441 |
| Non Hunting Area | 0.405 |
| Marine Nature Reserve | 0.221 |
| Wildlife Sanctuary | 0.196 |
| Forest Reserve | 0.025 |
| Protected Landscape | 0.025 |
| Wildlife Reserve | 0.025 |
| Natural Park | 0.012 |
| Wilderness Area | 0.012 |

Table S14. Types of protected areas (source: World Database on Protected Areas, www.protectedplanet.net) and their percentage of overlap with the binary map of *H. coronatus.*

| Type | Protection (%) |
| --- | ---: |
| National Park | 95.983 |
| National Wildlife Protection Area | 0.829 |
| Nature Reserve | 0.106 |
| Prefectural Wildlife Protection Area | 1.637 |
| Ramsar Site. Wetland of International Importance | 0.531 |
| Wetland Protected Area - Tidal Flat | 0.914 |

Table S15. Types of protected areas (source: World Database on Protected Areas, www.protectedplanet.net) and their percentage of overlap with the binary map of *H. dahli.*

| Type | Protection (%) |
|---|---:|
| World Heritage Site (natural or mixed) | 40.643 |
| Marine Park | 40.446 |
| Fish Habitat Area (A) | 14.399 |
| Ramsar Site. Wetland of International Importance | 2.949 |
| Fish Habitat Area (B) | 1.537 |
| Coastal Reserve | 0.022 |
| National Park | 0.003 |

Table S16. Types of protected areas (source: World Database on Protected Areas, www.protectedplanet.net) and their percentage of overlap with the binary map of *H. denise.*

| Type | Protection (%) |
| --- | ---: |
| World Heritage Site (natural or mixed) | 41.911 |
| Marine Park | 38.918 |
| Locally Managed Marine Area | 7.024 |
| National Park | 4.260 |
| UNESCO-MAB Biosphere Reserve | 1.554 |
| Conservation Area | 1.439 |
| Wildlife Sanctuary | 1.324 |
| Nature Reserve | 1.151 |
| Fish Habitat Area (A) | 1.094 |
| Marine National Park | 1.094 |
| Marine Recreation Park | 0.115 |
| Coastal and Small Island Park | 0.058 |
| Zone Management Area | 0.058 |

Table S17. Types of protected areas (source: World Database on Protected Areas, www.protectedplanet.net) and their percentage of overlap with the binary map of *H. erectus.*

| Type | Protection (%) |
| --- | ---: |
| Marine Protected Area | 29.080 |
| Ramsar Site. Wetland of International Importance | 21.760 |
| Protected Area of Managed Resources | 6.599 |
| National Park | 6.163 |
| World Heritage Site (natural or mixed) | 5.246 |
| Wildlife Refuge | 4.542 |
| Flora and Fauna Protection Area | 4.326 |
| UNESCO-MAB Biosphere Reserve | 3.232 |
| Biosphere Reserve | 2.848 |
| Environmental Protection Area | 2.176 |
| National Park (PN) | 2.060 |
| Marine Reserve | 2.036 |
| Marine Mammal Sanctuary | 1.604 |
| Ecological Reserve | 1.253 |
| National Marine Park | 1.207 |
| Extractive Reserve | 0.834 |
| National Park - Buffer Zone/Area Of Adhesion | 0.628 |
| Park | 0.545 |
| Protected Area | 0.522 |
| Wildlife Refuge (RFS) | 0.418 |
| Biological Reserve | 0.297 |
| National Natural Park | 0.276 |
| Marine National Park | 0.245 |
| Protected Landscape | 0.240 |
| Park Way | 0.222 |
| Marine Park | 0.207 |
| Marine Biological Reserve | 0.199 |
| Wildlife Sanctuary | 0.119 |
| Indigenous Area | 0.073 |
| National Nature Reserve | 0.073 |
| Fisheries Protected | 0.070 |
| Natural Monument | 0.065 |
| Replenishment Zone | 0.064 |
| Wildlife Reserve (REFA) | 0.062 |
| Ecological Station | 0.059 |
| Fauna and Flora Sanctuary | 0.055 |
| Marine Park / Marine Reserve / Wildlife Reserve | 0.051 |
| Coastal Preserve | 0.046 |
| Fish Sanctuary | 0.044 |
| Local Area Planning | 0.042 |
| Marine Natural Monument | 0.042 |
| National Park - Core Area | 0.041 |
| Heritage Preserve | 0.034 |
| Spawning Aggregation Site Reserves | 0.033 |
| Managed Flora Reserve | 0.026 |
| National Recreation Area | 0.020 |

| | |
|---|---|
| Nature Reserve | 0.020 |
| Wetland | 0.020 |
| Natural Outstanding Element | 0.018 |
| Managed Resource Use Area | 0.016 |
| Private Conservation | 0.016 |
| Marine Conservation Area | 0.015 |
| Natural Monument (MN) | 0.015 |
| Environmental Zone | 0.013 |
| Landscape/Seascape | 0.013 |
| Via Panoramica | 0.013 |
| Grouper Spawning Site | 0.011 |
| Private Conservation Land | 0.011 |
| Forest Reserve | 0.007 |
| Nassau Grouper & Species Protection | 0.007 |
| National Wildlife Refuge | 0.005 |
| Wildlife Management Area | 0.005 |
| Natural Area | 0.003 |
| Audubon Society Preserve or Sanctuary | 0.002 |
| Biotope Protection Order | 0.002 |
| No Diving Zones | 0.002 |
| Private Other or Unknown | 0.002 |
| Sanctuary | 0.002 |
| Wildlife Reserve | 0.002 |

Table S18. Types of protected areas (source: World Database on Protected Areas, www.protectedplanet.net) and their percentage of overlap with the binary map of *H. fisheri.*

| Type | Protection (%) |
| --- | ---: |
| Marine Protected Area | 44.596 |
| World Heritage Site (natural or mixed) | 55.404 |

Table S19. Types of protected areas (source: World Database on Protected Areas, www.protectedplanet.net) and their percentage of overlap with the binary map of *H. guttalus.*

| Type | Protection (%) |
| --- | --- |
| Special Protection Area (Birds Directive) | 27.839 |
| Site of Community Importance (Habitats Directive) | 17.434 |
| Specially Protected Areas of Mediterranean Importance (Barcelona Convention) | 12.503 |
| Ramsar Site. Wetland of International Importance | 10.888 |
| International Significance Natural Marine Area | 5.134 |
| Natural Marine Reserve And Natural Protected Marine Areas | 2.420 |
| UNESCO-MAB Biosphere Reserve | 1.975 |
| Protection Plan | 1.751 |
| National Biosphere Zapovednik | 1.610 |
| State Zakaznik | 1.446 |
| National Park | 1.436 |
| Site Of Special Scientific Interest (Gb) | 1.324 |
| Heritage Coast | 1.188 |
| Marine Nature Park | 1.153 |
| Multiple Use Management Area | 1.024 |
| Nature Reserve | 0.991 |
| Natural Park | 0.854 |
| Nature Conservation Act | 0.698 |
| National Park - Peripheral Zone | 0.624 |
| Nature Reserve Zone In National Park | 0.556 |
| National Scenic Area | 0.477 |
| Natura 2000 | 0.457 |
| Nature Park | 0.456 |
| Corsican Nature Reserve | 0.393 |
| Wetland Zone of National Importance | 0.383 |
| National Nature Reserve | 0.374 |
| Nacional Park | 0.365 |
| Marine Protected Area (OSPAR) | 0.357 |
| Area Of Outstanding Natural Beauty (Ni) | 0.352 |
| Area Of Outstanding Natural Beauty | 0.340 |
| Special Areas Of Conservation - International Importance | 0.314 |
| National Park (Category Ii) | 0.261 |
| Protected Area | 0.245 |
| National Marine Park | 0.191 |
| Nature Place | 0.154 |
| Nature Zapovednik | 0.150 |
| Others | 0.150 |
| Marine Protected Area | 0.145 |
| Area Of Special Scientific Interest (Ni) | 0.141 |
| Land Acquired By Conservatoire Du Littoral (National Seaside) | 0.133 |
| Nature Conservation Reserve | 0.133 |
| Local Nature Reserve | 0.130 |
| Nature Reserve Zone In National Marine Park | 0.126 |
| Wildlife Refugee | 0.112 |
| Significant Landscape | 0.080 |
| Regional/Provincial Nature Reserve | 0.072 |

| | |
| --- | --- |
| National Hunting And Wildlife Reserve | 0.066 |
| National Park - Core Area | 0.065 |
| Special Reserve | 0.065 |
| Nature Reserve (Parcial) | 0.063 |
| Scientific Reserve | 0.063 |
| Nature Reserve Area | 0.037 |
| Protected Landscape | 0.030 |
| Protected Wetland | 0.028 |
| No Berthing Zone/No Entry Zone Except For Fisheries | 0.025 |
| Protected Landscape (Category V Iucn) | 0.025 |
| Regional/Provincial Nature Park | 0.024 |
| Natural Heritage Area | 0.022 |
| Biotope Protection Order | 0.021 |
| Nature Conservation Area | 0.021 |
| State Nature Reserve | 0.021 |
| Managed Nature Reserve (Category Iv Iucn) | 0.014 |
| Protected Biotop | 0.012 |
| Nature Reserve (Wildlife) | 0.011 |
| Absolute Nature Reserve Zone In National Park | 0.008 |
| Regional Zakaznik | 0.007 |
| Natural Monument | 0.005 |
| Regional Nature Monument | 0.005 |
| Baltic Sea Protected Area (HELCOM) | 0.003 |
| Flemish Ecological Network (Flemish Region) | 0.003 |
| Forest Managed Biological Reserve | 0.003 |
| National Park - Integrale Reserve | 0.003 |
| Nature Monument (Category Iii Iucn) | 0.003 |
| Nature Reserve (Integral) | 0.003 |
| Regional Park | 0.003 |
| Protected Site | 0.001 |
| Site Of National Interest | 0.001 |
| Specialy Protected Area | 0.001 |
| Strict Nature Reserve | 0.001 |
| World Heritage Site (natural or mixed) | 0.001 |

Table S20. Types of protected areas (source: World Database on Protected Areas, www.protectedplanet.net) and their percentage of overlap with the binary map of *H. hippocampus.*

| Type | Protection (%) |
| --- | --- |
| Special Protection Area (Birds Directive) | 31.465 |
| Site of Community Importance (Habitats Directive) | 24.014 |
| Ramsar Site. Wetland of International Importance | 11.484 |
| World Heritage Site (natural or mixed) | 6.201 |
| National Park | 5.161 |
| Nature Conservation Act | 3.914 |
| UNESCO-MAB Biosphere Reserve | 3.472 |
| Baltic Sea Protected Area (HELCOM) | 2.678 |
| Nature Reserve | 1.863 |
| Site Of Special Scientific Interest (Gb) | 1.816 |
| Specially Protected Areas of Mediterranean Importance (Barcelona Convention) | 1.416 |
| Heritage Coast | 0.993 |
| National Scenic Area | 0.966 |
| Natural Marine Reserve And Natural Protected Marine Areas | 0.541 |
| Marine Protected Area (OSPAR) | 0.387 |
| Marine Nature Park | 0.367 |
| National Nature Reserve | 0.346 |
| International Significance Natural Marine Area | 0.321 |
| Natural Park | 0.264 |
| Protection Plan | 0.263 |
| Marine Protected Area | 0.189 |
| Area Of Outstanding Natural Beauty | 0.188 |
| Nature Conservation Area | 0.160 |
| Area Of Outstanding Natural Beauty (Ni) | 0.134 |
| Resource Management Protected Area | 0.133 |
| Natura 2000 | 0.133 |
| Nature Park | 0.105 |
| Land Acquired By Conservatoire Du Littoral (National Seaside) | 0.086 |
| Special Areas Of Conservation - International Importance | 0.084 |
| Nature Reserve Zone In National Park | 0.071 |
| Protected Area | 0.070 |
| Local Nature Reserve | 0.066 |
| National Park (Category Ii) | 0.061 |
| Corsican Nature Reserve | 0.057 |
| Nacional Park | 0.051 |
| Area Of Special Scientific Interest (Ni) | 0.045 |
| National Hunting And Wildlife Reserve | 0.041 |
| Nature Conservation Reserve | 0.034 |
| Protected Landscape | 0.027 |
| Protected By Conservation Order. Excl. Church Surroundings | 0.026 |
| Regional/Provincial Nature Reserve | 0.023 |
| Wildlife Refugee | 0.023 |
| Landscape Protection Area | 0.020 |
| National Park - Peripheral Zone | 0.020 |
| Wetland Zone of National Importance | 0.017 |

| | |
|---|---|
| Nature Reserve (Parcial) | 0.016 |
| National Marine Park | 0.015 |
| Others | 0.013 |
| Significant Landscape | 0.013 |
| Nature Reserve Zone In National Marine Park | 0.011 |
| Other | 0.011 |
| Wildlife And Plant Sanctuary | 0.011 |
| National Park - Core Area | 0.011 |
| Natural Heritage Area | 0.010 |
| Protected Wetland | 0.009 |
| Nature Place | 0.008 |
| Protected Landscape (Category V Iucn) | 0.008 |
| Regional/Provincial Nature Park | 0.006 |
| Marine Park | 0.006 |
| Nature Reserve Area | 0.006 |
| No Berthing Zone/No Entry Zone Except For Fisheries | 0.006 |
| Special Reserve | 0.005 |
| Wildlife Conservation Area | 0.005 |
| Biotope Protection Order | 0.005 |
| State Nature Reserve | 0.005 |
| Nature Reserve (Wildlife) | 0.003 |
| Managed Nature Reserve (Category Iv Iucn) | 0.003 |
| Flemish Ecological Network (Flemish Region) | 0.002 |
| Protected Biotop | 0.002 |
| Botanical Conservation Area | 0.002 |
| Natural Monument | 0.002 |
| Absolute Nature Reserve Zone In National Park | 0.002 |
| Certified Nature Reserve (Flemish Region) | 0.002 |
| Wildlife/Botanical Conservation Area | 0.001 |
| Forest Managed Biological Reserve | 0.001 |
| Habitats Or Species Management Protected Area | 0.001 |
| National Park - Integrale Reserve | 0.001 |
| Nature Monument (Category Iii Iucn) | 0.001 |
| Partial Nature Reserve | 0.001 |
| Regional Nature Reserve | 0.001 |
| Regional Park | 0.001 |
| Nature Reserve (Integral) | 0.001 |
| Protected Dunes (Flemish Region) | 0.001 |
| Regional Nature Reserve (Flemish Region) | 0.001 |
| Site Of National Interest | 0.001 |
| Specialy Protected Area | 0.001 |

Table S21. Types of protected areas (source: World Database on Protected Areas, www.protectedplanet.net) and their percentage of overlap with the binary map of *H. histrix.*

| Type | Protection (%) |
| --- | ---: |
| Marine National Park | 13.391 |
| National Park | 13.177 |
| Multiple Use Management Area | 7.710 |
| Environmental Protection Area | 7.664 |
| Ramsar Site. Wetland of International Importance | 6.731 |
| World Heritage Site (natural or mixed) | 6.228 |
| Locally Managed Marine Area | 6.002 |
| Marine Protected Area | 5.153 |
| Resource Use Reserve | 3.685 |
| Marine Nature Reserve | 3.641 |
| Coastal and Small Island Park | 2.749 |
| Marine Park | 2.462 |
| Protected Landscape and Seascape | 2.125 |
| Marine Nature Park | 2.101 |
| Marine Recreation Park | 2.050 |
| Developing Resources Protected Area | 1.900 |
| Game Reserve | 1.780 |
| Nature Reserve | 1.387 |
| Conservation Area | 1.363 |
| Nature Recreation Park | 1.290 |
| Protected Landscape | 1.090 |
| Paysage Harmonieux Prot ├®g ├® | 1.041 |
| Protected Seascape | 0.746 |
| UNESCO-MAB Biosphere Reserve | 0.679 |
| Managed Resource Protected Area | 0.632 |
| Quasi National Park | 0.544 |
| Natural Park | 0.306 |
| Marine Nature Recreation Park | 0.276 |
| Buffer Zone | 0.231 |
| Integral nature reserve | 0.205 |
| Wetland Protected Area | 0.147 |
| Marine National Reserve | 0.143 |
| Wildlife Sanctuary | 0.138 |
| National Park and ASEAN Heritage Park | 0.124 |
| District Marine Protected Areas | 0.119 |
| Forest Reserve | 0.117 |
| Marine Reserve | 0.116 |
| Protected Area | 0.115 |
| Community Nature Reserve | 0.093 |
| Resource Reserve | 0.093 |
| Reserve | 0.075 |
| Benthic Protection Area | 0.049 |
| Coastal Park | 0.048 |
| State Park | 0.048 |
| Fish Habitat Area (A) | 0.040 |
| National Nature Reserve | 0.026 |

| | |
| --- | --- |
| Special Reserve | 0.026 |
| Fishery Reserve | 0.025 |
| Prefectural Wildlife Protection Area | 0.018 |
| National Wildlife Protection Area | 0.015 |
| Locally managed protected area | 0.014 |
| Aquatic Reserve | 0.013 |
| Marine Managed Area | 0.013 |
| Coastal Reserve | 0.009 |
| Wildlife Management Area | 0.009 |
| Conservation Park | 0.005 |
| Wilderness Area | 0.005 |
| Community Conserved Area | 0.003 |
| Forest Conservation Area | 0.003 |
| Territorial Park | 0.003 |
| Undesigned | 0.003 |
| Wildlife Reserve | 0.003 |
| Fish Habitat Area (B) | 0.001 |
| Nature Conservation Area | 0.001 |
| Special Botanical Reserve | 0.001 |
| Special Management Area | 0.001 |
| Special Marine Reserve | 0.001 |

Table S22. Types of protected areas (source: World Database on Protected Areas, www.protectedplanet.net) and their percentage of overlap with the binary map of *H. ingens.*

| Type | Protection (%) |
| --- | ---: |
| Ramsar Site. Wetland of International Importance | 21.702 |
| World Heritage Site (natural or mixed) | 20.367 |
| UNESCO-MAB Biosphere Reserve | 16.400 |
| Marine Reserve | 15.754 |
| National Park | 11.056 |
| Biosphere Reserve | 7.904 |
| Marine Protected Area | 1.298 |
| Wildlife Refuge | 0.942 |
| Nature Reserve | 0.851 |
| National Natural Park | 0.779 |
| National Wildlife Refuge | 0.652 |
| Habitat/Species Management Area | 0.556 |
| Wetland | 0.507 |
| Natural Area | 0.356 |
| Fauna Production Reserve | 0.344 |
| Biological Reserve | 0.211 |
| Flora and Fauna Protection Area | 0.121 |
| Marine National Park | 0.115 |
| Absolute Natural Reserve | 0.072 |
| National Sanctuary | 0.012 |

Table S23. Types of protected areas (source: World Database on Protected Areas, www.protectedplanet.net) and their percentage of overlap with the binary map of *H. jayakari.*

| Type | Protection (%) |
| --- | ---: |
| Resource Use Reserve | 66.984 |
| National Park | 16.349 |
| Multiple Use Management Area | 11.630 |
| Reserve | 2.657 |
| Developing Resources Protected Area | 2.380 |

Table S24. Types of protected areas (source: World Database on Protected Areas, www.protectedplanet.net) and their percentage of overlap with the binary map of *H. kelloggi.*

| Type | Protection (%) |
| --- | ---: |
| Marine National Park | 16.015 |
| National Park | 13.722 |
| Locally Managed Marine Area | 12.315 |
| Marine Recreation Park | 10.427 |
| Coastal and Small Island Park | 8.908 |
| Marine Protected Area | 7.741 |
| Protected Seascape | 6.979 |
| Nature Reserve | 4.097 |
| Protected Landscape and Seascape | 3.860 |
| Quasi National Park | 3.640 |
| Ramsar Site. Wetland of International Importance | 3.307 |
| Marine Park | 2.590 |
| World Heritage Site (natural or mixed) | 1.443 |
| Cultural and Historical Site | 1.078 |
| Sanctuary | 0.822 |
| Natural Park | 0.649 |
| National Park and ASEAN Heritage Park | 0.601 |
| UNESCO-MAB Biosphere Reserve | 0.597 |
| Resource Reserve | 0.385 |
| State Park | 0.373 |
| Marine Management Area | 0.277 |
| National Wildlife Protection Area | 0.060 |
| Wildlife Sanctuary | 0.040 |
| Marine National Park and ASEAN Heritage Park | 0.016 |
| Nature Recreation Park | 0.016 |
| Protected Landscape | 0.012 |
| Forest Reserve | 0.008 |
| Wilderness Area | 0.008 |
| Wildlife Reserve | 0.008 |
| Nature Conservation Area | 0.004 |

Table S25. Types of protected areas (source: World Database on Protected Areas, www.protectedplanet.net) and their percentage of overlap with the binary map of *H. kuda.*

| Type | Protection (%) |
| --- | --- |
| Marine Protected Area | 15.960 |
| World Heritage Site (natural or mixed) | 15.212 |
| Marine Park | 9.444 |
| UNESCO-MAB Biosphere Reserve | 8.111 |
| National Park | 6.515 |
| Locally Managed Marine Area | 6.486 |
| Marine National Park | 6.021 |
| Ramsar Site. Wetland of International Importance | 5.173 |
| Environmental Protection Area | 3.772 |
| Resource Use Reserve | 3.534 |
| Marine Recreation Park | 2.067 |
| Fish Habitat Area (A) | 1.885 |
| Marine Nature Park | 1.254 |
| Protected Landscape and Seascape | 1.191 |
| Multiple Use Management Area | 1.127 |
| Marine Nature Reserve | 1.017 |
| Wildlife Sanctuary | 0.841 |
| Strict Nature Reserve | 0.669 |
| Nature Recreation Park | 0.648 |
| Paysage Harmonieux Prot├®g├® | 0.634 |
| Conservation Area | 0.615 |
| Protected Seascape | 0.533 |
| Marine Conservation Area | 0.445 |
| Sanctuary | 0.437 |
| Cultural and Historical Site | 0.433 |
| Protected Landscape | 0.432 |
| Wildlife Management Area | 0.424 |
| Protected Area | 0.395 |
| Marine Management Area | 0.313 |
| Nature Reserve | 0.289 |
| Managed Resource Protected Area | 0.281 |
| Reserve | 0.264 |
| Marine National Park and ASEAN Heritage Park | 0.262 |
| Developing Resources Protected Area | 0.262 |
| Small Island Park | 0.260 |
| Special Reserve | 0.196 |
| Fish Habitat Area (B) | 0.194 |
| Reef areas protected | 0.174 |
| Resource Reserve | 0.165 |
| District Marine Protected Areas | 0.159 |
| Natural Park | 0.153 |
| Coastal and Small Island Park | 0.145 |
| Non Hunting Area | 0.138 |
| Coastal Park | 0.135 |
| Game Reserve | 0.128 |
| Integral nature reserve | 0.108 |

| | |
|---|---|
| Buffer Zone | 0.095 |
| National Park and ASEAN Heritage Park | 0.089 |
| Special Use Forest | 0.087 |
| Wetland Protected Area | 0.080 |
| Marine Nature Recreation Park | 0.079 |
| National Parks Act Schedule 4 park or reserve | 0.076 |
| Marine National Reserve | 0.069 |
| Quasi National Park | 0.066 |
| Forest Reserve | 0.056 |
| Restricted Area | 0.052 |
| Community Nature Reserve | 0.048 |
| National Wildlife Protection Area | 0.042 |
| Marine Reserve | 0.036 |
| State Park | 0.030 |
| Community Conservation Area | 0.027 |
| Community Conserved Area | 0.026 |
| Island and Reef areas protected | 0.020 |
| Fishery Reserve | 0.017 |
| National Nature Reserve | 0.017 |
| Co-Management Area | 0.013 |
| Marine Managed Area | 0.013 |
| Zone Management Area | 0.009 |
| Locally managed protected area | 0.007 |
| Aquatic Reserve | 0.007 |
| Special Nature Reserve | 0.006 |
| Coastal Reserve | 0.005 |
| Forest Conservation Area | 0.004 |
| Wilderness Area | 0.003 |
| Reef and Giri areas protected | 0.003 |
| Wildlife Refuge | 0.003 |
| Reef and Channel areas protected | 0.002 |
| Conservation Park | 0.001 |
| Coral Reef Area | 0.001 |
| National Park (Commonwealth) | 0.001 |
| Permanent Park Preserve | 0.001 |
| Territorial Park | 0.001 |
| Undesigned | 0.001 |
| Wildlife Reserve | 0.001 |
| Marine Sanctuary | 0.001 |
| Natural Features Reserve | 0.001 |
| Nature Conservation Area | 0.001 |
| Other | 0.001 |
| Special Botanical Reserve | 0.001 |
| Special Fauna Reserve | 0.001 |
| Special Management Area | 0.001 |
| Special Marine Reserve | 0.001 |

Table S26. Types of protected areas (source: World Database on Protected Areas, www.protectedplanet.net) and their percentage of overlap with the binary map of *H. minotaur.*

| Type | Protection (%) |
| --- | ---: |
| UNESCO-MAB Biosphere Reserve | 34.993 |
| Ramsar Site. Wetland of International Importance | 28.624 |
| Marine Park | 18.375 |
| Marine National Park | 8.638 |
| National Park | 2.196 |
| National Parks Act Schedule 4 park or reserve | 2.050 |
| Australian Marine Park | 1.830 |
| Marine Reserve | 0.952 |
| Aquatic Reserve | 0.732 |
| National Park (Commonwealth) | 0.586 |
| Marine Sanctuary | 0.366 |
| Conservation Area | 0.220 |
| Scientific Reserve | 0.220 |
| Natural Features Reserve | 0.073 |
| Nature Reserve | 0.073 |
| Other | 0.073 |

Table S27. Types of protected areas (source: World Database on Protected Areas, www.protectedplanet.net) and their percentage of overlap with the binary map of *H. mohnikei.*

| Type | Protection (%) |
| --- | ---: |
| National Park | 40.448 |
| UNESCO-MAB Biosphere Reserve | 29.440 |
| Ramsar Site. Wetland of International Importance | 14.368 |
| Marine National Park | 3.333 |
| World Heritage Site (natural or mixed) | 2.607 |
| Wildlife Sanctuary | 1.948 |
| Cultural and Historical Site | 1.427 |
| Marine Nature Reserve | 1.396 |
| Marine Protected Area | 1.169 |
| Small Island Park | 0.772 |
| Wetland Protected Area - Tidal Flat | 0.629 |
| Non Hunting Area | 0.406 |
| Wetland Protected Area | 0.389 |
| National Wildlife Protection Area | 0.374 |
| Marine National Park and ASEAN Heritage Park | 0.309 |
| Nature Reserve | 0.292 |
| Special Use Forest | 0.281 |
| Prefectural Wildlife Protection Area | 0.179 |
| Locally Managed Marine Area | 0.140 |
| Wildlife Refuge | 0.039 |
| Sanctuary | 0.026 |
| Marine Park | 0.015 |
| Scenic Site | 0.006 |
| National Park and ASEAN Heritage Park | 0.004 |
| Special Island | 0.002 |

Table S28. Types of protected areas (source: World Database on Protected Areas, www.protectedplanet.net) and their percentage of overlap with the binary map of *H. patagonicus.*

| Type | Protection (%) |
| --- | ---: |
| Environmental Protection Area | 32.300 |
| Extractive Reserve | 24.399 |
| Tourist Nature Reserve | 13.989 |
| Protected Landscape | 12.427 |
| Protected Area of Managed Resources | 5.644 |
| National Park | 3.945 |
| Scientific Nature Reserve | 2.223 |
| Indigenous Area | 1.961 |
| Habitat/Species Management Area | 1.095 |
| Multiple Use Reserve | 0.798 |
| Integral Nature Reserve | 0.251 |
| Park | 0.251 |
| Sustainable Development Reserve | 0.251 |
| Protected Nature Area | 0.239 |
| Ecological Station | 0.103 |
| Wildlife Refuge | 0.068 |
| Biological Reserve | 0.057 |

Table S29. Types of protected areas (source: World Database on Protected Areas, www.protectedplanet.net) and their percentage of overlap with the binary map of *H. planifrons*.

| Type | Protection (%) |
| --- | ---: |
| World Heritage Site (natural or mixed) | 50.175 |
| Marine Park | 46.491 |
| Marine Nature Reserve | 2.325 |
| Nature Reserve | 0.899 |
| Conservation Park | 0.110 |

Table S30. Types of protected areas (source: World Database on Protected Areas, www.protectedplanet.net) and their percentage of overlap with the binary map of *H. pontohi*.

| Type | Protection (%) |
| --- | ---: |
| Locally Managed Marine Area | 29.305 |
| Marine National Park | 22.049 |
| Marine Nature Reserve | 13.663 |
| Marine Recreation Park | 7.994 |
| Nature Reserve | 6.020 |
| Nature Recreation Park | 5.669 |
| Wildlife Sanctuary | 3.893 |
| Protected Landscape and Seascape | 2.524 |
| Wildlife Management Area | 1.700 |
| Natural Park | 1.384 |
| Game Reserve | 1.303 |
| National Park | 1.074 |
| Marine Nature Recreation Park | 0.911 |
| Community Conserved Area | 0.829 |
| World Heritage Site (natural or mixed) | 0.748 |
| Ramsar Site. Wetland of International Importance | 0.377 |
| Wildlife Reserve | 0.198 |
| Protected Seascape | 0.193 |
| Marine Managed Area | 0.102 |
| Forest Conservation Area | 0.020 |
| UNESCO-MAB Biosphere Reserve | 0.020 |
| Marine Reserve | 0.010 |
| Marine Protected Area | 0.005 |
| Protected Landscape | 0.005 |
| Reserve | 0.005 |

Table S31. Types of protected areas (source: World Database on Protected Areas, www.protectedplanet.net) and their percentage of overlap with the binary map of *H. reidi*.

| Type | Protection (%) |
|---|---:|
| Ramsar Site. Wetland of International Importance | 25.304 |
| Environmental Protection Area | 19.486 |
| Marine National Park | 7.742 |
| Marine Biological Reserve | 4.987 |
| Extractive Reserve | 4.615 |
| National Park | 3.960 |
| Protected Area of Managed Resources | 3.949 |
| Marine Protected Area | 3.868 |
| Marine Mammal Sanctuary | 3.392 |
| Biosphere Reserve | 2.748 |
| National Marine Park | 2.283 |
| Wildlife Refuge | 2.199 |
| UNESCO-MAB Biosphere Reserve | 1.935 |
| National Park (PN) | 1.758 |
| World Heritage Site (natural or mixed) | 1.517 |
| Marine Reserve | 1.455 |
| National Natural Park | 1.320 |
| Park | 1.297 |
| Protected Area | 1.291 |
| Ecological Reserve | 0.805 |
| Wildlife Sanctuary | 0.664 |
| Protected Landscape | 0.573 |
| Flora and Fauna Protection Area | 0.486 |
| National Park - Buffer Zone/Area Of Adhesion | 0.403 |
| Biological Reserve | 0.295 |
| Marine Natural Monument | 0.284 |
| Marine Park | 0.232 |
| Park Way | 0.142 |
| Wetland | 0.136 |
| Ecological Station | 0.082 |
| Local Area Planning | 0.082 |
| Indigenous Area | 0.062 |
| National Wildlife Refuge | 0.057 |
| Marine Park / Marine Reserve / Wildlife Reserve | 0.048 |
| Wildlife Reserve (REFA) | 0.046 |
| National Nature Reserve | 0.044 |
| Natural Monument | 0.042 |
| Replenishment Zone | 0.042 |
| Fisheries Protected | 0.041 |
| Spawning Aggregation Site Reserves | 0.039 |
| Fauna and Flora Sanctuary | 0.036 |
| Fish Sanctuary | 0.033 |
| Wildlife Refuge (RFS) | 0.031 |
| Sustainable Development Reserve | 0.027 |
| National Park - Core Area | 0.022 |
| Landscape/Seascape | 0.021 |

| | |
|---|---|
| Natural Outstanding Element | 0.020 |
| National Recreation Area | 0.015 |
| Nature Reserve | 0.014 |
| Nassau Grouper & Species Protection | 0.012 |
| Grouper Spawning Site | 0.010 |
| Marine Conservation Area | 0.008 |
| Multiple Use Management Area | 0.008 |
| Via Panoramica | 0.008 |
| Environmental Zone | 0.007 |
| Forest Reserve | 0.005 |
| Natural Monument (MN) | 0.003 |
| Marine Conservation Area / Wildlife Reserve | 0.002 |
| Marine Reserve / Marine Conservation Area / Wildlife Reserve | 0.002 |
| Sanctuary | 0.002 |
| Biotope Protection Order | 0.001 |
| Managed Flora Reserve | 0.001 |
| No Diving Zones | 0.001 |
| Wildlife Reserve | 0.001 |

Table S32. Types of protected areas (source: World Database on Protected Areas, www.protectedplanet.net) and their percentage of overlap with the binary map of *H. sindonis.*

| Type | Protection (%) |
| --- | ---: |
| National Park | 99.234 |
| Protected Landscape and Seascape | 0.766 |

Table S33. Types of protected areas (source: World Database on Protected Areas, www.protectedplanet.net) and their percentage of overlap with the binary map of *H. spinosissimus*.

| Type | Protection (%) |
| --- | ---: |
| Marine Park | 28.230 |
| World Heritage Site (natural or mixed) | 27.620 |
| UNESCO-MAB Biosphere Reserve | 13.114 |
| Locally Managed Marine Area | 7.339 |
| Marine National Park | 6.646 |
| Marine Nature Reserve | 2.396 |
| Ramsar Site. Wetland of International Importance | 2.268 |
| Marine National Park and ASEAN Heritage Park | 1.997 |
| Marine Recreation Park | 1.737 |
| Marine Protected Area | 1.314 |
| National Park | 1.237 |
| Coastal and Small Island Park | 1.202 |
| Marine Management Area | 1.060 |
| Fish Habitat Area (A) | 1.051 |
| Wildlife Sanctuary | 0.463 |
| District Marine Protected Areas | 0.271 |
| Nature Reserve | 0.268 |
| Non Hunting Area | 0.221 |
| Managed Resource Protected Area | 0.212 |
| Wildlife Management Area | 0.212 |
| Nature Recreation Park | 0.193 |
| National Park and ASEAN Heritage Park | 0.164 |
| Protected Landscape and Seascape | 0.111 |
| Game Reserve | 0.110 |
| Fish Habitat Area (B) | 0.106 |
| Protected Seascape | 0.094 |
| Protected Landscape | 0.078 |
| Wetland Protected Area | 0.073 |
| Natural Park | 0.062 |
| State Park | 0.038 |
| Marine Nature Recreation Park | 0.037 |
| Coastal Park | 0.027 |
| Resource Reserve | 0.013 |
| Sanctuary | 0.009 |
| Coastal Reserve | 0.008 |
| Conservation Park | 0.005 |
| Quasi National Park | 0.004 |
| Undesigned | 0.002 |
| Wildlife Reserve | 0.002 |

Table S34. Types of protected areas (source: World Database on Protected Areas, www.protectedplanet.net) and their percentage of overlap with the binary map of *H. subelongatus.*

| Type | Protection (%) |
| --- | ---: |
| Marine Park | 65.185 |
| UNESCO-MAB Biosphere Reserve | 34.815 |

Table S35. Types of protected areas (source: World Database on Protected Areas, www.protectedplanet.net) and their percentage of overlap with the binary map of *H. trimaculatus*.

| Type | Protection (%) |
|---|---:|
| Locally Managed Marine Area | 46.332 |
| UNESCO-MAB Biosphere Reserve | 38.205 |
| Ramsar Site. Wetland of International Importance | 4.131 |
| Coastal and Small Island Park | 3.219 |
| Marine Management Area | 3.099 |
| Small Island Park | 1.759 |
| National Park | 1.295 |
| World Heritage Site (natural or mixed) | 0.780 |
| Coastal Park | 0.768 |
| Marine Recreation Park | 0.340 |
| District Marine Protected Areas | 0.069 |
| Marine National Park | 0.002 |

Table S36. Types of protected areas (source: World Database on Protected Areas, www.protectedplanet.net) and their percentage of overlap with the binary map of *H. tristis*.

| Type | Protection (%) |
| --- | ---: |
| Marine Park | 73.910 |
| UNESCO-MAB Biosphere Reserve | 19.993 |
| Ramsar Site. Wetland of International Importance | 5.144 |
| Fish Habitat Area (A) | 0.651 |
| Fish Habitat Area (B) | 0.234 |
| Australian Marine Park | 0.067 |

Table S37. Types of protected areas (source: World Database on Protected Areas, www.protectedplanet.net) and their percentage of overlap with the binary map of *H. whitei*.

| Type | Protection (%) |
| --- | ---: |
| World Heritage Site (natural or mixed) | 36.181 |
| Marine Park | 31.631 |
| UNESCO-MAB Biosphere Reserve | 10.956 |
| National Park | 8.231 |
| Ramsar Site. Wetland of International Importance | 6.378 |
| Fish Habitat Area (A) | 2.202 |
| Conservation Park | 1.363 |
| National Parks Act Schedule 4 park or reserve | 1.178 |
| Marine National Park | 0.448 |
| Fish Habitat Area (B) | 0.392 |
| Integral nature reserve | 0.368 |
| Nature Recreation Park | 0.214 |
| Marine Nature Reserve | 0.158 |
| Nature reserve | 0.098 |
| Marine Nature Recreation Park | 0.077 |
| Australian Marine Park | 0.026 |
| Locally managed protected area | 0.021 |
| Aquatic Reserve | 0.019 |
| National Park (Commonwealth) | 0.015 |
| Natural Features Reserve | 0.011 |
| Forest Conservation Area | 0.006 |
| Marine Sanctuary | 0.006 |
| Marine Reserve | 0.004 |
| Nature Conservation Reserve | 0.004 |
| Territorial Park | 0.004 |
| Game Reserve | 0.002 |
| Marine Recreation Park | 0.002 |
| Other | 0.002 |
| Reserve | 0.002 |
| Special Botanical Reserve | 0.002 |
| Special Marine Reserve | 0.002 |

Table S38. Types of protected areas (source: World Database on Protected Areas, www.protectedplanet.net) and their percentage of overlap with the binary map of *H. zebra.*

| Type | Protection (%) |
| --- | ---: |
| Marine Park | 46.983 |
| World Heritage Site (natural or mixed) | 45.990 |
| Ramsar Site. Wetland of International Importance | 6.778 |
| Fish Habitat Area (A) | 0.168 |
| Nature Reserve | 0.043 |
| Coastal Reserve | 0.016 |
| Fish Habitat Area (B) | 0.014 |
| Conservation Park | 0.007 |
| National Park | 0.002 |

Table S39. Types of protected areas (source: World Database on Protected Areas, www.protectedplanet.net) and their percentage of overlap with the binary map of *H. zosterae.*

| Type | Protection (%) |
| --- | ---: |
| Marine Protected Area | 56.792 |
| Ramsar Site. Wetland of International Importance | 22.596 |
| World Heritage Site (natural or mixed) | 13.314 |
| Flora and Fauna Protection Area | 3.865 |
| Biosphere Reserve | 1.169 |
| National Park | 1.049 |
| Marine Reserve | 0.956 |
| Coastal Preserve | 0.140 |
| Wildlife Sanctuary | 0.073 |
| Natural Monument | 0.026 |
| Wildlife Management Area | 0.016 |
| Audubon Society Preserve or Sanctuary | 0.005 |

Table S40. Sensitivity of the six phylogenetic associations to model specification. Values are standardized slopes (standard-deviation units) with unadjusted P-values in parentheses. Primary: Pagel’s $\lambda$ estimated by maximum likelihood. $\lambda = 0$ and $\lambda = 1$: $\lambda$ fixed at that value; where the primary estimate of $\lambda$ lay on a bound, the corresponding fixed-$\lambda$ model is identical to the primary model. Rows marked log10 $N_e$ use log10-transformed $N_e$; the last row uses heterozygosity outside ROHan-detected ROH. pGLMM: Bayesian phylogenetic mixed model, posterior mean with 95% highest posterior density interval and pMCMC; pMCMC < 0.001 indicates that none of the 2,000 retained samples crossed zero. Leave-one-out: range of standardized slopes across refits omitting one species at a time, and the number of refits with $P < 0.05$. Abbreviations: $\theta$=theta; GERP load = total GERP-based genetic load.

| Association | Primary | $\lambda = 0$ | $\lambda = 1$ | pGLMM [95% HPD] (pMCMC) | Leave-one-out: slope range; refits with $P < 0.05$ |
|---|---|---|---|---|---|
| $F_{ROH}$ ~ $\theta$ | −0.63 (0.0011) | −0.62 (0.0028) | −0.77 (0.0003) | −0.66 [−1.02, −0.27] (<0.001) | −0.72 to −0.56; 21/21 |
| GERP load ~ $\theta$ | 0.57 (0.0011) | 0.56 (0.010) | 0.57 (0.0011) | 0.57 [0.24, 0.89] (0.003) | 0.49 to 0.62; 20/20 |
| GERP load ~ $F_{ROH}$ | −0.66 (<0.001) | −0.77 (<0.001) | −0.53 (0.0004) | −0.64 [−0.96, −0.34] (<0.001) | −0.80 to −0.58; 20/20 |
| $\theta$ ~ $N_e$ | 0.51 (0.019) | 0.51 (0.019) | 0.76 (0.0016) | 0.72 [0.26, 1.18] (0.008) | 0.41 to 0.62; 20/21 |
| $F_{ROH}$ ~ $N_e$ | −0.58 (0.0057) | −0.58 (0.0057) | −0.77 (0.0046) | −0.61 [−1.05, −0.13] (0.010) | −0.67 to −0.49; 21/21 |
| GERP load ~ $N_e$ | 0.72 (0.0004) | 0.70 (0.0006) | 0.71 (0.0005) | 0.71 [0.37, 1.09] (<0.001) | 0.65 to 0.84; 20/20 |
| $\theta$ ~ log10 $N_e$ | 0.41 (0.066) | 0.41 (0.066) | 0.51 (0.011) | 0.53 [0.06, 0.98] (0.033) | 0.30 to 0.74; 2/21 |
| $F_{ROH}$ ~ log10 $N_e$ | −0.59 (0.0047) | −0.59 (0.0047) | −0.71 (0.0005) | −0.65 [−1.08, −0.23] (0.007) | −0.78 to −0.49; 21/21 |
| GERP load ~ log10 $N_e$ | 0.63 (0.0024) | 0.66 (0.0015) | 0.43 (0.015) | 0.57 [0.16, 0.99] (0.004) | 0.56 to 0.81; 20/20 |
| $F_{ROH}$ ~ $\theta$ outside ROH | −0.63 (0.0012) | −0.62 (0.0028) | −0.76 (0.0004) | −0.66 [−1.06, −0.32] (<0.001) | −0.71 to −0.55; 21/21 |

Table S41. Sensitivity of the supplementary phylogenetic associations to model specification. Values and specifications as in Appendix S2 - Table S40; Benjamini-Hochberg adjustment of the primary models covers the eight supplementary comparisons.

| Association | Primary | $\lambda = 0$ | $\lambda = 1$ | pGLMM [95% HPD] (pMCMC) | Leave-one-out: slope range; refits with $P < 0.05$ |
|---|---|---|---|---|---|
| Masked load ~ $\theta$ | 0.58 (<0.001) | 0.56 (0.0098) | 0.58 (<0.001) | 0.57 [0.23, 0.88] (0.002) | 0.49 to 0.62; 20/20 |
| Masked load ~ $F_{ROH}$ | −0.67 (<0.001) | −0.78 (<0.001) | −0.54 (<0.001) | −0.64 [−0.95, −0.33] (<0.001) | −0.80 to −0.58; 20/20 |
| Masked load ~ $N_e$ | 0.72 (<0.001) | 0.70 (<0.001) | 0.71 (<0.001) | 0.72 [0.33, 1.06] (<0.001) | 0.64 to 0.84; 20/20 |
| Realized load ~ $\theta$ | 0.14 (0.47) | 0.16 (0.51) | 0.07 (0.75) | 0.11 [−0.35, 0.54] (0.60) | 0.06 to 0.19; 0/20 |
| Realized load ~ $F_{ROH}$ | 0.00 (0.999) | −0.19 (0.43) | 0.15 (0.43) | 0.04 [−0.39, 0.49] (0.82) | −0.18 to 0.06; 0/20 |
| Realized load ~ $N_e$ | 0.22 (0.32) | 0.33 (0.16) | 0.10 (0.68) | 0.20 [−0.33, 0.69] (0.45) | 0.11 to 0.37; 0/20 |
| $F_{ROH}$>1Mb ~ $N_e$ | −0.22 (0.34) | −0.22 (0.34) | −0.72 (0.15) | −0.22 [−0.72, 0.27] (0.38) | −0.37 to −0.08; 0/21 |
| Realized load ~ $F_{ROH}$>1Mb | 0.13 (0.22) | −0.03 (0.90) | 0.15 (0.10) | 0.12 [−0.15, 0.40] (0.32) | 0.05 to 0.16; 0/20 |
| Masked load ~ log10 $N_e$ | 0.64 (0.0023) | 0.66 (0.0014) | 0.44 (0.013) | 0.57 [0.15, 0.93] (0.004) | 0.56 to 0.82; 20/20 |
| Realized load ~ log10 $N_e$ | 0.15 (0.50) | 0.34 (0.15) | −0.14 (0.48) | 0.07 [−0.46, 0.63] (0.82) | 0.00 to 0.32; 0/20 |
| $F_{ROH}$>1Mb ~ log10 $N_e$ | −0.27 (0.24) | −0.27 (0.24) | −0.90 (0.019) | −0.29 [−0.82, 0.20] (0.22) | −0.40 to −0.14; 0/21 |

Table S42. Correlations and IUCN associations of AED across the six dataset variants. rho and tau give Spearman $\rho$ and Kendall $\tau$-b between AED and ED, composite vulnerability (v), ecological vulnerability (ECO), or genetic vulnerability (GI); iucn_rho_AED, iucn_p_rho, iucn_tau_AED, and iucn_auc give the Spearman $\rho$, its P value, Kendall $\tau$, and area under the ROC curve for AED against ordinal IUCN status, with higher AED predicting threatened status (AUC < 0.5 means threatened species have lower AED). Complete = 18 species with all facets measured; Complete, sc = sister-collapsed (16 species); Min_facets 1 = 39 species with at least one measured facet; Min_facets 1, sc = 31 species after sister-collapse; Min_facets 2 = 31 species with at least two measured facets; Min_facets 2, sc = 24 species after sister-collapse. All variants scale PA over all species with a PA value (0.9–92.1%). Correlations use AED_norm for the complete set and AED_median for the extended sets.

| Dataset | n | rho_ED_AED | rho_v_AED | rho_ECO | rho_GI | tau_ED_AED | tau_v_AED | iucn_rho_AED | iucn_p_rho | iucn_tau_AED | iucn_auc |
|---|---|---|---|---|---|---|---|---|---|---|---|
| Complete | 18 | 0.847 | 0.794 | 0.419 | 0.692 | 0.678 | 0.569 | -0.413 | 0.126 | -0.349 | 0.306 |
| Complete, sc | 16 | 0.882 | 0.8 | 0.449 | 0.697 | 0.733 | 0.567 | -0.44 | 0.132 | -0.371 | 0.3 |
| Min_facets 1 | 39 | 0.859 | 0.53 | 0.16 | 0.539 | 0.66 | 0.369 | -0.313 | 0.128 | -0.261 | 0.364 |
| Min_facets 1, sc | 31 | 0.862 | 0.552 | 0.33 | 0.643 | 0.667 | 0.399 | -0.213 | 0.354 | -0.176 | 0.4 |
| Min_facets 2 | 31 | 0.853 | 0.566 | 0.171 | 0.57 | 0.65 | 0.402 | -0.403 | 0.063 | -0.336 | 0.312 |
| Min_facets 2, sc | 24 | 0.85 | 0.635 | 0.221 | 0.676 | 0.652 | 0.449 | -0.398 | 0.102 | -0.33 | 0.312 |

Table S43. Per-species AED ranks across full and sister-collapsed datasets. Ranks in the complete set (18 species), the complete set after sister-collapse (16), the extended min_facets = 1 set (39) and its sister-collapsed version (31), and the extended min_facets = 2 set (31) and its sister-collapsed version (24). Higher ranking corresponds to higher conservation priority. NA= species not in that variant (absent in the facet minimum datasets or was the lower-$v$ member of a sister pair collapsed out). Ranks are ordinal within each variant, so a species' numeric rank in one column is not directly comparable to its rank in another unless both columns have the same n. Cross-column comparisons of aggregate statistics are in Table S42.

| Species | complete | complete collapsed | Min_facets 1 | Min_facets 1 collapsed | Min_facets 2 | Min_facets 2 collapsed |
| --- | --- | --- | --- | --- | --- | --- |
| *H. abdominalis* | 1 | 1 | 3 | 3 | 2 | 2 |
| *H. pontohi* | NA | NA | 1 | 1 | 1 | 1 |
| *H. jugumus* | NA | NA | 2 | 2 | NA | NA |
| *H. trimaculatus* | 2 | 2 | 4 | 4 | 3 | 3 |
| *H. kelloggi* | 3 | 3 | 5 | 5 | 4 | 4 |
| *H. camelopardalis* | 4 | 4 | 6 | 6 | 5 | 5 |
| *H. kuda* | 5 | 5 | 12 | 12 | 11 | NA |
| *H. breviceps* | NA | NA | 8 | NA | 6 | NA |
| *H. histrix* | 6 | 6 | 13 | 13 | 12 | 12 |
| *H. jayakari* | NA | NA | 7 | 7 | 7 | 7 |
| *H. spinosissimus* | 7 | NA | 14 | NA | 14 | NA |
| *H. bargibanti* | NA | NA | 9 | 9 | 8 | 8 |
| *H. zosterae* | 8 | 7 | 18 | 18 | 16 | 16 |
| *H. barbouri* | 9 | 8 | 19 | 19 | 17 | 17 |
| *H. casscsio* | NA | NA | 11 | NA | 9 | 9 |
| *H. denise* | NA | NA | 10 | NA | 10 | NA |
| *H. reidi* | 10 | 9 | 25 | 25 | 19 | 19 |
| *H. algiricus* | 11 | NA | 27 | NA | 21 | NA |
| *H. mohnikei* | 12 | 10 | 29 | 29 | 23 | 23 |
| *H. coronatus* | NA | NA | 15 | 15 | 13 | 13 |
| *H. erectus* | 13 | 11 | 33 | 33 | 25 | 25 |
| *H. ingens* | 14 | 12 | 34 | 34 | 26 | 26 |

| | | | | | | |
|---|---|---|---|---|---|---|
| *H. guttulatus* | NA | NA | 16 | 16 | 15 | 15 |
| *H. subelongatus* | 15 | 13 | 35 | NA | 27 | NA |
| *H. capensis* | 16 | 14 | 36 | NA | 28 | 28 |
| *H. comes* | 17 | 15 | 37 | 37 | 29 | 29 |
| *H. minotaur* | NA | NA | 17 | 17 | NA | NA |
| *H. fuscus* | NA | NA | 21 | 21 | 18 | 18 |
| *H. hippocampus* | 18 | 16 | 38 | NA | 30 | NA |
| *H. angustus* | NA | NA | 26 | 26 | 20 | 20 |
| *H. sindonis* | NA | NA | 20 | 20 | NA | NA |
| *H. patagonicus* | NA | NA | 28 | 28 | 22 | 22 |
| *H. tristis* | NA | NA | 22 | 22 | NA | NA |
| *H. dahli* | NA | NA | 23 | 23 | NA | NA |
| *H. whitei* | NA | NA | 30 | 30 | 24 | 24 |
| *H. zebra* | NA | NA | 24 | 24 | NA | NA |
| *H. borboniensis* | NA | NA | 31 | 31 | NA | NA |
| *H. fisheri* | NA | NA | 39 | 39 | 31 | 31 |
| *H. plantifrons* | NA | NA | 32 | 32 | NA | NA |

Table S44. Overlap between the AED top-ten and the top-ten species of each single facet. For each dataset variant, cells give the number of species shared with the AED top-ten: ED, evolutionary distinctiveness; ECO, ecological vulnerability; GI, genetic vulnerability. Complete, 18 species with all three facets measured; Complete, sc, after sister-species collapse (16 species); min_facets = 1, 39 species with at least one measured facet; min_facets = 1, sc, 31 species after sister-collapse; min_facets = 2, 31 species with at least two measured facets; min_facets = 2, sc, 24 species after sister-collapse. Values near 10 indicate strong alignment with that facet's ranking; values near 0 indicate substantial reordering by integration.

| Dataset | n | ED_AED_shared | ECO_AED_shared | GI_AED_shared |
| --- | --- | --- | --- | --- |
| Complete | 18 | 9 | 7 | 8 |
| Complete, sc | 16 | 9 | 8 | 9 |
| Min_facets 1 | 39 | 10 | 3 | 4 |
| Min_facets 1, sc | 31 | 9 | 5 | 6 |
| Min_facets 2 | 31 | 9 | 3 | 5 |
| Min_facets 2, sc | 24 | 9 | 5 | 6 |

Table S45. Species most re-prioritised by integration of composite vulnerability and ED. For each AED dataset, the five species whose AED rank differs most from their ED rank. ECO_rho and GI_rho give each species' percentile rank for ecological and genetic vulnerability within its variant; NA indicate the facet was not available. Shift = ED rank − AED rank: positive = promoted by integration; negative = demoted. Abbreviations: ED, raw evolutionary distinctiveness; AED_median, median AED over 1,000 draws (AED_norm for complete set); ED_rank, rank by raw ED; AED_rank, rank by AED; shift; sc, after sister-species collapse.

| Dataset | Species | ED_rank | AED_rank | shift | ECO_rho | GI_rho |
|---|---|---|---|---|---|---|
| Complete | *H. reidi* | 16 | 10 | 6 | 0 | 1 |
| Complete | *H. algiricus* | 16 | 11 | 5 | 1 | 0.5 |
| Complete | *H. comes* | 12 | 17 | -5 | 0.25 | 0 |
| Complete | *H. camelopardalis* | 1 | 4 | -3 | 0.5 | 0.25 |
| Complete | *H. kuda* | 8 | 5 | 3 | 0.75 | 0.75 |
| Complete, sc | *H. reidi* | 15 | 9 | 6 | 0 | 1 |
| Complete, sc | *H. comes* | 11 | 15 | -4 | 0.25 | 0.25 |
| Complete, sc | *H. camelopardalis* | 1 | 4 | -3 | 0.5 | 0.5 |
| Complete, sc | *H. kuda* | 7 | 5 | 2 | 0.75 | 0.75 |
| Complete, sc | *H. mohnikei* | 8 | 10 | -2 | 1 | 0 |
| Min_facets 1 | *H. fisheri* | 21 | 39 | -18 | 0 | 0 |
| Min_facets 1 | *H. minotaur* | 34 | 18 | 16 | 1 | 0 |
| Min_facets 1 | *H. sindonis* | 35 | 19 | 16 | 0.75 | 0 |
| Min_facets 1 | *H. tristis* | 37 | 22 | 15 | 0.5 | 0 |
| Min_facets 1 | *H. zebra* | 38 | 24 | 14 | 0.25 | 0 |
| Min_facets 1, sc | *H. fisheri* | 17 | 31 | -14 | 0 | NA |
| Min_facets 1, sc | *H. sindonis* | 29 | 15 | 14 | 0.75 | NA |
| Min_facets 1, sc | *H. minotaur* | 27 | 14 | 13 | 1 | NA |
| Min_facets 1, sc | *H. tristis* | 30 | 18 | 12 | 0.5 | NA |

Table S46. Constant recombination rate (r = cM/Mb) used for each species in GONe analyses, estimated based on rho = 300 and each species $N_e$ obtained from PSMC analyses in (Li *et al.* 2021).

| Abbreviations | *Hippocampus* species | Years before the present (for $N_e$ estimation) | $N_e$ | r |
| --- | --- | --- | --- | --- |
| Had | *abdominalis* | 10968.99031 | 38.21273023 | 0.392539343 |
| Hag | *algiricus* | 11069.37003 | 1.815819031 | 8.260735097 |
| Hbb | *barbouri* | 10901.39562 | 1.629194897 | 9.207001586 |
| Hcc | *casscsio* | 10792.89569 | 5.916307972 | 2.535364973 |
| Hcd | *camelopardalis* | 10487.12027 | 0.941626267 | 15.92988697 |
| Hcm | *comes* | 10582.4292 | 13.08575848 | 1.146284338 |
| Hcp | *capensis* | 10072.8408 | 4.796523486 | 3.127264996 |
| Het | *erectus* | 13935.12315 | 59.47361726 | 0.252212673 |
| Hfc | *fuscus* | 11703.63094 | 6.684984726 | 2.243834596 |
| Hhc | *hippocampus* | 11262.08956 | 41.53286919 | 0.361159734 |
| Hht | *histrix* | 10439.01688 | 17.41099544 | 0.861524549 |
| Hig | *ingens* | 12183.89537 | 21.17745725 | 0.708300332 |
| Hjk | *jayakari* | 10064.03409 | 15.22970435 | 0.984917347 |
| Hkg | *kelloggi* | 10833.67928 | 1.132873603 | 13.24066512 |
| Hku | *kuda* | 10617.06358 | 1.22703801 | 12.22456018 |
| Hmh | *mohnikei* | 10103.64547 | 114.4617864 | 0.131048103 |
| Hrd | *reidi* | 10016.77857 | 1.985931817 | 7.553129403 |
| Hsl | *subelongatus* | 11250.77497 | 4.873055734 | 3.078150717 |
| Hsp | *spinosissimus* | 10067.5884 | 7.326401925 | 2.047389722 |
| Htl | *trimaculatus* | 11256.01704 | 2.731136407 | 5.492219269 |
| Hzt | *zosterae* | 12010.50866 | 35.52027943 | 0.422293975 |
