## Supplementary figures and images for "Multidimensional biodiversity assessment reveals conservation gaps in seahorses"

### Appendix S2 - Fig. S19

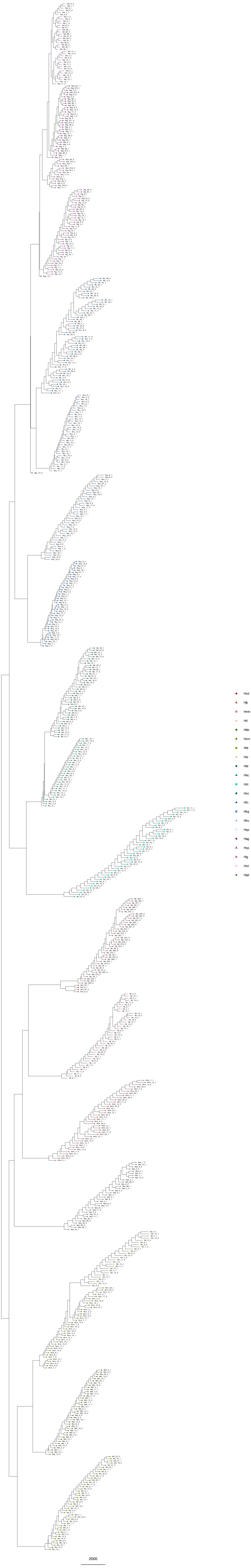

Hrd_6_0
Hrd_1_1
Hrd_8_1
Hrd_5_0
Hrd_7_1
Hrd_9_0
Hrd_7_0
Hrd_5_1
Hrd_9_1
Hrd_1_0
Hrd_8_0
Hrd_6_1
Hrd_S5_1
Hrd_S2_0
Hrd_S6_1
Hrd_S1_0
Hrd_S4_0
Hrd_S1_1
Hrd_S6_0
Hrd_S5_0
Hrd_S2_1
Hrd_S4_1
Hrd_14_1
Hrd_13_0
Hrd_2_1
Hrd_4_0
Hrd_12_1
Hrd_2_0
Hrd_11_1
Hrd_3_0
Hrd_10_0
Hrd_4_1
Hrd_14_0
Hrd_12_0
Hrd_3_1
Hrd_10_1
Hrd_13_1
Hrd_11_0
Hag_S11_1
Hag_S10_1
Hag_5_0
Hag_S12_0
Hag_3_0
Hag_2_0
Hag_S8_1
Hag_S4_0
Hag_S6_1
Hag_S3_1
Hag_6_0
Hag_12_0
Hag_11_0
Hag_8_1
Hag_1_0
Hag_S5_0
Hag_S11_0
Hag_S10_0
Hag_S6_0
Hag_4_1
Hag_6_1
Hag_11_1
Hag_12_1
Hag_S8_0
Hag_2_1
Hag_S4_1
Hag_5_1
Hag_4_0
Hag_3_1
Hag_S5_1
Hag_S12_1
Hag_S3_0
Hag_1_1
Hag_8_0
Hcp_S4_0
Hcp_S14_0
Hcp_S19_1
Hcp_S5_1
Hcp_S19_0
Hcp_S14_1
Hcp_S4_1
Hcp_11_0
Hcp_6_1
Hcp_S18_1
Hcp_S5_0
Hcp_6_0
Hcp_S18_0
Hcp_11_1
Hig_S2_0
Hig_S1_1
Hig_8_1
Hig_5_1
Hig_22_0
Hig_14_0
Hig_12_0
Hig_S2_1
Hig_S1_0
Hig_20_0
Hig_19_0
Hig_22_1
Hig_19_1
Hig_14_1
Hig_12_1
Hig_8_0
Hig_4_1
Hig_11_0
Hig_5_0
Hig_9_1
Hig_6_1
Hig_3_0
Hig_13_1
Hig_4_0
Hig_1_0
Hig_13_0
Hig_3_1
Hig_11_1
Hig_9_0
Hig_6_0
Hig_20_1
Hig_18_1
Hig_1_1
Hig_7_0
Hig_18_0
Hig_17_1
Hig_7_1
Hig_16_0
Hig_17_0
Hig_16_1
Hag_10_1
Hfc_48_0
Hfc_3_0
Hfc_49_1
Hfc_62_1
Hfc_15_1
Hfc_39_0
Hfc_47_1
Hfc_70_0
Hfc_62_0
Hfc_56_0
Hfc_70_1
Hfc_48_1
Hfc_3_1
Hfc_49_0
Hfc_15_0
Hfc_71_1
Hfc_23_1
Hfc_S4_1
Hcc_7_1
Hfc_36_1
Hfc_S8_1
Hfc_5_1
Hfc_23_0
Hfc_47_0
Hcc_8_0
Hfc_38_1
Hfc_35_0
Hfc_71_0
Hcc_7_0
Hcc_15_0
Hcc_8_1
Hfc_56_1
Hfc_39_1
Hfc_S4_0
Hfc_36_0
Hcc_2_0
Hfc_S8_0
Hfc_44_1
Hcc_2_1
Hcc_15_1
Hcc_9_1
Hcc_11_0
Hfc_5_0
Hfc_38_0
Hfc_44_0
Hcc_10_1
Hfc_2_0
Hcc_9_0
Hcc_6_0
Hfc_35_1
Hcc_10_0
Hfc_2_1
Hcc_11_1
Hcc_6_1
Hku_6_1
Hku_2_0
Hku_18_1
Hku_6_0
Hku_2_1
Hku_7_0
Hku_8_1
Hku_18_0
Hku_7_1
Hku_8_0
Hku_1_0
Hku_15_1
Hku_14_1
Hku_13_1
Hku_10_0
Hku_15_0
Hku_14_0
Hku_13_0
Hku_4_1
Hku_1_1
Hku_20_1
Hku_4_0
Hku_10_1
Hku_20_0
Hku_17_1
Hku_9_1
Hku_16_1
Hku_19_1
Hku_19_0
Hku_17_0
Hku_9_0
Hku_16_0
Hku_3_1
Hku_11_0
Hku_3_0
Hku_11_1
Hag_10_0
Hsp_8_1
Hsp_8_0
Hsp_2_1
Hsp_13_0
Hsp_20_0
Hsp_18_1
Hsp_13_1
Hsp_2_0
Hsp_20_1
Hsp_18_0
Hsp_9_1
Hsp_17_1
Hsp_5_1
Hsp_9_0
Hsp_17_0
Hsp_11_0
Hsp_3_1
Hsp_5_0
Hsp_11_1
Hsp_15_1
Hsp_3_0
Hsp_10_0
Hsp_14_1
Hsp_12_1
Hsp_7_0
Hsp_15_0
Hsp_14_0
Hsp_10_1
Hsp_12_0
Hsp_7_1
Hsp_4_0
Hsp_1_1
Hsp_6_0
Hsp_4_1
Hsp_1_0
Hsp_6_1
Hsp_16_1
Hsp_19_1
Hsp_19_0
Hsp_16_0
Hkg_6_0
Hkg_18_0
Hkg_21_0
Hkg_6_1
Hkg_18_1
Hkg_21_1
Hkg_9_1
Hkg_17_0
Hkg_9_0
Hkg_14_0
Hkg_17_1
Hkg_2_0
Hkg_14_1
Hkg_2_1
Hkg_3_0
Hkg_1_1
Hkg_3_1
Hkg_5_1
Hkg_13_1
Hkg_8_0
Hkg_5_0
Hkg_1_0
Hkg_13_0
Hkg_8_1
Hkg_15_1
Hkg_12_0
Hkg_11_1
Hkg_15_0
Hkg_12_1
Hkg_4_1
Hkg_10_0
Hkg_16_0
Hkg_20_1
Hkg_4_0
Hkg_16_1
Hkg_11_0
Hkg_20_0
Hkg_10_1
Hkg_7_1
Hkg_7_0
Het_20_1
Het_20_0
Het_12_1
Het_15_0
Het_12_0
Het_14_0
Het_14_1
Het_15_1
Het_S2_0
Het_17_1
Het_S2_1
Het_17_0
Het_S1_1
Het_S1_0
Het_19_1
Het_18_0
Het_19_0
Het_8_0
Het_2_1
Het_8_1
Het_1_0
Het_2_0
Het_1_1
Het_6_1
Het_4_0
Het_18_1
Het_6_0
Het_16_1
Het_16_0
Het_3_0
Het_9_1
Het_3_1
Het_7_0
Het_4_1
Het_9_0
Het_13_1
Het_7_1
Het_13_0
Het_11_1
Het_10_0
Het_11_0
Het_10_1
Hhc_19_1
Hhc_19_0
Hhc_7_0
Hhc_7_1
Hhc_12_1
Hhc_18_1
Hhc_12_0
Hhc_18_0
Hhc_2_1
Hhc_4_1
Hhc_2_0
Hhc_1_0
Hhc_4_0
Hhc_1_1
Hhc_8_1
Hhc_3_0
Hhc_8_0
Hhc_20_1
Hhc_3_1
Hhc_15_1
Hhc_20_0
Hhc_11_0
Hhc_15_0
Hhc_11_1
Hhc_13_0
Hhc_13_1
Hhc_16_0
Hhc_16_1
Hhc_6_1
Hhc_6_0
Hhc_5_0
Hhc_5_1
Hzt_11_1
Hzt_11_0
Hzt_14_1
Hzt_16_1
Hzt_14_0
Hzt_2_0
Hzt_5_0
Hzt_1_0
Hzt_3_0
Hzt_6_0
Hzt_5_1
Hzt_2_1
Hzt_1_1
Hzt_19_0
Hzt_16_0
Hzt_7_0
Hzt_19_1
Hzt_10_1
Hzt_6_1
Hzt_3_1
Hzt_7_1
Hzt_9_1
Hzt_20_1
Hzt_12_0
Hzt_9_0
Hzt_10_0
Hzt_20_0
Hzt_4_0
Hzt_12_1
Hzt_13_0
Hzt_4_1
Hzt_8_0
Hzt_13_1
Hzt_18_1
Hzt_8_1
Hzt_18_0
Hzt_15_0
Hzt_S2_1
Hzt_15_1
Hzt_S2_0
Hzt_S1_1
Hzt_S1_0
Hjk_S32_1
Hjk_S24_1
Hjk_S11_1
Hjk_S31_1
Hjk_S36_1
Hjk_S22_0
Hjk_S19_1
Hjk_S32_0
Hjk_S24_0
Hjk_S11_0
Hjk_S31_0
Hjk_S22_1
Hjk_S36_0
Hjk_S21_0
Hjk_S12_1
Hjk_S18_0
Hjk_S10_1
Hjk_S21_1
Hjk_S19_0
Hjk_S12_0
Hjk_S18_1
Hjk_S10_0
Hjk_S15_1
Hjk_S4_0
Hjk_S28_0
Hjk_S13_1
Hjk_S4_1
Hjk_S15_0
Hjk_S28_1
Hjk_S23_1
Hjk_S13_0
Hjk_S7_1
Hjk_S3_0
Hjk_S7_0
Hjk_S23_0
Hjk_S16_0
Hjk_S3_1
Hjk_S16_1
Hjk_S20_1
Hjk_S20_0
Hcd_S7_1
Hcd_8_1
Hcd_S7_0
Hcd_8_0
Htl_5_0
Htl_15_1
Htl_5_1
Htl_15_0
Htl_17_0
Htl_2_0
Htl_8_1
Htl_2_1
Htl_17_1
Htl_13_1
Htl_13_0
Htl_12_0
Htl_18_0
Htl_12_1
Htl_10_0
Htl_18_1
Htl_10_1
Htl_8_0
Htl_3_0
Htl_14_0
Htl_4_1
Htl_3_1
Htl_24_1
Htl_24_0
Htl_14_1
Htl_20_1
Htl_4_0
Htl_20_0
Htl_19_0
Htl_1_1
Htl_19_1
Htl_9_0
Htl_1_0
Htl_7_0
Htl_9_1
Htl_7_1
Htl_11_0
Htl_11_1
Htl_6_0
Htl_6_1
Hmh_7_1
Hmh_13_1
Hmh_13_0
Hmh_23_0
Hmh_7_0
Hmh_23_1
Hmh_30_1
Hmh_11_1
Hmh_30_0
Hmh_22_0
Hmh_11_0
Hmh_15_0
Hmh_24_0
Hmh_22_1
Hmh_24_1
Hmh_15_1
Hmh_25_0
Hmh_3_0
Hmh_17_1
Hmh_8_0
Hmh_29_0
Hmh_3_1
Hmh_25_1
Hmh_8_1
Hmh_17_0
Hmh_29_1
Hmh_12_1
Hmh_19_1
Hmh_12_0
Hmh_14_1
Hmh_1_1
Hmh_19_0
Hmh_14_0
Hmh_1_0
Hmh_10_1
Hmh_5_0
Hmh_10_0
Hmh_5_1
Had_1_0
Had_10_1
Had_9_0
Had_3_0
Had_9_1
Had_3_1
Had_1_1
Had_10_0
Had_4_1
Had_S6_0
Had_6_0
Had_S6_1
Had_4_0
Had_5_0
Had_6_1
Had_7_1
Had_5_1
Had_8_1
Had_2_1
Had_8_0
Had_7_0
Had_S1_1
Had_11_0
Had_2_0
Had_S1_0
Had_11_1
Had_S3_1
Had_S2_0
Had_S4_0
Had_S3_0
Had_S2_1
Had_S4_1
Hsl_9_1
Hsl_12_1
Hsl_7_1
Hsl_12_0
Hsl_3_0
Hsl_8_1
Hsl_9_0
Hsl_7_0
Hsl_3_1
Hsl_5_1
Hsl_8_0
Hsl_13_0
Hsl_5_0
Hsl_11_0
Hsl_4_0
Hsl_13_1
Hsl_11_1
Hsl_10_1
Hsl_4_1
Hsl_10_0
Hsl_1_1
Hsl_14_1
Hsl_6_1
Hsl_1_0
Hsl_14_0
Hsl_6_0
Hcm_20_1
Hcm_20_0
Hcm_17_1
Hcm_2_1
Hcm_17_0
Hcm_2_0
Hcm_18_0
Hcm_19_1
Hcm_19_0
Hcm_18_1
Hcm_3_1
Hcm_5_0
Hcm_5_1
Hcm_3_0
Hcm_13_1
Hcm_7_1
Hcm_13_0
Hcm_7_0
Hcm_10_0
Hcm_4_1
Hcm_16_0
Hcm_4_0
Hcm_10_1
Hcm_15_1
Hcm_11_0
Hcm_16_1
Hcm_15_0
Hcm_11_1
Hcm_14_0
Hcm_12_0
Hcm_9_1
Hcm_8_1
Hcm_1_0
Hcm_14_1
Hcm_12_1
Hcm_9_0
Hcm_8_0
Hcm_1_1
Hbb_5_1
Hbb_5_0
Hbb_20_0
Hbb_19_0
Hbb_16_1
Hbb_20_1
Hbb_19_1
Hbb_16_0
Hbb_4_1
Hbb_17_1
Hbb_4_0
Hbb_17_0
Hbb_11_0
Hbb_7_1
Hbb_14_0
Hbb_7_0
Hbb_11_1
Hbb_10_1
Hbb_6_1
Hbb_14_1
Hbb_10_0
Hbb_9_0
Hbb_6_0
Hbb_18_1
Hbb_13_0
Hbb_8_0
Hbb_9_1
Hbb_18_0
Hbb_13_1
Hbb_8_1
Hbb_3_0
Hbb_3_1
Hbb_15_1
Hbb_2_1
Hbb_1_0
Hbb_15_0
Hbb_2_0
Hbb_1_1
Hbb_12_1
Hbb_12_0
Hht_22_0
Hht_18_1
Hht_21_1
Hht_18_0
Hht_21_0
Hht_22_1
Hht_11_1
Hht_6_1
Hht_20_0
Hht_11_0
Hht_6_0
Hht_20_1
Hht_10_1
Hht_17_0
Hht_5_1
Hht_14_0
Hht_8_1
Hht_17_1
Hht_10_0
Hht_5_0
Hht_14_1
Hht_8_0
Hht_9_1
Hht_16_1
Hht_15_1
Hht_4_0
Hht_2_1
Hht_7_1
Hht_16_0
Hht_9_0
Hht_15_0
Hht_1_1
Hht_7_0
Hht_3_1
Hht_1_0
Hht_4_1
Hht_2_0
Hht_12_0
Hht_19_0
Hht_3_0
Hht_12_1
Hht_19_1
Hht_13_0
Hht_13_1
2000
Hcd
Hjk
Hmh
Htl
Hbb
Hcm
Hht
Hsl
Het
Hhc
Hzt
Hcc
Hfc
Hkg
Hku
Hsp
Hag
Hcp
Hig
Hrd
Had
