## Appendix S3 for "Multidimensional biodiversity assessment reveals conservation gaps in seahorses"


### Appendix S3 - *Hippocampus algiricus* and *H. tristis* modelling procedure and results

#### *H. algiricus*

We obtained a total of 79 unique occurrences for *H. algiricus* (Table S1).

Table S1. Occurrences of *H. algiricus* used in the species distribution models.

| Species | Longitude | Latitude |
| --- | --- | --- |
| *Hippocampus algiricus* | -16.992 | 14.3812 |
| *Hippocampus algiricus* | -16.98 | 11.1 |
| *Hippocampus algiricus* | -16.44 | 10.64 |
| *Hippocampus algiricus* | 0.0257 | 5.5964 |
| *Hippocampus algiricus* | -16.5947 | 14.0193 |
| *Hippocampus algiricus* | -16.7607 | 13.9502 |
| *Hippocampus algiricus* | -16.5927 | 14.019 |
| *Hippocampus algiricus* | -16.6369 | 13.9863 |
| *Hippocampus algiricus* | -16.5224 | 13.8619 |
| *Hippocampus algiricus* | -16.6254 | 13.7988 |
| *Hippocampus algiricus* | -16.7855 | 20.4142 |
| *Hippocampus algiricus* | -15.9333 | 11.0897 |
| *Hippocampus algiricus* | -13.6717 | 28.9068 |
| *Hippocampus algiricus* | 6.719 | 0.4291 |
| *Hippocampus algiricus* | 6.4708 | 0.3922 |
| *Hippocampus algiricus* | 7.3347 | 1.6003 |
| *Hippocampus algiricus* | 10.2 | -3.0333 |
| *Hippocampus algiricus* | 10.6167 | -3.45 |
| *Hippocampus algiricus* | 8.9044 | -1.0682 |
| *Hippocampus algiricus* | 11.6167 | -4.5333 |
| *Hippocampus algiricus* | 11.9 | -4.9333 |

| | | |
| --- | ---: | ---: |
| *Hippocampus algiricus* | 11.05 | -3.9667 |
| *Hippocampus algiricus* | 9.7181 | 2.4833 |
| *Hippocampus algiricus* | 9.6833 | 1.8167 |
| *Hippocampus algiricus* | 8.8514 | 4.2 |
| *Hippocampus algiricus* | 9.8 | 3.15 |
| *Hippocampus algiricus* | 9.25 | 0.4167 |
| *Hippocampus algiricus* | 9.2333 | -0.2333 |
| *Hippocampus algiricus* | 9.2847 | 1.1847 |
| *Hippocampus algiricus* | -10.15 | 5.9333 |
| *Hippocampus algiricus* | -9.7347 | 5.05 |
| *Hippocampus algiricus* | -11.3667 | 6.7 |
| *Hippocampus algiricus* | -10.8181 | 6.3 |
| *Hippocampus algiricus* | -8.4167 | 4.6 |
| *Hippocampus algiricus* | -6.5667 | 4.7181 |
| *Hippocampus algiricus* | -9 | 4.9333 |
| *Hippocampus algiricus* | -15.5833 | 10.2 |
| *Hippocampus algiricus* | 12.0833 | -5.8 |
| *Hippocampus algiricus* | -16.25 | 10.5333 |
| *Hippocampus algiricus* | -12.6347 | 7.3667 |
| *Hippocampus algiricus* | -14.6833 | 10.0833 |
| *Hippocampus algiricus* | -14.2167 | 9.6 |
| *Hippocampus algiricus* | -3.3667 | 5.1 |
| *Hippocampus algiricus* | -2.7333 | 4.95 |
| *Hippocampus algiricus* | -4.0833 | 5.2167 |
| *Hippocampus algiricus* | -1.7 | 4.9 |
| *Hippocampus algiricus* | -0.4167 | 5.3833 |
| *Hippocampus algiricus* | -2.1333 | 4.7333 |
| *Hippocampus algiricus* | -7.0167 | 4.5167 |
| *Hippocampus algiricus* | -7.8 | 4.3 |
| *Hippocampus algiricus* | 6.0347 | 4.15 |
| *Hippocampus algiricus* | 5.1347 | 5.0333 |
| *Hippocampus algiricus* | 5.4667 | 4.0667 |
| *Hippocampus algiricus* | 8.2333 | 4.4 |
| *Hippocampus algiricus* | 6.0833 | 4.2333 |
| *Hippocampus algiricus* | 7.55 | 4.3 |
| *Hippocampus algiricus* | 2.2 | 6.3 |
| *Hippocampus algiricus* | 2.9 | 6.35 |
| *Hippocampus algiricus* | 1.5167 | 6.0167 |
| *Hippocampus algiricus* | 4.2833 | 6.3167 |
| *Hippocampus algiricus* | 4.8014 | 5.9347 |
| *Hippocampus algiricus* | 3.6167 | 6.4 |
| *Hippocampus algiricus* | -13.8 | 8.95 |
| *Hippocampus algiricus* | -13.85 | 7.9681 |
| *Hippocampus algiricus* | -13.2833 | 7.5847 |
| *Hippocampus algiricus* | -17.0833 | 12.0167 |

| | | |
|---|---:|---:|
| *Hippocampus algiricus* | -16.0667 | 11.75 |
| *Hippocampus algiricus* | -16.7333 | 10.9833 |
| *Hippocampus algiricus* | -4.65 | 5.1333 |
| *Hippocampus algiricus* | -5.3 | 5.0833 |
| *Hippocampus algiricus* | -11.9514 | 7.1167 |
| *Hippocampus algiricus* | -5.9681 | 4.95 |
| *Hippocampus algiricus* | 0.2167 | 5.0667 |
| *Hippocampus algiricus* | 1.0174 | 5.845 |
| *Hippocampus algiricus* | 9.2167 | -1.9333 |
| *Hippocampus algiricus* | 9.4333 | 3.7167 |
| *Hippocampus algiricus* | 8.6833 | -0.6847 |
| *Hippocampus algiricus* | 9.6833 | -2.5333 |
| *Hippocampus algiricus* | -1.0667 | 5.1 |

The environmental predictors that were most important to explain the potential distribution of *H. algiricus* were the mean of surface salinity (54.1% of contribution) and the bathimetry (14.4% of contribution). Highly suitable areas for *H. algiricus* are characterized by surface salinity $< 33$ psu and bathimetry closet o 0 m. The models identified areas of potential geographic distribution for *H. algiricus* in the West coast of Central Africa (from Senagal to Angola) and in the area included between Mozambique and Madagascar (Figs. S1 and S2).

Maxent models showed high levels of predictive performance as can be seen from Area Under Curve (AUC, mean $0.938 \pm$ SD 0.089).

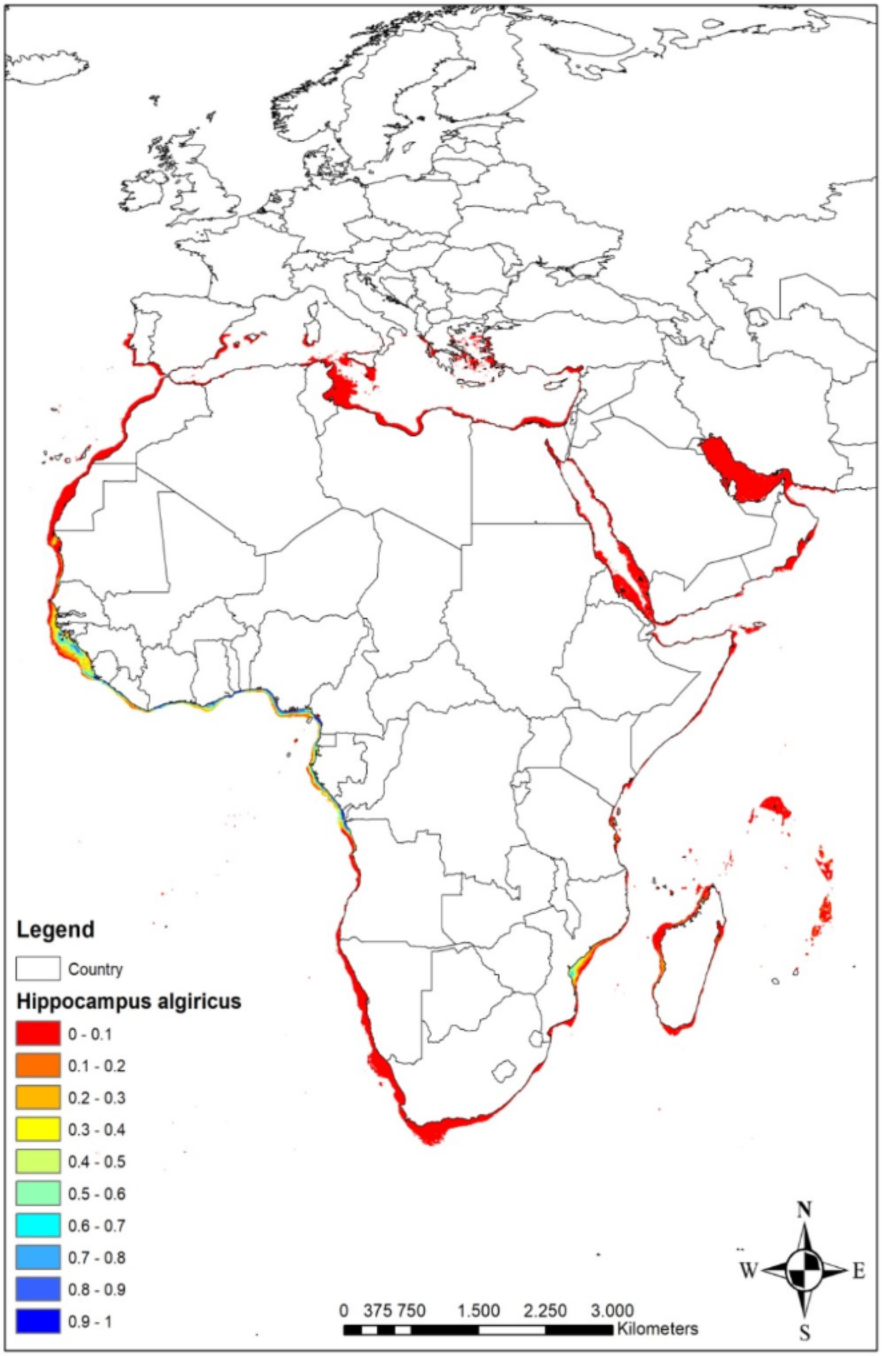


Fig. S1. Continuous map of *H. algiricus*’ suitable areas.

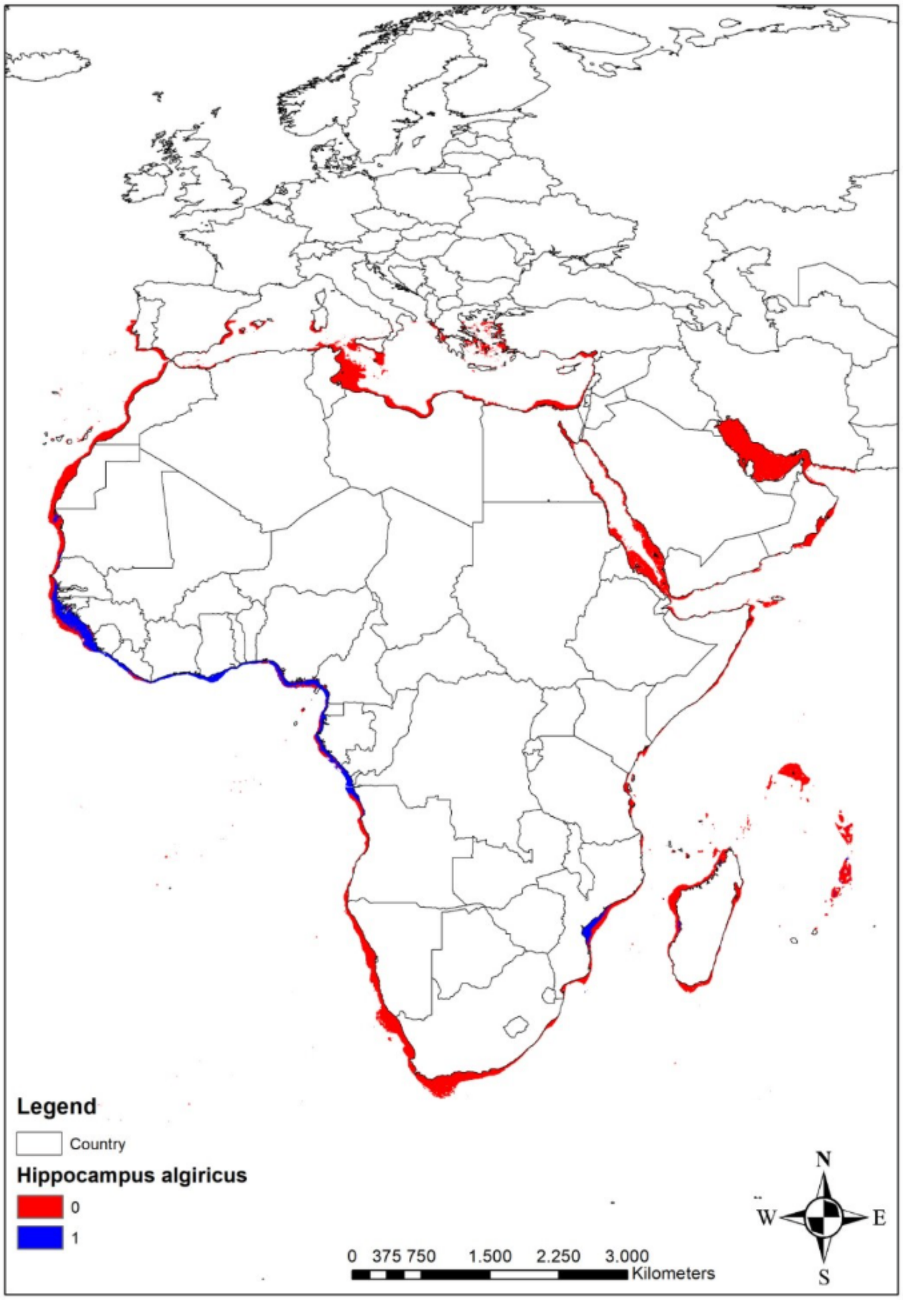


Fig. S2. Binary map of *H. algiricus*' suitable areas. 0 = absence; 1 = presence.

#### ***H. tristis***

We obtained a total of 21 unique occurrences for *H. tristis* (Table S2.2).

Table S2. Occurrences of *H. tristis* used in the species distribution models.

| Species | Longitude | Latitude |
| --- | --- | --- |
| *Hippocampus tristis* | 153.27 | -26.741 |
| *Hippocampus tristis* | 153.3 | -26.613 |
| *Hippocampus tristis* | 153.44 | -24.906 |
| *Hippocampus tristis* | 153.37 | -26.499 |
| *Hippocampus tristis* | 153.499 | -26.37 |
| *Hippocampus tristis* | 153.499 | -27.94 |
| *Hippocampus tristis* | 153.417 | -29.3 |
| *Hippocampus tristis* | 153.383 | -29.38 |
| *Hippocampus tristis* | 153.667 | -28.4 |
| *Hippocampus tristis* | 153.667 | -28.4 |
| *Hippocampus tristis* | 153.85 | -28.45 |
| *Hippocampus tristis* | 153.4 | -29.817 |
| *Hippocampus tristis* | 153.45 | -29.683 |
| *Hippocampus tristis* | 153.39 | -29.36 |
| *Hippocampus tristis* | 153.66 | -28.36 |
| *Hippocampus tristis* | 153.25 | -26.66 |
| *Hippocampus tristis* | 153.45 | -28.083 |
| *Hippocampus tristis* | 153.51 | -27.48 |
| *Hippocampus tristis* | 159.08 | -27.483 |
| *Hippocampus tristis* | 137.92 | -35.17 |
| *Hippocampus tristis* | 159.08 | -31.56 |

According to our results. the environmental predictors that were most important to explain *H. tristis* potential distribution were the mean of surface salinity (58.5% of contribution) and the range of surface chlorophyll (28.7% of contribution). Highly suitable areas for *H. tristis*are characterized by surface salinity and chlorophyll included between 22 – 24 psu and 0 – 1 mg/m3. *H. tristis* mainly occurred in the East coast of the Asutralia from Queensland to Victoria (Figs. S3 and S4).

The species distribution model generated for *H. tristis* achieved excellent levels of predictive performance. as indicated by the AUC mean 0.989 ± SD 0.051.

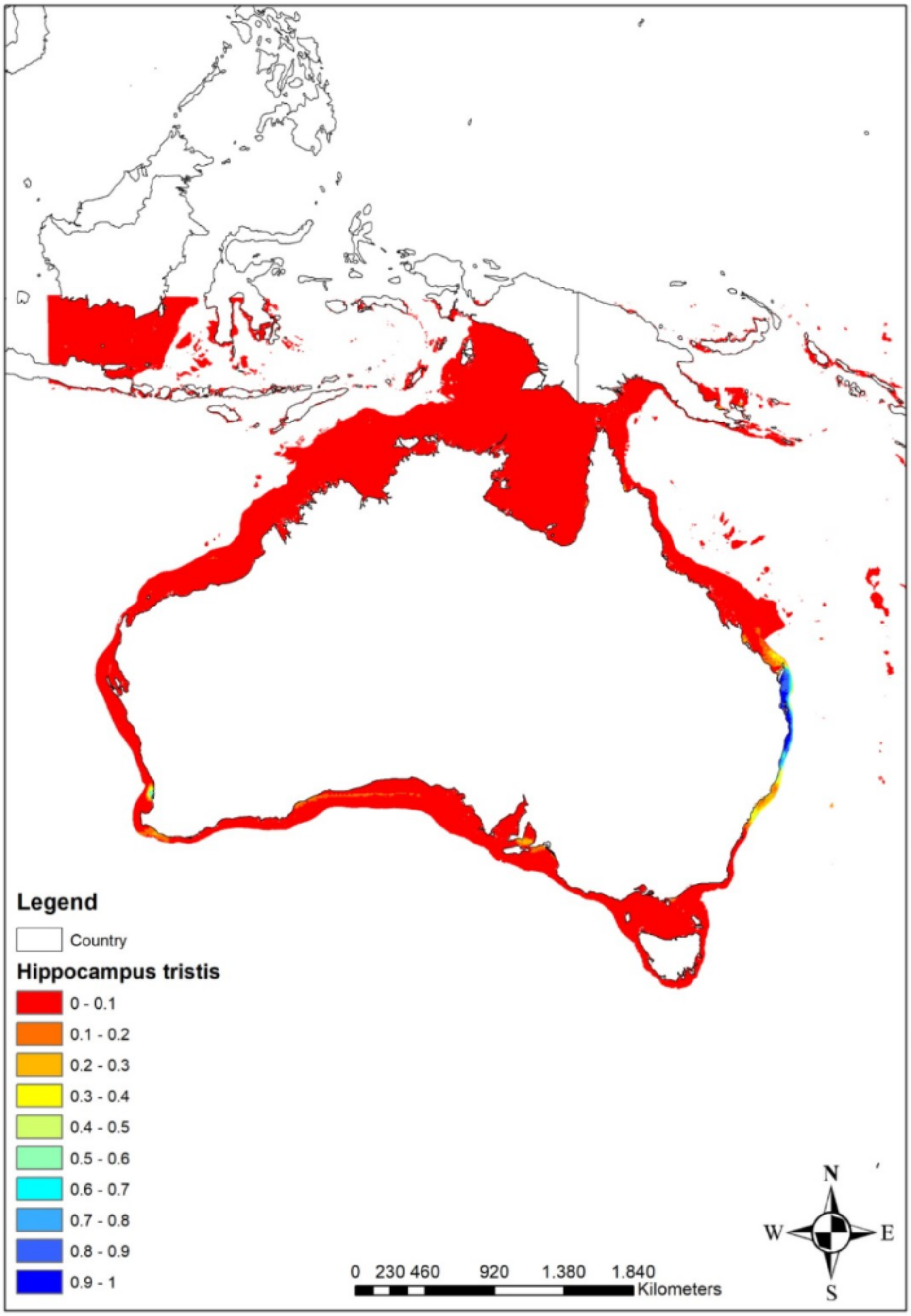


Fig. S3. Continuous map of *H. tristis*’ suitable areas.

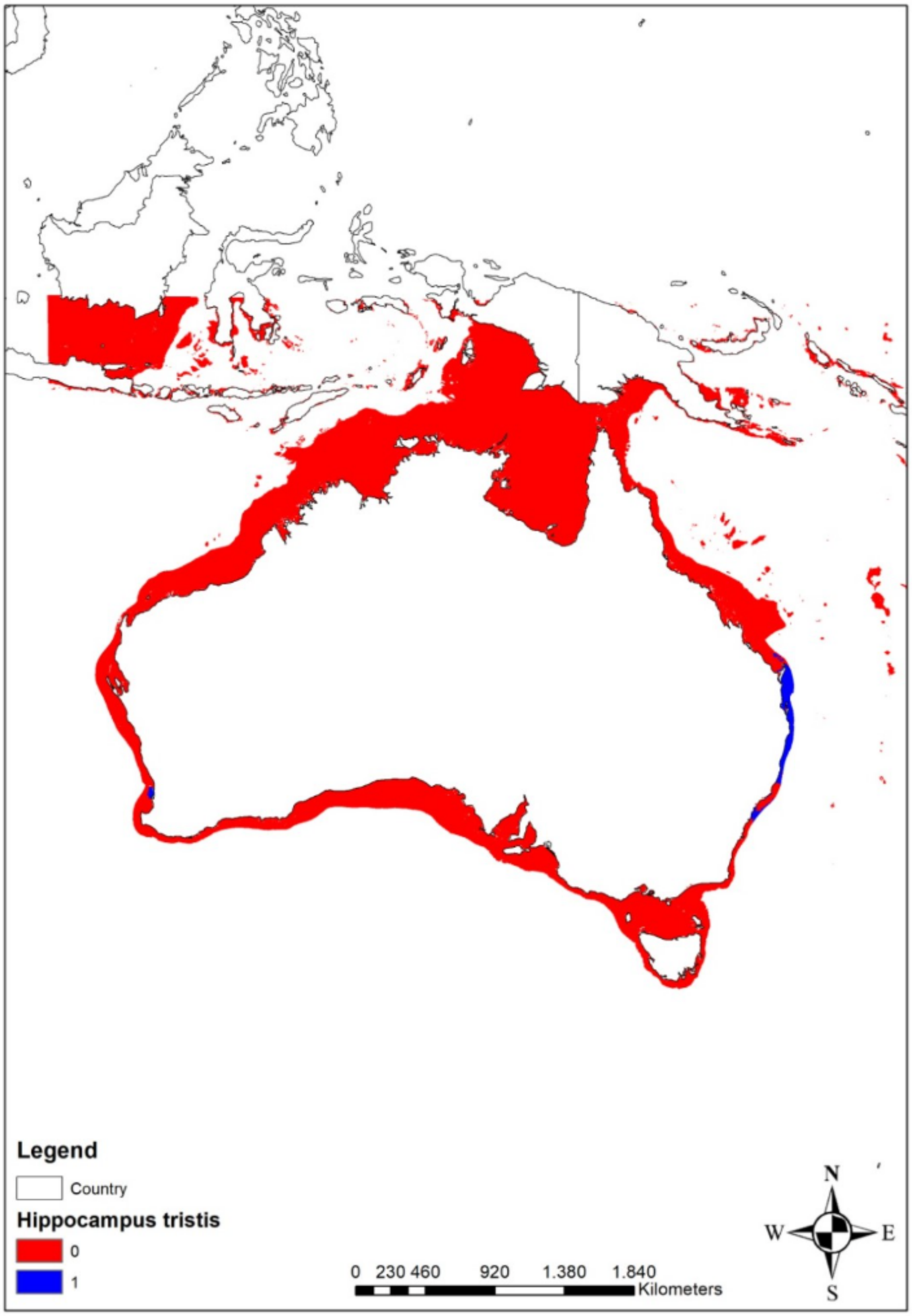


Fig. S4. Binary map of *H. tristis*’ suitable areas.
