## Appendix S4 for "Multidimensional biodiversity assessment reveals conservation gaps in seahorses"


### Appendix S4 - Percentages of PA category coverage across integrated indices classes

#### Table S1. Protected area type *versus* Species Richness Index class — 0.0-0.1

| Designation | Total cell | Percentage on the area covered by protected areas |
| --- | --- | --- |
| World Heritage Site (natural or mixed) | 89342 | 14.237836993643 |
| Ramsar Site, Wetland of International Importance | 74817 | 11.9230848912425 |
| Special Protection Area (Birds Directive) | 72278 | 11.5184614428436 |
| Marine Park | 57245 | 9.12275277810093 |
| Site of Community Importance (Habitats Directive) | 55712 | 8.87844882126926 |
| National Park | 36531 | 5.82170113960704 |
| Marine Protected Area | 32869 | 5.23811269217223 |
| UNESCO-MAB Biosphere Reserve | 31886 | 5.08145855677398 |
| Environmental Protection Area | 21246 | 3.38583292031675 |
| Marine National Park | 17704 | 2.8213680702856 |
| Locally Managed Marine Area | 14708 | 2.34391558844106 |
| Nature Conservation Act | 9080 | 1.44701887020974 |
| Baltic Sea Protected Area (HELCOM) | 6545 | 1.04303287505757 |
| Specially Protected Areas of Mediterranean Importance (Barcelona Convention) | 6047 | 0.96366994583241 |
| Nature Reserve | 5593 | 0.891319002321924 |
| Multiple Use Management Area | 5497 | 0.876020124399001 |
| Marine Biological Reserve | 5474 | 0.872354768229968 |
| Marine Recreation Park | 3831 | 0.61052084711162 |
| Extractive Reserve | 3697 | 0.589166163344207 |
| Site Of Special Scientific Interest (Gb) | 3435 | 0.547412975679565 |
| Resource Use Reserve | 3434 | 0.547253612367868 |
| Marine Reserve | 3409 | 0.54326952957544 |
| Fish Habitat Area (A) | 3307 | 0.527014471782335 |
| International Significance Natural Marine Area | 3113 | 0.496097989313096 |
| Wildlife Sanctuary | 2833 | 0.451476262037906 |
| Marine Mammal Sanctuary | 2817 | 0.448926449050752 |
| Biosphere Reserve | 2734 | 0.435699294179893 |
| Protected Area of Managed Resources | 2719 | 0.433308844504436 |
| Marine Nature Reserve | 2697 | 0.4298028516471 |
| National Scenic Area | 2001 | 0.318885986705913 |

| | | |
|---|---|---|
| Flora and Fauna Protection Area | 1988 | 0.31681426365385 |
| Protected Landscape | 1954 | 0.311395911056148 |
| National Marine Park | 1927 | 0.307093101640326 |
| Protected Area | 1652 | 0.263268190923622 |
| Heritage Coast | 1525 | 0.243029050338089 |
| National Natural Park | 1439 | 0.229323805532138 |
| Protected Seascape | 1410 | 0.224702269492922 |
| Wildlife Refuge | 1325 | 0.211156387998668 |
| National Park (PN) | 1237 | 0.197132416569322 |
| Tourist Nature Reserve | 1229 | 0.195857510075745 |
| National Biosphere Zapovednik | 1219 | 0.194263876958774 |
| Quasi National Park | 1211 | 0.192988970465197 |
| Developing Resources Protected Area | 1152 | 0.183586535075068 |
| Marine Nature Park | 1138 | 0.181355448711309 |
| Park | 1123 | 0.178964999035852 |
| State Zakaznik | 1100 | 0.175299642866819 |
| Game Reserve | 1065 | 0.16972192695742 |
| Strict Nature Reserve | 997 | 0.158885221762016 |
| Nature Recreation Park | 986 | 0.157132225333348 |
| Multiple Sustainable Use Reserve | 797 | 0.127012559422595 |
| Protection Plan | 688 | 0.10964195844761 |
| Marine Protected Area (OSPAR) | 675 | 0.107570235395548 |
| Marine Conservation Area | 661 | 0.105339149031788 |
| Natural Park | 650 | 0.10358615260312 |
| Natural Marine Reserve And Natural Protected Marine Areas | 614 | 0.0978490733820241 |
| Conservation Park | 584 | 0.0930681740311109 |
| National Nature Reserve | 569 | 0.0906777243556543 |
| Nature reserve | 561 | 0.0894028178620774 |
| Fish Habitat Area (B) | 543 | 0.0865342782515295 |
| Ecological Reserve | 538 | 0.085737461693044 |
| Reserve | 528 | 0.0841438285760729 |
| Sanctuary | 508 | 0.0809565623421307 |
| Protected Landscape and Seascape | 479 | 0.0763350263029146 |
| 5(1)(g) Reserve | 461 | 0.0734664866923666 |
| National Park - Peripheral Zone | 425 | 0.0677294074712708 |
| Wildlife Management Area | 396 | 0.0631078714320547 |
| Coastal and Small Island Park | 394 | 0.0627891448086604 |
| Nature Conservation Area | 377 | 0.0600799685098096 |
| Resource Management Protected Area | 325 | 0.05179307630156 |
| Special Reserve | 307 | 0.0489245366910121 |
| Wetland Zone of National Importance | 295 | 0.0470121769506468 |
| Marine Natural Monument | 290 | 0.0462153603921612 |
| Marine Community Protected Area | 285 | 0.0454185438336757 |
| Marine Management Area | 263 | 0.0419125509763393 |
| Small Island Park | 260 | 0.041434461041248 |
| Reef areas protected | 251 | 0.040000191235974 |
| Nature Reserve Zone In National Park | 249 | 0.0396814646125798 |
| Wetland Protected Area - Tidal Flat | 229 | 0.0364941983786377 |

| | | |
|---|---|---|
| Paysage Harmonieux Protégé | 227 | 0.0361754717552435 |
| Wildlife Refuge (RFS) | 224 | 0.0356973818201521 |
| Wetland | 223 | 0.035538018508455 |
| Conservation Area | 205 | 0.0326694788979071 |
| Area Of Outstanding Natural Beauty | 200 | 0.0318726623394215 |
| Biological Reserve | 194 | 0.0309164824692389 |
| Scientific Nature Reserve | 194 | 0.0309164824692389 |
| Habitat/Species Management Area | 190 | 0.0302790292224505 |
| Park Way | 187 | 0.0298009392873591 |
| Indigenous Area | 170 | 0.0270917629885083 |
| National Wildlife Refuge | 169 | 0.0269323996768112 |
| Nature Park | 162 | 0.0258168564949314 |
| Corsican Nature Reserve | 159 | 0.0253387665598401 |
| Nacional Park | 154 | 0.0245419500013546 |
| Coastal Park | 148 | 0.0235857701311719 |
| State Park | 134 | 0.0213546837674124 |
| Community Conserved Area | 125 | 0.0199204139621385 |
| Land Acquired By Conservatoire Du Littoral (National Seaside And Lakeside Conservancy) | 119 | 0.0189642340919558 |
| Nature Zapovednik | 116 | 0.0184861441568645 |
| Zone de pêche réservée | 112 | 0.0178486909100761 |
| Resource Reserve | 110 | 0.0175299642866819 |
| Managed Resource Protected Area | 104 | 0.0165737844164992 |
| Nature Place | 98 | 0.0156176045463166 |
| National Wildlife Protection Area | 98 | 0.0156176045463166 |
| Others | 82 | 0.0130677915591628 |
| Restricted Area | 78 | 0.0124303383123744 |
| National Parks Act Schedule 4 park or reserve | 75 | 0.0119522483772831 |
| Multiple Use Reserve | 70 | 0.0111554318187975 |
| Nature Reserve Zone In National Marine Park | 69 | 0.0109960685071004 |
| National Park - Buffer Zone/Area Of Adhesion | 69 | 0.0109960685071004 |
| District Marine Protected Areas | 66 | 0.0105179785720091 |
| Local Area Planning | 66 | 0.0105179785720091 |
| Ecological Station | 65 | 0.010358615260312 |
| Protected By Conservation Order, Excl. Church Surroundings | 63 | 0.0100398886369178 |
| Natural Area | 61 | 0.00972116201352357 |
| Local Nature Reserve | 60 | 0.00956179870182646 |
| Area Of Outstanding Natural Beauty (Ni) | 60 | 0.00956179870182646 |
| Fauna Production Reserve | 57 | 0.00908370876673514 |
| Scientific Reserve | 52 | 0.0082868922082496 |
| National Hunting And Wildlife Reserve | 51 | 0.00812752889655249 |
| Landscape Protection Area | 50 | 0.00796816558485539 |
| Marine Nature Recreation Park | 48 | 0.00764943896146117 |
| National Park (Category Ii) | 48 | 0.00764943896146117 |

| | | |
|---|---|---|
| Natura 2000 | 41 | 0.00653389577958142 |
| Community Conservation Area | 39 | 0.0062151691561872 |
| Benthic Protection Area | 38 | 0.00605580584449009 |
| Wildlife Reserve | 38 | 0.00605580584449009 |
| Australian Marine Park | 37 | 0.00589644253279299 |
| Natural Outstanding Element | 33 | 0.00525898928600455 |
| Special Areas Of Conservation - International Importance | 33 | 0.00525898928600455 |
| Buffer Zone | 30 | 0.00478089935091323 |
| Significant Landscape | 30 | 0.00478089935091323 |
| Wildlife Refugee | 30 | 0.00478089935091323 |
| Wildlife And Plant Sanctuary | 28 | 0.00446217272751902 |
| Other | 27 | 0.00430280941582191 |
| Island and Reef areas protected | 24 | 0.00382471948073058 |
| Spawning Aggregation Site Reserves | 24 | 0.00382471948073058 |
| Marine Park / Marine Reserve / Wildlife Reserve | 23 | 0.00366535616903348 |
| National Park - Core Area | 23 | 0.00366535616903348 |
| Integral Nature Reserve | 22 | 0.00350599285733637 |
| Heritage Preserve | 21 | 0.00334662954563926 |
| Protected Nature Area | 21 | 0.00334662954563926 |
| Co-Management Area | 20 | 0.00318726623394215 |
| Forest Reserve | 19 | 0.00302790292224505 |
| Integral nature reserve | 18 | 0.00286853961054794 |
| Nature Conservation Reserve | 17 | 0.00270917629885083 |
| Landscape/Seascape | 16 | 0.00254981298715372 |
| Managed Flora Reserve | 15 | 0.00239044967545662 |
| Nature Reserve Area | 14 | 0.00223108636375951 |
| Zone Management Area | 13 | 0.0020717230520624 |
| Wildlife Conservation Area | 13 | 0.0020717230520624 |
| Wildlife Reserve (REFA) | 13 | 0.0020717230520624 |
| Absolute Natural Reserve | 12 | 0.00191235974036529 |
| Marine National Park and ASEAN Heritage Park | 11 | 0.00175299642866819 |
| Wetland Protected Area | 11 | 0.00175299642866819 |
| Nature Reserve (Parcial) | 10 | 0.00159363311697108 |
| Private Conservation | 10 | 0.00159363311697108 |
| Fish Sanctuary | 10 | 0.00159363311697108 |
| Managed Resource Use Area | 10 | 0.00159363311697108 |
| Nassau Grouper & Species Protection | 9 | 0.00143426980527397 |
| Special Nature Reserve | 9 | 0.00143426980527397 |
| Natural Heritage Area | 8 | 0.00127490649357686 |
| Natural Monument | 8 | 0.00127490649357686 |
| Replenishment Zone | 8 | 0.00127490649357686 |
| Sustainable Development Reserve | 8 | 0.00127490649357686 |
| Marine National Reserve | 7 | 0.00111554318187975 |
| Biotope Protection Order | 7 | 0.00111554318187975 |
| Private Conservation Land | 7 | 0.00111554318187975 |
| Fishery Reserve | 6 | 0.000956179870182646 |
| Natural Monument (MN) | 6 | 0.000956179870182646 |
| §3 Protected Habitats (All Lakes, | 6 | 0.000956179870182646 |

| | | |
| --- | --- | --- |
| Bogs, Streams, Heaths And Meadows Etc.) | | |
| Fauna and Flora Sanctuary | 6 | 0.000956179870182646 |
| Botanical Conservation Area | 5 | 0.000796816558485539 |
| National Recreation Area | 5 | 0.000796816558485539 |
| No Berthing Zone/No Entry Zone Except For Fisheries | 5 | 0.000796816558485539 |
| State Nature Reserve | 5 | 0.000796816558485539 |
| Grouper Spawning Site | 4 | 0.000637453246788431 |
| Reef and Giri areas protected | 4 | 0.000637453246788431 |
| Certified Nature Reserve (Flemish Region) | 4 | 0.000637453246788431 |
| Ecological Area | 4 | 0.000637453246788431 |
| Flemish Ecological Network (Flemish Region) | 4 | 0.000637453246788431 |
| Historic Site | 4 | 0.000637453246788431 |
| Managed Nature Reserve (Category Iv Iucn) | 4 | 0.000637453246788431 |
| Regional Nature Monument | 4 | 0.000637453246788431 |
| Regional Zakaznik | 4 | 0.000637453246788431 |
| Reef and Channel areas protected | 3 | 0.000478089935091323 |
| Conservation Covenant | 3 | 0.000478089935091323 |
| Fisheries Protected | 3 | 0.000478089935091323 |
| Protected Biotop | 3 | 0.000478089935091323 |
| Regional/Provincial Nature Park | 3 | 0.000478089935091323 |
| Scenic Reserve | 3 | 0.000478089935091323 |
| Scenic Site | 3 | 0.000478089935091323 |
| Wildlife/Botanical Conservation Area | 3 | 0.000478089935091323 |
| Coral Reef Area | 2 | 0.000318726623394216 |
| Marine Conservation Area / Wildlife Reserve | 2 | 0.000318726623394216 |
| Marine Reserve / Marine Conservation Area / Wildlife Reserve | 2 | 0.000318726623394216 |
| Area Of Special Scientific Interest (Ni) | 2 | 0.000318726623394216 |
| Forest Conservation Area | 2 | 0.000318726623394216 |
| Habitats Or Species Management Protected Area | 2 | 0.000318726623394216 |
| Partial Nature Reserve | 2 | 0.000318726623394216 |
| Permanent Park Preserve | 2 | 0.000318726623394216 |
| Regional Nature Reserve | 2 | 0.000318726623394216 |
| Special Island | 2 | 0.000318726623394216 |
| National Sanctuary | 2 | 0.000318726623394216 |
| Marine Managed Area | 1 | 0.000159363311697108 |
| Absolute Nature Reserve Zone In National Park | 1 | 0.000159363311697108 |
| Coastal Preserve | 1 | 0.000159363311697108 |
| Nature Recreation Area | 1 | 0.000159363311697108 |
| Nature Reserve (Integral) | 1 | 0.000159363311697108 |
| Protected Dunes (Flemish Region) | 1 | 0.000159363311697108 |
| Protected Site | 1 | 0.000159363311697108 |
| Regional Nature Reserve (Flemish Region) | 1 | 0.000159363311697108 |

| | | |
|---|---|---|
| Regional/Provincial Nature Reserve | 1 | 0.000159363311697108 |
| Private Other or Unknown | 1 | 0.000159363311697108 |
| Via Panoramica | 1 | 0.000159363311697108 |
| Bird Reserve | 1 | 0.000159363311697108 |
| Prefectural Wildlife Protection Area | 1 | 0.000159363311697108 |
| Special Fauna Reserve | 1 | 0.000159363311697108 |

**Table S2. Protected area type *versus* Species Richness Index class — 0.1-0.2**

| Designation | Total cell | Percentage on the area covered by protected areas |
| --- | --- | --- |
| World Heritage Site (natural or mixed) | 23185 | 13.2188102215583 |
| Marine Park | 18841 | 10.7421006419832 |
| Ramsar Site, Wetland of International Importance | 15962 | 9.10065338609074 |
| Special Protection Area (Birds Directive) | 12852 | 7.32750265117393 |
| Marine Protected Area | 10952 | 6.24422728257523 |
| National Park | 10493 | 5.98253075931902 |
| UNESCO-MAB Biosphere Reserve | 9210 | 5.25103481304948 |
| Site of Community Importance (Habitats Directive) | 8079 | 4.60620089626783 |
| Locally Managed Marine Area | 5564 | 3.17228639520166 |
| Marine National Park | 5134 | 2.92712407493985 |
| Specially Protected Areas of Mediterranean Importance (Barcelona Convention) | 3449 | 1.96642986647206 |
| Protected Area of Managed Resources | 3124 | 1.7811327639486 |
| Environmental Protection Area | 2372 | 1.35238377595585 |
| Resource Use Reserve | 2314 | 1.31931536996705 |
| Wildlife Refuge | 2064 | 1.17677913725669 |
| Marine Nature Park | 2063 | 1.17620899232585 |
| Fish Habitat Area (A) | 1931 | 1.10094986145478 |
| Marine Recreation Park | 1904 | 1.08555594832206 |
| Marine Nature Reserve | 1890 | 1.07757391929028 |
| Multiple Use Management Area | 1639 | 0.934467541649087 |
| Biosphere Reserve | 1521 | 0.8671904398098 |
| Marine National Park and ASEAN Heritage Park | 1435 | 0.818157975757438 |
| Extractive Reserve | 1389 | 0.791931308938732 |
| Quasi National Park | 1356 | 0.773116526220965 |
| Natural Marine Reserve And Natural Protected Marine Areas | 1273 | 0.725794496961128 |
| Nature Reserve | 1054 | 0.600932757106857 |
| Site Of Special Scientific Interest (Gb) | 1008 | 0.574706090288151 |
| National Park (PN) | 998 | 0.569004640979737 |
| Marine Mammal Sanctuary | 983 | 0.560452467017116 |
| Marine Reserve | 928 | 0.529094495820838 |
| Heritage Coast | 901 | 0.513700582688119 |
| International Significance Natural Marine Area | 784 | 0.446993625779673 |
| Wildlife Sanctuary | 781 | 0.445283190987149 |
| National Marine Park | 776 | 0.442432466332942 |
| Paysage Harmonieux Protégé | 761 | 0.43388029237032 |
| Protected Landscape | 663 | 0.378006089147861 |
| Protected Landscape and Seascape | 661 | 0.376865799286179 |
| Protection Plan | 644 | 0.367173335461874 |

| | | |
|---|---|---|
| Marine Management Area | 607 | 0.346077973020742 |
| Protected Area | 574 | 0.327263190302975 |
| Ecological Reserve | 566 | 0.322702030856244 |
| Nature Conservation Act | 499 | 0.284502320489869 |
| Wildlife Management Area | 494 | 0.281651595835662 |
| Natural Park | 489 | 0.278800871181454 |
| Flora and Fauna Protection Area | 484 | 0.275950146527247 |
| Nature Recreation Park | 481 | 0.274239711734723 |
| Conservation Area | 475 | 0.270818842149674 |
| Coastal and Small Island Park | 467 | 0.266257682702943 |
| National Park - Buffer Zone/Area Of Adhesion | 384 | 0.218935653443105 |
| Developing Resources Protected Area | 376 | 0.214374493996374 |
| Multiple Sustainable Use Reserve | 365 | 0.208102899757118 |
| National Scenic Area | 361 | 0.205822320033753 |
| National Nature Reserve | 348 | 0.198410435932814 |
| Park | 342 | 0.194989566347766 |
| National Parks Act Schedule 4 park or reserve | 328 | 0.187007537315986 |
| Natura 2000 | 313 | 0.178455363353364 |
| Game Reserve | 287 | 0.163631595151488 |
| Marine Protected Area (OSPAR) | 271 | 0.154509276258025 |
| Area Of Outstanding Natural Beauty (Ni) | 267 | 0.152228696534659 |
| Area Of Outstanding Natural Beauty | 257 | 0.146527247226245 |
| Small Island Park | 249 | 0.141966087779514 |
| Nature Park | 221 | 0.126002029715954 |
| Protected Seascape | 220 | 0.125431884785112 |
| Managed Resource Protected Area | 208 | 0.118590145615015 |
| Special Areas Of Conservation - International Importance | 204 | 0.11630956589165 |
| Fish Habitat Area (B) | 189 | 0.107757391929028 |
| Biological Reserve | 176 | 0.10034550782809 |
| Nature Reserve Zone In National Park | 173 | 0.0986350730355656 |
| National Natural Park | 169 | 0.0963544933122 |
| Conservation Park | 151 | 0.0860918845570544 |
| National Park (Category Ii) | 150 | 0.085521739626213 |
| National Wildlife Protection Area | 150 | 0.085521739626213 |
| Coastal Park | 147 | 0.0838113048336887 |
| Corsican Nature Reserve | 138 | 0.078680000456116 |
| Nacional Park | 124 | 0.0706979714243361 |
| Marine Biological Reserve | 118 | 0.0672771018392875 |
| Resource Reserve | 115 | 0.0655666670467633 |
| Area Of Special Scientific Interest (Ni) | 106 | 0.0604353626691905 |
| District Marine Protected Areas | 98 | 0.0558742032224592 |
| Local Nature Reserve | 98 | 0.0558742032224592 |
| Land Acquired By Conservatoire Du Littoral (National Seaside And Lakeside Conservancy) | 94 | 0.0535936234990935 |
| Historic Site | 90 | 0.0513130437757278 |
| Nature Conservation Reserve | 84 | 0.0478921741906793 |

| | | |
|---|---|---|
| Marine Nature Recreation Park | 80 | 0.0456115944673136 |
| Community Nature Reserve | 72 | 0.0410504350205822 |
| Reserve | 67 | 0.0381997103663751 |
| State Park | 62 | 0.035348985712168 |
| Regional/Provincial Nature Reserve | 55 | 0.0313579711962781 |
| Wildlife Refugee | 55 | 0.0313579711962781 |
| Park Way | 54 | 0.0307878262654367 |
| National Park - Core Area | 51 | 0.0290773914729124 |
| Wetland Protected Area | 50 | 0.028507246542071 |
| National Hunting And Wildlife Reserve | 50 | 0.028507246542071 |
| National Park - Peripheral Zone | 49 | 0.0279371016112296 |
| Indigenous Area | 48 | 0.0273669566803881 |
| Fisheries Protected | 44 | 0.0250863769570225 |
| Marine National Reserve | 43 | 0.0245162320261811 |
| Natural Monument | 39 | 0.0222356523028154 |
| Replenishment Zone | 39 | 0.0222356523028154 |
| Wildlife Reserve (REFA) | 38 | 0.021665507371974 |
| Nature Reserve (Parcial) | 37 | 0.0210953624411325 |
| Integral nature reserve | 36 | 0.0205252175102911 |
| Fauna and Flora Sanctuary | 34 | 0.0193849276486083 |
| Ecological Station | 33 | 0.0188147827177669 |
| Special Reserve | 33 | 0.0188147827177669 |
| Wildlife Refuge (RFS) | 33 | 0.0188147827177669 |
| Marine Park / Marine Reserve / Wildlife Reserve | 31 | 0.017674492856084 |
| Others | 31 | 0.017674492856084 |
| Significant Landscape | 31 | 0.017674492856084 |
| Nature Reserve Zone In National Marine Park | 28 | 0.0159640580635598 |
| Natural Features Reserve | 28 | 0.0159640580635598 |
| Coastal Preserve | 27 | 0.0153939131327183 |
| Forest Reserve | 27 | 0.0153939131327183 |
| Fish Sanctuary | 27 | 0.0153939131327183 |
| Marine Natural Monument | 26 | 0.0148237682018769 |
| Local Area Planning | 26 | 0.0148237682018769 |
| Nature reserve | 23 | 0.0131133334093527 |
| Sanctuary | 23 | 0.0131133334093527 |
| Prefectural Wildlife Protection Area | 22 | 0.0125431884785112 |
| Sustainable Development Reserve | 22 | 0.0125431884785112 |
| Nature Place | 21 | 0.0119730435476698 |
| Protected Wetland | 20 | 0.0114028986168284 |
| 5(1)(g) Reserve | 19 | 0.010832753685987 |
| Fishery Reserve | 19 | 0.010832753685987 |
| Wetland Protected Area - Tidal Flat | 19 | 0.010832753685987 |
| Wetland Zone of National Importance | 19 | 0.010832753685987 |
| Protected Landscape (Category V Iucn) | 19 | 0.010832753685987 |
| Spawning Aggregation Site Reserves | 18 | 0.0102626087551456 |
| National Park and ASEAN Heritage | 18 | 0.0102626087551456 |

| | | |
| --- | --- | --- |
| Park | | |
| Natural Heritage Area | 17 | 0.00969246382430414 |
| Buffer Zone | 17 | 0.00969246382430414 |
| Community Conserved Area | 16 | 0.00912231889346272 |
| Cultural and Historical Site | 16 | 0.00912231889346272 |
| Nature Conservation Area | 16 | 0.00912231889346272 |
| Regional/Provincial Nature Park | 15 | 0.0085521739626213 |
| Nature Reserve Area | 14 | 0.00798202903177988 |
| No Berthing Zone/No Entry Zone Except For Fisheries | 14 | 0.00798202903177988 |
| National Recreation Area | 12 | 0.00684173917009704 |
| Wetland | 12 | 0.00684173917009704 |
| Biotope Protection Order | 11 | 0.00627159423925562 |
| State Nature Reserve | 11 | 0.00627159423925562 |
| Marine Conservation Area | 9 | 0.00513130437757278 |
| Marine Managed Area | 9 | 0.00513130437757278 |
| Reef areas protected | 8 | 0.00456115944673136 |
| Environmental Zone | 8 | 0.00456115944673136 |
| Landscape/Seascape | 8 | 0.00456115944673136 |
| Via Panoramica | 8 | 0.00456115944673136 |
| Nature Reserve (Wildlife) | 8 | 0.00456115944673136 |
| Grouper Spawning Site | 7 | 0.00399101451588994 |
| Managed Nature Reserve (Category Iv Iucn) | 7 | 0.00399101451588994 |
| Protected Biotop | 6 | 0.00342086958504852 |
| Island and Reef areas protected | 5 | 0.0028507246542071 |
| Absolute Nature Reserve Zone In National Park | 4 | 0.00228057972336568 |
| Nassau Grouper & Species Protection | 4 | 0.00228057972336568 |
| Australian Marine Park | 3 | 0.00171043479252426 |
| Marine Sanctuary | 3 | 0.00171043479252426 |
| Natural Monument (MN) | 3 | 0.00171043479252426 |
| Regional Park | 3 | 0.00171043479252426 |
| National Wildlife Refuge | 3 | 0.00171043479252426 |
| Wildlife Reserve | 3 | 0.00171043479252426 |
| Baltic Sea Protected Area (HELCOM) | 2 | 0.00114028986168284 |
| Flemish Ecological Network (Flemish Region) | 2 | 0.00114028986168284 |
| Forest Managed Biological Reserve | 2 | 0.00114028986168284 |
| National Park - Integrale Reserve | 2 | 0.00114028986168284 |
| Nature Monument (Category Iii Iucn) | 2 | 0.00114028986168284 |
| Nature Reserve (Integral) | 2 | 0.00114028986168284 |
| Conservation Covenant | 1 | 0.00057014493084142 |
| Forest Conservation Area | 1 | 0.00057014493084142 |
| No Diving Zones | 1 | 0.00057014493084142 |
| Non Hunting Area | 1 | 0.00057014493084142 |
| Site Of National Interest | 1 | 0.00057014493084142 |
| Special Management Area | 1 | 0.00057014493084142 |
| Specialy Protected Area | 1 | 0.00057014493084142 |
| Wilderness Area | 1 | 0.00057014493084142 |
| Zone Management Area | 1 | 0.00057014493084142 |

| | | |
| --- | --- | --- |
| Audubon Society Preserve or Sanctuary | 1 | 0.00057014493084142 |
| Managed Flora Reserve | 1 | 0.00057014493084142 |

**Table S3. Protected area type *versus* Species Richness Index class — 0.2-0.3**

| Designation | Total cell | Percentage on the area covered by protected areas |
| --- | --- | --- |
| World Heritage Site (natural or mixed) | 8681 | 14.4635121626125 |
| Marine Park | 7358 | 12.2592469176941 |
| National Park | 5663 | 9.43518827057648 |
| Environmental Protection Area | 5574 | 9.2869043652116 |
| UNESCO-MAB Biosphere Reserve | 4286 | 7.14095301566145 |
| Ramsar Site, Wetland of International Importance | 3912 | 6.51782739086971 |
| Locally Managed Marine Area | 3785 | 6.30623125624792 |
| Marine National Park | 3502 | 5.83472175941353 |
| Marine Protected Area | 2973 | 4.95334888370543 |
| Resource Use Reserve | 2270 | 3.78207264245252 |
| Marine Nature Reserve | 1240 | 2.06597800733089 |
| Marine Recreation Park | 1051 | 1.75108297234255 |
| Quasi National Park | 1030 | 1.71609463512163 |
| Fish Habitat Area (A) | 864 | 1.43952015994668 |
| Coastal and Small Island Park | 671 | 1.11796067977341 |
| Protected Landscape and Seascape | 507 | 0.844718427190936 |
| Conservation Area | 502 | 0.836387870709763 |
| Wildlife Sanctuary | 490 | 0.816394535154948 |
| Extractive Reserve | 448 | 0.746417860713096 |
| Nature Reserve | 416 | 0.693102299233589 |
| Marine Management Area | 379 | 0.631456181272909 |
| Cultural and Historical Site | 375 | 0.624791736087971 |
| Flora and Fauna Protection Area | 335 | 0.558147284238587 |
| Multiple Use Management Area | 265 | 0.441519493502166 |
| Marine National Park and ASEAN Heritage Park | 243 | 0.404865044985005 |
| Protected Seascape | 242 | 0.40319893368877 |
| Small Island Park | 240 | 0.399866711096301 |
| Marine Reserve | 214 | 0.356547817394202 |
| Multiple Sustainable Use Reserve | 209 | 0.348217260913029 |
| Nature Recreation Park | 206 | 0.343218927024325 |
| National Parks Act Schedule 4 park or reserve | 200 | 0.333222259246918 |
| Biosphere Reserve | 195 | 0.324891702765745 |
| Managed Resource Protected Area | 194 | 0.32322559146951 |
| Sanctuary | 166 | 0.276574475174942 |
| Integral nature reserve | 141 | 0.234921692769077 |
| Buffer Zone | 132 | 0.219926691102966 |
| Special Use Forest | 130 | 0.216594468510496 |
| Protected Landscape | 78 | 0.129956681106298 |
| District Marine Protected Areas | 77 | 0.128290569810063 |
| Prefectural Wildlife Protection Area | 77 | 0.128290569810063 |
| Developing Resources Protected Area | 66 | 0.109963345551483 |
| Forest Reserve | 63 | 0.104965011662779 |
| Marine National Reserve | 61 | 0.10163278907031 |
| Game Reserve | 56 | 0.093302232589137 |

| | | |
| --- | --- | --- |
| Marine Nature Recreation Park | 53 | 0.0883038987004332 |
| Natural Park | 50 | 0.0833055648117294 |
| Wildlife Management Area | 49 | 0.0816394535154948 |
| Resource Reserve | 46 | 0.0766411196267911 |
| Fish Habitat Area (B) | 43 | 0.0716427857380873 |
| Wetland Protected Area - Tidal Flat | 43 | 0.0716427857380873 |
| National Park and ASEAN Heritage Park | 33 | 0.0549816727757414 |
| National Wildlife Protection Area | 25 | 0.0416527824058647 |
| Community Conserved Area | 20 | 0.0333222259246918 |
| Coastal Park | 18 | 0.0299900033322226 |
| Reserve | 18 | 0.0299900033322226 |
| Non Hunting Area | 17 | 0.028323892035988 |
| Marine Managed Area | 10 | 0.0166611129623459 |
| Indigenous Area | 7 | 0.0116627790736421 |
| Natural Monument | 5 | 0.00833055648117294 |
| Wetland Protected Area | 5 | 0.00833055648117294 |
| Wilderness Area | 3 | 0.00499833388870377 |
| Biological Reserve | 2 | 0.00333222259246918 |
| Ecological Station | 2 | 0.00333222259246918 |
| Nature Conservation Reserve | 2 | 0.00333222259246918 |
| Forest Conservation Area | 1 | 0.00166611129623459 |
| Natural Features Reserve | 1 | 0.00166611129623459 |

**Table S4. Protected area type *versus* Species Richness Index class — 0.3-0.4**

| Designation | Total cell | Percentage on the area covered by protected areas |
| --- | --- | --- |
| UNESCO-MAB Biosphere Reserve | 6242 | 25.0300745849707 |
| National Park | 3200 | 12.8318229208437 |
| Marine National Park | 2670 | 10.706552249579 |
| Marine Park | 2579 | 10.3416472852675 |
| World Heritage Site (natural or mixed) | 2501 | 10.0288716015719 |
| Locally Managed Marine Area | 1784 | 7.15374127837036 |
| Ramsar Site, Wetland of International Importance | 912 | 3.65706953244045 |
| Marine Nature Reserve | 656 | 2.63052369877296 |
| Coastal and Small Island Park | 558 | 2.23754912182212 |
| Marine Recreation Park | 516 | 2.06913144598605 |
| Marine Protected Area | 501 | 2.00898227604459 |
| Fish Habitat Area (A) | 428 | 1.71625631566284 |
| Protected Landscape and Seascape | 300 | 1.2029833988291 |
| Cultural and Historical Site | 270 | 1.08268505894619 |
| Quasi National Park | 263 | 1.05461544630684 |
| Nature Reserve | 215 | 0.862138102494186 |
| Multiple Sustainable Use Reserve | 178 | 0.71377014997193 |
| Protected Seascape | 176 | 0.705750260646403 |
| Non Hunting Area | 158 | 0.633571256716657 |
| Marine National Park and ASEAN Heritage Park | 147 | 0.589461865426257 |
| Natural Park | 136 | 0.545352474135857 |
| District Marine Protected Areas | 86 | 0.344855240997674 |
| Nature Recreation Park | 84 | 0.336835351672147 |
| Game Reserve | 71 | 0.284706071056219 |
| Marine Management Area | 47 | 0.188467399149892 |
| Wetland Protected Area | 47 | 0.188467399149892 |
| Wildlife Sanctuary | 39 | 0.156387841847783 |
| National Park and ASEAN Heritage Park | 34 | 0.136338118533964 |
| Coastal Park | 22 | 0.0882187825808004 |
| Resource Reserve | 17 | 0.0681690592669821 |
| National Parks Act Schedule 4 park or reserve | 15 | 0.0601491699414548 |
| Fish Habitat Area (B) | 12 | 0.0481193359531639 |
| Locally managed protected area | 11 | 0.0441093912904002 |
| Marine Nature Recreation Park | 9 | 0.0360895019648729 |
| Nature reserve | 9 | 0.0360895019648729 |
| Protected Landscape | 8 | 0.0320795573021092 |
| Sanctuary | 8 | 0.0320795573021092 |
| National Park (Commonwealth) | 6 | 0.0240596679765819 |
| Conservation Area | 3 | 0.012029833988291 |
| Community Conserved Area | 2 | 0.00801988932552731 |
| Marine Sanctuary | 2 | 0.00801988932552731 |
| Conservation Park | 2 | 0.00801988932552731 |
| Forest Conservation Area | 2 | 0.00801988932552731 |

| | | |
| --- | --- | --- |
| Forest Reserve | 2 | 0.00801988932552731 |
| Territorial Park | 2 | 0.00801988932552731 |
| Undesigned | 2 | 0.00801988932552731 |
| Special Marine Reserve | 1 | 0.00400994466276365 |
| Reserve | 1 | 0.00400994466276365 |
| Special Botanical Reserve | 1 | 0.00400994466276365 |
| State Park | 1 | 0.00400994466276365 |
| Wilderness Area | 1 | 0.00400994466276365 |
| Wildlife Management Area | 1 | 0.00400994466276365 |

**Table S5. Protected area type *versus* Species Richness Index class — 0.4-0.5**

| Designation | Total cell | Percentage on the area covered by protected areas |
| --- | --- | --- |
| Marine Park | 1154 | 14.9501230729369 |
| Marine National Park | 1127 | 14.6003368311958 |
| World Heritage Site (natural or mixed) | 1047 | 13.5639331519627 |
| Ramsar Site, Wetland of International Importance | 686 | 8.8871615494235 |
| UNESCO-MAB Biosphere Reserve | 550 | 7.1252752947273 |
| Marine Protected Area | 489 | 6.33501748931209 |
| Locally Managed Marine Area | 420 | 5.44111931597357 |
| Marine Nature Reserve | 306 | 3.96424407306646 |
| Multiple Sustainable Use Reserve | 302 | 3.91242388910481 |
| Coastal and Small Island Park | 292 | 3.78287342920067 |
| National Park | 212 | 2.74646974996761 |
| Protected Landscape and Seascape | 188 | 2.43554864619769 |
| Marine Recreation Park | 169 | 2.18940277237984 |
| Fish Habitat Area (A) | 128 | 1.6582458867729 |
| Quasi National Park | 114 | 1.47687524290711 |
| Protected Seascape | 104 | 1.34732478300298 |
| Nature Recreation Park | 80 | 1.03640367923306 |
| Nature Reserve | 75 | 0.971628449280995 |
| Wetland Protected Area | 67 | 0.867988081357689 |
| Natural Park | 58 | 0.751392667443969 |
| National Park and ASEAN Heritage Park | 31 | 0.401606425702811 |
| Non Hunting Area | 31 | 0.401606425702811 |
| Resource Reserve | 24 | 0.310921103769918 |
| Game Reserve | 22 | 0.285011011789092 |
| Marine Nature Recreation Park | 16 | 0.207280735846612 |
| National Parks Act Schedule 4 park or reserve | 11 | 0.142505505894546 |
| Fish Habitat Area (B) | 2 | 0.0259100919808265 |
| Conservation Park | 2 | 0.0259100919808265 |
| National Park (Commonwealth) | 2 | 0.0259100919808265 |
| Nature reserve | 2 | 0.0259100919808265 |
| Protected Landscape | 2 | 0.0259100919808265 |
| Wildlife Sanctuary | 2 | 0.0259100919808265 |
| Marine Sanctuary | 1 | 0.0129550459904133 |
| Natural Features Reserve | 1 | 0.0129550459904133 |
| Nature Conservation Area | 1 | 0.0129550459904133 |
| Other | 1 | 0.0129550459904133 |

**Table S6. Protected area type *versus* Species Richness Index class — 0.5-0.6**

| Designation | Total cell | Percentage on the area covered by protected areas |
| --- | --- | --- |
| Marine Park | 780 | 25.9136212624585 |
| Marine National Park | 623 | 20.6976744186046 |
| World Heritage Site (natural or mixed) | 612 | 20.3322259136213 |
| Ramsar Site, Wetland of International Importance | 347 | 11.5282392026578 |
| Coastal and Small Island Park | 183 | 6.0797342192691 |
| Protected Landscape and Seascape | 67 | 2.22591362126246 |
| Marine Protected Area | 63 | 2.09302325581395 |
| National Park | 51 | 1.69435215946844 |
| Nature Reserve | 44 | 1.46179401993356 |
| Locally Managed Marine Area | 40 | 1.32890365448505 |
| National Park and ASEAN Heritage Park | 32 | 1.06312292358804 |
| Protected Seascape | 28 | 0.930232558139535 |
| Fish Habitat Area (A) | 24 | 0.79734219269103 |
| Nature Recreation Park | 24 | 0.79734219269103 |
| Marine Nature Recreation Park | 22 | 0.730897009966777 |
| UNESCO-MAB Biosphere Reserve | 20 | 0.664451827242525 |
| Marine Recreation Park | 17 | 0.564784053156146 |
| Aquatic Reserve | 11 | 0.365448504983389 |
| Quasi National Park | 5 | 0.166112956810631 |
| Multiple Sustainable Use Reserve | 3 | 0.0996677740863787 |
| State Park | 3 | 0.0996677740863787 |
| Game Reserve | 3 | 0.0996677740863787 |
| Wildlife Sanctuary | 3 | 0.0996677740863787 |
| Resource Reserve | 3 | 0.0996677740863787 |
| Conservation Park | 1 | 0.0332225913621262 |
| Wildlife Reserve | 1 | 0.0332225913621262 |

**Table S7. Protected area type *versus* Species Richness Index class — 0.6-0.7**

| Designation | Total cell | Percentage on the area covered by protected areas |
| --- | --- | --- |
| Marine Park | 131 | 21.6528925619835 |
| Marine National Park | 121 | 20 |
| World Heritage Site (natural or mixed) | 87 | 14.3801652892562 |
| Marine Protected Area | 59 | 9.75206611570248 |
| Coastal and Small Island Park | 51 | 8.4297520661157 |
| Ramsar Site, Wetland of International Importance | 44 | 7.27272727272727 |
| State Park | 34 | 5.6198347107438 |
| Nature Reserve | 21 | 3.47107438016529 |
| Locally Managed Marine Area | 14 | 2.31404958677686 |
| Marine Recreation Park | 11 | 1.81818181818182 |
| Coastal Reserve | 7 | 1.15702479338843 |
| Protected Landscape and Seascape | 7 | 1.15702479338843 |
| UNESCO-MAB Biosphere Reserve | 4 | 0.661157024793388 |
| National Park | 4 | 0.661157024793388 |
| Marine Nature Recreation Park | 2 | 0.330578512396694 |
| Marine Nature Reserve | 2 | 0.330578512396694 |
| National Park and ASEAN Heritage Park | 2 | 0.330578512396694 |
| Nature Recreation Park | 2 | 0.330578512396694 |
| Fish Habitat Area (A) | 1 | 0.165289256198347 |
| Wildlife Reserve | 1 | 0.165289256198347 |

**Table S8. Protected area type *versus* Species Richness Index class — 0.7-0.8**

| Designation | Total cell | Percentage on the area covered by protected areas |
| --- | --- | --- |
| Marine Park | 73 | 51.048951048951 |
| World Heritage Site (natural or mixed) | 31 | 21.6783216783217 |
| Ramsar Site, Wetland of International Importance | 21 | 14.6853146853147 |
| Marine National Park | 14 | 9.79020979020979 |
| Fish Habitat Area (A) | 3 | 2.0979020979021 |
| Protected Landscape and Seascape | 1 | 0.699300699300699 |

**Table S9. Protected area type *versus* Species Richness Index class — 0.8-0.9**

| Designation | Total cell | Percentage on the area covered by protected areas |
| --- | --- | --- |
| World Heritage Site (natural or mixed) | 1 | 50 |
| Marine Park | 1 | 50 |

**Table S10. Protected area type *versus* Phylogenetic Index class — 0.0-0.1**

| Designation | Total cell | Percentage on the area covered by protected areas |
| --- | --- | --- |
| Special Protection Area (Birds Directive) | 85130 | 21.7331365871342 |
| Site of Community Importance (Habitats Directive) | 63791 | 16.285428356982 |
| World Heritage Site (natural or mixed) | 48843 | 12.4693009553083 |
| Ramsar Site, Wetland of International Importance | 41372 | 10.5620031350043 |
| National Park | 30852 | 7.87631539981517 |
| Marine Park | 14201 | 3.6254231489944 |
| UNESCO-MAB Biosphere Reserve | 14100 | 3.5996385043885 |
| Nature Conservation Act | 9579 | 2.44545654138563 |
| Specially Protected Areas of Mediterranean Importance (Barcelona Convention) | 9496 | 2.42426717997682 |
| Resource Use Reserve | 8018 | 2.0469433707934 |
| Multiple Use Management Area | 7392 | 1.88712963293899 |
| Baltic Sea Protected Area (HELCOM) | 6547 | 1.67140661618663 |
| Nature Reserve | 5165 | 1.31859098405437 |
| Site Of Special Scientific Interest (Gb) | 4443 | 1.1342690691488 |
| International Significance Natural Marine Area | 3897 | 0.994878812170352 |
| Marine Reserve | 2720 | 0.694398349782745 |
| Heritage Coast | 2426 | 0.619342057563581 |
| National Scenic Area | 2362 | 0.60300327286281 |
| Natural Marine Reserve And Natural Protected Marine Areas | 1887 | 0.481738855161779 |
| Locally Managed Marine Area | 1834 | 0.468208299081454 |
| Marine Protected Area | 1752 | 0.447274231183592 |
| Developing Resources Protected Area | 1594 | 0.406937856453565 |
| Protection Plan | 1332 | 0.340050956584786 |
| Biosphere Reserve | 1311 | 0.334689792854845 |
| Marine Nature Park | 1288 | 0.328818042103006 |
| Tourist Nature Reserve | 1229 | 0.313755724956983 |
| National Biosphere Zapovednik | 1219 | 0.311202789847488 |
| Protected Landscape | 1181 | 0.301501636431405 |
| State Zakaznik | 1100 | 0.280822862044493 |
| Marine Protected Area (OSPAR) | 946 | 0.241507661358264 |
| Natural Park | 862 | 0.220063006438502 |
| National Nature Reserve | 844 | 0.215467723241411 |
| Protected Area | 777 | 0.198363058007792 |
| Reserve | 614 | 0.156750215723017 |
| Nature reserve | 595 | 0.151899639014975 |
| Protected Area of Managed Resources | 494 | 0.126114994409072 |
| 5(1)(g) Reserve | 480 | 0.122540885255779 |
| National Park - Peripheral Zone | 474 | 0.121009124190081 |
| Sanctuary | 464 | 0.118456189080586 |

| | | |
| --- | --- | --- |
| Area Of Outstanding Natural Beauty | 457 | 0.116669134503939 |
| Nature Reserve Zone In National Park | 422 | 0.107733861620705 |
| Nature Conservation Area | 393 | 0.100330349803169 |
| Nature Park | 383 | 0.0977774146936733 |
| Natura 2000 | 354 | 0.0903739028761367 |
| Nature Recreation Park | 347 | 0.0885868482994899 |
| Area Of Outstanding Natural Beauty (Ni) | 327 | 0.0834809780804991 |
| Resource Management Protected Area | 325 | 0.0829703910586001 |
| Coastal Park | 322 | 0.0822045105257515 |
| Wetland Zone of National Importance | 314 | 0.0801621624381551 |
| Corsican Nature Reserve | 297 | 0.075822172752013 |
| Nacional Park | 278 | 0.0709715960439718 |
| Special Areas Of Conservation - International Importance | 237 | 0.0605045620950407 |
| Marine Nature Reserve | 232 | 0.059228094540293 |
| Land Acquired By Conservatoire Du Littoral (National Seaside And Lakeside Conservancy) | 213 | 0.0543775178322517 |
| National Park (Category Ii) | 198 | 0.0505481151680087 |
| Integral nature reserve | 195 | 0.0497822346351601 |
| Scientific Nature Reserve | 194 | 0.0495269411242105 |
| Habitat/Species Management Area | 190 | 0.0485057670804123 |
| Local Nature Reserve | 158 | 0.0403363747300271 |
| Wildlife Refuge | 156 | 0.039825787708128 |
| Indigenous Area | 149 | 0.0380387331314813 |
| National Marine Park | 146 | 0.0372728525986327 |
| National Natural Park | 129 | 0.0329328629124905 |
| Nature Place | 119 | 0.0303799278029951 |
| Nature Zapovednik | 116 | 0.0296140472701465 |
| Wildlife Sanctuary | 114 | 0.0291034602482474 |
| Others | 113 | 0.0288481667372979 |
| Area Of Special Scientific Interest (Ni) | 108 | 0.0275716991825502 |
| National Wildlife Refuge | 108 | 0.0275716991825502 |
| National Hunting And Wildlife Reserve | 101 | 0.0257846446059034 |
| Nature Conservation Reserve | 101 | 0.0257846446059034 |
| Nature Reserve Zone In National Marine Park | 97 | 0.0247634705621053 |
| Marine National Park | 85 | 0.0216999484307108 |
| Wildlife Refugee | 85 | 0.0216999484307108 |
| Wetland | 84 | 0.0214446549197613 |
| Marine Recreation Park | 82 | 0.0209340678978622 |
| Community Nature Reserve | 72 | 0.0183811327883668 |
| Multiple Use Reserve | 70 | 0.0178705457664677 |
| Protected By Conservation Order, Excl. Church Surroundings | 63 | 0.0160834911898209 |
| Significant Landscape | 61 | 0.0155729041679219 |
| Natural Area | 59 | 0.0150623171460228 |

| | | |
| --- | --- | --- |
| Fauna Production Reserve | 57 | 0.0145517301241237 |
| Regional/Provincial Nature Reserve | 56 | 0.0142964366131742 |
| Marine National Reserve | 53 | 0.0135305560803255 |
| Scientific Reserve | 52 | 0.013275262569376 |
| Landscape Protection Area | 50 | 0.0127646755474769 |
| National Park - Core Area | 49 | 0.0125093820365274 |
| Special Reserve | 49 | 0.0125093820365274 |
| Nature Reserve (Parcial) | 47 | 0.0119987950146283 |
| Community Conservation Area | 39 | 0.00995644692703201 |
| Benthic Protection Area | 38 | 0.00970115341608247 |
| Biological Reserve | 35 | 0.00893527288323385 |
| Nature Reserve Area | 28 | 0.00714821830658708 |
| Wildlife And Plant Sanctuary | 28 | 0.00714821830658708 |
| Other | 27 | 0.00689292479563754 |
| Natural Heritage Area | 25 | 0.00638233777373847 |
| State Park | 24 | 0.00612704426278893 |
| Integral Nature Reserve | 22 | 0.00561645724088985 |
| Protected Nature Area | 21 | 0.00536116372994031 |
| Flora and Fauna Protection Area | 20 | 0.00510587021899077 |
| Protected Wetland | 20 | 0.00510587021899077 |
| No Berthing Zone/No Entry Zone Except For Fisheries | 19 | 0.00485057670804123 |
| Protected Landscape (Category V Iucn) | 19 | 0.00485057670804123 |
| Quasi National Park | 19 | 0.00485057670804123 |
| Regional/Provincial Nature Park | 18 | 0.0045952831970917 |
| Biotope Protection Order | 17 | 0.00433998968614216 |
| State Nature Reserve | 16 | 0.00408469617519262 |
| Forest Reserve | 14 | 0.00357410915329354 |
| Wildlife Conservation Area | 13 | 0.003318815642344 |
| Absolute Natural Reserve | 12 | 0.00306352213139446 |
| Locally managed protected area | 11 | 0.00280822862044493 |
| Managed Nature Reserve (Category Iv Iucn) | 11 | 0.00280822862044493 |
| Protected Biotop | 9 | 0.00229764159854585 |
| Special Nature Reserve | 9 | 0.00229764159854585 |
| Nature Reserve (Wildlife) | 8 | 0.00204234808759631 |
| Coastal Reserve | 7 | 0.00178705457664677 |
| Conservation Park | 7 | 0.00178705457664677 |
| Flemish Ecological Network (Flemish Region) | 6 | 0.00153176106569723 |
| Forest Conservation Area | 6 | 0.00153176106569723 |
| §3 Protected Habitats (All Lakes, Bogs, Streams, Heaths And Meadows Etc.) | 6 | 0.00153176106569723 |
| Absolute Nature Reserve Zone In National Park | 5 | 0.00127646755474769 |
| Botanical Conservation Area | 5 | 0.00127646755474769 |
| Natural Monument | 5 | 0.00127646755474769 |
| Certified Nature Reserve (Flemish Region) | 4 | 0.00102117404379815 |

| | | |
| --- | --- | --- |
| Ecological Area | 4 | 0.00102117404379815 |
| Regional Nature Monument | 4 | 0.00102117404379815 |
| Regional Zakaznik | 4 | 0.00102117404379815 |
| Nature Reserve (Integral) | 3 | 0.000765880532848616 |
| Regional Park | 3 | 0.000765880532848616 |
| Scenic Reserve | 3 | 0.000765880532848616 |
| Wildlife/Botanical Conservation Area | 3 | 0.000765880532848616 |
| Coral Reef Area | 2 | 0.000510587021899077 |
| Forest Managed Biological Reserve | 2 | 0.000510587021899077 |
| Habitats Or Species Management Protected Area | 2 | 0.000510587021899077 |
| National Park - Integrale Reserve | 2 | 0.000510587021899077 |
| National Sanctuary | 2 | 0.000510587021899077 |
| Nature Monument (Category Iii Iucn) | 2 | 0.000510587021899077 |
| Partial Nature Reserve | 2 | 0.000510587021899077 |
| Permanent Park Preserve | 2 | 0.000510587021899077 |
| Regional Nature Reserve | 2 | 0.000510587021899077 |
| Territorial Park | 2 | 0.000510587021899077 |
| National Wildlife Protection Area | 1 | 0.000255293510949539 |
| Protected Dunes (Flemish Region) | 1 | 0.000255293510949539 |
| Protected Site | 1 | 0.000255293510949539 |
| Regional Nature Reserve (Flemish Region) | 1 | 0.000255293510949539 |
| Site Of National Interest | 1 | 0.000255293510949539 |
| Special Botanical Reserve | 1 | 0.000255293510949539 |
| Special Fauna Reserve | 1 | 0.000255293510949539 |
| Special Management Area | 1 | 0.000255293510949539 |
| Special Marine Reserve | 1 | 0.000255293510949539 |
| Specialy Protected Area | 1 | 0.000255293510949539 |
| Strict Nature Reserve | 1 | 0.000255293510949539 |

**Table S11. Protected area type *versus* Phylogenetic Index class — 0.1-0.2**

| Designation | Total cell | Percentage on the area covered by protected areas |
| --- | --- | --- |
| Ramsar Site, Wetland of International Importance | 36187 | 24.5023292346027 |
| Environmental Protection Area | 21574 | 14.6078218948053 |
| UNESCO-MAB Biosphere Reserve | 13673 | 9.25803044255457 |
| National Park | 10290 | 6.96739071556254 |
| Marine National Park | 9450 | 6.39862412653702 |
| Marine Biological Reserve | 5592 | 3.7863604355127 |
| Protected Area of Managed Resources | 5349 | 3.62182438654461 |
| Marine Protected Area | 4913 | 3.32660744271708 |
| World Heritage Site (natural or mixed) | 4511 | 3.05441200368344 |
| Marine Mammal Sanctuary | 3800 | 2.57299171225827 |
| Biosphere Reserve | 3139 | 2.12542657494177 |
| Wildlife Refuge | 2876 | 1.94734846433021 |
| National Marine Park | 2557 | 1.73135258111695 |
| National Park (PN) | 2235 | 1.51332538865717 |
| Extractive Reserve | 2157 | 1.46051134824766 |
| Marine Nature Park | 1913 | 1.29529819619739 |
| Marine Reserve | 1831 | 1.23977574345918 |
| National Natural Park | 1479 | 1.00143545853421 |
| Protected Area | 1449 | 0.98112236606901 |
| Marine Park | 1327 | 0.898515790043876 |
| Conservation Area | 1115 | 0.754969936623151 |
| Ecological Reserve | 1104 | 0.747521802719246 |
| Paysage Harmonieux Protégé | 988 | 0.668977845187151 |
| Wildlife Sanctuary | 745 | 0.504441796219056 |
| Conservation Park | 733 | 0.496316559232978 |
| Flora and Fauna Protection Area | 649 | 0.439439900330426 |
| Protected Landscape | 648 | 0.438762797248253 |
| National Parks Act Schedule 4 park or reserve | 629 | 0.425897838686962 |
| National Park - Buffer Zone/Area Of Adhesion | 453 | 0.306727696224473 |
| Park | 389 | 0.263393098965386 |
| Marine Natural Monument | 316 | 0.213964573966741 |
| Quasi National Park | 308 | 0.208547749309355 |
| Special Reserve | 291 | 0.19703699691241 |
| Marine Community Protected Area | 285 | 0.192974378419371 |
| Biological Reserve | 264 | 0.178755213693733 |
| Wildlife Refuge (RFS) | 257 | 0.17401549211852 |
| Park Way | 241 | 0.163181842803749 |
| State Park | 187 | 0.126618276366394 |
| Buffer Zone | 179 | 0.121201451709008 |
| Wetland | 151 | 0.102242565408158 |
| Zone de pêche réservée | 112 | 0.0758355452034018 |
| Forest Reserve | 95 | 0.0643247928064569 |
| Historic Site | 94 | 0.0636476897242836 |

| | | |
| --- | --- | --- |
| Local Area Planning | 92 | 0.0622934835599372 |
| National Nature Reserve | 73 | 0.0494285249986458 |
| Game Reserve | 67 | 0.0453659065056064 |
| National Wildlife Refuge | 64 | 0.0433345972590867 |
| Marine National Reserve | 58 | 0.0392719787660473 |
| Marine Park / Marine Reserve / Wildlife Reserve | 54 | 0.0365635664373544 |
| Wildlife Reserve (REFA) | 51 | 0.0345322571908347 |
| Fisheries Protected | 47 | 0.0318238448621418 |
| Natural Monument | 47 | 0.0318238448621418 |
| Replenishment Zone | 47 | 0.0318238448621418 |
| Nature Reserve | 42 | 0.0284383294512757 |
| Spawning Aggregation Site Reserves | 42 | 0.0284383294512757 |
| Fauna and Flora Sanctuary | 40 | 0.0270841232869292 |
| Fish Sanctuary | 37 | 0.0250528140404095 |
| Australian Marine Park | 36 | 0.0243757109582363 |
| Natural Outstanding Element | 33 | 0.0223444017117166 |
| Natural Features Reserve | 30 | 0.0203130924651969 |
| Sustainable Development Reserve | 30 | 0.0203130924651969 |
| Fishery Reserve | 25 | 0.0169275770543308 |
| National Park - Core Area | 25 | 0.0169275770543308 |
| Landscape/Seascape | 24 | 0.0162504739721575 |
| Marine Recreation Park | 23 | 0.0155733708899843 |
| National Recreation Area | 17 | 0.0115107523969449 |
| Managed Flora Reserve | 16 | 0.0108336493147717 |
| Nassau Grouper & Species Protection | 13 | 0.00880234006825199 |
| Grouper Spawning Site | 11 | 0.00744813390390553 |
| Managed Resource Use Area | 10 | 0.0067710308217323 |
| Marine Conservation Area | 9 | 0.00609392773955907 |
| Multiple Use Management Area | 9 | 0.00609392773955907 |
| Natural Monument (MN) | 9 | 0.00609392773955907 |
| Via Panoramica | 9 | 0.00609392773955907 |
| Environmental Zone | 8 | 0.00541682465738584 |
| Indigenous Area | 8 | 0.00541682465738584 |
| Marine Nature Reserve | 8 | 0.00541682465738584 |
| National Park (Commonwealth) | 8 | 0.00541682465738584 |
| Aquatic Reserve | 7 | 0.00473972157521261 |
| Marine Sanctuary | 6 | 0.00406261849303938 |
| Conservation Covenant | 4 | 0.00270841232869292 |
| Marine Conservation Area / Wildlife Reserve | 2 | 0.00135420616434646 |
| Marine Reserve / Marine Conservation Area / Wildlife Reserve | 2 | 0.00135420616434646 |
| Nature Conservation Reserve | 2 | 0.00135420616434646 |
| Sanctuary | 2 | 0.00135420616434646 |
| Biotope Protection Order | 1 | 0.00067710308217323 |
| Bird Reserve | 1 | 0.00067710308217323 |
| Nature Recreation Area | 1 | 0.00067710308217323 |
| No Diving Zones | 1 | 0.00067710308217323 |
| Other | 1 | 0.00067710308217323 |
| Wildlife Reserve | 1 | 0.00067710308217323 |

**Table S12. Protected area type *versus* Phylogenetic Index class — 0.2-0.3**

| Designation | Total cell | Percentage on the area covered by protected areas |
| --- | --- | --- |
| Environmental Protection Area | 7618 | 31.7734401067734 |
| Ramsar Site, Wetland of International Importance | 4318 | 18.0096763430097 |
| Extractive Reserve | 3377 | 14.0849182515849 |
| Flora and Fauna Protection Area | 2138 | 8.91725058391725 |
| UNESCO-MAB Biosphere Reserve | 1944 | 8.10810810810811 |
| Marine Protected Area | 1106 | 4.61294627961295 |
| Park | 1076 | 4.48782115448782 |
| National Park | 853 | 3.55772439105773 |
| Quasi National Park | 830 | 3.46179512846179 |
| National Wildlife Protection Area | 197 | 0.821654988321655 |
| Marine Park | 138 | 0.575575575575576 |
| Ecological Station | 100 | 0.417083750417084 |
| Marine Nature Reserve | 87 | 0.362862862862863 |
| Biological Reserve | 73 | 0.304471137804471 |
| Indigenous Area | 68 | 0.283616950283617 |
| Heritage Preserve | 21 | 0.0875875875875876 |
| Marine National Park | 10 | 0.0417083750417084 |
| Private Conservation Land | 7 | 0.0291958625291959 |
| Wildlife Refuge | 5 | 0.0208541875208542 |
| World Heritage Site (natural or mixed) | 5 | 0.0208541875208542 |
| Natural Area | 2 | 0.00834167500834168 |
| Nature Reserve | 2 | 0.00834167500834168 |
| Wildlife Reserve | 1 | 0.00417083750417084 |

**Table S13. Protected area type *versus* Phylogenetic Index class — 0.3-0.4**

| Designation | Total cell | Percentage on the area covered by protected areas |
| --- | --- | --- |
| UNESCO-MAB Biosphere Reserve | 6945 | 27.5715590138553 |
| Ramsar Site, Wetland of International Importance | 6898 | 27.3849696296002 |
| Marine Park | 6886 | 27.3373297868117 |
| World Heritage Site (natural or mixed) | 1775 | 7.04672674580174 |
| National Park | 1647 | 6.5385684227242 |
| Fish Habitat Area (A) | 478 | 1.89765373774266 |
| Wetland Protected Area - Tidal Flat | 228 | 0.905157012981857 |
| Fish Habitat Area (B) | 198 | 0.78605740601056 |
| Reef areas protected | 82 | 0.325538925721545 |
| Island and Reef areas protected | 29 | 0.115129620072254 |
| Aquatic Reserve | 4 | 0.0158799475961729 |
| Australian Marine Park | 4 | 0.0158799475961729 |
| Reef and Giri areas protected | 4 | 0.0158799475961729 |
| Reef and Channel areas protected | 3 | 0.0119099606971297 |
| Scenic Site | 3 | 0.0119099606971297 |
| Nature Reserve | 2 | 0.00793997379808647 |
| Special Island | 2 | 0.00793997379808647 |
| Quasi National Park | 1 | 0.00396998689904323 |

**Table S14. Protected area type *versus* Phylogenetic Index class — 0.4-0.5**

| Designation | Total cell | Percentage on the area covered by protected areas |
| --- | --- | --- |
| World Heritage Site (natural or mixed) | 51118 | 38.8396283041949 |
| Marine Park | 46819 | 35.5732336471321 |
| Marine Protected Area | 16318 | 12.3984712756339 |
| Ramsar Site, Wetland of International Importance | 6344 | 4.82019253417216 |
| Fish Habitat Area (A) | 4668 | 3.54676209796905 |
| National Park | 2591 | 1.96865051324717 |
| Quasi National Park | 2054 | 1.56063610737541 |
| Fish Habitat Area (B) | 591 | 0.449043787467803 |
| Wildlife Management Area | 376 | 0.285686064446521 |
| Wildlife Refuge | 327 | 0.248455699664927 |
| Community Conserved Area | 163 | 0.123847948151019 |
| Conservation Area | 70 | 0.0531862354022779 |
| Wetland Protected Area - Tidal Flat | 63 | 0.0478676118620501 |
| Coastal Preserve | 28 | 0.0212744941609112 |
| Co-Management Area | 20 | 0.0151960672577937 |
| Marine Managed Area | 20 | 0.0151960672577937 |
| National Wildlife Protection Area | 14 | 0.0106372470804556 |
| Zone Management Area | 14 | 0.0106372470804556 |
| Private Conservation | 10 | 0.00759803362889684 |
| Audubon Society Preserve or Sanctuary | 1 | 0.000759803362889684 |
| Nature Conservation Area | 1 | 0.000759803362889684 |
| Nature Reserve | 1 | 0.000759803362889684 |
| Private Other or Unknown | 1 | 0.000759803362889684 |
| Sanctuary | 1 | 0.000759803362889684 |

**Table S15. Protected area type *versus* Phylogenetic Index class — 0.5-0.6**

| Designation | Total cell | Percentage on the area covered by protected areas |
| --- | --- | --- |
| Marine Protected Area | 20882 | 27.9290605606677 |
| World Heritage Site (natural or mixed) | 18502 | 24.745880590627 |
| Marine Park | 17472 | 23.3682858977103 |
| National Park | 8601 | 11.5035844211427 |
| Marine National Park and ASEAN Heritage Park | 1836 | 2.45559597688851 |
| Fish Habitat Area (A) | 1540 | 2.0597046864969 |
| Marine National Park | 1379 | 1.84437192381768 |
| Strict Nature Reserve | 996 | 1.33212069334475 |
| Wildlife Sanctuary | 916 | 1.22512304729296 |
| Quasi National Park | 767 | 1.02583993152151 |
| Ramsar Site, Wetland of International Importance | 644 | 0.861331050716884 |
| UNESCO-MAB Biosphere Reserve | 329 | 0.440027819387973 |
| Sanctuary | 238 | 0.318317997004066 |
| Reef areas protected | 177 | 0.236732291889579 |
| Wetland Protected Area | 134 | 0.179221057136743 |
| Prefectural Wildlife Protection Area | 100 | 0.133747057564734 |
| Protected Landscape and Seascape | 100 | 0.133747057564734 |
| Restricted Area | 78 | 0.104322704900492 |
| National Wildlife Protection Area | 61 | 0.0815857051144875 |
| National Park and ASEAN Heritage Park | 9 | 0.012037235180826 |
| Wildlife Refuge | 4 | 0.00534988230258934 |
| Wilderness Area | 3 | 0.00401241172694201 |

**Table S16. Protected area type *versus* Phylogenetic Index class — 0.6-0.7**

| Designation | Total cell | Percentage on the area covered by protected areas |
| --- | --- | --- |
| UNESCO-MAB Biosphere Reserve | 15207 | 41.4924965893588 |
| Marine Recreation Park | 5080 | 13.8608458390177 |
| Locally Managed Marine Area | 3702 | 10.1009549795361 |
| Marine National Park | 3373 | 9.20327421555252 |
| Marine Protected Area | 2935 | 8.00818553888131 |
| Marine Park | 1319 | 3.59890859481582 |
| Protected Landscape | 771 | 2.10368349249659 |
| Ramsar Site, Wetland of International Importance | 726 | 1.98090040927694 |
| Cultural and Historical Site | 661 | 1.80354706684857 |
| Marine Conservation Area | 661 | 1.80354706684857 |
| Nature Recreation Park | 495 | 1.3506139154161 |
| National Park | 488 | 1.33151432469304 |
| World Heritage Site (natural or mixed) | 326 | 0.889495225102319 |
| Non Hunting Area | 207 | 0.564802182810368 |
| National Park and ASEAN Heritage Park | 141 | 0.384720327421555 |
| Nature Reserve | 137 | 0.373806275579809 |
| Special Use Forest | 130 | 0.354706684856753 |
| Protected Landscape and Seascape | 98 | 0.267394270122783 |
| District Marine Protected Areas | 52 | 0.141882673942701 |
| Wetland Protected Area | 46 | 0.125511596180082 |
| Multiple Sustainable Use Reserve | 38 | 0.103683492496589 |
| Coastal and Small Island Park | 23 | 0.0627557980900409 |
| Wildlife Refuge | 21 | 0.0572987721691678 |
| Marine Nature Recreation Park | 5 | 0.0136425648021828 |
| Resource Reserve | 5 | 0.0136425648021828 |
| Wildlife Management Area | 2 | 0.00545702592087312 |
| State Park | 1 | 0.00272851296043656 |

**Table S17. Protected area type *versus* Phylogenetic Index class — 0.7-0.8**

| Designation | Total cell | Percentage on the area covered by protected areas |
| --- | --- | --- |
| Locally Managed Marine Area | 12127 | 67.5373134328358 |
| Marine National Park | 2077 | 11.5671641791045 |
| Marine Management Area | 1296 | 7.21764312764536 |
| Small Island Park | 749 | 4.17130764089998 |
| Wildlife Management Area | 562 | 3.12987302294498 |
| National Park | 368 | 2.04945422143016 |
| Nature Recreation Park | 319 | 1.77656493651147 |
| Ramsar Site, Wetland of International Importance | 193 | 1.07484963243484 |
| World Heritage Site (natural or mixed) | 193 | 1.07484963243484 |
| District Marine Protected Areas | 43 | 0.239474270438851 |
| Nature Reserve | 29 | 0.161505903319225 |

**Table S18. Protected area type *versus* Phylogenetic Index class — 0.8-0.9**

| Designation | Total cell | Percentage on the area covered by protected areas |
| --- | --- | --- |
| Marine National Park | 5240 | 54.3230354551109 |
| Marine Nature Reserve | 2119 | 21.9676549865229 |
| Marine Recreation Park | 1194 | 12.378187849886 |
| Natural Park | 356 | 3.69064897366784 |
| National Park | 274 | 2.84055567074435 |
| World Heritage Site (natural or mixed) | 195 | 2.02156334231806 |
| Locally Managed Marine Area | 183 | 1.89715944432926 |
| Protected Landscape and Seascape | 85 | 0.881194277420693 |

**Table S19. Protected area type *versus* Phylogenetic Index class — 0.9-1.0**

| Designation | Total cell | Percentage on the area covered by protected areas |
| --- | --- | --- |
| Marine National Park | 9281 | 23.1238788120391 |
| Locally Managed Marine Area | 8469 | 21.1007574247558 |
| Marine Nature Reserve | 4345 | 10.825692645007 |
| Coastal and Small Island Park | 2593 | 6.46053418377516 |
| Wildlife Sanctuary | 2373 | 5.91239784731911 |
| Protected Seascape | 2180 | 5.43153278851904 |
| Nature Reserve | 2040 | 5.08271875622882 |
| Protected Landscape and Seascape | 1927 | 4.80117600159458 |
| Multiple Sustainable Use Reserve | 1816 | 4.52461630456448 |
| Game Reserve | 1437 | 3.58032688857883 |
| Marine Recreation Park | 1120 | 2.79051225832171 |
| Nature Recreation Park | 702 | 1.74905321905521 |
| Managed Resource Protected Area | 506 | 1.26071357384891 |
| Resource Reserve | 310 | 0.772373928642615 |
| District Marine Protected Areas | 232 | 0.578034682080925 |
| Marine Nature Recreation Park | 225 | 0.560593980466414 |
| National Park | 190 | 0.473390472393861 |
| Natural Park | 165 | 0.411102252342037 |
| Protected Landscape | 105 | 0.26161052421766 |
| Wildlife Reserve | 41 | 0.102152680884991 |
| State Park | 22 | 0.0548136336456049 |
| Ramsar Site, Wetland of International Importance | 19 | 0.0473390472393861 |
| World Heritage Site (natural or mixed) | 19 | 0.0473390472393861 |
| Coastal Park | 13 | 0.0323898744269484 |
| Forest Reserve | 2 | 0.0049830576041459 |
| Undesigned | 2 | 0.0049830576041459 |
| Wilderness Area | 2 | 0.0049830576041459 |

**Table S20. Protected area type *versus* Genomic Index class — 0.0-0.1**

| Designation | Total cell | Percentage on the area covered by protected areas |
| --- | --- | --- |
| World Heritage Site (natural or mixed) | 38813 | 14.8937068303914 |
| Ramsar Site, Wetland of International Importance | 32128 | 12.3284727551803 |
| Marine Park | 26119 | 10.0226400613968 |
| Marine Protected Area | 24257 | 9.30813507290867 |
| Environmental Protection Area | 23570 | 9.04451266308519 |
| Locally Managed Marine Area | 15465 | 5.93438219493477 |
| Marine National Park | 15293 | 5.86838066001535 |
| National Park | 7938 | 3.04604758250192 |
| UNESCO-MAB Biosphere Reserve | 6711 | 2.5752110514198 |
| Marine Biological Reserve | 5588 | 2.14428242517268 |
| Extractive Reserve | 5424 | 2.08135072908672 |
| Protected Area of Managed Resources | 4917 | 1.88679969301612 |
| Fish Habitat Area (A) | 4753 | 1.82386799693016 |
| Marine Mammal Sanctuary | 3800 | 1.45817344589409 |
| Marine Recreation Park | 3295 | 1.26438986953185 |
| Wildlife Sanctuary | 3010 | 1.15502686108979 |
| Biosphere Reserve | 2867 | 1.10015349194167 |
| National Marine Park | 2557 | 0.98119723714505 |
| Wildlife Refuge | 2475 | 0.949731389102072 |
| Marine Nature Reserve | 2303 | 0.883729854182655 |
| National Park (PN) | 1970 | 0.755947812739831 |
| Protected Area | 1946 | 0.746738296239447 |
| Marine Nature Park | 1865 | 0.715656178050652 |
| Protected Landscape | 1762 | 0.676132003069839 |
| National Natural Park | 1479 | 0.567536454336147 |
| Park | 1465 | 0.56216423637759 |
| Marine Reserve | 1461 | 0.560629316960859 |
| Tourist Nature Reserve | 1229 | 0.471603990790483 |
| Resource Use Reserve | 1066 | 0.409056024558711 |
| Strict Nature Reserve | 996 | 0.382194934765925 |
| Paysage Harmonieux Protégé | 916 | 0.351496546431312 |
| Ecological Reserve | 902 | 0.346124328472755 |
| Quasi National Park | 807 | 0.309669992325403 |
| Wildlife Management Area | 740 | 0.283960092095165 |
| Nature Recreation Park | 674 | 0.25863392171911 |
| Marine Conservation Area | 670 | 0.257099002302379 |
| Fish Habitat Area (B) | 512 | 0.19646968534152 |
| Sanctuary | 494 | 0.189562547966232 |
| Protected Landscape and Seascape | 493 | 0.189178818112049 |
| National Park - Buffer Zone/Area Of Adhesion | 452 | 0.17344589409056 |
| Conservation Area | 416 | 0.159631619339985 |
| Small Island Park | 392 | 0.150422102839601 |
| 5(1)(g) Reserve | 373 | 0.14313123561013 |
| Biological Reserve | 330 | 0.126630851880276 |

| | | |
| --- | --- | --- |
| Marine Natural Monument | 316 | 0.121258633921719 |
| Coastal Park | 310 | 0.118956254796623 |
| Coastal and Small Island Park | 310 | 0.118956254796623 |
| Reserve | 310 | 0.118956254796623 |
| Marine Management Area | 304 | 0.116653875671527 |
| Special Reserve | 291 | 0.111665387567153 |
| Natural Park | 283 | 0.108595548733691 |
| Reef areas protected | 259 | 0.0993860322333078 |
| Indigenous Area | 219 | 0.0840368380660015 |
| Protected Seascape | 202 | 0.0775134305448964 |
| Scientific Nature Reserve | 194 | 0.0744435917114352 |
| Flora and Fauna Protection Area | 189 | 0.0725249424405219 |
| National Parks Act Schedule 4 park or reserve | 176 | 0.0675364543361474 |
| Community Conserved Area | 163 | 0.0625479662317728 |
| Park Way | 159 | 0.0610130468150422 |
| Wetland | 151 | 0.057943207981581 |
| State Park | 141 | 0.0541059094397544 |
| Ecological Station | 97 | 0.0372217958557176 |
| Habitat/Species Management Area | 96 | 0.0368380660015349 |
| Local Area Planning | 92 | 0.0353031465848043 |
| Restricted Area | 78 | 0.0299309286262471 |
| District Marine Protected Areas | 77 | 0.0295471987720645 |
| National Wildlife Protection Area | 76 | 0.0291634689178818 |
| Multiple Use Reserve | 70 | 0.0268610897927859 |
| National Nature Reserve | 70 | 0.0268610897927859 |
| National Wildlife Refuge | 64 | 0.0245587106676899 |
| Resource Reserve | 64 | 0.0245587106676899 |
| Nature Reserve | 61 | 0.023407521105142 |
| Game Reserve | 58 | 0.022256331542594 |
| Marine Park / Marine Reserve / Wildlife Reserve | 54 | 0.0207214121258634 |
| Wildlife Reserve (REFA) | 51 | 0.0195702225633154 |
| Fisheries Protected | 47 | 0.0180353031465848 |
| Replenishment Zone | 47 | 0.0180353031465848 |
| Natural Monument | 42 | 0.0161166538756715 |
| Spawning Aggregation Site Reserves | 42 | 0.0161166538756715 |
| Wildlife Reserve | 41 | 0.0157329240214889 |
| Fauna and Flora Sanctuary | 40 | 0.0153491941673062 |
| Community Conservation Area | 39 | 0.0149654643131236 |
| Nature reserve | 38 | 0.0145817344589409 |
| Fish Sanctuary | 37 | 0.0141980046047583 |
| Integral nature reserve | 35 | 0.0134305448963929 |
| Wildlife Refuge (RFS) | 35 | 0.0134305448963929 |
| Sustainable Development Reserve | 30 | 0.0115118956254797 |
| Island and Reef areas protected | 29 | 0.011128165771297 |
| Multiple Sustainable Use Reserve | 26 | 0.00997697620874904 |
| Fishery Reserve | 25 | 0.00959324635456638 |
| National Park - Core Area | 25 | 0.00959324635456638 |
| Forest Reserve | 24 | 0.00920951650038373 |
| Landscape/Seascape | 24 | 0.00920951650038373 |

| | | |
|---|---|---|
| Integral Nature Reserve | 22 | 0.00844205679201842 |
| Multiple Use Management Area | 22 | 0.00844205679201842 |
| Natural Outstanding Element | 22 | 0.00844205679201842 |
| Protected Nature Area | 21 | 0.00805832693783576 |
| Co-Management Area | 20 | 0.00767459708365311 |
| National Recreation Area | 17 | 0.00652340752110514 |
| Prefectural Wildlife Protection Area | 17 | 0.00652340752110514 |
| Managed Resource Protected Area | 16 | 0.00613967766692249 |
| Zone Management Area | 14 | 0.00537221795855718 |
| Nassau Grouper & Species Protection | 13 | 0.00498848810437452 |
| Grouper Spawning Site | 11 | 0.00422102839600921 |
| Marine National Park and ASEAN Heritage Park | 11 | 0.00422102839600921 |
| Marine Managed Area | 10 | 0.00383729854182655 |
| Buffer Zone | 9 | 0.0034535686876439 |
| Special Nature Reserve | 9 | 0.0034535686876439 |
| Via Panoramica | 9 | 0.0034535686876439 |
| Environmental Zone | 8 | 0.00306983883346124 |
| Australian Marine Park | 4 | 0.00153491941673062 |
| Forest Conservation Area | 4 | 0.00153491941673062 |
| Reef and Giri areas protected | 4 | 0.00153491941673062 |
| Conservation Covenant | 3 | 0.00115118956254797 |
| Locally managed protected area | 3 | 0.00115118956254797 |
| Marine National Reserve | 3 | 0.00115118956254797 |
| Natural Monument (MN) | 3 | 0.00115118956254797 |
| Reef and Channel areas protected | 3 | 0.00115118956254797 |
| Coral Reef Area | 2 | 0.000767459708365311 |
| Marine Conservation Area / Wildlife Reserve | 2 | 0.000767459708365311 |
| Marine Nature Recreation Park | 2 | 0.000767459708365311 |
| Marine Reserve / Marine Conservation Area / Wildlife Reserve | 2 | 0.000767459708365311 |
| Permanent Park Preserve | 2 | 0.000767459708365311 |
| Wilderness Area | 2 | 0.000767459708365311 |
| Biotope Protection Order | 1 | 0.000383729854182656 |
| Cultural and Historical Site | 1 | 0.000383729854182656 |
| Managed Flora Reserve | 1 | 0.000383729854182656 |
| No Diving Zones | 1 | 0.000383729854182656 |
| Non Hunting Area | 1 | 0.000383729854182656 |
| Special Fauna Reserve | 1 | 0.000383729854182656 |

**Table S21. Protected area type *versus* Genomic Index class — 0.2-0.3**

| Designation | Total cell | Percentage on the area covered by protected areas |
| --- | --- | --- |
| Marine Protected Area | 10921 | 54.4552480678135 |
| Ramsar Site, Wetland of International Importance | 4425 | 22.0643231114435 |
| World Heritage Site (natural or mixed) | 2639 | 13.1588132635253 |
| Flora and Fauna Protection Area | 744 | 3.70979805534779 |
| Coastal and Small Island Park | 543 | 2.70755422587883 |
| Biosphere Reserve | 225 | 1.12191473448018 |
| National Park | 202 | 1.00723011717776 |
| Marine Reserve | 184 | 0.917476938419347 |
| State Park | 38 | 0.18947893293443 |
| Nature Reserve | 32 | 0.159561206681625 |
| Protected Landscape and Seascape | 30 | 0.149588631264024 |
| Coastal Preserve | 27 | 0.134629768137622 |
| Protected Landscape | 18 | 0.0897531787584144 |
| Wildlife Sanctuary | 14 | 0.0698080279232112 |
| Natural Monument | 5 | 0.024931438544004 |
| Nature Recreation Park | 4 | 0.0199451508352032 |
| Wildlife Management Area | 2 | 0.0099725754176016 |
| Audubon Society Preserve or Sanctuary | 1 | 0.0049862877088008 |
| Wildlife Reserve | 1 | 0.0049862877088008 |

**Table S22. Protected area type *versus* Genomic Index class — 0.3-0.4**

| Designation | Total cell | Percentage on the area covered by protected areas |
| --- | --- | --- |
| Special Protection Area (Birds Directive) | 85130 | 27.8678006272138 |
| Site of Community Importance (Habitats Directive) | 63791 | 20.8823548667989 |
| Ramsar Site, Wetland of International Importance | 33797 | 11.0636445177722 |
| National Park | 16608 | 5.43672539430008 |
| World Heritage Site (natural or mixed) | 15756 | 5.15781823895665 |
| UNESCO-MAB Biosphere Reserve | 9847 | 3.22347272143984 |
| Nature Conservation Act | 9579 | 3.13574136271679 |
| Specially Protected Areas of Mediterranean Importance (Barcelona Convention) | 9496 | 3.10857082997794 |
| Baltic Sea Protected Area (HELCOM) | 6547 | 2.14319852820825 |
| Nature Reserve | 5675 | 1.85774425654221 |
| Site Of Special Scientific Interest (Gb) | 4443 | 1.45444189106908 |
| Marine National Park | 3995 | 1.30778648544249 |
| International Significance Natural Marine Area | 3897 | 1.27570561546167 |
| Marine Recreation Park | 2599 | 0.850797766123911 |
| Heritage Coast | 2426 | 0.794165209933285 |
| Marine Protected Area | 2390 | 0.782380400552577 |
| National Scenic Area | 2362 | 0.773214437700915 |
| Natural Marine Reserve And Natural Protected Marine Areas | 1887 | 0.617720425038792 |
| Multiple Sustainable Use Reserve | 1825 | 0.597424364438683 |
| Protected Seascape | 1741 | 0.569926475883697 |
| Coastal and Small Island Park | 1676 | 0.548648347835196 |
| Protection Plan | 1332 | 0.436037947086206 |
| Marine Nature Park | 1288 | 0.421634291176451 |
| Locally Managed Marine Area | 1244 | 0.407230635266697 |
| National Biosphere Zapovednik | 1219 | 0.399046739863427 |
| State Zakaznik | 1100 | 0.360091397743864 |
| Natural Park | 1024 | 0.335212355717924 |
| Marine Protected Area (OSPAR) | 946 | 0.309678602059723 |
| Protected Landscape and Seascape | 933 | 0.305422976450023 |
| Quasi National Park | 909 | 0.297566436862884 |
| National Nature Reserve | 844 | 0.276288308814383 |
| Multiple Use Management Area | 777 | 0.25435546913362 |
| Marine Park | 660 | 0.216054838646318 |
| National Park - Peripheral Zone | 474 | 0.155166656845992 |
| Area Of Outstanding Natural Beauty | 457 | 0.149601607971769 |
| Nature Reserve Zone In National Park | 422 | 0.138144154407191 |
| Nature Conservation Area | 394 | 0.128978191555529 |
| Nature Park | 383 | 0.125377277578091 |
| Natura 2000 | 354 | 0.115883958910298 |
| Area Of Outstanding Natural Beauty | 327 | 0.107045351874767 |

| | | |
| --- | --- | --- |
| (Ni) | | |
| Resource Management Protected Area | 325 | 0.106390640242505 |
| Wetland Zone of National Importance | 314 | 0.102789726265067 |
| Corsican Nature Reserve | 297 | 0.0972246773908432 |
| Nacional Park | 278 | 0.0910049168843583 |
| Cultural and Historical Site | 269 | 0.0880587145391812 |
| Special Areas Of Conservation - International Importance | 237 | 0.0775833284229961 |
| Land Acquired By Conservatoire Du Littoral (National Seaside And Lakeside Conservancy) | 213 | 0.0697267888358572 |
| Sanctuary | 205 | 0.067107942306811 |
| National Park (Category Ii) | 198 | 0.0648164515938955 |
| Protected Area | 189 | 0.0618702492487184 |
| Local Nature Reserve | 158 | 0.0517222189486641 |
| National Park and ASEAN Heritage Park | 150 | 0.0491033724196178 |
| National Marine Park | 146 | 0.0477939491550946 |
| Nature Place | 119 | 0.0389553421195634 |
| Nature Zapovednik | 116 | 0.0379732746711711 |
| Others | 113 | 0.0369912072227787 |
| Area Of Special Scientific Interest (Ni) | 108 | 0.0353544281421248 |
| National Hunting And Wildlife Reserve | 101 | 0.0330629374292093 |
| Nature Conservation Reserve | 101 | 0.0330629374292093 |
| Nature Reserve Zone In National Marine Park | 97 | 0.0317535141646862 |
| Resource Reserve | 96 | 0.0314261583485554 |
| Protected Landscape | 94 | 0.0307714467162938 |
| Wildlife Refugee | 85 | 0.0278252443711167 |
| Marine Management Area | 69 | 0.0225875513130242 |
| Protected By Conservation Order, Excl. Church Surroundings | 63 | 0.0206234164162395 |
| Significant Landscape | 61 | 0.0199687047839779 |
| Regional/Provincial Nature Reserve | 56 | 0.018331925703324 |
| State Park | 55 | 0.0180045698871932 |
| Landscape Protection Area | 50 | 0.0163677908065393 |
| National Park - Core Area | 49 | 0.0160404349904085 |
| Special Reserve | 49 | 0.0160404349904085 |
| Scientific Reserve | 48 | 0.0157130791742777 |
| Nature Reserve (Parcial) | 47 | 0.0153857233581469 |
| Nature Reserve Area | 28 | 0.00916596285166199 |
| Wildlife And Plant Sanctuary | 28 | 0.00916596285166199 |
| Other | 27 | 0.0088386070355312 |
| National Wildlife Protection Area | 25 | 0.00818389540326963 |
| Natural Heritage Area | 25 | 0.00818389540326963 |
| Protected Wetland | 20 | 0.0065471163226157 |
| No Berthing Zone/No Entry Zone Except For Fisheries | 19 | 0.00621976050648492 |
| Protected Landscape (Category V | 19 | 0.00621976050648492 |

| | | |
|---|---|---|
| Iucn) | | |
| Regional/Provincial Nature Park | 18 | 0.00589240469035413 |
| Biotope Protection Order | 17 | 0.00556504887422335 |
| State Nature Reserve | 16 | 0.00523769305809256 |
| Wildlife Conservation Area | 13 | 0.00425562560970021 |
| Managed Nature Reserve (Category Iv Iucn) | 11 | 0.00360091397743864 |
| Wildlife Sanctuary | 10 | 0.00327355816130785 |
| Protected Biotop | 9 | 0.00294620234517707 |
| Nature Reserve (Wildlife) | 8 | 0.00261884652904628 |
| Flemish Ecological Network (Flemish Region) | 6 | 0.00196413489678471 |
| §3 Protected Habitats (All Lakes, Bogs, Streams, Heaths And Meadows Etc.) | 6 | 0.00196413489678471 |
| Absolute Nature Reserve Zone In National Park | 5 | 0.00163677908065393 |
| Botanical Conservation Area | 5 | 0.00163677908065393 |
| Natural Monument | 5 | 0.00163677908065393 |
| Certified Nature Reserve (Flemish Region) | 4 | 0.00130942326452314 |
| Marine National Park and ASEAN Heritage Park | 4 | 0.00130942326452314 |
| Regional Nature Monument | 4 | 0.00130942326452314 |
| Regional Zakaznik | 4 | 0.00130942326452314 |
| Nature Reserve (Integral) | 3 | 0.000982067448392356 |
| Regional Park | 3 | 0.000982067448392356 |
| Wildlife/Botanical Conservation Area | 3 | 0.000982067448392356 |
| Forest Managed Biological Reserve | 2 | 0.00065471163226157 |
| Forest Reserve | 2 | 0.00065471163226157 |
| Habitats Or Species Management Protected Area | 2 | 0.00065471163226157 |
| National Park - Integrale Reserve | 2 | 0.00065471163226157 |
| Nature Monument (Category Iii Iucn) | 2 | 0.00065471163226157 |
| Partial Nature Reserve | 2 | 0.00065471163226157 |
| Regional Nature Reserve | 2 | 0.00065471163226157 |
| Wilderness Area | 2 | 0.00065471163226157 |
| Protected Dunes (Flemish Region) | 1 | 0.000327355816130785 |
| Protected Site | 1 | 0.000327355816130785 |
| Regional Nature Reserve (Flemish Region) | 1 | 0.000327355816130785 |
| Site Of National Interest | 1 | 0.000327355816130785 |
| Specialy Protected Area | 1 | 0.000327355816130785 |
| Strict Nature Reserve | 1 | 0.000327355816130785 |
| Wildlife Reserve | 1 | 0.000327355816130785 |

**Table S23. Protected area type *versus* Genomic Index class — 0.4-0.5**

| Designation | Total cell | Percentage on the area covered by protected areas |
| --- | --- | --- |
| UNESCO-MAB Biosphere Reserve | 10035 | 26.6647180740819 |
| Ramsar Site, Wetland of International Importance | 7682 | 20.4123930488388 |
| National Park | 7546 | 20.0510176967636 |
| Marine Protected Area | 5546 | 14.7366742838922 |
| Flora and Fauna Protection Area | 1854 | 4.92639634373173 |
| Protected Area of Managed Resources | 926 | 2.46054100015943 |
| Wildlife Refuge | 740 | 1.9663070627624 |
| World Heritage Site (natural or mixed) | 560 | 1.48801615560398 |
| Nature reserve | 546 | 1.45081575171388 |
| Marine National Park | 490 | 1.30201413615348 |
| Marine Community Protected Area | 285 | 0.757293936334166 |
| National Park (PN) | 265 | 0.704150502205452 |
| Wildlife Refuge (RFS) | 222 | 0.589892118828719 |
| Ecological Reserve | 202 | 0.536748684700005 |
| Marine Reserve | 165 | 0.438433331561886 |
| Zone de pêche réservée | 112 | 0.297603231120795 |
| Extractive Reserve | 110 | 0.292288887707924 |
| Environmental Protection Area | 83 | 0.220545251634161 |
| Park Way | 82 | 0.217888079927725 |
| Biosphere Reserve | 47 | 0.124887070202476 |
| Heritage Preserve | 21 | 0.0558006058351491 |
| Managed Flora Reserve | 15 | 0.039857575596535 |
| Forest Reserve | 14 | 0.0372004038900994 |
| Natural Outstanding Element | 11 | 0.0292288887707924 |
| Managed Resource Use Area | 10 | 0.0265717170643567 |
| Private Conservation | 10 | 0.0265717170643567 |
| Protected Landscape | 8 | 0.0212573736514854 |
| Biological Reserve | 7 | 0.0186002019450497 |
| Private Conservation Land | 7 | 0.0186002019450497 |
| Indigenous Area | 6 | 0.015943030238614 |
| Natural Monument (MN) | 6 | 0.015943030238614 |
| Marine Biological Reserve | 4 | 0.0106286868257427 |
| Ecological Station | 3 | 0.00797151511930701 |
| Nature Reserve | 3 | 0.00797151511930701 |
| Natural Area | 2 | 0.00531434341287134 |
| Protected Area | 2 | 0.00531434341287134 |
| Bird Reserve | 1 | 0.00265717170643567 |
| Coastal Preserve | 1 | 0.00265717170643567 |
| Marine Park | 1 | 0.00265717170643567 |
| National Park - Buffer Zone/Area Of Adhesion | 1 | 0.00265717170643567 |
| Private Other or Unknown | 1 | 0.00265717170643567 |
| Sanctuary | 1 | 0.00265717170643567 |
| Scientific Reserve | 1 | 0.00265717170643567 |

**Table S24. Protected area type *versus* Genomic Index class — 0.5-0.6**

| Designation | Total cell | Percentage on the area covered by protected areas |
| --- | --- | --- |
| Environmental Protection Area | 5164 | 33.9960500329164 |
| Ramsar Site, Wetland of International Importance | 3351 | 22.0605661619486 |
| National Park | 1376 | 9.05859117840685 |
| UNESCO-MAB Biosphere Reserve | 857 | 5.64186965108624 |
| Conservation Park | 733 | 4.825543120474 |
| Marine Park | 707 | 4.65437788018433 |
| World Heritage Site (natural or mixed) | 673 | 4.43054641211323 |
| Conservation Area | 647 | 4.25938117182357 |
| National Parks Act Schedule 4 park or reserve | 453 | 2.98222514812376 |
| Marine Protected Area | 360 | 2.36998025016458 |
| Marine National Park | 279 | 1.83673469387755 |
| Buffer Zone | 140 | 0.921658986175115 |
| Historic Site | 94 | 0.618828176431863 |
| Marine Reserve | 85 | 0.559578670177749 |
| Forest Reserve | 68 | 0.447662936142199 |
| Marine National Reserve | 63 | 0.414746543778802 |
| Australian Marine Park | 36 | 0.236998025016458 |
| Natural Features Reserve | 30 | 0.197498354180382 |
| Game Reserve | 19 | 0.125082290980909 |
| Nature Reserve | 11 | 0.0724160631994733 |
| Aquatic Reserve | 10 | 0.0658327847267939 |
| National Park (Commonwealth) | 8 | 0.0526662277814351 |
| Marine Sanctuary | 6 | 0.0394996708360764 |
| Marine Nature Reserve | 5 | 0.032916392363397 |
| Ecological Area | 4 | 0.0263331138907176 |
| Scenic Reserve | 3 | 0.0197498354180382 |
| Scientific Reserve | 3 | 0.0197498354180382 |
| Nature Conservation Reserve | 2 | 0.0131665569453588 |
| Conservation Covenant | 1 | 0.00658327847267939 |
| Nature Recreation Area | 1 | 0.00658327847267939 |
| Other | 1 | 0.00658327847267939 |

**Table S25. Protected area type *versus* Genomic Index class — 0.6-0.7**

| Designation | Total cell | Percentage on the area covered by protected areas |
|---|---|---|
| World Heritage Site (natural or mixed) | 65853 | 32.0262423281555 |
| Marine Park | 60537 | 29.4409158553073 |
| UNESCO-MAB Biosphere Reserve | 10602 | 5.15606306718153 |
| Locally Managed Marine Area | 9139 | 4.44456332493605 |
| Ramsar Site, Wetland of International Importance | 9070 | 4.41100660435167 |
| Marine National Park | 8559 | 4.16249234031378 |
| National Park | 7471 | 3.63336607950511 |
| Multiple Use Management Area | 5430 | 2.64076801120503 |
| Marine Protected Area | 4098 | 1.99297740514147 |
| Marine Nature Reserve | 3819 | 1.85729153495249 |
| Marine Reserve | 2656 | 1.29169057785645 |
| Fish Habitat Area (A) | 1933 | 0.940074505646283 |
| Marine National Park and ASEAN Heritage Park | 1678 | 0.816060538269251 |
| Marine Recreation Park | 1603 | 0.779585841981889 |
| Nature Reserve | 1463 | 0.71149974224548 |
| Developing Resources Protected Area | 1354 | 0.658489850307846 |
| Biosphere Reserve | 1311 | 0.637577691103092 |
| Game Reserve | 1296 | 0.63028275184562 |
| Nature Recreation Park | 1145 | 0.556847029987064 |
| Marine Management Area | 923 | 0.448881928976471 |
| Protected Landscape | 823 | 0.400249000593322 |
| Protected Landscape and Seascape | 715 | 0.34772543793952 |
| Managed Resource Protected Area | 490 | 0.238301349077433 |
| Environmental Protection Area | 375 | 0.182373481436811 |
| Fish Habitat Area (B) | 277 | 0.134713211621325 |
| District Marine Protected Areas | 250 | 0.121582320957874 |
| Wildlife Sanctuary | 205 | 0.0996975031854568 |
| Wildlife Management Area | 198 | 0.0962931981986363 |
| Resource Use Reserve | 195 | 0.0948342103471418 |
| Marine Nature Recreation Park | 188 | 0.0914299053603214 |
| Integral nature reserve | 160 | 0.0778126854130395 |
| Wildlife Refuge | 156 | 0.0758673682777135 |
| Protected Seascape | 134 | 0.0651681240334206 |
| National Natural Park | 129 | 0.0627364776142631 |
| Conservation Area | 122 | 0.0593321726274426 |
| National Wildlife Refuge | 108 | 0.0525235626538016 |
| 5(1)(g) Reserve | 107 | 0.0520372333699701 |
| Habitat/Species Management Area | 94 | 0.0457149526801607 |
| Protected Area | 89 | 0.0432833062610032 |
| Wetland | 84 | 0.0408516598418457 |
| Natural Park | 76 | 0.0369610255711937 |
| Community Nature Reserve | 72 | 0.0350157084358678 |
| Paysage Harmonieux Protégé | 72 | 0.0350157084358678 |
| Coastal and Small Island Park | 65 | 0.0316114034490473 |

| | | |
|---|---|---|
| Natural Area | 59 | 0.0286934277460583 |
| Fauna Production Reserve | 57 | 0.0277207691783953 |
| Marine Nature Park | 48 | 0.0233438056239118 |
| Marine National Reserve | 45 | 0.0218848177724173 |
| Benthic Protection Area | 38 | 0.0184805127855969 |
| Reserve | 36 | 0.0175078542179339 |
| Biological Reserve | 35 | 0.0170215249341024 |
| Buffer Zone | 30 | 0.0145898785149449 |
| Coastal Park | 25 | 0.0121582320957874 |
| Flora and Fauna Protection Area | 20 | 0.00972658567662993 |
| Non Hunting Area | 16 | 0.00778126854130395 |
| Absolute Natural Reserve | 12 | 0.00583595140597796 |
| Nature reserve | 11 | 0.00534962212214646 |
| Marine Managed Area | 10 | 0.00486329283831497 |
| Quasi National Park | 10 | 0.00486329283831497 |
| Locally managed protected area | 8 | 0.00389063427065197 |
| Coastal Reserve | 7 | 0.00340430498682048 |
| Conservation Park | 7 | 0.00340430498682048 |
| Forest Reserve | 3 | 0.00145898785149449 |
| Multiple Sustainable Use Reserve | 3 | 0.00145898785149449 |
| National Nature Reserve | 3 | 0.00145898785149449 |
| Resource Reserve | 3 | 0.00145898785149449 |
| Forest Conservation Area | 2 | 0.000972658567662993 |
| National Sanctuary | 2 | 0.000972658567662993 |
| Territorial Park | 2 | 0.000972658567662993 |
| Undesigned | 2 | 0.000972658567662993 |
| Aquatic Reserve | 1 | 0.000486329283831497 |
| Special Botanical Reserve | 1 | 0.000486329283831497 |
| Special Management Area | 1 | 0.000486329283831497 |
| Special Marine Reserve | 1 | 0.000486329283831497 |

**Table S26. Protected area type *versus* Genomic Index class — 0.7-0.8**

| Designation | Total cell | Percentage on the area covered by protected areas |
| --- | --- | --- |
| Resource Use Reserve | 6757 | 66.8215981012658 |
| National Park | 1654 | 16.3568037974684 |
| Multiple Use Management Area | 1172 | 11.5901898734177 |
| Reserve | 268 | 2.6503164556962 |
| Developing Resources Protected Area | 240 | 2.37341772151899 |
| Marine Protected Area | 21 | 0.207674050632911 |

**Table S27. Protected area type *versus* Genomic Index class — 0.8-0.9**

| Designation | Total cell | Percentage on the area covered by protected areas |
| --- | --- | --- |
| UNESCO-MAB Biosphere Reserve | 609 | 81.2 |
| Marine Park | 138 | 18.4 |
| Nature Reserve | 3 | 0.4 |

**Table S28 Protected area type *versus* Genomic Index class — 0.9-1.0**

| Designation | Total cell | Percentage on the area covered by protected areas |
| --- | --- | --- |
| UNESCO-MAB Biosphere Reserve | 13537 | 30.8451249800624 |
| National Park | 13359 | 30.439537904163 |
| Ramsar Site, Wetland of International Importance | 6248 | 14.236562079887 |
| Marine National Park | 2279 | 5.19288171896006 |
| Quasi National Park | 2253 | 5.1336386629298 |
| World Heritage Site (natural or mixed) | 1193 | 2.71834484015768 |
| Wildlife Sanctuary | 909 | 2.071228381981 |
| Marine Nature Reserve | 664 | 1.51297650784971 |
| Locally Managed Marine Area | 467 | 1.06409642946658 |
| Cultural and Historical Site | 391 | 0.89092441953198 |
| Small Island Park | 357 | 0.813452730877025 |
| Marine Protected Area | 313 | 0.713195251441201 |
| Wetland Protected Area - Tidal Flat | 291 | 0.663066511723289 |
| Non Hunting Area | 190 | 0.432930024836512 |
| Wetland Protected Area | 180 | 0.410144234055643 |
| National Wildlife Protection Area | 172 | 0.391915601430948 |
| Nature Reserve | 170 | 0.387358443274774 |
| Resource Reserve | 152 | 0.34634401986921 |
| Marine National Park and ASEAN Heritage Park | 143 | 0.325836808166427 |
| Game Reserve | 131 | 0.298493859229384 |
| Special Use Forest | 130 | 0.296215280151298 |
| Protected Seascape | 103 | 0.234693645042951 |
| Prefectural Wildlife Protection Area | 83 | 0.189122063481213 |
| Marine Nature Recreation Park | 40 | 0.0911431631234762 |
| Nature Recreation Park | 40 | 0.0911431631234762 |
| Protected Landscape and Seascape | 39 | 0.0888645840453893 |
| Coastal and Small Island Park | 22 | 0.0501287397179119 |
| Wildlife Refuge | 18 | 0.0410144234055643 |
| Sanctuary | 5 | 0.0113928953904345 |
| Scenic Site | 3 | 0.00683573723426072 |
| Marine Recreation Park | 2 | 0.00455715815617381 |
| Special Island | 2 | 0.00455715815617381 |
| Wilderness Area | 1 | 0.00227857907808691 |

**Table S29. Protected area type *versus* Integrated Index class — 0.0-0.1**

| Designation | Total cell | Percentage on the area covered by protected areas |
| --- | --- | --- |
| National Park | 6447 | 19.3871413965237 |
| Multiple Use Management Area | 4711 | 14.1667167859506 |
| World Heritage Site (natural or mixed) | 4621 | 13.8960726529139 |
| Ramsar Site, Wetland of International Importance | 3974 | 11.950442052084 |
| UNESCO-MAB Biosphere Reserve | 3293 | 9.90256811210681 |
| Marine Reserve | 2647 | 7.95994466831058 |
| Resource Use Reserve | 2369 | 7.12395501293078 |
| Biosphere Reserve | 1311 | 3.94238287123354 |
| Developing Resources Protected Area | 1152 | 3.46424490286883 |
| Marine Park | 968 | 2.91092800866061 |
| Reserve | 222 | 0.667588861490347 |
| Marine Protected Area | 218 | 0.655560233355386 |
| Nature Reserve | 173 | 0.520238166837072 |
| Wildlife Refuge | 156 | 0.469116497263487 |
| National Natural Park | 129 | 0.387923257352499 |
| National Wildlife Refuge | 108 | 0.324772959643953 |
| 5(1)(g) Reserve | 107 | 0.321765802610212 |
| Quasi National Park | 97 | 0.291694232272809 |
| Habitat/Species Management Area | 94 | 0.282672761171588 |
| Wetland | 84 | 0.252601190834185 |
| Natural Area | 59 | 0.177422264990678 |
| Fauna Production Reserve | 57 | 0.171407950923197 |
| Nature Recreation Park | 49 | 0.147350694653275 |
| Marine National Park | 41 | 0.123293438383352 |
| Benthic Protection Area | 38 | 0.114271967282132 |
| Biological Reserve | 35 | 0.105250496180911 |
| Marine Recreation Park | 30 | 0.0902147110122091 |
| Flora and Fauna Protection Area | 20 | 0.060143140674806 |
| Integral nature reserve | 14 | 0.0421001984723642 |
| Marine Nature Reserve | 13 | 0.0390930414386239 |
| Absolute Natural Reserve | 12 | 0.0360858844048836 |
| Locally Managed Marine Area | 2 | 0.0060143140674806 |
| National Sanctuary | 2 | 0.0060143140674806 |
| Conservation Park | 1 | 0.0030071570337403 |

**Table S30. Protected area type *versus* Integrated Index class — 0.1-0.2**

| Designation | Total cell | Percentage on the area covered by protected areas |
| --- | --- | --- |
| Special Protection Area (Birds Directive) | 72650 | 24.4794123593234 |
| Site of Community Importance (Habitats Directive) | 56527 | 19.0467686501786 |
| Ramsar Site, Wetland of International Importance | 41066 | 13.837185794191 |
| National Park | 25510 | 8.59559269492553 |
| World Heritage Site (natural or mixed) | 20526 | 6.91623424759081 |
| UNESCO-MAB Biosphere Reserve | 13737 | 4.62868117797695 |
| Nature Conservation Act | 9080 | 3.05950535750388 |
| Baltic Sea Protected Area (HELCOM) | 6547 | 2.20601118673765 |
| Specially Protected Areas of Mediterranean Importance (Barcelona Convention) | 6047 | 2.03753622211739 |
| Resource Use Reserve | 4583 | 1.54424152570928 |
| Nature Reserve | 4413 | 1.48696003773839 |
| Marine Protected Area | 3512 | 1.18336815149269 |
| Site Of Special Scientific Interest (Gb) | 3506 | 1.18134645191724 |
| International Significance Natural Marine Area | 3113 | 1.04892512972572 |
| Multiple Use Management Area | 2668 | 0.898982411213694 |
| National Scenic Area | 2051 | 0.691084304872296 |
| Heritage Coast | 1525 | 0.513848642091785 |
| National Biosphere Zapovednik | 1219 | 0.410741963744188 |
| Locally Managed Marine Area | 1186 | 0.399622616079251 |
| State Zakaznik | 1100 | 0.370644922164566 |
| Quasi National Park | 1029 | 0.34672147718849 |
| Natural Marine Reserve And Natural Protected Marine Areas | 986 | 0.332232630231148 |
| Protected Area of Managed Resources | 924 | 0.311341734618236 |
| Marine Nature Park | 854 | 0.2877552395714 |
| Protection Plan | 688 | 0.231821551317474 |
| Marine Protected Area (OSPAR) | 675 | 0.227441202237348 |
| Marine Park | 672 | 0.226430352449626 |
| Wildlife Refuge | 668 | 0.225082552732664 |
| National Nature Reserve | 595 | 0.200485207898106 |
| Conservation Park | 584 | 0.196778758676461 |
| Nature reserve | 546 | 0.183974661365321 |
| Developing Resources Protected Area | 442 | 0.148931868724308 |
| Natural Park | 429 | 0.144551519644181 |
| National Park - Peripheral Zone | 425 | 0.143203719927219 |
| Nature Conservation Area | 393 | 0.132421322191522 |
| Environmental Protection Area | 375 | 0.126356223465193 |
| Resource Management Protected Area | 325 | 0.109508727003167 |
| Wetland Zone of National | 295 | 0.0994002291259519 |

| | | |
|---|---|---|
| Importance | | |
| National Park (PN) | 265 | 0.0892917312487364 |
| Nature Reserve Zone In National Park | 249 | 0.0839005323808882 |
| Marine Reserve | 231 | 0.0778354336545589 |
| Wetland Protected Area - Tidal Flat | 229 | 0.0771615337960779 |
| Wildlife Refuge (RFS) | 222 | 0.0748028842913943 |
| Ecological Reserve | 202 | 0.068063885706584 |
| Area Of Outstanding Natural Beauty | 200 | 0.067389985848103 |
| Protected Area | 192 | 0.0646943864141789 |
| Nature Recreation Park | 177 | 0.0596401374755711 |
| Nature Park | 162 | 0.0545858885369634 |
| Corsican Nature Reserve | 159 | 0.0535750387492419 |
| Nacional Park | 154 | 0.0518902891030393 |
| Conservation Area | 152 | 0.0512163892445583 |
| Area Of Outstanding Natural Beauty (Ni) | 151 | 0.0508794393153177 |
| Integral nature reserve | 146 | 0.0491946896691152 |
| Marine National Park | 142 | 0.0478468899521531 |
| National Wildlife Protection Area | 139 | 0.0468360401644316 |
| Land Acquired By Conservatoire Du Littoral (National Seaside And Lakeside Conservancy) | 119 | 0.0400970415796213 |
| Nature Zapovednik | 116 | 0.0390861917918997 |
| National Marine Park | 109 | 0.0367275422872161 |
| Protected Landscape | 99 | 0.033358042994811 |
| Nature Place | 98 | 0.0330210930655705 |
| Others | 82 | 0.0276298941977222 |
| Park Way | 82 | 0.0276298941977222 |
| Reserve | 81 | 0.0272929442684817 |
| Community Nature Reserve | 72 | 0.0242603949053171 |
| Paysage Harmonieux Protégé | 72 | 0.0242603949053171 |
| Nature Reserve Zone In National Marine Park | 69 | 0.0232495451175955 |
| Protected By Conservation Order, Excl. Church Surroundings | 63 | 0.0212278455421524 |
| Local Nature Reserve | 61 | 0.0205539456836714 |
| Marine Recreation Park | 56 | 0.0188691960374688 |
| Scientific Reserve | 52 | 0.0175213963205068 |
| National Hunting And Wildlife Reserve | 51 | 0.0171844463912663 |
| Landscape Protection Area | 50 | 0.0168474964620257 |
| National Park (Category Ii) | 48 | 0.0161735966035447 |
| Biosphere Reserve | 47 | 0.0158366466743042 |
| Marine National Reserve | 46 | 0.0154996967450637 |
| Special Reserve | 44 | 0.0148257968865826 |
| Natura 2000 | 41 | 0.0138149470988611 |
| National Parks Act Schedule 4 park or reserve | 40 | 0.0134779971696206 |
| Area Of Special Scientific Interest (Ni) | 39 | 0.0131410472403801 |
| Australian Marine Park | 33 | 0.011119347664937 |
| Special Areas Of Conservation - | 33 | 0.011119347664937 |

| | | |
|---|---|---|
| International Importance | | |
| Wildlife Refugee | 32 | 0.0107823977356965 |
| Buffer Zone | 30 | 0.0101084978772155 |
| Significant Landscape | 30 | 0.0101084978772155 |
| Wildlife And Plant Sanctuary | 28 | 0.00943459801873442 |
| Other | 27 | 0.0090976480894939 |
| Flora and Fauna Protection Area | 24 | 0.00808679830177236 |
| National Park - Core Area | 23 | 0.00774984837253184 |
| Forest Reserve | 17 | 0.00572814879708875 |
| Nature Conservation Reserve | 17 | 0.00572814879708875 |
| Marine Nature Reserve | 16 | 0.00539119886784824 |
| Managed Flora Reserve | 15 | 0.00505424893860772 |
| Nature Reserve Area | 14 | 0.00471729900936721 |
| Wildlife Conservation Area | 13 | 0.00438034908012669 |
| Natural Outstanding Element | 11 | 0.00370644922164566 |
| Managed Resource Use Area | 10 | 0.00336949929240515 |
| Nature Reserve (Parcial) | 10 | 0.00336949929240515 |
| Natural Heritage Area | 8 | 0.00269559943392412 |
| Biotope Protection Order | 7 | 0.0023586495046836 |
| Natural Monument (MN) | 6 | 0.00202169957544309 |
| §3 Protected Habitats (All Lakes, Bogs, Streams, Heaths And Meadows Etc.) | 6 | 0.00202169957544309 |
| Botanical Conservation Area | 5 | 0.00168474964620257 |
| No Berthing Zone/No Entry Zone Except For Fisheries | 5 | 0.00168474964620257 |
| State Nature Reserve | 5 | 0.00168474964620257 |
| Certified Nature Reserve (Flemish Region) | 4 | 0.00134779971696206 |
| Ecological Area | 4 | 0.00134779971696206 |
| Flemish Ecological Network (Flemish Region) | 4 | 0.00134779971696206 |
| Historic Site | 4 | 0.00134779971696206 |
| Managed Nature Reserve (Category Iv Iucn) | 4 | 0.00134779971696206 |
| Marine Biological Reserve | 4 | 0.00134779971696206 |
| Protected Landscape and Seascape | 4 | 0.00134779971696206 |
| Regional Nature Monument | 4 | 0.00134779971696206 |
| Regional Zakaznik | 4 | 0.00134779971696206 |
| Coastal Park | 3 | 0.00101084978772154 |
| Protected Biotop | 3 | 0.00101084978772154 |
| Regional/Provincial Nature Park | 3 | 0.00101084978772154 |
| Scenic Reserve | 3 | 0.00101084978772154 |
| Scenic Site | 3 | 0.00101084978772154 |
| Wildlife/Botanical Conservation Area | 3 | 0.00101084978772154 |
| Game Reserve | 2 | 0.00067389985848103 |
| Habitats Or Species Management Protected Area | 2 | 0.00067389985848103 |
| Partial Nature Reserve | 2 | 0.00067389985848103 |
| Regional Nature Reserve | 2 | 0.00067389985848103 |
| Special Island | 2 | 0.00067389985848103 |

| | | |
| --- | --- | --- |
| Absolute Nature Reserve Zone In National Park | 1 | 0.000336949929240515 |
| National Park - Buffer Zone/Area Of Adhesion | 1 | 0.000336949929240515 |
| Natural Monument | 1 | 0.000336949929240515 |
| Nature Recreation Area | 1 | 0.000336949929240515 |
| Nature Reserve (Integral) | 1 | 0.000336949929240515 |
| Protected Dunes (Flemish Region) | 1 | 0.000336949929240515 |
| Protected Site | 1 | 0.000336949929240515 |
| Regional Nature Reserve (Flemish Region) | 1 | 0.000336949929240515 |
| Regional/Provincial Nature Reserve | 1 | 0.000336949929240515 |
| Special Management Area | 1 | 0.000336949929240515 |
| Strict Nature Reserve | 1 | 0.000336949929240515 |

**Table S31. Protected area type *versus* Integrated Index class — 0.2-0.3**

| Designation | Total cell | Percentage on the area covered by protected areas |
| --- | --- | --- |
| World Heritage Site (natural or mixed) | 72131 | 24.5856155862393 |
| Marine Park | 55703 | 18.9861854819743 |
| Ramsar Site, Wetland of International Importance | 35810 | 12.2057214532341 |
| Environmental Protection Area | 20740 | 7.06916121027857 |
| National Park | 12974 | 4.42214549383579 |
| Special Protection Area (Birds Directive) | 12480 | 4.25376720849935 |
| UNESCO-MAB Biosphere Reserve | 12281 | 4.18593870894075 |
| Marine National Park | 9332 | 3.18078169789391 |
| Site of Community Importance (Habitats Directive) | 7264 | 2.47591065725475 |
| Marine Biological Reserve | 5470 | 1.86443162103297 |
| Specially Protected Areas of Mediterranean Importance (Barcelona Convention) | 3449 | 1.17558037677198 |
| Marine Protected Area | 3190 | 1.08730107332636 |
| Marine Mammal Sanctuary | 2817 | 0.960165242495407 |
| Extractive Reserve | 2258 | 0.769631919614707 |
| Flora and Fauna Protection Area | 2107 | 0.718164063165716 |
| National Marine Park | 1855 | 0.632270686840249 |
| Protected Area of Managed Resources | 1797 | 0.612501576416133 |
| Protected Area | 1716 | 0.584892991168661 |
| Wildlife Sanctuary | 1657 | 0.564783034013095 |
| Protected Landscape | 1591 | 0.542287149737378 |
| Biosphere Reserve | 1402 | 0.477867117493277 |
| National Natural Park | 1310 | 0.446509218199852 |
| Tourist Nature Reserve | 1229 | 0.41890063295238 |
| Fish Habitat Area (A) | 1119 | 0.381407492492851 |
| Resource Use Reserve | 1065 | 0.363001768994536 |
| National Park (PN) | 972 | 0.331303022969661 |
| Site Of Special Scientific Interest (Gb) | 937 | 0.319373387368902 |
| Heritage Coast | 901 | 0.307102905036692 |
| Natural Marine Reserve And Natural Protected Marine Areas | 901 | 0.307102905036692 |
| Quasi National Park | 789 | 0.268928071114262 |
| International Significance Natural Marine Area | 784 | 0.267223837457011 |
| Marine Nature Park | 766 | 0.261088596290906 |
| Protection Plan | 644 | 0.219505295053973 |
| Locally Managed Marine Area | 633 | 0.21575598100802 |
| Conservation Area | 614 | 0.209279893110465 |
| Nature Reserve | 604 | 0.205871425795962 |
| Marine Reserve | 578 | 0.197009410778255 |
| Nature Conservation Act | 499 | 0.170082518993684 |
| Sanctuary | 471 | 0.160538810513077 |

| | | |
| --- | --- | --- |
| Natural Park | 433 | 0.147586634717966 |
| Wildlife Refuge | 402 | 0.137020386043008 |
| National Parks Act Schedule 4 park or reserve | 393 | 0.133952765459956 |
| Park | 381 | 0.129862604682552 |
| 5(1)(g) Reserve | 373 | 0.12713583083095 |
| Ecological Reserve | 336 | 0.11452450176729 |
| Natura 2000 | 313 | 0.106685026943934 |
| National Scenic Area | 311 | 0.106003333481034 |
| Reserve | 311 | 0.106003333481034 |
| Coastal Park | 304 | 0.103617406360882 |
| Marine Nature Reserve | 295 | 0.100549785777829 |
| Marine Natural Monument | 290 | 0.0988455521205779 |
| Marine Community Protected Area | 285 | 0.0971413184633266 |
| Special Reserve | 276 | 0.0940736978802742 |
| Marine Protected Area (OSPAR) | 271 | 0.0923694642230228 |
| National Nature Reserve | 261 | 0.0889609969085201 |
| Area Of Outstanding Natural Beauty | 257 | 0.0875976099827191 |
| Nature Park | 221 | 0.0753271276505094 |
| Special Areas Of Conservation - International Importance | 204 | 0.0695327332158548 |
| Scientific Nature Reserve | 194 | 0.0661242659013521 |
| Paysage Harmonieux Protégé | 181 | 0.0616932583924987 |
| Area Of Outstanding Natural Beauty (Ni) | 176 | 0.0599890247352473 |
| State Park | 174 | 0.0593073312723468 |
| Nature Reserve Zone In National Park | 173 | 0.0589664845408965 |
| Indigenous Area | 159 | 0.0541946303005927 |
| Conservation Park | 155 | 0.0528312433747917 |
| National Park (Category Ii) | 150 | 0.0511270097175403 |
| Buffer Zone | 140 | 0.0477185424030376 |
| Wetland | 139 | 0.0473776956715874 |
| Corsican Nature Reserve | 138 | 0.0470368489401371 |
| Nacional Park | 124 | 0.0422649946998333 |
| Nature Recreation Park | 121 | 0.0412424545054825 |
| Biological Reserve | 117 | 0.0398790675796814 |
| Zone de pêche réservée | 112 | 0.0381748339224301 |
| Park Way | 105 | 0.0357889068022782 |
| Local Nature Reserve | 97 | 0.0330621329506761 |
| Habitat/Species Management Area | 96 | 0.0327212862192258 |
| Land Acquired By Conservatoire Du Littoral (National Seaside And Lakeside Conservancy) | 94 | 0.0320395927563253 |
| Historic Site | 90 | 0.0306762058305242 |
| Nature Conservation Reserve | 86 | 0.0293128189047231 |
| Fish Habitat Area (B) | 85 | 0.0289719721732728 |
| Forest Reserve | 70 | 0.0238592712015188 |
| Multiple Use Reserve | 70 | 0.0238592712015188 |
| Area Of Special Scientific Interest (Ni) | 69 | 0.0235184244700685 |
| National Park - Buffer Zone/Area Of Adhesion | 68 | 0.0231775777386183 |

| | | |
| --- | --- | --- |
| Local Area Planning | 66 | 0.0224958842757177 |
| Wetland Protected Area | 66 | 0.0224958842757177 |
| Marine National Reserve | 64 | 0.0218141908128172 |
| Wetland Protected Area - Tidal Flat | 62 | 0.0211324973499167 |
| National Wildlife Refuge | 61 | 0.0207916506184664 |
| Regional/Provincial Nature Reserve | 55 | 0.0187465702297648 |
| Wildlife Refugee | 53 | 0.0180648767668642 |
| National Hunting And Wildlife Reserve | 50 | 0.0170423365725134 |
| National Park - Peripheral Zone | 49 | 0.0167014898410632 |
| Nature reserve | 49 | 0.0167014898410632 |
| Community Conservation Area | 39 | 0.0132930225265605 |
| Nature Reserve (Parcial) | 37 | 0.0126113290636599 |
| Others | 31 | 0.0105662486749583 |
| Significant Landscape | 31 | 0.0105662486749583 |
| National Wildlife Protection Area | 30 | 0.0102254019435081 |
| Natural Features Reserve | 29 | 0.00988455521205779 |
| Nature Reserve Zone In National Marine Park | 28 | 0.00954370848060753 |
| National Park - Core Area | 26 | 0.00886201501770699 |
| Spawning Aggregation Site Reserves | 24 | 0.00818032155480645 |
| Integral nature reserve | 23 | 0.00783947482335618 |
| Marine Park / Marine Reserve / Wildlife Reserve | 23 | 0.00783947482335618 |
| Integral Nature Reserve | 22 | 0.00749862809190591 |
| Multiple Use Management Area | 22 | 0.00749862809190591 |
| Natural Outstanding Element | 22 | 0.00749862809190591 |
| Heritage Preserve | 21 | 0.00715778136045564 |
| Nature Place | 21 | 0.00715778136045564 |
| Prefectural Wildlife Protection Area | 21 | 0.00715778136045564 |
| Protected Nature Area | 21 | 0.00715778136045564 |
| Protected Wetland | 20 | 0.00681693462900537 |
| Marine Recreation Park | 19 | 0.00647608789755511 |
| Protected Landscape (Category V Iucn) | 19 | 0.00647608789755511 |
| Wetland Zone of National Importance | 19 | 0.00647608789755511 |
| Game Reserve | 17 | 0.00579439443465457 |
| Natural Heritage Area | 17 | 0.00579439443465457 |
| Landscape/Seascape | 16 | 0.0054535477032043 |
| Regional/Provincial Nature Park | 15 | 0.00511270097175403 |
| Nature Reserve Area | 14 | 0.00477185424030376 |
| No Berthing Zone/No Entry Zone Except For Fisheries | 14 | 0.00477185424030376 |
| Small Island Park | 14 | 0.00477185424030376 |
| Wildlife Reserve (REFA) | 13 | 0.00443100750885349 |
| Protected Landscape and Seascape | 12 | 0.00409016077740322 |
| Natural Monument | 11 | 0.00374931404595296 |
| State Nature Reserve | 11 | 0.00374931404595296 |
| Biotope Protection Order | 10 | 0.00340846731450269 |
| Fish Sanctuary | 10 | 0.00340846731450269 |

| | | |
|---|---|---|
| Nassau Grouper & Species Protection | 9 | 0.00306762058305242 |
| Special Nature Reserve | 9 | 0.00306762058305242 |
| Locally managed protected area | 8 | 0.00272677385160215 |
| Nature Reserve (Wildlife) | 8 | 0.00272677385160215 |
| Replenishment Zone | 8 | 0.00272677385160215 |
| Sustainable Development Reserve | 8 | 0.00272677385160215 |
| Managed Nature Reserve (Category Iv Iucn) | 7 | 0.00238592712015188 |
| Private Conservation Land | 7 | 0.00238592712015188 |
| Fauna and Flora Sanctuary | 6 | 0.00204508038870161 |
| Fishery Reserve | 6 | 0.00204508038870161 |
| Protected Biotop | 6 | 0.00204508038870161 |
| Forest Conservation Area | 5 | 0.00170423365725134 |
| National Recreation Area | 5 | 0.00170423365725134 |
| Wildlife Management Area | 5 | 0.00170423365725134 |
| Absolute Nature Reserve Zone In National Park | 4 | 0.00136338692580107 |
| Grouper Spawning Site | 4 | 0.00136338692580107 |
| Australian Marine Park | 3 | 0.00102254019435081 |
| Ecological Station | 3 | 0.00102254019435081 |
| Fisheries Protected | 3 | 0.00102254019435081 |
| Marine Sanctuary | 3 | 0.00102254019435081 |
| Regional Park | 3 | 0.00102254019435081 |
| Coral Reef Area | 2 | 0.000681693462900537 |
| Flemish Ecological Network (Flemish Region) | 2 | 0.000681693462900537 |
| Forest Managed Biological Reserve | 2 | 0.000681693462900537 |
| Marine Conservation Area / Wildlife Reserve | 2 | 0.000681693462900537 |
| Marine Reserve / Marine Conservation Area / Wildlife Reserve | 2 | 0.000681693462900537 |
| National Park - Integrale Reserve | 2 | 0.000681693462900537 |
| Natural Area | 2 | 0.000681693462900537 |
| Nature Monument (Category Iii Iucn) | 2 | 0.000681693462900537 |
| Nature Reserve (Integral) | 2 | 0.000681693462900537 |
| Territorial Park | 2 | 0.000681693462900537 |
| Wildlife Refuge (RFS) | 2 | 0.000681693462900537 |
| Bird Reserve | 1 | 0.000340846731450269 |
| Conservation Covenant | 1 | 0.000340846731450269 |
| Site Of National Interest | 1 | 0.000340846731450269 |
| Special Botanical Reserve | 1 | 0.000340846731450269 |
| Special Fauna Reserve | 1 | 0.000340846731450269 |
| Special Marine Reserve | 1 | 0.000340846731450269 |
| Specialy Protected Area | 1 | 0.000340846731450269 |
| Via Panoramica | 1 | 0.000340846731450269 |

**Table S32. Protected area type *versus* Integrated Index class — 0.3-0.4**

| Designation | Total cell | Percentage on the area covered by protected areas |
| --- | --- | --- |
| Marine Park | 17871 | 15.1888083359539 |
| UNESCO-MAB Biosphere Reserve | 16791 | 14.2709015034974 |
| World Heritage Site (natural or mixed) | 15026 | 12.770803763418 |
| Ramsar Site, Wetland of International Importance | 10914 | 9.27595849021324 |
| National Park | 8030 | 6.82480728206087 |
| Environmental Protection Area | 7669 | 6.51798842417495 |
| Marine Protected Area | 5546 | 4.71362156741091 |
| Protected Area of Managed Resources | 3122 | 2.65343067678631 |
| Marine National Park | 2949 | 2.50639560084651 |
| Extractive Reserve | 2828 | 2.40355603906203 |
| Locally Managed Marine Area | 2819 | 2.39590681545823 |
| Fish Habitat Area (A) | 2146 | 1.82391487264043 |
| Wildlife Refuge | 1901 | 1.6156860078702 |
| Marine National Park and ASEAN Heritage Park | 1821 | 1.54769290916972 |
| Biosphere Reserve | 1690 | 1.43635421004768 |
| Marine Nature Park | 1581 | 1.34371361306827 |
| Marine Reserve | 1095 | 0.930655538462846 |
| Park | 1084 | 0.92130648739153 |
| Quasi National Park | 1000 | 0.849913733756024 |
| National Park (PN) | 998 | 0.848213906288512 |
| Marine Mammal Sanctuary | 983 | 0.835465200282171 |
| Protected Landscape | 812 | 0.690129951809891 |
| National Marine Park | 739 | 0.628086249245702 |
| Paysage Harmonieux Protégé | 735 | 0.624686594310678 |
| Marine Recreation Park | 718 | 0.610238060836825 |
| Flora and Fauna Protection Area | 656 | 0.557543409343952 |
| Marine Management Area | 567 | 0.481901087039665 |
| Ecological Reserve | 566 | 0.481051173305909 |
| Fish Habitat Area (B) | 525 | 0.446204710221912 |
| Conservation Area | 395 | 0.335715924833629 |
| National Park - Buffer Zone/Area Of Adhesion | 384 | 0.326366873762313 |
| Small Island Park | 343 | 0.291520410678316 |
| Protected Area | 318 | 0.270272567334416 |
| Wildlife Management Area | 317 | 0.26942265360066 |
| Biological Reserve | 218 | 0.185281193958813 |
| National Parks Act Schedule 4 park or reserve | 190 | 0.161483609413645 |
| National Natural Park | 169 | 0.143635421004768 |
| Non Hunting Area | 159 | 0.135136283667208 |
| Nature Recreation Park | 143 | 0.121537663927111 |
| Community Conserved Area | 125 | 0.106239216719503 |
| Marine Biological Reserve | 118 | 0.100289820583211 |
| Wildlife Sanctuary | 109 | 0.0926405969794066 |

| | | |
| --- | --- | --- |
| Ecological Station | 95 | 0.0807418047068223 |
| National Wildlife Protection Area | 82 | 0.069692926167994 |
| Reef areas protected | 82 | 0.069692926167994 |
| Wetland Protected Area | 68 | 0.0577941338954096 |
| Prefectural Wildlife Protection Area | 62 | 0.0526946514928735 |
| National Nature Reserve | 61 | 0.0518447377591175 |
| Indigenous Area | 59 | 0.0501449102916054 |
| Park Way | 54 | 0.0458953416228253 |
| Protected Landscape and Seascape | 53 | 0.0450454278890693 |
| Game Reserve | 48 | 0.0407958592202891 |
| Fisheries Protected | 44 | 0.037396204285265 |
| Nature Reserve | 42 | 0.035696376817753 |
| Natural Monument | 40 | 0.033996549350241 |
| Replenishment Zone | 39 | 0.0331466356164849 |
| Wildlife Reserve (REFA) | 38 | 0.0322967218827289 |
| Fauna and Flora Sanctuary | 34 | 0.0288970669477048 |
| Wildlife Refuge (RFS) | 33 | 0.0280471532139488 |
| Sanctuary | 32 | 0.0271972394801928 |
| Marine Park / Marine Reserve / Wildlife Reserve | 31 | 0.0263473257464367 |
| Island and Reef areas protected | 29 | 0.0246474982789247 |
| Fish Sanctuary | 27 | 0.0229476708114126 |
| Local Area Planning | 26 | 0.0220977570776566 |
| Marine Natural Monument | 26 | 0.0220977570776566 |
| National Park - Core Area | 25 | 0.0212478433439006 |
| Forest Reserve | 22 | 0.0186981021426325 |
| Sustainable Development Reserve | 22 | 0.0186981021426325 |
| Co-Management Area | 20 | 0.0169982746751205 |
| Special Reserve | 20 | 0.0169982746751205 |
| Fishery Reserve | 19 | 0.0161483609413644 |
| Natural Park | 19 | 0.0161483609413644 |
| Spawning Aggregation Site Reserves | 18 | 0.0152984472076084 |
| Coastal Park | 15 | 0.0127487060063404 |
| Resource Reserve | 14 | 0.0118987922725843 |
| Zone Management Area | 13 | 0.0110488785388283 |
| Integral nature reserve | 12 | 0.0101989648050723 |
| National Recreation Area | 12 | 0.0101989648050723 |
| Wetland | 12 | 0.0101989648050723 |
| Marine Managed Area | 11 | 0.00934905107131626 |
| Private Conservation | 10 | 0.00849913733756024 |
| Buffer Zone | 9 | 0.00764922360380421 |
| Marine Conservation Area | 9 | 0.00764922360380421 |
| Environmental Zone | 8 | 0.00679930987004819 |
| Landscape/Seascape | 8 | 0.00679930987004819 |
| National Park (Commonwealth) | 8 | 0.00679930987004819 |
| Via Panoramica | 8 | 0.00679930987004819 |
| Coastal Reserve | 7 | 0.00594939613629217 |
| Grouper Spawning Site | 7 | 0.00594939613629217 |
| Nassau Grouper & Species Protection | 4 | 0.00339965493502409 |
| Reef and Giri areas protected | 4 | 0.00339965493502409 |
| State Park | 4 | 0.00339965493502409 |

| | | |
| --- | --- | --- |
| Coastal and Small Island Park | 3 | 0.00254974120126807 |
| Conservation Covenant | 3 | 0.00254974120126807 |
| Locally managed protected area | 3 | 0.00254974120126807 |
| Marine Nature Recreation Park | 3 | 0.00254974120126807 |
| Marine Nature Reserve | 3 | 0.00254974120126807 |
| Marine Sanctuary | 3 | 0.00254974120126807 |
| National Wildlife Refuge | 3 | 0.00254974120126807 |
| Natural Monument (MN) | 3 | 0.00254974120126807 |
| Reef and Channel areas protected | 3 | 0.00254974120126807 |
| District Marine Protected Areas | 2 | 0.00169982746751205 |
| Multiple Sustainable Use Reserve | 2 | 0.00169982746751205 |
| Wildlife Reserve | 2 | 0.00169982746751205 |
| Biotope Protection Order | 1 | 0.000849913733756024 |
| Coastal Preserve | 1 | 0.000849913733756024 |
| Forest Conservation Area | 1 | 0.000849913733756024 |
| Managed Flora Reserve | 1 | 0.000849913733756024 |
| Marine National Reserve | 1 | 0.000849913733756024 |
| Natural Features Reserve | 1 | 0.000849913733756024 |
| No Diving Zones | 1 | 0.000849913733756024 |
| Other | 1 | 0.000849913733756024 |
| Private Other or Unknown | 1 | 0.000849913733756024 |
| Resource Use Reserve | 1 | 0.000849913733756024 |
| Wilderness Area | 1 | 0.000849913733756024 |

**Table S33. Protected area type *versus* Integrated Index class — 0.4-0.5**

| Designation | Total cell | Percentage on the area covered by protected areas |
|---|---|---|
| Marine Protected Area | 33141 | 32.9810419465592 |
| World Heritage Site (natural or mixed) | 11983 | 11.9251629596457 |
| Marine Park | 9742 | 9.69497935015176 |
| Marine National Park | 8528 | 8.48683883166642 |
| Locally Managed Marine Area | 6063 | 6.03373637856397 |
| UNESCO-MAB Biosphere Reserve | 4825 | 4.80171169826342 |
| Marine Recreation Park | 3797 | 3.77867343384585 |
| Marine Nature Reserve | 3414 | 3.39752201821167 |
| Ramsar Site, Wetland of International Importance | 3188 | 3.17261282778524 |
| Fish Habitat Area (A) | 2819 | 2.8053938398766 |
| National Park | 2508 | 2.49589490968801 |
| Game Reserve | 1364 | 1.35741652983032 |
| Nature Reserve | 1232 | 1.22605363984674 |
| Nature Recreation Park | 1161 | 1.15539632781012 |
| Strict Nature Reserve | 996 | 0.991192715330646 |
| Quasi National Park | 945 | 0.940438871473354 |
| Marine Conservation Area | 661 | 0.657809623326865 |
| Extractive Reserve | 448 | 0.445837687216998 |
| Environmental Protection Area | 408 | 0.406030750858337 |
| Cultural and Historical Site | 391 | 0.389112802905906 |
| Marine Management Area | 356 | 0.354281733592078 |
| Wildlife Management Area | 329 | 0.327412051549983 |
| Wildlife Refuge | 262 | 0.260735433149226 |
| Sanctuary | 202 | 0.201025028611236 |
| Reef areas protected | 177 | 0.176145693387073 |
| Fish Habitat Area (B) | 147 | 0.146290491118077 |
| Protected Landscape | 147 | 0.146290491118077 |
| District Marine Protected Areas | 133 | 0.132358063392546 |
| Special Use Forest | 130 | 0.129372543165647 |
| Marine Nature Recreation Park | 126 | 0.125391849529781 |
| Resource Reserve | 125 | 0.124396676120814 |
| Wildlife Sanctuary | 93 | 0.0925511270338857 |
| Managed Resource Protected Area | 88 | 0.0875752599890531 |
| Protected Landscape and Seascape | 83 | 0.0825993929442205 |
| Restricted Area | 78 | 0.077623525899388 |
| Protected Seascape | 62 | 0.0617007513559238 |
| National Park and ASEAN Heritage Park | 51 | 0.0507538438572921 |
| Non Hunting Area | 47 | 0.0467731502214261 |
| Community Conserved Area | 36 | 0.0358262427227945 |
| Coastal and Small Island Park | 33 | 0.0328407224958949 |
| State Park | 33 | 0.0328407224958949 |
| Coastal Preserve | 27 | 0.0268696820420958 |
| Conservation Area | 24 | 0.0238841618151963 |
| Marine National Park and ASEAN Heritage Park | 15 | 0.0149276011344977 |

| | | |
|---|---|---|
| National Wildlife Protection Area | 14 | 0.0139324277255312 |
| Multiple Sustainable Use Reserve | 10 | 0.00995173408966512 |
| Marine Managed Area | 9 | 0.00895656068069861 |
| Aquatic Reserve | 7 | 0.00696621386276559 |
| Indigenous Area | 7 | 0.00696621386276559 |
| National Parks Act Schedule 4 park or reserve | 6 | 0.00597104045379908 |
| Australian Marine Park | 4 | 0.00398069363586605 |
| Biological Reserve | 2 | 0.00199034681793303 |
| Ecological Station | 2 | 0.00199034681793303 |
| Natural Park | 2 | 0.00199034681793303 |
| Audubon Society Preserve or Sanctuary | 1 | 0.000995173408966512 |
| Prefectural Wildlife Protection Area | 1 | 0.000995173408966512 |
| Wilderness Area | 1 | 0.000995173408966512 |
| Zone Management Area | 1 | 0.000995173408966512 |

**Table S34. Protected area type *versus* Integrated Index class — 0.5-0.6**

| Designation | Total cell | Percentage on the area covered by protected areas |
| --- | --- | --- |
| Locally Managed Marine Area | 13723 | 32.6070427220453 |
| Marine National Park | 5804 | 13.7908092952526 |
| Marine Park | 3027 | 7.19241553010502 |
| Marine Recreation Park | 2343 | 5.56717198118139 |
| Marine Nature Reserve | 2127 | 5.05393717625814 |
| Marine Protected Area | 2008 | 4.77118281613838 |
| Protected Seascape | 1540 | 3.659174072138 |
| Ramsar Site, Wetland of International Importance | 1363 | 3.23860666254812 |
| UNESCO-MAB Biosphere Reserve | 1255 | 2.98198926008649 |
| Multiple Sustainable Use Reserve | 1184 | 2.81328707883857 |
| Protected Landscape and Seascape | 1142 | 2.71349142232571 |
| World Heritage Site (natural or mixed) | 924 | 2.1955044432828 |
| Coastal and Small Island Park | 633 | 1.50406310887231 |
| Fish Habitat Area (A) | 602 | 1.43040441001758 |
| Wildlife Sanctuary | 597 | 1.41852397471843 |
| National Park | 520 | 1.23556527111153 |
| Nature Reserve | 512 | 1.2165565746329 |
| Managed Resource Protected Area | 402 | 0.955186998051609 |
| Small Island Park | 392 | 0.93142612745331 |
| Marine Management Area | 373 | 0.886280473316542 |
| Natural Park | 310 | 0.73658698854726 |
| Wildlife Management Area | 289 | 0.686689160290833 |
| District Marine Protected Areas | 187 | 0.444328280188186 |
| Nature Recreation Park | 180 | 0.427695670769377 |
| Quasi National Park | 114 | 0.270873924820605 |
| Marine Nature Recreation Park | 98 | 0.232856531863327 |
| Resource Reserve | 77 | 0.1829587036069 |
| Game Reserve | 73 | 0.173454355367581 |
| National Park and ASEAN Heritage Park | 69 | 0.163950007128261 |
| Protected Landscape | 53 | 0.125932614170983 |
| Wetland Protected Area | 46 | 0.109300004752174 |
| Wildlife Reserve | 37 | 0.0879152212137053 |
| Fish Habitat Area (B) | 32 | 0.0760347859145559 |
| Prefectural Wildlife Protection Area | 16 | 0.038017392957278 |
| Coastal Park | 13 | 0.0308891317777883 |
| National Wildlife Protection Area | 8 | 0.019008696478639 |
| Aquatic Reserve | 4 | 0.00950434823931949 |
| Community Conserved Area | 2 | 0.00475217411965975 |
| Permanent Park Preserve | 2 | 0.00475217411965975 |
| Undesigned | 2 | 0.00475217411965975 |
| Nature Conservation Area | 1 | 0.00237608705982987 |
| Non Hunting Area | 1 | 0.00237608705982987 |
| Wilderness Area | 1 | 0.00237608705982987 |

**Table S35. Protected area type *versus* Integrated Index class — 0.6-0.7**

| Designation | Total cell | Percentage on the area covered by protected areas |
| --- | --- | --- |
| Marine National Park | 3682 | 27.7970708138306 |
| Locally Managed Marine Area | 1817 | 13.7173486335498 |
| Wildlife Sanctuary | 1692 | 12.7736675222709 |
| Coastal and Small Island Park | 1389 | 10.4861845085309 |
| Marine Nature Reserve | 888 | 6.70391061452514 |
| Protected Landscape and Seascape | 487 | 3.6765816095425 |
| Protected Seascape | 423 | 3.19341688056772 |
| Multiple Sustainable Use Reserve | 371 | 2.80084553827571 |
| Marine Recreation Park | 359 | 2.71025215159293 |
| Ramsar Site, Wetland of International Importance | 327 | 2.46866978710554 |
| Nature Reserve | 310 | 2.34032915597161 |
| Marine Protected Area | 291 | 2.19688962705722 |
| Cultural and Historical Site | 269 | 2.03080175147214 |
| World Heritage Site (natural or mixed) | 217 | 1.63823040918013 |
| Natural Park | 187 | 1.4117469424732 |
| Marine Park | 179 | 1.35135135135135 |
| National Park | 161 | 1.21546127132719 |
| Resource Reserve | 76 | 0.573758115657557 |
| National Park and ASEAN Heritage Park | 30 | 0.22648346670693 |
| State Park | 23 | 0.173637324475313 |
| Nature Recreation Park | 17 | 0.128340631133927 |
| Managed Resource Protected Area | 16 | 0.120791182243696 |
| UNESCO-MAB Biosphere Reserve | 16 | 0.120791182243696 |
| Quasi National Park | 5 | 0.0377472444511551 |
| District Marine Protected Areas | 4 | 0.030197795560924 |
| Marine Nature Recreation Park | 3 | 0.022648346670693 |
| Forest Reserve | 2 | 0.015098897780462 |
| Wilderness Area | 2 | 0.015098897780462 |
| Wildlife Reserve | 2 | 0.015098897780462 |
| Protected Landscape | 1 | 0.00754944889023101 |

**Table S36. Protected area type *versus* Integrated Index class — 0.7-0.8**

| Designation | Total cell | Percentage on the area covered by protected areas |
| --- | --- | --- |
| Coastal and Small Island Park | 507 | 21.7316759537077 |
| Protected Landscape and Seascape | 422 | 18.0882983283326 |
| Marine National Park | 403 | 17.2738962708958 |
| Multiple Sustainable Use Reserve | 287 | 12.3017573939134 |
| Marine Recreation Park | 177 | 7.58679811401629 |
| Protected Seascape | 155 | 6.64380625803686 |
| Nature Reserve | 111 | 4.75782254607801 |
| Locally Managed Marine Area | 72 | 3.08615516502358 |
| Ramsar Site, Wetland of International Importance | 57 | 2.44320617231033 |
| World Heritage Site (natural or mixed) | 57 | 2.44320617231033 |
| Marine Nature Reserve | 35 | 1.5002143163309 |
| Resource Reserve | 23 | 0.985855122160309 |
| Nature Recreation Park | 15 | 0.642948992713245 |
| National Park | 4 | 0.171453064723532 |
| Natural Park | 3 | 0.128589798542649 |
| Protected Landscape | 2 | 0.085726532361766 |
| Cultural and Historical Site | 1 | 0.042863266180883 |
| District Marine Protected Areas | 1 | 0.042863266180883 |
| Wildlife Reserve | 1 | 0.042863266180883 |

**Table S37. Protected area type *versus* Integrated Index class — 0.8-0.9**

| Designation | Total cell | Percentage on the area covered by protected areas |
| --- | --- | --- |
| Coastal and Small Island Park | 51 | 52.0408163265306 |
| Nature Reserve | 21 | 21.4285714285714 |
| Marine National Park | 14 | 14.2857142857143 |
| Protected Landscape and Seascape | 7 | 7.14285714285714 |
| Ramsar Site, Wetland of International Importance | 2 | 2.04081632653061 |
| World Heritage Site (natural or mixed) | 2 | 2.04081632653061 |
| Wildlife Reserve | 1 | 1.02040816326531 |
